# LD score regression estimates are biased when indirect genetic effects contribute to trait variation

**DOI:** 10.64898/2026.12.08.772432

**Authors:** Alesha Hatton, David M Evans

## Abstract

Linkage disequilibrium (LD) score regression is a method to estimate SNP heritability and genetic correlation between traits using summary results genome-wide association study (GWAS) data. However, the LD score estimator was derived under the assumption that only direct genetic effects contribute to heritable trait variation. In this manuscript we show that LD score estimators are biased by predictable amounts in the presence of indirect genetic effects. We demonstrate how genomic structural equation modelling can be used to obtain unbiased estimates of the variance components and their standard errors even in the presence of cryptic relatedness. The corollary is that unbiased estimates of the proportion of trait variance due to direct and indirect genetics effects and their covariances can be obtained from marginal summary results GWAS data.

## Introduction

Linkage disequilibrium (LD) score regression is a statistical method widely used in genome-wide association studies (GWAS) to investigate the genetic architecture of complex traits and diseases using genome-wide summary results statistics. By leveraging patterns of LD between genetic variants in reference databases, LD score regression can estimate the heritability tagged by genetic variants on SNP microarrays while accounting for potential confounding due to population stratification and other sources of genomic inflation. Univariate LD score regression is used to estimate the SNP-based heritability of an individual trait ^1^, whereas bivariate LD score regression extends this framework to estimate the genetic correlation between two traits, quantifying the extent to which they share common genetic influences ^2^. Together, these approaches have provided valuable insights into the genetic architecture of complex traits and the extent of their shared genetic basis ^3^.

LD score regression estimators are derived under the assumption that only direct genetic effects (i.e. the effect of one’s own genome on one’s own phenotype) contribute to heritable trait variation. However, it is well known that many traits are also subject to indirect genetic effects from related individuals. For example, perinatal traits like birthweight are subject to influences from both maternal and fetal genomes ^4–6^, whereas many socially patterned traits like educational attainment are substantially influenced by offspring, maternal and paternal genomes ^7^. This means that the test statistics reported in marginal summary results GWAS data may not only reflect direct genetic effects on traits, but indirect genetic effects as well. Consequently, estimates of SNP heritability and genetic correlation from LD score regression may be biased. As far as we are aware, explicit derivation of the consequences of indirect genetic effects on the properties of the LD score estimators has not been published in the literature to date.

In this manuscript we derive univariate and bivariate LD score estimators under the assumption that direct and indirect maternal and paternal genetic effects contribute to trait variation. We demonstrate how estimates of SNP heritability and genetic correlation are biased by predictable amounts and confirm our derivations through simulation. We also show how the intercept from bivariate LD score regression is related to the sampling correlation between marginal regression coefficients from the contributing GWAS and consequently can be used to estimate the sampling variance and covariance of direct and indirect genetic effects and linear combinations of these ^8^. We show that this holds true for sampling schemes involving genotyped parent-offspring trios/duos, designs where genotyped individuals report both their own and their offspring’s trait, and combinations of the two. We show how it is possible to recover the magnitude and **O**rigin of **D**irect and **IN**direct Effects both at the individual SNP level and across the genome using a simple genomic structural equation model (gSEM) ^9^ we have adapted from previous work ^10^ and which we have christened the **ODIN** gSEM ^10^.

### The LD score regression model

In univariate LD score regression, chi-square statistics at each genetic marker are regressed on their corresponding LD score across the genome using a weighted linear regression model:

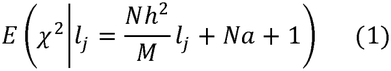

where *N* is the sample size, and *M* is the number of SNPs, such that 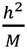 is the average heritability explained per SNP. The regressor *l*_*j*_ is the LD score which measures the amount of linkage disequilibrium between a genetic variant and all other SNPs in a defined genomic region. More formally, the LD score of SNP *j* is:

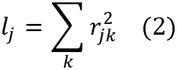

where 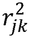 is the squared correlation in allele counts between SNPs *j* and *k*, and the sum is taken over SNPs within a specified genomic region (often within a certain physical distance). Equation (1) shows that the slope of the regression is related to SNP heritability of the trait. The “a” term quantifies bias in the data from e.g. population stratification that is assumed to be unrelated to local LD scores and therefore contributes to the intercept.

Bivariate LD score regression extends this framework to estimate the genetic correlation between traits given summary results data from two GWAS. The cross-product of Z scores at each marker are regressed on the LD score also using a weighted linear regression model:

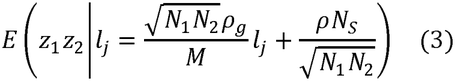

where *M* is the number of genetic markers, *N*_1_ is the sample size of the GWAS for the first trait, *N*_2_ is the sample size for the GWAS of the second trait, *N*_*s*_ is the number of individuals overlapping between the GWAS, *ρ*_*g*_ is the genetic covariance between traits, *l*_*j*_ is the LD score as defined before and *ρ* is the phenotypic correlation among the *N*_*s*_ overlapping samples.

As can be seen from equation (3), the slope of the regression is related to the genetic covariance between traits, whilst the intercept is related to degree of sample overlap between the two GWAS and the phenotypic correlation across the traits. Sample overlap induces a spurious correlation between *z*_1*j*_ and *z*_2*j*_, leading to an upward inflation of their product, *z*_1*j*_*z*_2*j*_. However, this inflation is expected to be consistent across all genetic markers and independent of the LD Score. Consequently, sample overlap influences only the regression intercept, leaving the slope—and therefore the estimates of genetic correlation, unbiased. Likewise, shared population stratification is expected to primarily affect the intercept, with minimal influence on the slope, given the weak correlation between the LD Score and genetic drift ^1^.

### The LD Score model under direct and indirect genetic effects yields biased estimates of SNP heritability and genetic covariance

In the Supplementary Materials we derive univariate and bivariate LD score estimators assuming that traits are a function of direct genetic effects, indirect maternal genetic effects and indirect paternal genetic effects. We assume random mating throughout. We show that SNP heritability estimates from a univariate LD score regression analysis of a GWAS of own phenotype on own genotype are biased in the presence of indirect genetic effects (Supplementary Materials Section S1 to S6). Assuming the absence of biases like population stratification, we show that the expected chi-square statistic given the LD score is Here is the exact text from the second page, formatted with italics, subscripts, and superscripts so you can copy and paste it directly into Microsoft Word: more complicated than the traditional LD score estimator under a model including indirect genetic effects i.e.:

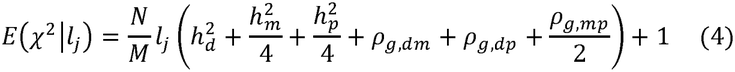

Where 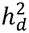 is the proportion of trait variance due to indirect maternal genetic effects, 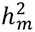 is the proportion of trait variance due to indirect maternal genetic effects, 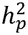 is the proportion of variance due to paternal genetic effects, *ρ*_*g,dm*_ is the genetic covariance between direct and maternal genetic effects, *ρ*_*g,dp*_ is the genetic covariance between direct and paternal genetic effects, and *ρ*_*g,mp*_ is the genetic covariance between indirect maternal and paternal genetic effects (Supplementary Materials Section S3). Thus, estimates of the SNP heritability (due to direct genetic effects) are potentially contaminated by many other variance components. Analogous formulae can easily be derived for other marginal regressions including the regression of offspring phenotype on maternal or paternal genotype (Supplementary Materials Section S5 and S6).

Likewise, the bivariate LD score estimator is also biased under a model which includes indirect genetic effects. The exact form of the estimator depends on which marginal GWAS are being analyzed and the underlying structure of the data contributing to the GWAS. For example, let’s imagine the first GWAS involves the regression of own phenotype on own genotype in a sample of mothers. Let’s also imagine, a second GWAS that involves regressing offspring phenotype on maternal genotype. Let’s imagine that a proportion of the genotyped individuals in this second GWAS are the mothers of the genotyped individuals in the first GWAS. This would happen where we have genotyped mother offspring pairs where the offspring’s phenotype has been measured (we denote the number of these overlapping individuals across the GWAS as *N*_*MO*_). Thus, the first and second GWAS contain a proportion of phenotypic measurements on the same individual, as well as a proportion of genotypes belonging to related individuals. If we were to perform bivariate LD score regression on the summary results of the two marginal GWAS, we might naively think that the slope would provide estimates of the genetic covariance/correlation between indirect maternal and direct genetic effects on the phenotype. However, in the Supplementary Materials (Supplementary Materials Section S7 to S9), we show that the expected cross product of Z scores from the results of these regressions given the LD score is:

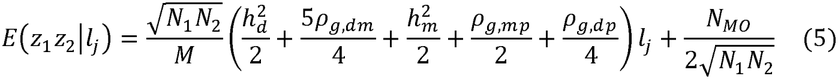

In other words, the slope of bivariate LD score regression is not simply related to the genetic covariance between indirect maternal and direct genetic effects but contains many other components. Analogous formulae exist for marginal GWAS involving fathers and offspring as well as GWAS involving offspring phenotype regressed on maternal and paternal genotypes (also derived in the Supplementary Materials Section S7, S10 and S11).

The bivariate estimator can also be derived in the case of structures involving genotyped individuals who report their own phenotype and that of their offspring. An example of this type of structure are genotyped mothers in the UK Biobank who report their own and their offspring’s birthweight ^5,6,11^. Let’s say the first GWAS involves regressing mothers’ own phenotype on her own genotype. Let’s say the second GWAS involves regressing her offspring’s phenotype on maternal genotype. The first and second GWAS therefore contain genotypes of the same individual (the mothers), as well as the phenotypes of related individuals (the mother and her offspring). In the Supplementary Materials, we show that the expected cross product of Z scores from the results of these regressions given the LD score is:

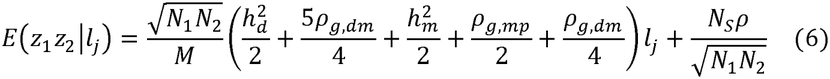

where *N*_*s*_ is the number of mothers present in both the first and second GWAS, and *ρ* is the phenotypic correlation between the trait in mothers and their offspring (Supplementary Materials Section S12 and S13). Interestingly, the expectation of the slope is the same as in the case of genotyped mother-offspring pairs, although the intercept is slightly different. In other words, estimates of the slope do not change across the different sampling designs, but the intercept does. In all cases, the intercept approximates the sampling correlation of the regression coefficients from the contributing GWAS (see Supplementary Materials Section S14). This latter fact provides formal justification for using estimates of the intercept of bivariate LD score regression to derive sampling variances of various statistics ^8^.

Finally, since the expectations in the Supplementary Materials are a linear sum of their components, it follows that the LD score estimator under a mixture of different sampling structures is equal to a weighted mixture of the two previous equations (i.e. in the case of a mixture of genotyped mother-offspring pairs, genotyped mothers who report their own and their offspring’s phenotype, and completely unrelated individuals):

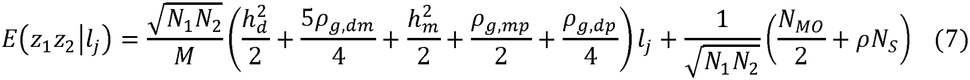

### Genomic structural equation modelling can recover unbiased estimates of variance components and genetic covariances and correlations

We assume that summary results data is available for marginal tests of own phenotype on own genotype, offspring phenotype on maternal genotype, and offspring phenotype on paternal genotype. The ODIN gSEM presented in Figure 1 can recover correct estimates of parameters as well as simultaneously accounting for cryptic relatedness across the marginal GWAS. To see that this is the case, the expected genetic variances and covariances under Figure 1 (which can be obtained by e.g. path tracing rules ^12,13^ are:

**Figure 1.**
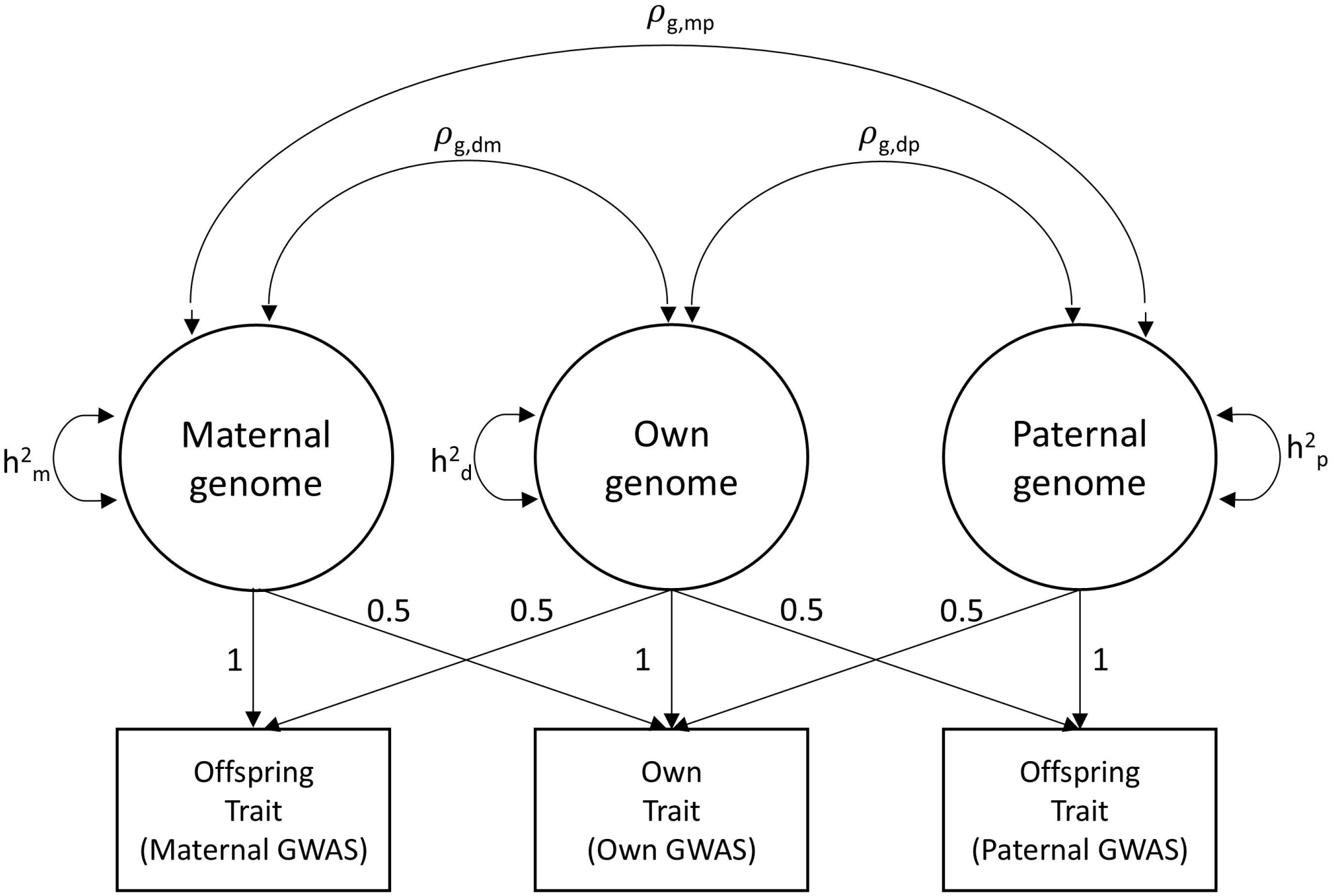
The ODIN gSEM for partitioning tagged genetic variation in a trait into indirect maternal, indirect paternal and direct components and their covariances. The quantities represented by the square boxes are derived from a marginal GWAS of own phenotype regressed on own genotype (“Own GWAS”), a GWAS of offspring phenotype regressed upon the genotype of their mother (“Maternal GWAS”), and a GWAS of offspring phenotype regressed upon the genotype of their father (“Paternal GWAS”). The variances of each of these quantities are in fact the (biased) SNP heritability estimates obtained from running univariate LD score regressions on the Own GWAS (gvar_own_), the maternal GWAS (gvar_mat_), and the paternal GWAS (gvar_pat_). We have deliberately labelled these quantities in the main text and Supplementary Materials as (standardized) genetic variances “gvar” (rather than SNP heritabilities) to better differentiate them from the underlying parameters we are trying to estimate. The (biased) genetic covariances between the variables proxied by the marginal GWAS are derived from bivariate LD score regression (which we label as gcov_own,nat_, gcov_own,pat_, gcov_mat,pat_). The gSEM partitions the standardized genetic variances into a portion due to direct effects from one’s own genome (h^2^ _d_), indirect genetic effects from the maternal genome (h^2^_m_), indirect genetic effects from the paternal genome (h^2^_p_) and the genetic covariances between these components. The gSEM also provides estimates of the genetic covariance between direct and indirect maternal genetic effects (ρ_g,dm_), the covariance between direct and indirect paternal genetic effects (ρ_g,dp_), and the covariance between indirect maternal and paternal genetic effects (ρ_g,mp_). Random mating is assumed.

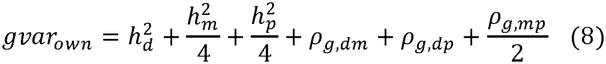

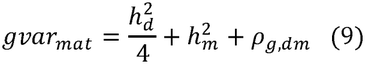

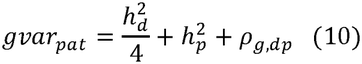

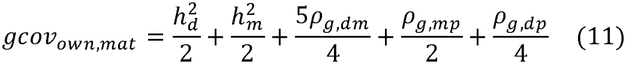

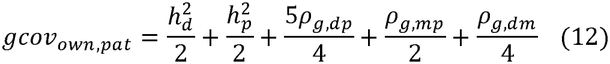

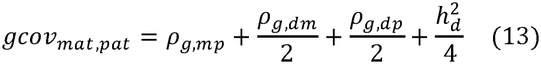

where gvar_own_, gvar_mat_ and gvar_pat_ are the (biased) SNP heritability estimates from the univariate LD score regression analyses of the marginal GWAS, and gcov_own,nat_, gcov_own,pat_, gcov_mat,pat_ are the (biased) genetic covariance estimates from bivariate LD score regression analyses of the pairwise combinations of the marginal GWAS.

These expected values under the gSEM model in Figure 1 correspond to the quantities obtained after performing univariate and bivariate LD score regression respectively on the contributing marginal GWAS (i.e. equations 4 through 7). Thus, the ODIN gSEM in Figure 1 can be used to obtain unbiased estimates of SNP heritabilities and genetic covariances, and the derivations in the Supplementary Materials provide explicit justification its use. Estimating the variance components in gSEM has the additional advantage that sampling variances and covariances of the SNP heritabilities and genetic covariances are automatically accounted for in the model fitting process. In the Supplementary Materials we provide code to fit ODIN gSEMs as well as an alternative way of estimating these parameters (Supplementary Materials S15 through S17).

### Data Simulation

We performed data simulations to confirm the bias in estimates of SNP heritability and genetic correlations under a model of direct and indirect maternal and paternal genetic effects. For our simulations we used LD matrices, LD scores and allele frequencies from the 1000Genomes reference panel for individuals of European ancestry at chromosomes 16-22 ^14^. For each simulation replicate we simulated three GWAS summary statistics: (1) GWAS of own phenotype on own genotype, (2) GWAS of offspring phenotype on maternal genotype and (3) GWAS of offspring phenotype on paternal genotype. We then performed a bivariate LD score regression between each GWAS ^1,2^ to assess the influence of direct and indirect genetic effects on the LDSC intercept and slope estimates. We subsequently fit the ODIN gSEM presented in Figure 1 to the three GWAS summary statistics to demonstrate the model provides unbiased estimates of heritability and genetic correlation attributable to direct and indirect genetic effects while simultaneously accounting sample overlap between the GWAS. LDSC and gSEM were performed using the R package GenomicSEM ^9^.

The M x 1 vectors of true direct offspring, indirect maternal and indirect paternal genetic effects, (***β***_***d***_, ***β***_***m***_ and ***β***_***p***_) were each drawn from a point-normal distribution. This is a two-component mixture distribution with a spike a zero, reflecting a polygenic architecture in which most SNPs have no effect on the trait. Causal SNPs with non-zero effects were drawn from 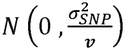, with ***v*** = 2***p***(1 − ***p***) being the vector of SNP variances with allele frequencies **p**. We fix the proportion of phenotypic variance explained by each causal SNP 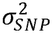, so that the number of non-zero SNPs follows from the heritability: 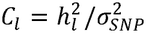 for *l* ∈ (*d, m, p*). For a simulated non-zero genetic covariance between two effect types (e.g. *σ*_*dm*_, *σ*_*dp*_, *σ*_*mp*_), we constructed sets of shared causal SNPs. The number of shared SNPs was given by the absolute value of the genetic covariance between effect types divided by 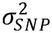. Shared causal SNPs were then sampled randomly, with effects at each shared SNP drawn from the distribution described above and assigned to both effect types, with the sign reversed when the genetic covariance was negative.

GWAS summary statistics were then simulated by sampling the corresponding marginal effect estimates, 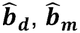 and 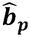, from the following joint 3M-dimensional normal distribution:

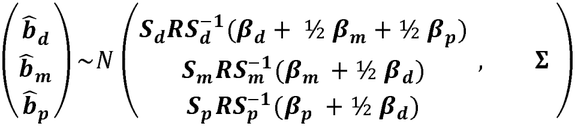

where ***S***_***d***_, ***S***_***m***_ and ***S***_***p***_ are diagonal matrices of the standard errors of 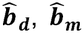 and 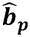 with ***S*** = blockdiag(***S***_***d***_, ***S***_***m***_, ***S***_***p***_) being the 3*M* × 3*M* matrix combining them and ***R*** the SNP correlation (LD) matrix for J SNPs. The 3*M* × 3*M* variance-covariance matrix of 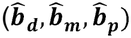 is given by

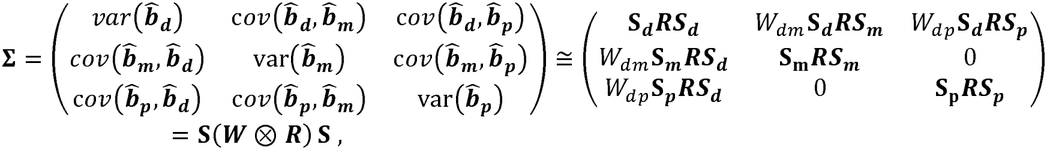

for 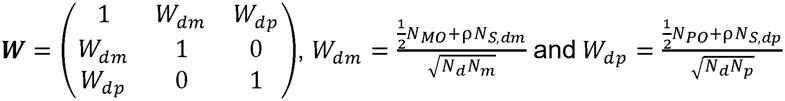

To sample the marginal SNP effects in a computationally efficient manner, we leveraged the Kronecker structure of the variance-covariance matrix. Within each approximately independent LD block, we eigen-decomposed R into ***R*** = ***R***^1/2^ ***R***^1/2′^ and Cholesky-decomposed *W* into 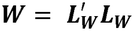. We then drew ***u***, a M × 3 matrix of independent *N*(0,1) values to form ***E*** = (***E***_***d***_, ***E***_***m***_, ***E***_***p***_) = ***R***^1/2^ ***u L***_***W***_.

The estimated marginal SNP effects were therefore given by

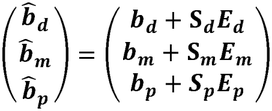

Their corresponding standard errors were given by 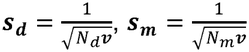 and 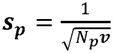

The sample size for each of the GWAS was *N* = *N*_*d*_ = *N*_*m*_ = *N*_*p*_ = 200,000. Sample overlap between both own GWAS - maternal GWAS and own GWAS – paternal GWAS was set to a proportion of the sample size (*P*_*overlap*_ = 0, 0.25 or 0.5), with 40% of overlapping individuals owing to genotyped mother (father)-offspring pairs and 60% to mothers (fathers) that report both their own and offspring’s phenotypes such that *N*_*MO*_ = *N*_*PO*_ = 0.4 × *P*_*overlap*_ × *N* and *N*_*S,dm*_ = *N*_*S,dp*_ = 0.6 × *P*_*overlap*_ × *N*.

Across simulation scenarios, we varied the correlation between own and offspring phenotype (assuming the same correlation for both mothers and fathers; *ρ* = 0, 0.25, 0.5); direct offspring heritability 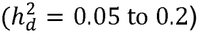, and indirect maternal and paternal heritability 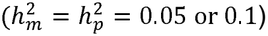; the genetic correlation between direct offspring and indirect effects (*r*_*g,dm*_ = *r*_*g,dp*_ = −0.2, 0, 0.2) and between maternal and paternal indirect genetic effects (*r*_*g,mp*_ = −0.2, 0, 0.2). Each scenario was simulated 1,000 times.

### Simulation Results

Across all simulation scenarios, the observed LDSC estimates of the univariate and bivariate LDSC intercept, heritability and the genetic correlation, tracked their theoretical values (Figure 2). The univariate LDSC intercepts for own, maternal and paternal GWAS were centred on one across all simulation scenarios and were not influenced by sample overlap. Similarly, the bivariate LDSC intercept between maternal and paternal GWAS was not influenced by sample overlap and was centred on zero across all simulation scenarios. The bivariate LDSC intercept between own and maternal GWAS (and own and paternal GWAS) was centred on zero when there was no sample overlap and increased with increasingly sample overlap and increasing phenotypic correlation between own and offspring phenotype, as expected.

**Figure 2.**
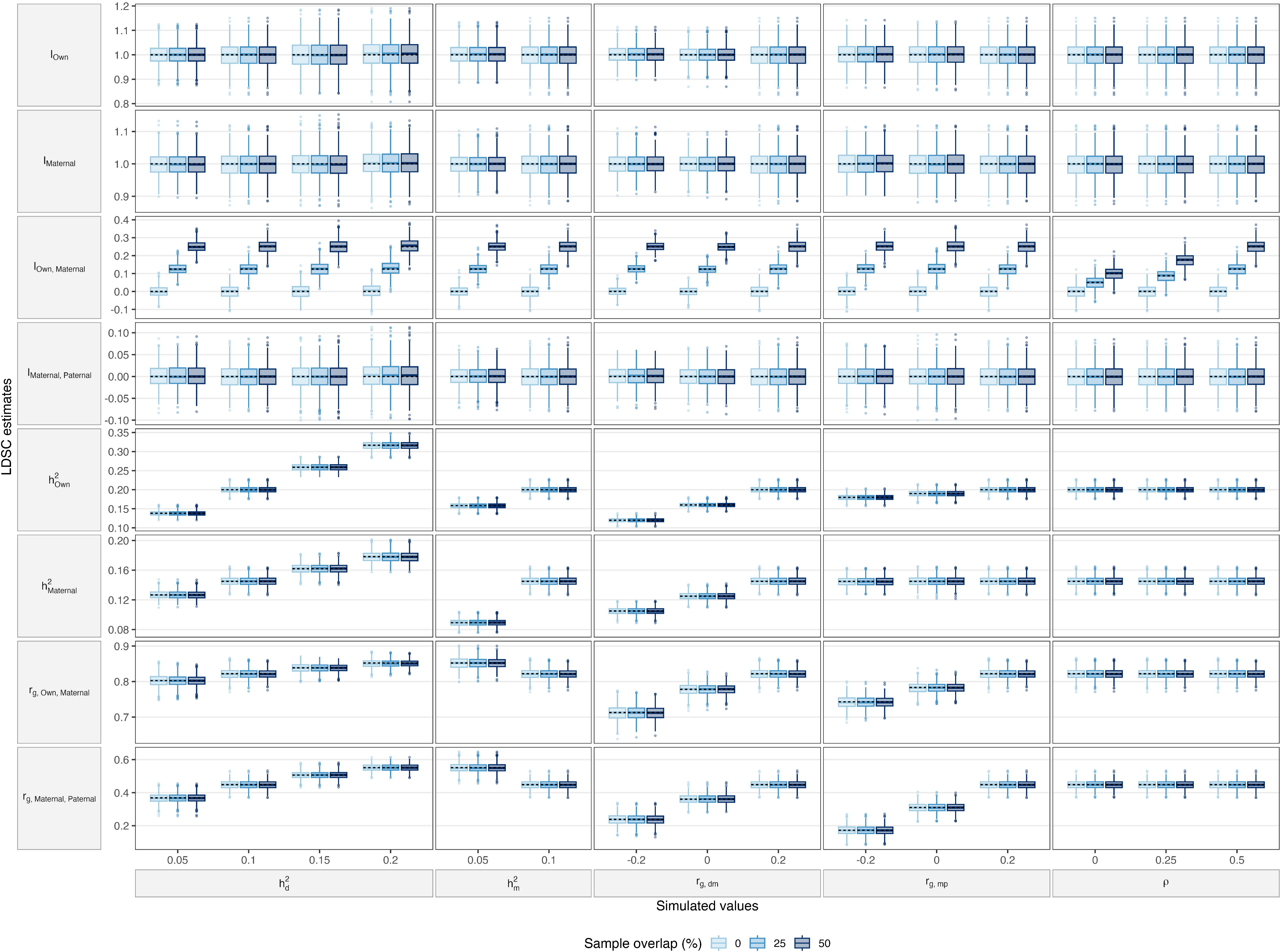
LDSC estimates across simulation scenarios under a model of direct and indirect maternal and paternal genetic effects. Each row depicts an estimated LDSC parameter value on the y-axis: the intercept from a univariate LD score regression of the GWAS of own phenotype (I_Own_), the GWAS of maternal genotype on offspring phenotype (I_Maternal_), the intercept from a bivariate LD score regression of own and maternal GWAS (I_Own,Maternal_) and of maternal and paternal GWAS (I_Maternal, Paternal_), the SNP heritability estimated from the GWAS of own phenotype (h^2^_Own_), and the GWAS of maternal genotype on offspring phenotype (h^2^_Maternal_) and the estimated genetic correlation from a bivariate LD score regression of own and maternal GWAS (r_g, Own,Maternal_) and of maternal and paternal GWAS (r_g, Maternal,Paternal_). For brevity, we omit estimates of the LDSC intercept and SNP heritability for the GWAS paternal genotype on offspring phenotype, and genetic correlation between this and the GWAS of own phenotype as these mirror the maternal estimates. Each column varies one simulation parameter value on the x-axis: direct offspring heritability (h^2^_d_), indirect maternal genetic heritability 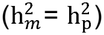, genetic correlation between direct and indirect maternal effect (r_g,dm_ = r_g,dp_), genetic correlation between indirect maternal and paternal effects (r_g,mp_) and phenotypic correlation between own and offspring phenotype (ρ). Colours represent varying values of sample overlap between own and offspring GWAS (0%, 25% and 50% sample overlap), assuming the same degree of sample overlap between own GWAS and each of maternal and paternal GWAS. We examined the influence of each GWAS simulation parameter individually, while fixing the remaining parameters at 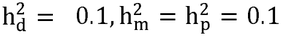, r_G,dm_ = r_G,dp_ = 0.2, r_G,mp_ = 0.2, ρ = 0.5, N_d_ = N_m_ = N_p_ = 200,000. Boxes show the median and interquartile range across 1,000 simulation replicates. Dashed lines show the expected values of the LDSC estimates.

The heritability of own GWAS was biased in the presence of non-zero indirect maternal and paternal effects and increased with increasing genetic correlation between direct and indirect maternal genetic effects and between indirect maternal and paternal genetic effects. Similarly, the heritability of maternal and paternal GWAS was biased in the presence of non-zero direct genetic effects and increased with increasing genetic correlation between direct and indirect maternal genetic effects. Sample overlap did not influence estimates of heritability or genetic correlation, nor did the correlation between own and offspring phenotype (Figure 2).

ODIN gSEM recovered the simulated genetic variance and genetic correlation values under a model of direct and indirect maternal and paternal effects (Figure 3). Sample overlap between own and maternal (and paternal) GWAS did not bias the estimates.

**Figure 3.**
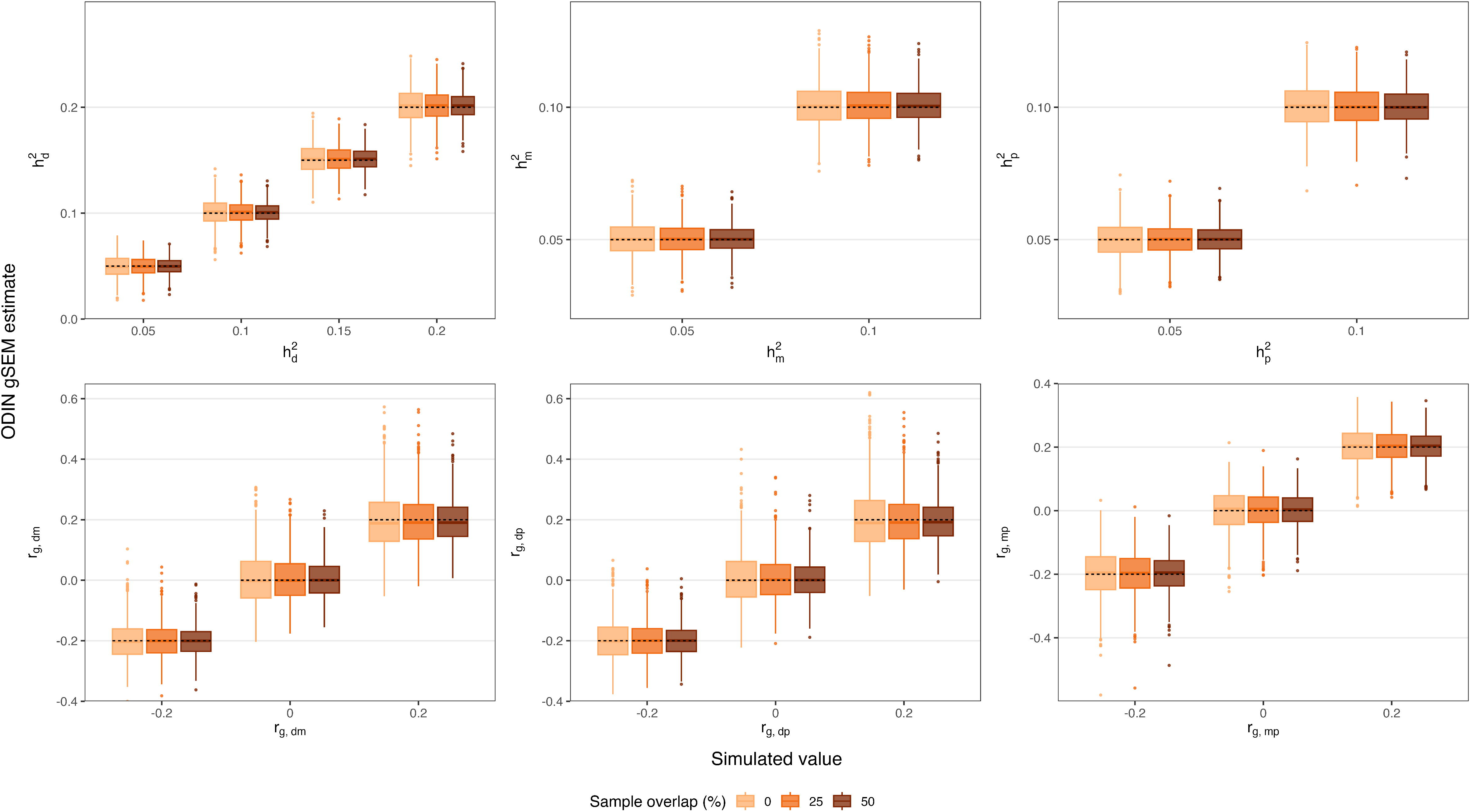
ODIN gSEM estimates across simulation scenarios under a model of direct and indirect maternal and paternal genetic effects. Estimates of genetic variance due to direct effects from one’s own genome (h^2^_d_), indirect genetic effects from the maternal genome (h^2^_m_), indirect genetic effects from the paternal genome (h^2^_p_) are displayed in the top row. Estimates of genetic correlation between these components are displayed in the bottom row including that between direct and indirect maternal genetic effects (r_g,dm_), between direct and indirect paternal genetic effects (r_g,dp_), and between indirect maternal and paternal genetic effects (r_g,mp_). Simulated true values are presented on the x-axis. Colours represent varying values of sample overlap between own and maternal/paternal GWAS (0%, 25% and 50% sample overlap), assuming the same degree of sample overlap between own GWAS and each of maternal and paternal GWAS. We examined the influence of each GWAS simulation parameter individually, while fixing the remaining parameters at h^2^_d_ = 0.1, 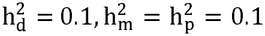, r_G,dm_ = r_G,dp_ = 0.2, r_G,mp_ = 0.2, ρ = 0.5, N_d_ = N_m_ = N_*p*_ = 200,000. Boxes show the median and interquartile range across 1,000 simulation replicates. Dashed lines show the expected values of the ODIN gSEM estimates.

## Discussion

In this manuscript we have demonstrated mathematically that estimates of SNP heritability and genetic correlation obtained from LD score regression are biased by predictable amounts in the presence of indirect maternal and/or paternal genetic effects. We then subsequently confirmed our mathematical derivations by simulation. We have also shown how the true underlying variance components and estimates of their standard errors can be recovered using gSEM ^9^. Although estimates can also be obtained by solving equations 8 through 13, we argue that parameterizing the model in gSEM provides some advantages-particularly for users who may be less mathematically facile.

First, it is easy to modify the gSEM to contain fewer or more GWAS (e.g. Supplementary Figure 1). Provided the model is specified correctly, and the underlying assumptions met, gSEM should automatically estimate unbiased parameters and their standard errors without the user having to perform any mathematical derivations. Second, it is easy to augment the basic ODIN gSEM to include SNP effects (Supplementary Figure 2). It is then possible to test a broad range of one, two and three degree of freedom tests that are suitable for locus discovery and/or locus characterization whilst automatically accounting for sample overlap. For example, the ODIN gSEM can be augmented to characterise whether a SNP affects a trait through direct or indirect genetic effects (Supplementary Figure 2). Here the significance of each of the coefficients can be used as a “conditional” test to ascertain whether the SNP is associated with the trait through direct, maternal and/or paternal genetic effects. This is similar to the conditional test of association performed in the DINGO software package using an appropriately weighted linear model ^8^. The augmented ODIN gSEM is also useful for locus detection. For example, say that there is little evidence for the existence of indirect genetic effects, but there exist “maternal” and “paternal” GWAS summary results statistics. A model can be fit where the *β*_*m*_ and *β*_*p*_ parameters are fixed to zero, and the *β*_*d*_ component tested for significance (Supplementary Figure 3). This provides a way of combining summary results data from GWAS where mothers/fathers report on their offspring’s phenotype whilst simultaneously taking into account any (cryptic) sample overlap across the GWAS. This sort of model has proved useful in the Early Growth Genetics consortium where genotyped mothers have been asked to report on their offspring like birthweight but are not present in a GWAS of “own birthweight” analysis themselves ^8^.

It’s also possible to perform two and three degree of freedom tests that evaluate the significance of *any* of the paths from SNP to phenotype. For example, in the case of perinatal traits it may make sense to set the *β*_*p*_ path to zero and jointly test the *β*_*d*_ and *β*_*m*_ paths for significance. This sort of test can be powerful particularly when direct and indirect effects may be in opposite directions as is common with some perinatal phenotypes ^5,8^. In this case, the sampling variance and covariances can be obtained from gSEM, and the tests formulated as Wald tests. If only two GWAS are available (e.g. a GWAS of own phenotype on own genotype, and a GWAS of offspring phenotype on maternal genotype), it is possible to modify the model to incorporate this possibility.

Third, assuming that binary traits reflect variation on an underlying scale of continuous liability ^15^, gSEM provides an easy way to estimate quantities on this scale without explicitly having to perform scale transformations ^9^. Fourth, the model can be easily adapted to analyse traits of mothers during pregnancy like pre-eclampsia/gestational weight gain, where the offspring’s genome is known to exert effects on the mother’s risk of the condition ^16,17^(Supplementary Figure 4). Finally, it is also possible to decompose the genetic covariance between different phenotypes into direct and indirect effects using multivariate extensions of the model. For example, Moen et al. used gSEM to partition genetic covariance between birthweight and cardiometabolic traits into maternal and fetal components to investigate the Developmental Origins of Health and Disease (DOHaD) ^18^. Again, the gSEM parameterization should produce unbiased parameter estimates provided the underlying model is correct.

All the usual limitations of LD score regression apply *mutatis mutandis* to our model. For example, LD score regression and our extension of the basic model assume random mating. Whilst this might (approximately) be true for many perinatal traits, it almost certainly will not be the case for other traits exhibiting indirect maternal/paternal genetic effects such as educational attainment and intelligence ^19^. Consequently, variance component estimates are likely to be biased in the presence of assortment ^20^. Our model also assumes the absence of genetic imprinting and indirect sibling effects. It is likely that similar models can be written to account for these two possibilities.

In conclusion, estimates of SNP heritability and genetic correlation from LD score regression are biased by predictable amounts in the presence of indirect genetic effects. The ODIN gSEM can be used to resolve unbiased estimates of the underlying variance components whilst accounting for cryptic sample overlap.

## Acknowledgements

D.M.E. and this work were supported by an NHMRC Investigator grant (APP2017942). Thanks to Kym Mai Nguyen for help in transcribing equations from handwritten paper to Word. Thanks to Loic Yengo and Peter Visscher for helpful discussions.

## Notes

### Competing Interest Statement

The authors have declared no competing interest.

