## Supplementary Materials for "LD score regression estimates are biased when indirect genetic effects contribute to trait variation"

### S1. Univariate LD Score regression model under direct and indirect genetic effects

We begin by assuming that additive direct genetic effects, indirect additive maternal genetic effects and indirect additive paternal genetic effects influence the trait. We assume the following underlying random effects model in the population where $\boldsymbol{Z}_{\boldsymbol{m}}$ and $\boldsymbol{Z}_{\boldsymbol{p}}$ are independent:

$$\boldsymbol{y}=\boldsymbol{X\beta}+\boldsymbol{Z}_{\boldsymbol{m}}\boldsymbol{\gamma}_{\boldsymbol{m}}+\boldsymbol{Z}_{\boldsymbol{p}}\boldsymbol{\gamma}_{\boldsymbol{p}}+\boldsymbol{\delta}$$

where

**y** is an N x 1 matrix of standardized phenotypes where N is the number of unrelated individuals

**X** is an N x M matrix of genotypes in the individual that have been standardized to mean zero and variance one, where M is the number of markers across the entire genome influencing the trait

$\boldsymbol{\beta}$ is an M x 1 column vector of per-standardized direct additive genotype effect sizes

**Z_m_** is an N x M matrix of genotypes in the individual’s mother (not observed) that have been standardized to mean zero and variance one, where M is the number of markers across the entire genome influencing the trait

$\boldsymbol{\gamma}_{\boldsymbol{m}}$ is an M x 1 column vector of per-standardized indirect maternal additive genotype effect sizes

**Z_p_** is an N x M matrix of genotypes in the individual’s father (not observed) that have been standardized to mean zero and variance one, where M is the number of markers across the entire genome influencing the trait

$\boldsymbol{\gamma}_{\boldsymbol{p}}$ is an M x 1 column vector of per-standardized indirect paternal additive genotype effect sizes

$\boldsymbol{\delta}$ is an N x 1 column vector of errors representing residual effects

and

$$cov(\boldsymbol{\beta},\boldsymbol{\gamma}_{\boldsymbol{m}},\boldsymbol{\gamma}_{\boldsymbol{f}})=\frac{1}{M}\left( \begin{matrix} h_{d}^{2}\boldsymbol{I}_{\boldsymbol{M}} & \rho_{g,dm}\boldsymbol{I}_{\boldsymbol{M}} & \rho_{g,dp}\boldsymbol{I}_{\boldsymbol{M}} \\ \rho_{g,dm}\boldsymbol{I}_{\boldsymbol{M}} & h_{m}^{2}\boldsymbol{I}_{\boldsymbol{M}} & \rho_{g,mp}\boldsymbol{I}_{\boldsymbol{M}} \\ \rho_{g,dp}\boldsymbol{I}_{\boldsymbol{M}} & \rho_{g,mp}\boldsymbol{I}_{\boldsymbol{M}} & h_{p}^{2}\boldsymbol{I}_{\boldsymbol{M}} \end{matrix} \right)$$

$$var(\boldsymbol{\delta})={(1-h_{d}^{2}-h_{m}^{2}-h_{p}^{2}-\rho_{g,dm}-\rho_{g,dp})\boldsymbol{I}}_{\boldsymbol{N}}$$

where **I_k_** is an identity matrix of rank k, $h_{d}^{2}$ is the proportion of variance due to direct genetic effects (heritability), $h_{m}^{2}$ is the proportion of variance due to indirect maternal genetic effects, ), $h_{p}^{2}$ is the proportion of variance due to indirect paternal genetic effects, and $\rho_{g,dm}$, $\rho_{g,dp}$, and $\rho_{g,mp}$ are the covariance between direct and indirect maternal genetic effects, direct and indirect paternal genetic effects, and indirect maternal and indirect paternal genetic effects respectively.

### S2. Derivation of the variance of a phenotype (y) influenced by direct and indirect genetic effects

Use the definitions from the previous section. In the below derivations, we assume that all quantities that have not been bolded represent scalar quantities.

$$var(y)=cov\left( {\sum_{j} X_{j}\beta}_{j}+{\sum_{j} Z_{m,j}\gamma}_{m,j}+{\sum_{j} Z_{p,j}\gamma}_{p,j}+\delta,{\sum_{j} X_{j}\beta}_{j}+{\sum_{j} Z_{m,j}\gamma}_{m,j}+{\sum_{j} Z_{p,j}\gamma}_{p,j}+\delta\right)$$

$$=var\left( {\sum_{j} X_{j}\beta}_{j} \right)+var\left( {\sum_{j} Z_{m,j}\gamma}_{m,j} \right)+var\left( {\sum_{j} Z_{p,j}\gamma}_{p,j} \right)+2cov\left( {\sum_{j} X_{j}\beta}_{j},{\sum_{j} Z_{m,j}\gamma}_{m,j} \right)+2cov\left( {\sum_{j} X_{j}\beta}_{j},{\sum_{j} Z_{p,j}\gamma}_{p,j} \right)+2cov\left( {\sum_{j} Z_{m,j}\gamma}_{m,j},{\sum_{j} Z_{p,j}\gamma}_{p,j} \right)+var\left( \delta\right)$$

$$={h_{d}}^{2}+{h_{m}}^{2}+{h_{p}}^{2}+\rho_{g,dm}+\rho_{g,dp}+var\left( \delta\right)$$

i.e. since

$$var\left( {\sum_{j} X_{j}\beta}_{j} \right)$$

$$=E\left( \left( {\sum_{j} X_{j}\beta}_{j} \right)\left( {\sum_{j} X_{j}\beta}_{j} \right) \right)$$

$$=\sum_{j} \sum_{k} E(X_{j}X_{k}\beta_{j}\beta_{k})$$

$$=\sum_{j} E({X_{j}}^{2}{\beta_{j}}^{2})$$

$$=\sum_{j} E\left( {X_{j}}^{2} \right)E({\beta_{j}}^{2})$$

$$={h_{d}}^{2}$$

Likewise,

$$var\left( {\sum_{j} Z_{m,j}\gamma}_{m,j} \right)$$

$$={h_{m}}^{2}$$

and

$$var\left( {\sum_{j} Z_{p,j}\gamma}_{p,j} \right)$$

$$={h_{p}}^{2}$$

by a similar argument.

And finally,

$$cov\left( {\sum_{j} X_{j}\beta}_{j},{\sum_{j} Z_{m,j}\gamma}_{m,j} \right)$$

$$=E\left( \left( {\sum_{j} X_{j}\beta}_{j} \right)\left( {\sum_{j} Z_{m,j}\gamma}_{m,j} \right) \right)$$

$$=\sum_{j} \sum_{k} E(X_{j}Z_{m,k}\beta_{j}\gamma_{m,k})$$

$$=\sum_{j} E(X_{j}Z_{m,j}\beta_{j}\gamma_{m,j})$$

$$=\sum_{j} E\left( X_{j}Z_{m,j} \right)E(\beta_{j}\gamma_{m,j})$$

$${=\frac{1}{2}\rho}_{g,dm}$$

and

$$cov\left( {\sum_{j} X_{j}\beta}_{j},{\sum_{j} Z_{p,j}\gamma}_{p,j} \right)$$

$${=\frac{1}{2}\rho}_{g,dp}$$

and

$$cov\left( {\sum_{j} Z_{m,j}\gamma}_{m,j},{\sum_{j} Z_{p,j}\gamma}_{p,j} \right)$$

$$=0$$

by a similar argument.

### S3. Heritability estimates from univariate LD score regression analysis of marginal GWAS are biased in the presence of indirect genetic effects

Assuming the model defined previously for y, the linear regression Z statistics for genotyped SNP j is:

$$z_{j}=\frac{\boldsymbol{X}_{\boldsymbol{j}}^{\boldsymbol{T}}\boldsymbol{y}}{\sqrt{N}}$$

We are interested in calculating the expectation of the square of the Z score (i.e. the chi-square statistic with one degree of freedom):

$$E(z_{j}^{2})=E(E(z_{j}^{2}|\boldsymbol{X,}\boldsymbol{Z}_{\boldsymbol{m}}\boldsymbol{,}\boldsymbol{Z}_{\boldsymbol{p}}))$$

$$=E\left( E\left( \frac{\boldsymbol{X}_{\boldsymbol{j}}^{\boldsymbol{T}}\boldsymbol{y}}{\sqrt{N}}\frac{\boldsymbol{X}_{\boldsymbol{j}}^{\boldsymbol{T}}\boldsymbol{y}}{\sqrt{N}} | \boldsymbol{X,}\boldsymbol{Z}_{\boldsymbol{m}}\boldsymbol{,}\boldsymbol{Z}_{\boldsymbol{p}} \right) \right)$$

$$=\frac{1}{N}E\left( E\left( \boldsymbol{X}_{\boldsymbol{j}}^{\boldsymbol{T}}\boldsymbol{y}{\boldsymbol{y}^{\boldsymbol{T}}\boldsymbol{X}}_{\boldsymbol{j}} | \boldsymbol{X,}\boldsymbol{Z}_{\boldsymbol{m}}\boldsymbol{,}\boldsymbol{Z}_{\boldsymbol{p}} \right) \right)$$

$$=\frac{1}{N}E\left( E\left( \boldsymbol{X}_{\boldsymbol{j}}^{\boldsymbol{T}}(\boldsymbol{X\beta}+\boldsymbol{Z}_{\boldsymbol{m}}\boldsymbol{\gamma}_{\boldsymbol{m}}+\boldsymbol{Z}_{\boldsymbol{p}}\boldsymbol{\gamma}_{\boldsymbol{p}}+\boldsymbol{\delta}){{(\boldsymbol{X\beta}+\boldsymbol{Z}_{\boldsymbol{m}}\boldsymbol{\gamma}_{\boldsymbol{m}}+\boldsymbol{Z}_{\boldsymbol{p}}\boldsymbol{\gamma}_{\boldsymbol{p}}+\boldsymbol{\delta})}^{T}\boldsymbol{X}}_{\boldsymbol{j}} | \boldsymbol{X,}\boldsymbol{Z}_{\boldsymbol{m}}\boldsymbol{,}\boldsymbol{Z}_{\boldsymbol{p}} \right) \right)$$

$$=\frac{1}{N}E\left( E\left( \boldsymbol{X}_{\boldsymbol{j}}^{\boldsymbol{T}}(\boldsymbol{X\beta}+\boldsymbol{Z}_{\boldsymbol{m}}\boldsymbol{\gamma}_{\boldsymbol{m}}+\boldsymbol{Z}_{\boldsymbol{p}}\boldsymbol{\gamma}_{\boldsymbol{p}}+\boldsymbol{\delta}){(\boldsymbol{\beta}^{\boldsymbol{T}}\boldsymbol{X}^{\boldsymbol{T}}+{\boldsymbol{\gamma}_{\boldsymbol{m}}}^{\boldsymbol{T}}{\boldsymbol{Z}_{\boldsymbol{m}}}^{\boldsymbol{T}}+{\boldsymbol{\gamma}_{\boldsymbol{p}}}^{\boldsymbol{T}}{\boldsymbol{Z}_{\boldsymbol{p}}}^{\boldsymbol{T}}+\boldsymbol{\delta}^{\boldsymbol{T}})\boldsymbol{X}}_{\boldsymbol{j}} | \boldsymbol{X,}\boldsymbol{Z}_{\boldsymbol{m}}\boldsymbol{,}\boldsymbol{Z}_{\boldsymbol{p}} \right) \right)$$

$$=\frac{1}{N}E\left( E\left( \begin{aligned} \boldsymbol{X}_{\boldsymbol{j}}^{\boldsymbol{T}}(\boldsymbol{X\beta}\boldsymbol{\beta}^{\boldsymbol{T}}\boldsymbol{X}^{\boldsymbol{T}}+\boldsymbol{X\beta}{\boldsymbol{\gamma}_{\boldsymbol{m}}}^{\boldsymbol{T}}{\boldsymbol{Z}_{\boldsymbol{m}}}^{\boldsymbol{T}}+\boldsymbol{X\beta}{\boldsymbol{\gamma}_{\boldsymbol{p}}}^{\boldsymbol{T}}{\boldsymbol{Z}_{\boldsymbol{p}}}^{\boldsymbol{T}}+\boldsymbol{X\beta\delta}^{\boldsymbol{T}}+\boldsymbol{Z}_{\boldsymbol{m}}\boldsymbol{\gamma}_{\boldsymbol{m}}\boldsymbol{\beta}^{\boldsymbol{T}}\boldsymbol{X}^{\boldsymbol{T}}+\boldsymbol{Z}_{\boldsymbol{m}}\boldsymbol{\gamma}_{\boldsymbol{m}}{\boldsymbol{\gamma}_{\boldsymbol{m}}}^{\boldsymbol{T}}{\boldsymbol{Z}_{\boldsymbol{m}}}^{\boldsymbol{T}}+\boldsymbol{Z}_{\boldsymbol{m}}\boldsymbol{\gamma}_{\boldsymbol{m}}{\boldsymbol{\gamma}_{\boldsymbol{p}}}^{\boldsymbol{T}}{\boldsymbol{Z}_{\boldsymbol{p}}}^{\boldsymbol{T}}+\boldsymbol{Z}_{\boldsymbol{m}}\boldsymbol{\gamma}_{\boldsymbol{m}}\boldsymbol{\delta}^{\boldsymbol{T}}+\boldsymbol{Z}_{\boldsymbol{p}}\boldsymbol{\gamma}_{\boldsymbol{p}}\boldsymbol{\beta}^{\boldsymbol{T}}\boldsymbol{X}^{\boldsymbol{T}} \\ +\boldsymbol{Z}_{\boldsymbol{p}}\boldsymbol{\gamma}_{\boldsymbol{p}}{\boldsymbol{\gamma}_{\boldsymbol{m}}}^{\boldsymbol{T}}{\boldsymbol{Z}_{\boldsymbol{m}}}^{\boldsymbol{T}} \\ +\boldsymbol{Z}_{\boldsymbol{p}}\boldsymbol{\gamma}_{\boldsymbol{p}}{\boldsymbol{\gamma}_{\boldsymbol{p}}}^{\boldsymbol{T}}{\boldsymbol{Z}_{\boldsymbol{p}}}^{\boldsymbol{T}}+\boldsymbol{Z}_{\boldsymbol{p}}\boldsymbol{\gamma}_{\boldsymbol{p}}\boldsymbol{\delta}^{\boldsymbol{T}}+\boldsymbol{\delta}\boldsymbol{\beta}^{\boldsymbol{T}}\boldsymbol{X}^{\boldsymbol{T}}+\boldsymbol{\delta}{\boldsymbol{\gamma}_{\boldsymbol{m}}}^{\boldsymbol{T}}{\boldsymbol{Z}_{\boldsymbol{m}}}^{\boldsymbol{T}}+\boldsymbol{\delta}{\boldsymbol{\gamma}_{\boldsymbol{p}}}^{\boldsymbol{T}}{\boldsymbol{Z}_{\boldsymbol{p}}}^{\boldsymbol{T}}+\boldsymbol{\delta}\boldsymbol{\delta}^{\boldsymbol{T}}{)\boldsymbol{X}}_{\boldsymbol{j}} \end{aligned} | \boldsymbol{X,}\boldsymbol{Z}_{\boldsymbol{m}}\boldsymbol{,}\boldsymbol{Z}_{\boldsymbol{p}} \right) \right)$$

$$=\frac{1}{N}E\left( \boldsymbol{X}_{\boldsymbol{j}}^{\boldsymbol{T}}\left( \boldsymbol{X}E\left( \boldsymbol{\beta}\boldsymbol{\beta}^{\boldsymbol{T}} \right)\boldsymbol{X}^{\boldsymbol{T}}+\boldsymbol{X}E\left( \boldsymbol{\beta}{\boldsymbol{\gamma}_{\boldsymbol{m}}}^{\boldsymbol{T}} \right){\boldsymbol{Z}_{\boldsymbol{m}}}^{\boldsymbol{T}}+\boldsymbol{X}E\left( \boldsymbol{\beta}{\boldsymbol{\gamma}_{\boldsymbol{p}}}^{\boldsymbol{T}} \right){\boldsymbol{Z}_{\boldsymbol{p}}}^{\boldsymbol{T}}+{\boldsymbol{X}E(\boldsymbol{\beta\delta}}^{\boldsymbol{T}} \right)+\boldsymbol{Z}_{\boldsymbol{m}}E\left( \boldsymbol{\gamma}_{\boldsymbol{m}}\boldsymbol{\beta}^{\boldsymbol{T}} \right)\boldsymbol{X}^{\boldsymbol{T}}+\boldsymbol{Z}_{\boldsymbol{m}}E\left( \boldsymbol{\gamma}_{\boldsymbol{m}}{\boldsymbol{\gamma}_{\boldsymbol{m}}}^{\boldsymbol{T}} \right){\boldsymbol{Z}_{\boldsymbol{m}}}^{\boldsymbol{T}}+\boldsymbol{Z}_{\boldsymbol{m}}E(\boldsymbol{\gamma}_{\boldsymbol{m}}{\boldsymbol{\gamma}_{\boldsymbol{p}}}^{\boldsymbol{T}}){\boldsymbol{Z}_{\boldsymbol{p}}}^{\boldsymbol{T}}+\boldsymbol{Z}_{\boldsymbol{m}}E(\boldsymbol{\gamma}_{\boldsymbol{m}}\boldsymbol{\delta}^{\boldsymbol{T}})+\boldsymbol{Z}_{\boldsymbol{p}}E\left( \boldsymbol{\gamma}_{\boldsymbol{p}}\boldsymbol{\beta}^{\boldsymbol{T}} \right)\boldsymbol{X}^{\boldsymbol{T}}+\boldsymbol{Z}_{\boldsymbol{p}}E\left( \boldsymbol{\gamma}_{\boldsymbol{p}}{\boldsymbol{\gamma}_{\boldsymbol{m}}}^{\boldsymbol{T}} \right){\boldsymbol{Z}_{\boldsymbol{m}}}^{\boldsymbol{T}}+\boldsymbol{Z}_{\boldsymbol{p}}E(\boldsymbol{\gamma}_{\boldsymbol{p}}{\boldsymbol{\gamma}_{\boldsymbol{p}}}^{\boldsymbol{T}}){\boldsymbol{Z}_{\boldsymbol{p}}}^{\boldsymbol{T}}+\boldsymbol{Z}_{\boldsymbol{p}}E(\boldsymbol{\gamma}_{\boldsymbol{p}}\boldsymbol{\delta}^{\boldsymbol{T}})+E(\boldsymbol{\delta}\boldsymbol{\beta}^{\boldsymbol{T}})\boldsymbol{X}^{\boldsymbol{T}}+E(\boldsymbol{\delta}{\boldsymbol{\gamma}_{\boldsymbol{m}}}^{\boldsymbol{T}}{)\boldsymbol{Z}_{\boldsymbol{m}}}^{\boldsymbol{T}}+E(\boldsymbol{\delta}{\boldsymbol{\gamma}_{\boldsymbol{p}}}^{\boldsymbol{T}}{)\boldsymbol{Z}_{\boldsymbol{p}}}^{\boldsymbol{T}}+E(\boldsymbol{\delta}\boldsymbol{\delta}^{\boldsymbol{T}}){)\boldsymbol{X}}_{\boldsymbol{j}} \right)$$

$$=\frac{1}{N}E\left( \boldsymbol{X}_{\boldsymbol{j}}^{\boldsymbol{T}}(\boldsymbol{X}E\left( \boldsymbol{\beta}\boldsymbol{\beta}^{\boldsymbol{T}} \right)\boldsymbol{X}^{\boldsymbol{T}}+\boldsymbol{X}E\left( \boldsymbol{\beta}{\boldsymbol{\gamma}_{\boldsymbol{m}}}^{\boldsymbol{T}} \right){\boldsymbol{Z}_{\boldsymbol{m}}}^{\boldsymbol{T}}+\boldsymbol{X}E\left( \boldsymbol{\beta}{\boldsymbol{\gamma}_{\boldsymbol{p}}}^{\boldsymbol{T}} \right){\boldsymbol{Z}_{\boldsymbol{p}}}^{\boldsymbol{T}}+\boldsymbol{Z}_{\boldsymbol{m}}E\left( \boldsymbol{\gamma}_{\boldsymbol{m}}\boldsymbol{\beta}^{\boldsymbol{T}} \right)\boldsymbol{X}^{\boldsymbol{T}}+\boldsymbol{Z}_{\boldsymbol{m}}E\left( \boldsymbol{\gamma}_{\boldsymbol{m}}{\boldsymbol{\gamma}_{\boldsymbol{m}}}^{\boldsymbol{T}} \right){\boldsymbol{Z}_{\boldsymbol{m}}}^{\boldsymbol{T}}+\boldsymbol{Z}_{\boldsymbol{m}}E\left( \boldsymbol{\gamma}_{\boldsymbol{m}}{\boldsymbol{\gamma}_{\boldsymbol{p}}}^{\boldsymbol{T}} \right){\boldsymbol{Z}_{\boldsymbol{p}}}^{\boldsymbol{T}}+\boldsymbol{Z}_{\boldsymbol{p}}E\left( \boldsymbol{\gamma}_{\boldsymbol{p}}\boldsymbol{\beta}^{\boldsymbol{T}} \right)\boldsymbol{X}^{\boldsymbol{T}}+\boldsymbol{Z}_{\boldsymbol{p}}E\left( \boldsymbol{\gamma}_{\boldsymbol{p}}{\boldsymbol{\gamma}_{\boldsymbol{m}}}^{\boldsymbol{T}} \right){\boldsymbol{Z}_{\boldsymbol{m}}}^{\boldsymbol{T}}+\boldsymbol{Z}_{\boldsymbol{p}}E\left( \boldsymbol{\gamma}_{\boldsymbol{p}}{\boldsymbol{\gamma}_{\boldsymbol{p}}}^{\boldsymbol{T}} \right){\boldsymbol{Z}_{\boldsymbol{p}}}^{\boldsymbol{T}}+E(\boldsymbol{\delta}\boldsymbol{\delta}^{\boldsymbol{T}}){)\boldsymbol{X}}_{\boldsymbol{j}} \right)$$

$$=\frac{1}{N}E\left( \boldsymbol{X}_{\boldsymbol{j}}^{\boldsymbol{T}}(\boldsymbol{X}(\frac{h_{d}^{2}}{M}\boldsymbol{I}_{\boldsymbol{M}})\boldsymbol{X}^{\boldsymbol{T}}+\boldsymbol{X}(\frac{\rho_{g,dm}}{M}\boldsymbol{I}_{\boldsymbol{M}}){\boldsymbol{Z}_{\boldsymbol{m}}}^{\boldsymbol{T}}+\boldsymbol{X}(\frac{\rho_{g,dp}}{M}\boldsymbol{I}_{\boldsymbol{M}}){\boldsymbol{Z}_{\boldsymbol{p}}}^{\boldsymbol{T}}+\boldsymbol{Z}_{\boldsymbol{m}}(\frac{\rho_{g,dm}}{M}\boldsymbol{I}_{\boldsymbol{M}})\boldsymbol{X}^{\boldsymbol{T}}+\boldsymbol{Z}_{\boldsymbol{m}}(\frac{h_{m}^{2}}{M}\boldsymbol{I}_{\boldsymbol{M}}){\boldsymbol{Z}_{\boldsymbol{m}}}^{\boldsymbol{T}}+\boldsymbol{Z}_{\boldsymbol{m}}(\frac{\rho_{g,mp}}{M}\boldsymbol{I}_{\boldsymbol{M}}){\boldsymbol{Z}_{\boldsymbol{p}}}^{\boldsymbol{T}}+\boldsymbol{Z}_{\boldsymbol{p}}(\frac{\rho_{g,dp}}{M}I_{M})\boldsymbol{X}^{\boldsymbol{T}}+\boldsymbol{Z}_{\boldsymbol{p}}(\frac{\rho_{g,mp}}{M}\boldsymbol{I}_{\boldsymbol{M}}){\boldsymbol{Z}_{\boldsymbol{m}}}^{\boldsymbol{T}}+\boldsymbol{Z}_{\boldsymbol{p}}(\frac{h_{p}^{2}}{M}\boldsymbol{I}_{\boldsymbol{M}}){\boldsymbol{Z}_{\boldsymbol{p}}}^{\boldsymbol{T}}+(1-h_{d}^{2}-h_{m}^{2}-h_{p}^{2}-\rho_{g,dm}-\rho_{g,dp})\boldsymbol{I}_{\boldsymbol{M}}{)\boldsymbol{X}}_{\boldsymbol{j}} \right)$$

$$=\frac{1}{N}E\left( \frac{h_{d}^{2}}{M}\boldsymbol{X}_{\boldsymbol{j}}^{\boldsymbol{T}}\boldsymbol{X}\boldsymbol{X}^{\boldsymbol{T}}\boldsymbol{X}_{\boldsymbol{j}}+\frac{\rho_{g,dm}}{M}\boldsymbol{X}_{\boldsymbol{j}}^{\boldsymbol{T}}\boldsymbol{X}{\boldsymbol{Z}_{\boldsymbol{m}}}^{\boldsymbol{T}}\boldsymbol{X}_{\boldsymbol{j}}+\frac{\rho_{g,dp}}{M}\boldsymbol{X}_{\boldsymbol{j}}^{\boldsymbol{T}}\boldsymbol{X}{\boldsymbol{Z}_{\boldsymbol{p}}}^{\boldsymbol{T}}\boldsymbol{X}_{\boldsymbol{j}}+\frac{\rho_{g,dm}}{M}\boldsymbol{X}_{\boldsymbol{j}}^{\boldsymbol{T}}\boldsymbol{Z}_{\boldsymbol{m}}\boldsymbol{X}^{\boldsymbol{T}}\boldsymbol{X}_{\boldsymbol{j}}+\frac{h_{m}^{2}}{M}\boldsymbol{X}_{\boldsymbol{j}}^{\boldsymbol{T}}\boldsymbol{Z}_{\boldsymbol{m}}{\boldsymbol{Z}_{\boldsymbol{m}}}^{\boldsymbol{T}}\boldsymbol{X}_{\boldsymbol{j}}+\frac{\rho_{g,mp}}{M}\boldsymbol{X}_{\boldsymbol{j}}^{\boldsymbol{T}}\boldsymbol{Z}_{\boldsymbol{m}}{\boldsymbol{Z}_{\boldsymbol{p}}}^{\boldsymbol{T}}\boldsymbol{X}_{\boldsymbol{j}}+\frac{\rho_{g,dp}}{M}\boldsymbol{X}_{\boldsymbol{j}}^{\boldsymbol{T}}\boldsymbol{Z}_{\boldsymbol{p}}\boldsymbol{X}^{\boldsymbol{T}}\boldsymbol{X}_{\boldsymbol{j}}+\frac{\rho_{g,mp}}{M}\boldsymbol{X}_{\boldsymbol{j}}^{\boldsymbol{T}}\boldsymbol{Z}_{\boldsymbol{p}}{\boldsymbol{Z}_{\boldsymbol{m}}}^{\boldsymbol{T}}\boldsymbol{X}_{\boldsymbol{j}}+\frac{\boldsymbol{h}_{\boldsymbol{p}}^{\boldsymbol{2}}}{\boldsymbol{M}}\boldsymbol{X}_{\boldsymbol{j}}^{\boldsymbol{T}}\boldsymbol{Z}_{\boldsymbol{p}}{\boldsymbol{Z}_{\boldsymbol{p}}}^{\boldsymbol{T}}\boldsymbol{X}_{\boldsymbol{j}}+(1-h_{d}^{2}-h_{m}^{2}-h_{p}^{2}-\rho_{g,dm}-\rho_{g,dp}){\boldsymbol{X}_{\boldsymbol{j}}^{\boldsymbol{T}}\boldsymbol{X}}_{\boldsymbol{j}} \right)$$

$$=\frac{1}{N}\left( \frac{h_{d}^{2}}{M}E(\boldsymbol{X}_{\boldsymbol{j}}^{\boldsymbol{T}}\boldsymbol{X}\boldsymbol{X}^{\boldsymbol{T}}\boldsymbol{X}_{\boldsymbol{j}})+\frac{\rho_{g,dm}}{M}{E(\boldsymbol{X}}_{\boldsymbol{j}}^{\boldsymbol{T}}\boldsymbol{X}{\boldsymbol{Z}_{\boldsymbol{m}}}^{\boldsymbol{T}}\boldsymbol{X}_{\boldsymbol{j}})+\frac{\rho_{g,dp}}{M}{E(\boldsymbol{X}}_{\boldsymbol{j}}^{\boldsymbol{T}}\boldsymbol{X}{\boldsymbol{Z}_{\boldsymbol{p}}}^{\boldsymbol{T}}\boldsymbol{X}_{\boldsymbol{j}})+\frac{\rho_{g,dm}}{M}{E(\boldsymbol{X}}_{\boldsymbol{j}}^{\boldsymbol{T}}\boldsymbol{Z}_{\boldsymbol{m}}\boldsymbol{X}^{\boldsymbol{T}}\boldsymbol{X}_{\boldsymbol{j}})+\frac{h_{m}^{2}}{M}{E(\boldsymbol{X}}_{\boldsymbol{j}}^{\boldsymbol{T}}\boldsymbol{Z}_{\boldsymbol{m}}{\boldsymbol{Z}_{\boldsymbol{m}}}^{\boldsymbol{T}}\boldsymbol{X}_{\boldsymbol{j}})+\frac{\rho_{g,mp}}{M}{E(\boldsymbol{X}}_{\boldsymbol{j}}^{\boldsymbol{T}}\boldsymbol{Z}_{\boldsymbol{m}}{\boldsymbol{Z}_{\boldsymbol{p}}}^{\boldsymbol{T}}\boldsymbol{X}_{\boldsymbol{j}})+\frac{\rho_{g,dp}}{M}{E(\boldsymbol{X}}_{\boldsymbol{j}}^{\boldsymbol{T}}\boldsymbol{Z}_{\boldsymbol{p}}\boldsymbol{X}^{\boldsymbol{T}}\boldsymbol{X}_{\boldsymbol{j}})+\frac{\rho_{g,mp}}{M}{E(\boldsymbol{X}}_{\boldsymbol{j}}^{\boldsymbol{T}}\boldsymbol{Z}_{\boldsymbol{p}}{\boldsymbol{Z}_{\boldsymbol{m}}}^{\boldsymbol{T}}\boldsymbol{X}_{\boldsymbol{j}})+\frac{h_{p}^{2}}{M}{E(\boldsymbol{X}}_{\boldsymbol{j}}^{\boldsymbol{T}}\boldsymbol{Z}_{\boldsymbol{p}}{\boldsymbol{Z}_{\boldsymbol{p}}}^{\boldsymbol{T}}\boldsymbol{X}_{\boldsymbol{j}})+(1-h_{d}^{2}-h_{m}^{2}-h_{p}^{2}-\rho_{g,dm}-\rho_{g,dp}){E(\boldsymbol{X}_{\boldsymbol{j}}^{\boldsymbol{T}}\boldsymbol{X}}_{\boldsymbol{j}}) \right)$$

$$\approx\frac{1}{N}\left( \frac{h_{d}^{2}N^{2}}{M}\left( l_{j}+\frac{M}{N} \right)+\frac{\rho_{g,dm}N^{2}}{2M}\left( l_{j}+\frac{M}{N} \right)+\frac{\rho_{g,dp}N^{2}}{2M}\left( l_{j}+\frac{M}{N} \right)+\frac{\rho_{g,dm}N^{2}}{2M}\left( l_{j}+\frac{M}{N} \right)+\frac{h_{m}^{2}N^{2}}{M}\left( \frac{l_{j}}{4}+\frac{M}{N} \right)+\frac{\rho_{g,mp}N^{2}}{4M}l_{j}+\frac{\rho_{g,dp}N^{2}}{2M}\left( l_{j}+\frac{M}{N} \right)+\frac{\rho_{g,mp}N^{2}}{4M}l_{j}+\frac{h_{p}^{2}N^{2}}{M}\left( \frac{l_{j}}{4}+\frac{M}{N} \right)+(1-h_{d}^{2}-h_{m}^{2}-h_{p}^{2}-\rho_{g,dm}-\rho_{g,dp})N \right)$$

$$=\frac{N}{M}l_{j}\left( h_{d}^{2}+\frac{h_{m}^{2}}{4}+\frac{h_{p}^{2}}{4}+\rho_{g,dm}+\rho_{g,dp}+\frac{\rho_{g,mp}}{2} \right)+h_{d}^{2}+h_{m}^{2}+h_{p}^{2}+\rho_{g,dm}+\rho_{g,dp}+1-h_{d}^{2}-h_{m}^{2}-h_{p}^{2}-\rho_{g,dm}-\rho_{g,dp}$$

$$=\frac{N}{M}l_{j}(h_{d}^{2}+\frac{h_{m}^{2}}{4}+\frac{h_{p}^{2}}{4}+\rho_{g,dm}+\rho_{g,dp}+\frac{\rho_{g,mp}}{2})+1$$

where $l_{j}=\sum_{k=1}^{M} r_{jk}^{2}$ refers to the LD score for SNP *j*, with $r_{jk}^{2}$ being the squared correlation between variants *j* and *k*. The steps involving the approximation of the expectation of the product of four random variables is justified in a subsequent section.

Our result implies that heritability estimates in the presence of indirect maternal and paternal effects are biased upwards by ¼ of the variance due to indirect maternal genetic effects, ¼ of the variance due to indirect paternal genetic effects, plus the covariance between direct and indirect maternal genetic effects, the covariance between direct and indirect paternal genetic effects, and half the covariance between indirect maternal and paternal genetic effects (the direction of these last three components may be positive or negative). It is interesting to note that, genetic covariance between indirect maternal and paternal genetic effects will influence the slope of the LD score regression, even in the absence of assortative mating.

### S4. Approximation of the expectation of the product of four random variables (univariate LD score regression)

To calculate the expectation $E\left( {\boldsymbol{X}_{\boldsymbol{j}}}^{\boldsymbol{T}}\boldsymbol{XX}^{\boldsymbol{T}}\boldsymbol{X}_{\boldsymbol{j}} \right)$, we first calculate $E\left( {\boldsymbol{X}_{\boldsymbol{j}}}^{\boldsymbol{T}}{\boldsymbol{X}_{\boldsymbol{k}}\boldsymbol{X}_{\boldsymbol{k}}}^{\boldsymbol{T}}\boldsymbol{X}_{\boldsymbol{j}} \right)$ between SNPs *j* and *k* before summing across *k* =1 to *M* loci.

$$E\left( {\boldsymbol{X}_{\boldsymbol{j}}}^{\boldsymbol{T}}{\boldsymbol{X}_{\boldsymbol{k}}\boldsymbol{X}_{\boldsymbol{k}}}^{\boldsymbol{T}}\boldsymbol{X}_{\boldsymbol{j}} \right)=N^{2}E\left( {\hat{r}_{jk}}^{2} \right)$$

$$=N^{2}\left( var\left( \hat{r}_{jk} \right)+E\left( \hat{r}_{jk} \right)E\left( \hat{r}_{jk} \right) \right)$$

$$\approx N^{2}\left( var\left( \hat{r}_{jk} \right)+{r_{jk}}^{2} \right)$$

where we assume $E\left( \hat{r}_{jk} \right)\approx r_{jk}$.

Now:

$$var\left( \hat{r}_{jk} \right)=cov\left( \frac{\sum_{i} X_{ij}X_{ik}}{N},\frac{\sum_{i} X_{ij}X_{ik}}{N} \right)$$

$$=\frac{1}{N^{2}}\sum_{i=1}^{N} cov(X_{ij}X_{ik},X_{ij}X_{ik})$$

$$=\frac{1}{N}\left[ E\left( {X_{j}}^{2}{X_{k}}^{2} \right)-E\left( X_{j}X_{k} \right)E\left( X_{j}X_{k} \right) \right]$$

$$=\frac{1}{N}\left[ E\left( {X_{j}}^{2}{X_{k}}^{2} \right)-{r_{jk}}^{2} \right]$$

$$=\frac{1}{N}\left[ 1+cov\left( {X_{j}}^{2},{X_{k}}^{2} \right)-{r_{jk}}^{2} \right]$$

since $E\left( {X_{j}}^{2}{X_{k}}^{2} \right)= cov\left( {X_{j}}^{2},{X_{k}}^{2} \right)+E\left( X_{j}^{2} \right)E\left( X_{k}^{2} \right)= cov\left( {X_{j}}^{2},{X_{k}}^{2} \right)+1$

$$\therefore E\left( {\boldsymbol{X}_{\boldsymbol{j}}}^{\boldsymbol{T}}{\boldsymbol{X}_{\boldsymbol{k}}\boldsymbol{X}_{\boldsymbol{k}}}^{\boldsymbol{T}}\boldsymbol{X}_{\boldsymbol{j}} \right)\approx N^{2}\left( {r_{jk}}^{2}+\frac{1}{N}\left[ 1+cov\left( {X_{j}}^{2},{X_{k}}^{2} \right)-{r_{jk}}^{2} \right] \right)$$

Taking the summation over M loci,

$$\sum_{k=1}^{M} E\left( {\boldsymbol{X}_{\boldsymbol{j}}}^{\boldsymbol{T}}{\boldsymbol{X}_{\boldsymbol{k}}\boldsymbol{X}_{\boldsymbol{k}}}^{\boldsymbol{T}}\boldsymbol{X}_{\boldsymbol{j}} \right)\approx N^{2}\left( \sum_{k=1}^{M} {r_{jk}}^{2}+\sum_{k=1}^{M} \frac{1}{N}\left[ 1+cov\left( {X_{j}}^{2},{X_{k}}^{2} \right)-{r_{jk}}^{2} \right] \right)$$

$$\approx N^{2}\left( l_{j}+\frac{M}{N}+\frac{\sum_{k=1}^{M} cov\left( {X_{j}}^{2},{X_{k}}^{2} \right)}{N}-\frac{l_{j}}{N} \right)$$

$$\approx N^{2}\left( l_{j}+\frac{M}{N} \right)$$

since N is large and the number of SNPs in LD with the index variant is small compared to the number of SNPs across the genome that influence the trait.

Therefore:

$$E\left( {\boldsymbol{X}_{\boldsymbol{j}}}^{\boldsymbol{T}}\boldsymbol{XX}^{\boldsymbol{T}}\boldsymbol{X}_{\boldsymbol{j}} \right)\approx N^{2}\left( l_{j}+\frac{M}{N} \right)$$

To calculate the expectation $E\left( {\boldsymbol{X}_{\boldsymbol{j}}}^{\boldsymbol{T}}{\boldsymbol{X}\boldsymbol{Z}_{\boldsymbol{m}}}^{\boldsymbol{T}}\boldsymbol{X}_{\boldsymbol{j}} \right)$, we first calculate $E\left( {\boldsymbol{X}_{\boldsymbol{j}}}^{\boldsymbol{T}}{\boldsymbol{X}_{\boldsymbol{k}}\boldsymbol{Z}_{\boldsymbol{m,k}}}^{\boldsymbol{T}}\boldsymbol{X}_{\boldsymbol{j}} \right)$ between SNPs *j* and *k* before summing across *k* =1 to *M* loci.

$$E\left( {\boldsymbol{X}_{\boldsymbol{j}}}^{\boldsymbol{T}}{\boldsymbol{X}_{\boldsymbol{k}}\boldsymbol{Z}_{\boldsymbol{m,k}}}^{\boldsymbol{T}}\boldsymbol{X}_{\boldsymbol{j}} \right)=N^{2}E\left( \hat{r}_{jk}\hat{r}_{Z_{m,k}X_{j}} \right)$$

$$=N^{2}\left( cov\left( \hat{r}_{jk},\hat{r}_{Z_{m,k}X_{j}} \right)+E\left( \hat{r}_{jk} \right)E\left( \hat{r}_{Z_{m,k}X_{j}} \right) \right)$$

$$\approx N^{2}\left( cov\left( \hat{r}_{jk},\hat{r}_{Z_{m,k}X_{j}} \right)+\frac{1}{2}{r_{jk}}^{2} \right)$$

where we assume $E\left( r_{X_{j}Z_{m,k}} \right)\approx\frac{1}{2}r_{jk}$.

Now:

$$cov\left( \hat{r}_{jk},\hat{r}_{Z_{m,k}X_{j}} \right)=cov\left( \frac{\sum_{i} X_{ij}X_{ik}}{N},\frac{\sum_{i} Z_{m,ik}X_{ij}}{N} \right)$$

$$=\frac{1}{N}cov(X_{j}X_{k},Z_{m,k}X_{j})$$

$$=\frac{1}{N}\left[ E\left( {X_{j}}^{2}{X_{k}Z}_{m,k} \right)-E\left( X_{j}X_{k} \right)E\left( Z_{m,k}X_{j} \right) \right]$$

$$=\frac{1}{N}\left[ E\left( {X_{j}}^{2}{X_{k}Z}_{m,k} \right)-\frac{1}{2}{r_{jk}}^{2} \right]$$

$$=\frac{1}{N}\left[ \frac{1}{2}+cov\left( {X_{j}}^{2},X_{k}Z_{m,k} \right)-\frac{1}{2}{r_{jk}}^{2} \right]$$

since $E\left( {X_{j}}^{2}{X_{k}Z}_{m,k} \right)= cov\left( {X_{j}}^{2},X_{k}Z_{m,k} \right)+E\left( X_{j}^{2} \right)E\left( X_{k}Z_{m,k} \right)= cov\left( {X_{j}}^{2},X_{k}Z_{m,k} \right)+\frac{1}{2}$

$$\therefore E\left( {\boldsymbol{X}_{\boldsymbol{j}}}^{\boldsymbol{T}}{\boldsymbol{X}_{\boldsymbol{k}}\boldsymbol{Z}_{\boldsymbol{m,k}}}^{\boldsymbol{T}}\boldsymbol{X}_{\boldsymbol{j}} \right)=N^{2}\left( \frac{1}{2}{r_{jk}}^{2}+\frac{1}{N}\left[ \frac{1}{2}+cov\left( {X_{j}}^{2},X_{k}Z_{m,k} \right)-\frac{1}{2}{r_{jk}}^{2} \right] \right)$$

Taking the summation over M loci,

$$\sum_{k=1}^{M} E\left( {\boldsymbol{X}_{\boldsymbol{j}}}^{\boldsymbol{T}}{\boldsymbol{X}_{\boldsymbol{k}}\boldsymbol{Z}_{\boldsymbol{m}\boldsymbol{,}\boldsymbol{k}}}^{\boldsymbol{T}}\boldsymbol{X}_{\boldsymbol{j}} \right)=N^{2}\left( \sum_{k=1}^{M} \frac{1}{2}{r_{jk}}^{2}+\sum_{k=1}^{M} \frac{1}{N}\left[ \frac{1}{2}+cov\left( {X_{j}}^{2},X_{k}Z_{m,k} \right)-\frac{1}{2}{r_{jk}}^{2} \right] \right)$$

$$=N^{2}\left( \frac{1}{2}l_{j}+\frac{1}{2}\frac{M}{N}+\frac{\sum_{k=1}^{M} cov\left( {X_{j}}^{2},Z_{m,k} \right)}{N}-\frac{l_{j}}{2N} \right)$$

$$\approx N^{2}\left( \frac{1}{2}l_{j}+\frac{M}{2N} \right)$$

since the number of SNPs in LD with the index variant is small compared to the number of SNPs across the genome that influence the trait.

Therefore:

$$E\left( {\boldsymbol{X}_{\boldsymbol{j}}}^{\boldsymbol{T}}{\boldsymbol{X}\boldsymbol{Z}_{\boldsymbol{m}}}^{\boldsymbol{T}}\boldsymbol{X}_{\boldsymbol{j}} \right)\approx N^{2}\left( \frac{1}{2}l_{j}+\frac{M}{2N} \right)$$

Since the result is a scalar, it follows then that:

$$E\left( {\boldsymbol{X}_{\boldsymbol{j}}}^{\boldsymbol{T}}{\boldsymbol{X}\boldsymbol{Z}_{\boldsymbol{m}}}^{\boldsymbol{T}}\boldsymbol{X}_{\boldsymbol{j}} \right)=E\left( {\boldsymbol{X}_{\boldsymbol{j}}}^{\boldsymbol{T}}{\boldsymbol{X}\boldsymbol{Z}_{\boldsymbol{m}}}^{\boldsymbol{T}}\boldsymbol{X}_{\boldsymbol{j}} \right)^{T}=E\left( {\boldsymbol{X}_{\boldsymbol{j}}}^{\boldsymbol{T}}{\boldsymbol{Z}_{\boldsymbol{m}}\boldsymbol{X}}^{\boldsymbol{T}}\boldsymbol{X}_{\boldsymbol{j}} \right)\approx N^{2}\left( \frac{1}{2}l_{j}+\frac{M}{2N} \right)$$

Likewise, similar expectations involving the paternal genome are derived through analogous algebra:

$$E\left( {\boldsymbol{X}_{\boldsymbol{j}}}^{\boldsymbol{T}}{\boldsymbol{X}\boldsymbol{Z}_{\boldsymbol{p}}}^{\boldsymbol{T}}\boldsymbol{X}_{\boldsymbol{j}} \right)=E\left( {\boldsymbol{X}_{\boldsymbol{j}}}^{\boldsymbol{T}}{\boldsymbol{X}\boldsymbol{Z}_{\boldsymbol{p}}}^{\boldsymbol{T}}\boldsymbol{X}_{\boldsymbol{j}} \right)^{T}=E\left( {\boldsymbol{X}_{\boldsymbol{j}}}^{\boldsymbol{T}}{\boldsymbol{Z}_{\boldsymbol{p}}\boldsymbol{X}}^{\boldsymbol{T}}\boldsymbol{X}_{\boldsymbol{j}} \right)\approx N^{2}\left( \frac{1}{2}l_{j}+\frac{M}{2N} \right)$$

To calculate the expectation $E\left( {\boldsymbol{X}_{\boldsymbol{j}}}^{\boldsymbol{T}}{\boldsymbol{Z}_{\boldsymbol{m}}\boldsymbol{Z}_{\boldsymbol{m}}}^{\boldsymbol{T}}\boldsymbol{X}_{\boldsymbol{j}} \right)$, we first calculate $E\left( {\boldsymbol{X}_{\boldsymbol{j}}}^{\boldsymbol{T}}{\boldsymbol{Z}_{\boldsymbol{m,k}}\boldsymbol{Z}_{\boldsymbol{m,k}}}^{\boldsymbol{T}}\boldsymbol{X}_{\boldsymbol{j}} \right)$ between SNPs *j* and *k* before summing across *k* =1 to *M* loci.

$$E\left( {\boldsymbol{X}_{\boldsymbol{j}}}^{\boldsymbol{T}}{\boldsymbol{Z}_{\boldsymbol{m,k}}\boldsymbol{Z}_{\boldsymbol{m,k}}}^{\boldsymbol{T}}\boldsymbol{X}_{\boldsymbol{j}} \right)=N^{2}E\left( \hat{r}_{X_{j}Z_{m,k}}\hat{r}_{X_{j}Z_{m,k}} \right)$$

$$=N^{2}\left( var\left( \hat{r}_{X_{j}Z_{m,k}}^{2} \right)+E\left( \hat{r}_{X_{j}Z_{m,k}} \right)E\left( \hat{r}_{X_{j}Z_{m,k}} \right) \right)$$

$$\approx N^{2}\left( var\left( \hat{r}_{X_{j}Z_{m,k}}^{2} \right)+\frac{1}{4}{r_{jk}}^{2} \right)$$

where we assume $E\left( r_{X_{j}Z_{m,k}} \right)\approx{\frac{1}{2}r}_{jk}$.

Now:

$$var\left( \hat{r}_{X_{j}Z_{m,k}}^{2} \right)=cov\left( \frac{\sum_{i} X_{ij}Z_{m,ik}}{N},\frac{\sum_{i} X_{ij}Z_{m,ik}}{N} \right)$$

$$=\frac{1}{N}cov(X_{j}Z_{m,k},X_{j}Z_{m,k})$$

$$=\frac{1}{N}\left[ E\left( {X_{j}}^{2}{Z_{m,k}}^{2} \right)-E\left( X_{j}Z_{m,k} \right)E\left( X_{j}Z_{m,k} \right) \right]$$

$$=\frac{1}{N}\left[ E\left( {X_{j}}^{2}{Z_{m,k}}^{2} \right)-\frac{1}{4}{r_{jk}}^{2} \right]$$

$$=\frac{1}{N}\left[ 1+cov\left( {X_{j}}^{2},{Z_{m,k}}^{2} \right)-\frac{1}{4}{r_{jk}}^{2} \right]$$

since $E\left( {X_{j}}^{2}{Z_{m,k}}^{2} \right)= cov\left( {X_{j}}^{2},{Z_{m,k}}^{2} \right)+E\left( X_{j}^{2} \right)E\left( {Z_{m,k}}^{2} \right)= cov\left( {X_{j}}^{2},{Z_{m,k}}^{2} \right)+1$

$$\therefore E\left( {\boldsymbol{X}_{\boldsymbol{j}}}^{\boldsymbol{T}}{\boldsymbol{Z}_{\boldsymbol{m,k}}\boldsymbol{Z}_{\boldsymbol{m,k}}}^{\boldsymbol{T}}\boldsymbol{X}_{\boldsymbol{j}} \right)=N^{2}\left( \frac{1}{4}{r_{jk}}^{2}+\frac{1}{N}\left[ 1+cov\left( {X_{j}}^{2},{Z_{m,k}}^{2} \right)-\frac{1}{4}{r_{jk}}^{2} \right] \right)$$

Taking the summation over M loci,

$$\sum_{k=1}^{M} E\left( {\boldsymbol{X}_{\boldsymbol{j}}}^{\boldsymbol{T}}{\boldsymbol{Z}_{\boldsymbol{m}\boldsymbol{,}\boldsymbol{k}}\boldsymbol{Z}_{\boldsymbol{m}\boldsymbol{,}\boldsymbol{k}}}^{\boldsymbol{T}}\boldsymbol{X}_{\boldsymbol{j}} \right)=N^{2}\left( \sum_{k=1}^{M} \frac{1}{4}{r_{jk}}^{2}+\sum_{k=1}^{M} \frac{1}{N}\left[ 1+cov\left( {X_{j}}^{2},{Z_{m,k}}^{2} \right)-\frac{1}{4}{r_{jk}}^{2} \right] \right)$$

$$=N^{2}\left( \frac{1}{4}l_{j}+\frac{M}{N}+\frac{\sum_{k=1}^{M} cov\left( {X_{j}}^{2},{Z_{m,k}}^{2} \right)}{N}-\frac{l_{j}}{4N} \right)$$

$$\approx N^{2}\left( \frac{1}{4}l_{j}+\frac{M}{N} \right)$$

since the number of SNPs in LD with the index variant is small compared to the number of SNPs across the genome that influence the trait.

Therefore:

$$E\left( {\boldsymbol{X}_{\boldsymbol{j}}}^{\boldsymbol{T}}{\boldsymbol{Z}_{\boldsymbol{m}}\boldsymbol{Z}_{\boldsymbol{m}}}^{\boldsymbol{T}}\boldsymbol{X}_{\boldsymbol{j}} \right)\approx N^{2}\left( \frac{1}{4}l_{j}+\frac{M}{N} \right)$$

By an analogous argument:

$$E\left( {\boldsymbol{X}_{\boldsymbol{j}}}^{\boldsymbol{T}}{\boldsymbol{Z}_{\boldsymbol{p}}\boldsymbol{Z}_{\boldsymbol{p}}}^{\boldsymbol{T}}\boldsymbol{X}_{\boldsymbol{j}} \right)\approx N^{2}\left( \frac{1}{4}l_{j}+\frac{M}{N} \right)$$

To calculate the expectation $E\left( {\boldsymbol{X}_{\boldsymbol{j}}}^{\boldsymbol{T}}{\boldsymbol{Z}_{\boldsymbol{p}}\boldsymbol{Z}_{\boldsymbol{m}}}^{\boldsymbol{T}}\boldsymbol{X}_{\boldsymbol{j}} \right)$, we first calculate $E\left( {\boldsymbol{X}_{\boldsymbol{j}}}^{\boldsymbol{T}}{\boldsymbol{Z}_{\boldsymbol{p,k}}\boldsymbol{Z}_{\boldsymbol{m,k}}}^{\boldsymbol{T}}\boldsymbol{X}_{\boldsymbol{j}} \right)$ between SNPs *j* and *k* before summing across *k* =1 to *M* loci.

$$E\left( {\boldsymbol{X}_{\boldsymbol{j}}}^{\boldsymbol{T}}{\boldsymbol{Z}_{\boldsymbol{p,k}}\boldsymbol{Z}_{\boldsymbol{m,k}}}^{\boldsymbol{T}}\boldsymbol{X}_{\boldsymbol{j}} \right)=N^{2}E\left( \hat{r}_{X_{j}Z_{p,k}}\hat{r}_{X_{j}Z_{m,k}} \right)$$

$$=N^{2}\left( cov\left( \hat{r}_{X_{j}Z_{p,k}},\hat{r}_{X_{j}Z_{m,k}} \right)+E\left( \hat{r}_{X_{j}Z_{p,k}} \right)E\left( \hat{r}_{X_{j}Z_{m,k}} \right) \right)$$

$$\approx N^{2}\left( cov\left( r_{X_{j}Z_{p,k}},r_{X_{j}Z_{m,k}} \right)+\frac{1}{4}{r_{jk}}^{2} \right)$$

where we assume $E\left( \hat{r}_{X_{j}Z_{m,k}} \right)=E\left( \hat{r}_{X_{j}Z_{p,k}} \right)\approx{\frac{1}{2}r}_{jk}$.

Now:

$$cov\left( \hat{r}_{X_{j}Z_{p,k}},\hat{r}_{X_{j}Z_{m,k}} \right)=cov\left( \frac{\sum_{i} X_{ij}Z_{ip,k}}{N},\frac{\sum_{i} X_{ij}Z_{im,k}}{N} \right)$$

$$=\frac{N}{N^{2}}cov(X_{j}Z_{p,k},X_{j}Z_{m,k})$$

$$=\frac{1}{N}\left[ E\left( {X_{j}}^{2}{Z_{p,k}Z}_{m,k} \right)-E\left( X_{j}Z_{p,k} \right)E\left( X_{j}Z_{m,k} \right) \right]$$

$$=\frac{1}{N}\left[ E\left( {X_{j}}^{2}{Z_{p,k}Z}_{m,k} \right)-\frac{1}{4}{r_{jk}}^{2} \right]$$

$$=\frac{1}{N}\left[ cov\left( {X_{j}}^{2},{Z_{p,k}Z}_{m,k} \right)-\frac{1}{4}{r_{jk}}^{2} \right]$$

since $E\left( {X_{j}}^{2}{Z_{p,k}Z}_{m,k} \right)= cov\left( {X_{j}}^{2},{Z_{p,k}Z}_{m,k} \right)+E\left( X_{j}^{2} \right)E\left( Z_{p,k}Z_{m,k} \right)= cov\left( {X_{j}}^{2},{Z_{p,k}Z}_{m,k} \right)$

$$\therefore E\left( {\boldsymbol{X}_{\boldsymbol{j}}}^{\boldsymbol{T}}{\boldsymbol{Z}_{\boldsymbol{p,k}}\boldsymbol{Z}_{\boldsymbol{m,k}}}^{\boldsymbol{T}}\boldsymbol{X}_{\boldsymbol{j}} \right)=N^{2}\left( \frac{1}{4}{r_{jk}}^{2}+\frac{1}{N}\left[ cov\left( {X_{j}}^{2},{Z_{p,k}Z}_{m,k} \right)-\frac{1}{4}{r_{jk}}^{2} \right] \right)$$

Taking the summation over M loci,

$$\sum_{k=1}^{M} E\left( {\boldsymbol{X}_{\boldsymbol{j}}}^{\boldsymbol{T}}{\boldsymbol{Z}_{\boldsymbol{p}\boldsymbol{,}\boldsymbol{k}}\boldsymbol{Z}_{\boldsymbol{m}\boldsymbol{,}\boldsymbol{k}}}^{\boldsymbol{T}}\boldsymbol{X}_{\boldsymbol{j}} \right)=N^{2}\left( \sum_{k=1}^{M} \frac{1}{4}{r_{jk}}^{2}+\sum_{k=1}^{M} \frac{1}{N}\left[ cov\left( {X_{j}}^{2},{Z_{p,k}Z}_{m,k} \right)-\frac{1}{4}{r_{jk}}^{2} \right] \right)$$

$$=N^{2}\left( \frac{1}{4}l_{j}+\frac{\sum_{k=1}^{M} cov\left( {X_{j}}^{2},{Z_{p,k}Z}_{m,k} \right)}{N}-\frac{l_{j}}{4N} \right)$$

$$\approx N^{2}\left( \frac{1}{4}l_{j} \right)$$

since the number of SNPs in LD with the index variant is small compared to the number of SNPs across the genome that influence the trait.

Therefore:

$$E\left( {\boldsymbol{X}_{\boldsymbol{j}}}^{\boldsymbol{T}}{\boldsymbol{Z}_{\boldsymbol{p}}\boldsymbol{Z}_{\boldsymbol{m}}}^{\boldsymbol{T}}\boldsymbol{X}_{\boldsymbol{j}} \right)\approx N^{2}\left( \frac{1}{4}l_{j} \right)$$

Since the result is a scalar, it follows then that:

$$E\left( {\boldsymbol{X}_{\boldsymbol{j}}}^{\boldsymbol{T}}{\boldsymbol{Z}_{\boldsymbol{p}}\boldsymbol{Z}_{\boldsymbol{m}}}^{\boldsymbol{T}}\boldsymbol{X}_{\boldsymbol{j}} \right)=E\left( {\boldsymbol{X}_{\boldsymbol{j}}}^{\boldsymbol{T}}{\boldsymbol{Z}_{\boldsymbol{p}}\boldsymbol{Z}_{\boldsymbol{m}}}^{\boldsymbol{T}}\boldsymbol{X}_{\boldsymbol{j}} \right)^{T}=E\left( {\boldsymbol{X}_{\boldsymbol{j}}}^{\boldsymbol{T}}{\boldsymbol{Z}_{\boldsymbol{m}}\boldsymbol{Z}_{\boldsymbol{p}}}^{\boldsymbol{T}}\boldsymbol{X}_{\boldsymbol{j}} \right)\approx N^{2}\left( \frac{1}{4}l_{j} \right)$$

In other words, this term involving the genomes of mothers and fathers contributes to the slope of LD score regression (regardless of the presence or absence of assortative mating), but not the intercept.

### S5. Estimates of the proportion of variance due to indirect maternal/paternal genetic effects from univariate LD score regression analyses of marginal GWAS are also biased in the presence of direct genetic effects

Assuming the model defined previously for y, the linear regression Z scores for offspring trait on genotyped SNP j in mothers is:

$$z_{j}=\frac{\boldsymbol{Z}_{\boldsymbol{m,j}}^{\boldsymbol{T}}\boldsymbol{y}}{\sqrt{N}}$$

We are interested in calculating the expectation of the square of the Z score (i.e. the chi-square statistic with one degree of freedom):

$${E(z}_{j}z_{j})=E(E(z_{j}^{2}|\boldsymbol{X},\boldsymbol{Z}_{\boldsymbol{m}},\boldsymbol{Z}_{\boldsymbol{p}}))$$

$$=E\left( E\left( \frac{\boldsymbol{Z}_{\boldsymbol{m,j}}^{\boldsymbol{T}}\boldsymbol{y}}{\sqrt{N}}\frac{\boldsymbol{Z}_{\boldsymbol{m,j}}^{\boldsymbol{T}}\boldsymbol{y}}{\sqrt{N}} | \boldsymbol{X},\boldsymbol{Z}_{\boldsymbol{m}},\boldsymbol{Z}_{\boldsymbol{p}} \right) \right)$$

$$=\frac{1}{N}E\left( E\left( \boldsymbol{Z}_{\boldsymbol{m,j}}^{\boldsymbol{T}}\boldsymbol{y}{\boldsymbol{y}^{\boldsymbol{T}}\boldsymbol{Z}}_{\boldsymbol{m,j}} | \boldsymbol{X},\boldsymbol{Z}_{\boldsymbol{m}},\boldsymbol{Z}_{\boldsymbol{p}} \right) \right)$$

$$=\frac{1}{N}E\left( E\left( \boldsymbol{Z}_{\boldsymbol{m,j}}^{\boldsymbol{T}}(\boldsymbol{X\beta}+\boldsymbol{Z}_{\boldsymbol{m}}\boldsymbol{\gamma}_{\boldsymbol{m}}+\boldsymbol{Z}_{\boldsymbol{p}}\boldsymbol{\gamma}_{\boldsymbol{p}}+\boldsymbol{\delta}){{(\boldsymbol{X\beta}+\boldsymbol{Z}_{\boldsymbol{m}}\boldsymbol{\gamma}_{\boldsymbol{m}}+\boldsymbol{Z}_{\boldsymbol{p}}\boldsymbol{\gamma}_{\boldsymbol{p}}+\boldsymbol{\delta})}^{T}\boldsymbol{Z}}_{\boldsymbol{m,j}} | \boldsymbol{X},\boldsymbol{Z}_{\boldsymbol{m}},\boldsymbol{Z}_{\boldsymbol{p}} \right) \right)$$

$$=\frac{1}{N}E\left( E\left( \boldsymbol{Z}_{\boldsymbol{m,j}}^{\boldsymbol{T}}(\boldsymbol{X\beta}+\boldsymbol{Z}_{\boldsymbol{m}}\boldsymbol{\gamma}_{\boldsymbol{m}}+\boldsymbol{Z}_{\boldsymbol{p}}\boldsymbol{\gamma}_{\boldsymbol{p}}+\boldsymbol{\delta}){(\boldsymbol{\beta}^{\boldsymbol{T}}\boldsymbol{X}^{\boldsymbol{T}}+{\boldsymbol{\gamma}_{\boldsymbol{m}}}^{\boldsymbol{T}}{\boldsymbol{Z}_{\boldsymbol{m}}}^{\boldsymbol{T}}+{\boldsymbol{\gamma}_{\boldsymbol{p}}}^{\boldsymbol{T}}{\boldsymbol{Z}_{\boldsymbol{p}}}^{\boldsymbol{T}}+\boldsymbol{\delta}^{\boldsymbol{T}})\boldsymbol{Z}}_{\boldsymbol{m,j}} | \boldsymbol{X},\boldsymbol{Z}_{\boldsymbol{m}},\boldsymbol{Z}_{\boldsymbol{p}} \right) \right)$$

$$=\frac{1}{N}E\left( E\left( \begin{aligned} \boldsymbol{Z}_{\boldsymbol{m,j}}^{\boldsymbol{T}}(\boldsymbol{X\beta}\boldsymbol{\beta}^{\boldsymbol{T}}\boldsymbol{X}^{\boldsymbol{T}}+\boldsymbol{X\beta}{\boldsymbol{\gamma}_{\boldsymbol{m}}}^{\boldsymbol{T}}{\boldsymbol{Z}_{\boldsymbol{m}}}^{\boldsymbol{T}}+\boldsymbol{X\beta}{\boldsymbol{\gamma}_{\boldsymbol{p}}}^{\boldsymbol{T}}{\boldsymbol{Z}_{\boldsymbol{p}}}^{\boldsymbol{T}}+\boldsymbol{X\beta\delta}^{\boldsymbol{T}}+\boldsymbol{Z}_{\boldsymbol{m}}\boldsymbol{\gamma}_{\boldsymbol{m}}\boldsymbol{\beta}^{\boldsymbol{T}}\boldsymbol{X}^{\boldsymbol{T}}+\boldsymbol{Z}_{\boldsymbol{m}}\boldsymbol{\gamma}_{\boldsymbol{m}}{\boldsymbol{\gamma}_{\boldsymbol{m}}}^{\boldsymbol{T}}{\boldsymbol{Z}_{\boldsymbol{m}}}^{\boldsymbol{T}}+\boldsymbol{Z}_{\boldsymbol{m}}\boldsymbol{\gamma}_{\boldsymbol{m}}{\boldsymbol{\gamma}_{\boldsymbol{p}}}^{\boldsymbol{T}}{\boldsymbol{Z}_{\boldsymbol{p}}}^{\boldsymbol{T}}+\boldsymbol{Z}_{\boldsymbol{m}}\boldsymbol{\gamma}_{\boldsymbol{m}}\boldsymbol{\delta}^{\boldsymbol{T}}+\boldsymbol{Z}_{\boldsymbol{p}}\boldsymbol{\gamma}_{\boldsymbol{p}}\boldsymbol{\beta}^{\boldsymbol{T}}\boldsymbol{X}^{\boldsymbol{T}} \\ +\boldsymbol{Z}_{\boldsymbol{p}}\boldsymbol{\gamma}_{\boldsymbol{p}}{\boldsymbol{\gamma}_{\boldsymbol{m}}}^{\boldsymbol{T}}{\boldsymbol{Z}_{\boldsymbol{m}}}^{\boldsymbol{T}} \\ +\boldsymbol{Z}_{\boldsymbol{p}}\boldsymbol{\gamma}_{\boldsymbol{p}}{\boldsymbol{\gamma}_{\boldsymbol{p}}}^{\boldsymbol{T}}{\boldsymbol{Z}_{\boldsymbol{p}}}^{\boldsymbol{T}}+\boldsymbol{Z}_{\boldsymbol{p}}\boldsymbol{\gamma}_{\boldsymbol{p}}\boldsymbol{\delta}^{\boldsymbol{T}}+\boldsymbol{\delta}\boldsymbol{\beta}^{\boldsymbol{T}}\boldsymbol{X}^{\boldsymbol{T}}+\boldsymbol{\delta}{\boldsymbol{\gamma}_{\boldsymbol{m}}}^{\boldsymbol{T}}{\boldsymbol{Z}_{\boldsymbol{m}}}^{\boldsymbol{T}}+\boldsymbol{\delta}{\boldsymbol{\gamma}_{\boldsymbol{p}}}^{\boldsymbol{T}}{\boldsymbol{Z}_{\boldsymbol{p}}}^{\boldsymbol{T}}+\boldsymbol{\delta}\boldsymbol{\delta}^{\boldsymbol{T}}{)\boldsymbol{Z}}_{\boldsymbol{m,j}} \end{aligned} | \boldsymbol{X},\boldsymbol{Z}_{\boldsymbol{m}},\boldsymbol{Z}_{\boldsymbol{p}} \right) \right)$$

$$=\frac{1}{N}E\left( \boldsymbol{Z}_{\boldsymbol{m,j}}^{\boldsymbol{T}}\left( \boldsymbol{X}E\left( \boldsymbol{\beta}\boldsymbol{\beta}^{\boldsymbol{T}} \right)\boldsymbol{X}^{\boldsymbol{T}}+\boldsymbol{X}E\left( \boldsymbol{\beta}{\boldsymbol{\gamma}_{\boldsymbol{m}}}^{\boldsymbol{T}} \right){\boldsymbol{Z}_{\boldsymbol{m}}}^{\boldsymbol{T}}+\boldsymbol{X}E\left( \boldsymbol{\beta}{\boldsymbol{\gamma}_{\boldsymbol{p}}}^{\boldsymbol{T}} \right){\boldsymbol{Z}_{\boldsymbol{p}}}^{\boldsymbol{T}}+{\boldsymbol{X}E(\boldsymbol{\beta\delta}}^{\boldsymbol{T}} \right)+\boldsymbol{Z}_{\boldsymbol{m}}E\left( \boldsymbol{\gamma}_{\boldsymbol{m}}\boldsymbol{\beta}^{\boldsymbol{T}} \right)\boldsymbol{X}^{\boldsymbol{T}}+\boldsymbol{Z}_{\boldsymbol{m}}E\left( \boldsymbol{\gamma}_{\boldsymbol{m}}{\boldsymbol{\gamma}_{\boldsymbol{m}}}^{\boldsymbol{T}} \right){\boldsymbol{Z}_{\boldsymbol{m}}}^{\boldsymbol{T}}+\boldsymbol{Z}_{\boldsymbol{m}}E(\boldsymbol{\gamma}_{\boldsymbol{m}}{\boldsymbol{\gamma}_{\boldsymbol{p}}}^{\boldsymbol{T}}){\boldsymbol{Z}_{\boldsymbol{p}}}^{\boldsymbol{T}}+\boldsymbol{Z}_{\boldsymbol{m}}E(\boldsymbol{\gamma}_{\boldsymbol{m}}\boldsymbol{\delta}^{\boldsymbol{T}})+\boldsymbol{Z}_{\boldsymbol{p}}E\left( \boldsymbol{\gamma}_{\boldsymbol{p}}\boldsymbol{\beta}^{\boldsymbol{T}} \right)\boldsymbol{X}^{\boldsymbol{T}}+\boldsymbol{Z}_{\boldsymbol{p}}E\left( \boldsymbol{\gamma}_{\boldsymbol{p}}{\boldsymbol{\gamma}_{\boldsymbol{m}}}^{\boldsymbol{T}} \right){\boldsymbol{Z}_{\boldsymbol{m}}}^{\boldsymbol{T}}+\boldsymbol{Z}_{\boldsymbol{p}}E(\boldsymbol{\gamma}_{\boldsymbol{p}}{\boldsymbol{\gamma}_{\boldsymbol{p}}}^{\boldsymbol{T}}){\boldsymbol{Z}_{\boldsymbol{p}}}^{\boldsymbol{T}}+\boldsymbol{Z}_{\boldsymbol{p}}E(\boldsymbol{\gamma}_{\boldsymbol{p}}\boldsymbol{\delta}^{\boldsymbol{T}})+E(\boldsymbol{\delta}\boldsymbol{\beta}^{\boldsymbol{T}})\boldsymbol{X}^{\boldsymbol{T}}+E(\boldsymbol{\delta}{\boldsymbol{\gamma}_{\boldsymbol{m}}}^{\boldsymbol{T}}{)\boldsymbol{Z}_{\boldsymbol{m}}}^{\boldsymbol{T}}+E(\boldsymbol{\delta}{\boldsymbol{\gamma}_{\boldsymbol{p}}}^{\boldsymbol{T}}{)\boldsymbol{Z}_{\boldsymbol{p}}}^{\boldsymbol{T}}+E(\boldsymbol{\delta}\boldsymbol{\delta}^{\boldsymbol{T}}){)\boldsymbol{Z}}_{\boldsymbol{m,j}} \right)$$

$$=\frac{1}{N}E\left( \boldsymbol{Z}_{\boldsymbol{m,j}}^{\boldsymbol{T}}(\boldsymbol{X}E\left( \boldsymbol{\beta}\boldsymbol{\beta}^{\boldsymbol{T}} \right)\boldsymbol{X}^{\boldsymbol{T}}+\boldsymbol{X}E\left( \boldsymbol{\beta}{\boldsymbol{\gamma}_{\boldsymbol{m}}}^{\boldsymbol{T}} \right){\boldsymbol{Z}_{\boldsymbol{m}}}^{\boldsymbol{T}}+\boldsymbol{X}E\left( \boldsymbol{\beta}{\boldsymbol{\gamma}_{\boldsymbol{p}}}^{\boldsymbol{T}} \right){\boldsymbol{Z}_{\boldsymbol{p}}}^{\boldsymbol{T}}+\boldsymbol{Z}_{\boldsymbol{m}}E\left( \boldsymbol{\gamma}_{\boldsymbol{m}}\boldsymbol{\beta}^{\boldsymbol{T}} \right)\boldsymbol{X}^{\boldsymbol{T}}+\boldsymbol{Z}_{\boldsymbol{m}}E\left( \boldsymbol{\gamma}_{\boldsymbol{m}}{\boldsymbol{\gamma}_{\boldsymbol{m}}}^{\boldsymbol{T}} \right){\boldsymbol{Z}_{\boldsymbol{m}}}^{\boldsymbol{T}}+\boldsymbol{Z}_{\boldsymbol{m}}E\left( \boldsymbol{\gamma}_{\boldsymbol{m}}{\boldsymbol{\gamma}_{\boldsymbol{p}}}^{\boldsymbol{T}} \right){\boldsymbol{Z}_{\boldsymbol{p}}}^{\boldsymbol{T}}+\boldsymbol{Z}_{\boldsymbol{p}}E\left( \boldsymbol{\gamma}_{\boldsymbol{p}}\boldsymbol{\beta}^{\boldsymbol{T}} \right)\boldsymbol{X}^{\boldsymbol{T}}+\boldsymbol{Z}_{\boldsymbol{p}}E\left( \boldsymbol{\gamma}_{\boldsymbol{p}}{\boldsymbol{\gamma}_{\boldsymbol{m}}}^{\boldsymbol{T}} \right){\boldsymbol{Z}_{\boldsymbol{m}}}^{\boldsymbol{T}}+\boldsymbol{Z}_{\boldsymbol{p}}E\left( \boldsymbol{\gamma}_{\boldsymbol{p}}{\boldsymbol{\gamma}_{\boldsymbol{p}}}^{\boldsymbol{T}} \right){\boldsymbol{Z}_{\boldsymbol{p}}}^{\boldsymbol{T}}+E(\boldsymbol{\delta}\boldsymbol{\delta}^{\boldsymbol{T}}){)\boldsymbol{Z}}_{\boldsymbol{m,j}} \right)$$

$$=\frac{1}{N}E\left( \boldsymbol{Z}_{\boldsymbol{m,j}}^{\boldsymbol{T}}(\boldsymbol{X}(\frac{h_{d}^{2}}{M}\boldsymbol{I}_{\boldsymbol{M}})\boldsymbol{X}^{\boldsymbol{T}}+\boldsymbol{X}(\frac{\rho_{g,dm}}{M}\boldsymbol{I}_{\boldsymbol{M}}){\boldsymbol{Z}_{\boldsymbol{m}}}^{\boldsymbol{T}}+\boldsymbol{X}(\frac{\rho_{g,dp}}{M}\boldsymbol{I}_{\boldsymbol{M}}){\boldsymbol{Z}_{\boldsymbol{p}}}^{\boldsymbol{T}}+\boldsymbol{Z}_{\boldsymbol{m}}(\frac{\rho_{g,dm}}{M}\boldsymbol{I}_{\boldsymbol{M}})\boldsymbol{X}^{\boldsymbol{T}}+\boldsymbol{Z}_{\boldsymbol{m}}(\frac{h_{m}^{2}}{M}\boldsymbol{I}_{\boldsymbol{M}}){\boldsymbol{Z}_{\boldsymbol{m}}}^{\boldsymbol{T}}+\boldsymbol{Z}_{\boldsymbol{m}}(\frac{\rho_{g,mp}}{M}\boldsymbol{I}_{\boldsymbol{M}}){\boldsymbol{Z}_{\boldsymbol{p}}}^{\boldsymbol{T}}+\boldsymbol{Z}_{\boldsymbol{p}}(\frac{\rho_{g,dp}}{M}\boldsymbol{I}_{\boldsymbol{M}})\boldsymbol{X}^{\boldsymbol{T}}+\boldsymbol{Z}_{\boldsymbol{p}}(\frac{\rho_{g,mp}}{M}\boldsymbol{I}_{\boldsymbol{M}}){\boldsymbol{Z}_{\boldsymbol{m}}}^{\boldsymbol{T}}+\boldsymbol{Z}_{\boldsymbol{p}}(\frac{h_{p}^{2}}{M}\boldsymbol{I}_{\boldsymbol{M}}){\boldsymbol{Z}_{\boldsymbol{p}}}^{\boldsymbol{T}}+(1-h_{d}^{2}-h_{m}^{2}-h_{p}^{2}-\rho_{g,dm}-\rho_{g,dp}){)\boldsymbol{Z}}_{\boldsymbol{m,j}} \right)$$

$$=\frac{1}{N}\left( \frac{h_{d}^{2}}{M}E(\boldsymbol{Z}_{\boldsymbol{m,j}}^{\boldsymbol{T}}\boldsymbol{X}\boldsymbol{X}^{\boldsymbol{T}}\boldsymbol{Z}_{\boldsymbol{m,j}})+\frac{\rho_{g,dm}}{M}E(\boldsymbol{Z}_{\boldsymbol{m,j}}^{\boldsymbol{T}}\boldsymbol{X}{\boldsymbol{Z}_{\boldsymbol{m}}}^{\boldsymbol{T}}\boldsymbol{Z}_{\boldsymbol{m,j}})+\frac{\rho_{g,dp}}{M}E(\boldsymbol{Z}_{\boldsymbol{m,j}}^{\boldsymbol{T}}\boldsymbol{X}{\boldsymbol{Z}_{\boldsymbol{p}}}^{\boldsymbol{T}}\boldsymbol{Z}_{\boldsymbol{m,j}})+\frac{\rho_{g,dm}}{M}E(\boldsymbol{Z}_{\boldsymbol{m,j}}^{\boldsymbol{T}}\boldsymbol{Z}_{\boldsymbol{m}}\boldsymbol{X}^{\boldsymbol{T}}\boldsymbol{Z}_{\boldsymbol{m,j}})+\frac{h_{m}^{2}}{M}E(\boldsymbol{Z}_{\boldsymbol{m,j}}^{\boldsymbol{T}}\boldsymbol{Z}_{\boldsymbol{m}}{\boldsymbol{Z}_{\boldsymbol{m}}}^{\boldsymbol{T}}\boldsymbol{Z}_{\boldsymbol{m,j}})+\frac{\rho_{g,mp}}{M}E(\boldsymbol{Z}_{\boldsymbol{m,j}}^{\boldsymbol{T}}\boldsymbol{Z}_{\boldsymbol{m}}{\boldsymbol{Z}_{\boldsymbol{p}}}^{\boldsymbol{T}}\boldsymbol{Z}_{\boldsymbol{m,j}})+\frac{\rho_{g,dp}}{M}E(\boldsymbol{Z}_{\boldsymbol{m,j}}^{\boldsymbol{T}}\boldsymbol{Z}_{\boldsymbol{p}}\boldsymbol{X}^{\boldsymbol{T}}\boldsymbol{Z}_{\boldsymbol{m,j}})+\frac{\rho_{g,mp}}{M}E(\boldsymbol{Z}_{\boldsymbol{m,j}}^{\boldsymbol{T}}\boldsymbol{Z}_{\boldsymbol{p}}{\boldsymbol{Z}_{\boldsymbol{m}}}^{\boldsymbol{T}}\boldsymbol{Z}_{\boldsymbol{m,j}})+\frac{h_{p}^{2}}{M}E(\boldsymbol{Z}_{\boldsymbol{m,j}}^{\boldsymbol{T}}\boldsymbol{Z}_{\boldsymbol{p}}{\boldsymbol{Z}_{\boldsymbol{p}}}^{\boldsymbol{T}}\boldsymbol{Z}_{\boldsymbol{m,j}})+(1-h_{d}^{2}-h_{m}^{2}-h_{p}^{2}-\rho_{g,dm}-\rho_{g,dp}){E(Z_{m,j}^{T}Z}_{m,j}) \right)$$

$$\approx\frac{1}{N}\left( \frac{h_{d}^{2}N^{2}}{M}\left( \frac{l_{j}}{4}+\frac{M}{N} \right)+\frac{\rho_{g,dm}N^{2}}{2M}\left( l_{j}+\frac{M}{N} \right)+\frac{\rho_{g,dp}N^{2}}{2M}\left( \frac{M}{N} \right)+\frac{\rho_{g,dm}N^{2}}{2M}\left( l_{j}+\frac{M}{N} \right)+\frac{h_{m}^{2}N^{2}}{M}\left( l_{j}+\frac{M}{N} \right)+\frac{\rho_{g,dp}N^{2}}{2M}\left( \frac{M}{N} \right)+(1-h_{d}^{2}-h_{m}^{2}-h_{p}^{2}-\rho_{g,dm}-\rho_{g,dp})N \right)$$

$$=\frac{N}{M}l_{j}\left( \frac{h_{d}^{2}}{4}+h_{m}^{2}+\rho_{g,dm} \right)+h_{d}^{2}+h_{m}^{2}+h_{p}^{2}+\rho_{g,dm}+\rho_{g,dp}+1-h_{d}^{2}-h_{m}^{2}-h_{p}^{2}-\rho_{g,dm}-\rho_{g,dp}$$

$$=\frac{N}{M}l_{j}(\frac{h_{d}^{2}}{4}+h_{m}^{2}+\rho_{g,dm})+1$$

where $l_{j}=\sum_{k=1}^{M} r_{jk}^{2}$ refers to the LD score for SNP *j*, with $r_{jk}^{2}$ being the squared correlation between variants *j* and *k*. The steps involving the approximation of the expectation of the product of four random variables is justified below.

Our result implies that estimates of the proportion of variance due to indirect maternal genetic effects are biased upwards by ¼ of the variance due to direct genetic effects, plus the covariance between direct and indirect maternal genetic effects.

By an analogous argument, the LD score regression of a GWAS of offspring phenotype on paternal genotype is:

$$E(z_{j}^{2})=\frac{N}{M}l_{j}(\frac{h_{d}^{2}}{4}+h_{p}^{2}+\rho_{g,dp})+1$$

### S6. Approximation of the expectation of the product of four random variables (univariate LD score regression, maternal and paternal GWAS)

To calculate the expectation $E\left( {\boldsymbol{Z}_{\boldsymbol{m,j}}}^{\boldsymbol{T}}\boldsymbol{XX}^{\boldsymbol{T}}\boldsymbol{Z}_{\boldsymbol{m,j}} \right)$, we first calculate $E\left( {\boldsymbol{Z}_{\boldsymbol{m,j}}}^{\boldsymbol{T}}\boldsymbol{X}_{\boldsymbol{k}}\boldsymbol{X}_{\boldsymbol{k}}^{\boldsymbol{T}}\boldsymbol{Z}_{\boldsymbol{m,j}} \right)$ between SNPs *j* and *k* before summing across *k* =1 to *M* loci.

$$E\left( {\boldsymbol{Z}_{\boldsymbol{m,j}}}^{\boldsymbol{T}}{\boldsymbol{X}_{\boldsymbol{k}}\boldsymbol{X}_{\boldsymbol{k}}}^{\boldsymbol{T}}\boldsymbol{Z}_{\boldsymbol{m,j}} \right)=N^{2}E(\hat{r}_{Z_{m,j}X_{k}}^{2})$$

$$=N^{2}\left( var\left( \hat{r}_{Z_{m,j}X_{k}} \right)+E\left( \hat{r}_{Z_{m,j}X_{k}} \right)E\left( \hat{r}_{Z_{m,j}X_{k}} \right) \right)$$

$$\approx N^{2}\left( var\left( \hat{r}_{Z_{m,j}X_{k}} \right)+\frac{1}{4}r_{jk}^{2} \right)$$

where we assume $E\left( \hat{r}_{Z_{m,j}X_{k}} \right)\approx{\frac{1}{2}r}_{jk}$.

Now:

$$var\left( \hat{r}_{Z_{m,j}X_{k}} \right)=cov\left( \frac{\sum_{i} X_{ik}Z_{m,ij}}{N},\frac{\sum_{i} X_{ik}Z_{m,ij}}{N} \right)$$

$$=\frac{1}{N}cov(Z_{m,j}X_{k},Z_{m,j}X_{k})$$

$$=\frac{1}{N}\left[ E\left( {Z_{m,j}}^{2}{X_{k}}^{2} \right)-E\left( Z_{m,j}X_{k} \right)E\left( Z_{m,j}X_{k} \right) \right]$$

$$=\frac{1}{N}\left[ E\left( {Z_{m,j}}^{2}{X_{k}}^{2} \right)-\frac{1}{4}{r_{jk}}^{2} \right]$$

$$=\frac{1}{N}\left[ 1+cov\left( {Z_{m,j}}^{2},{X_{k}}^{2} \right)-\frac{1}{4}{r_{jk}}^{2} \right]$$

since $E\left( {Z_{m,j}}^{2}{X_{k}}^{2} \right)= cov\left( {Z_{m,j}}^{2},{X_{k}}^{2} \right)+E\left( Z_{m,j}^{2} \right)E\left( X_{k}^{2} \right)= cov\left( {Z_{m,j}}^{2},{X_{k}}^{2} \right)+1$

$$\therefore E\left( {\boldsymbol{Z}_{\boldsymbol{m,j}}}^{\boldsymbol{T}}{\boldsymbol{X}_{\boldsymbol{k}}\boldsymbol{X}_{\boldsymbol{k}}}^{\boldsymbol{T}}\boldsymbol{Z}_{\boldsymbol{m,j}} \right)=N^{2}\left( \frac{1}{4}r_{jk}^{2}+\frac{1}{N}\left[ 1+cov\left( {Z_{m,j}}^{2},{X_{k}}^{2} \right)-\frac{1}{4}{r_{jk}}^{2} \right] \right)$$

Taking the summation over M loci,

$$\sum_{k=1}^{M} E\left( {\boldsymbol{Z}_{\boldsymbol{m}\boldsymbol{,}\boldsymbol{j}}}^{\boldsymbol{T}}{\boldsymbol{X}_{\boldsymbol{k}}\boldsymbol{X}_{\boldsymbol{k}}}^{\boldsymbol{T}}\boldsymbol{Z}_{\boldsymbol{m}\boldsymbol{,}\boldsymbol{j}} \right)=N^{2}\left( \frac{1}{4}\sum_{k=1}^{M} {r_{jk}}^{2}+\sum_{k=1}^{M} \frac{1}{N}\left[ 1+cov\left( {Z_{m,j}}^{2},{X_{k}}^{2} \right)-\frac{1}{4}{r_{jk}}^{2} \right] \right)$$

$$=N^{2}\left( \frac{1}{4}l_{j}+\frac{M}{N}+\frac{\sum_{1}^{M} cov\left( {Z_{m,j}}^{2},{X_{k}}^{2} \right)}{N}-\frac{l_{j}}{4N} \right)$$

$$\approx N^{2}\left( \frac{1}{4}l_{j}+\frac{M}{N} \right)$$

since the number of SNPs in LD with the index variant is small compared to the number of SNPs across the genome that influence the trait.

Therefore:

$$E\left( {\boldsymbol{Z}_{\boldsymbol{m,j}}}^{\boldsymbol{T}}\boldsymbol{XX}^{\boldsymbol{T}}\boldsymbol{Z}_{\boldsymbol{m,j}} \right)\approx N^{2}\left( \frac{1}{4}l_{j}+\frac{M}{N} \right)$$

To calculate the expectation $E\left( {\boldsymbol{Z}_{\boldsymbol{m,j}}}^{\boldsymbol{T}}{\boldsymbol{X}\boldsymbol{Z}_{\boldsymbol{m}}}^{\boldsymbol{T}}\boldsymbol{Z}_{\boldsymbol{m,j}} \right)$, we first calculate $E\left( {\boldsymbol{Z}_{\boldsymbol{m,j}}}^{\boldsymbol{T}}{\boldsymbol{X}_{\boldsymbol{k}}\boldsymbol{Z}_{\boldsymbol{k}}}^{\boldsymbol{T}}\boldsymbol{Z}_{\boldsymbol{m,j}} \right)$ between SNPs *j* and *k* before summing across *k* =1 to *M* loci.

$$E\left( {\boldsymbol{Z}_{\boldsymbol{m,j}}}^{\boldsymbol{T}}{\boldsymbol{X}_{\boldsymbol{k}}\boldsymbol{Z}_{\boldsymbol{k}}}^{\boldsymbol{T}}\boldsymbol{Z}_{\boldsymbol{m,j}} \right)=N^{2}E\left( \hat{r}_{Z_{m,j}X_{k}}\hat{r}_{Z_{m,j}Z_{m,k}} \right)$$

$$=N^{2}\left( cov\left( \hat{r}_{Z_{m,j}X_{k}},\hat{r}_{Z_{m,j}Z_{m,k}} \right)+E\left( \hat{r}_{Z_{m,j}X_{k}} \right)E\left( \hat{r}_{Z_{m,j}Z_{m,k}} \right) \right)$$

$$\approx N^{2}\left( cov\left( \hat{r}_{Z_{m,j}X_{k}},\hat{r}_{Z_{m,j}Z_{m,k}} \right)+\frac{1}{2}r_{jk}^{2} \right)$$

Now:

$$cov\left( \hat{r}_{Z_{m,j}X_{k}},\hat{r}_{Z_{m,j}Z_{m,k}} \right)=cov\left( \frac{\sum_{i} Z_{m,ij}X_{ik}}{N},\frac{\sum_{i} Z_{m,ij}Z_{m,ik}}{N} \right)$$

$$=\frac{1}{N}cov(Z_{m,j}X_{k},Z_{m,j}Z_{m,k})$$

$$=\frac{1}{N}\left[ E\left( {Z_{m,j}}^{2}X_{k}Z_{m,k} \right)-E\left( Z_{m,j}X_{k} \right)E\left( Z_{m,j}Z_{m,k} \right) \right]$$

$$=\frac{1}{N}\left[ E\left( {Z_{m,j}}^{2}X_{k}Z_{m,k} \right)-\frac{1}{2}{r_{jk}}^{2} \right]$$

$$=\frac{1}{N}\left[ \frac{1}{2}+cov\left( {Z_{m,j}}^{2},X_{k}Z_{m,k} \right)-\frac{1}{2}{r_{jk}}^{2} \right]$$

since $E\left( {Z_{m,j}}^{2}X_{k}Z_{m,k} \right)= cov\left( {Z_{m,j}}^{2},X_{k}Z_{m,k} \right)+E\left( Z_{m,j}^{2} \right)E\left( X_{k}Z_{m,k} \right)= cov\left( {Z_{m,j}}^{2},X_{k}Z_{m,k} \right)+\frac{1}{2}$

$$\therefore E\left( {\boldsymbol{Z}_{\boldsymbol{m,j}}}^{\boldsymbol{T}}{\boldsymbol{X}_{\boldsymbol{k}}\boldsymbol{Z}_{\boldsymbol{m,k}}}^{\boldsymbol{T}}\boldsymbol{Z}_{\boldsymbol{m,j}} \right)=N^{2}\left( \frac{1}{2}r_{jk}^{2}+\frac{1}{N}\left[ \frac{1}{2}+cov\left( {Z_{m,j}}^{2},X_{k}Z_{m,k} \right)-\frac{1}{2}{r_{jk}}^{2} \right] \right)$$

Taking the summation over M loci,

$$\sum_{k=1}^{M} E\left( {\boldsymbol{Z}_{\boldsymbol{m}\boldsymbol{,}\boldsymbol{j}}}^{\boldsymbol{T}}{\boldsymbol{X}_{\boldsymbol{k}}\boldsymbol{Z}_{\boldsymbol{m}\boldsymbol{,}\boldsymbol{k}}}^{\boldsymbol{T}}\boldsymbol{Z}_{\boldsymbol{m}\boldsymbol{,}\boldsymbol{j}} \right)=N^{2}\left( \frac{1}{2}\sum_{k=1}^{M} {r_{jk}}^{2}+\sum_{k=1}^{M} \frac{1}{N}\left[ \frac{1}{2}+cov\left( {Z_{m,j}}^{2},X_{k}Z_{m,k} \right)-\frac{1}{2}{r_{jk}}^{2} \right] \right)$$

$$=N^{2}\left( \frac{1}{2}l_{j}+\frac{M}{2N}+\frac{\sum_{k=1}^{M} cov\left( {Z_{m,j}}^{2},X_{k}Z_{m,k} \right)}{N}-\frac{l_{j}}{2N} \right)$$

$$\approx N^{2}\left( \frac{1}{2}l_{j}+\frac{M}{2N} \right)$$

since the number of SNPs in LD with the index variant is small compared to the number of SNPs across the genome that influence the trait.

Therefore:

$$E\left( {\boldsymbol{Z}_{\boldsymbol{m,j}}}^{\boldsymbol{T}}{\boldsymbol{X}\boldsymbol{Z}_{\boldsymbol{m}}}^{\boldsymbol{T}}\boldsymbol{Z}_{\boldsymbol{m,j}} \right)\approx N^{2}\left( \frac{1}{2}l_{j}+\frac{M}{2N} \right)$$

Since the result is a scalar, it follows then that:

$$E\left( {\boldsymbol{Z}_{\boldsymbol{m,j}}}^{\boldsymbol{T}}{\boldsymbol{X}\boldsymbol{Z}_{\boldsymbol{m}}}^{\boldsymbol{T}}\boldsymbol{Z}_{\boldsymbol{m,j}} \right)=E\left( {\boldsymbol{Z}_{\boldsymbol{m,j}}}^{\boldsymbol{T}}{\boldsymbol{X}\boldsymbol{Z}_{\boldsymbol{m}}}^{\boldsymbol{T}}\boldsymbol{Z}_{\boldsymbol{m,j}} \right)^{T}=E\left( {\boldsymbol{Z}_{\boldsymbol{m,j}}}^{\boldsymbol{T}}{\boldsymbol{Z}_{\boldsymbol{m}}\boldsymbol{X}}^{\boldsymbol{T}}\boldsymbol{Z}_{\boldsymbol{m,j}} \right)\approx N^{2}\left( \frac{1}{2}l_{j}+\frac{M}{2N} \right)$$

To calculate the expectation $E\left( \boldsymbol{Z}_{\boldsymbol{m,j}}^{\boldsymbol{T}}\boldsymbol{X}{\boldsymbol{Z}_{\boldsymbol{p}}}^{\boldsymbol{T}}\boldsymbol{Z}_{\boldsymbol{m,j}} \right)$, we first calculate $E\left( {\boldsymbol{Z}_{\boldsymbol{m,j}}}^{\boldsymbol{T}}{\boldsymbol{X}_{\boldsymbol{k}}\boldsymbol{Z}_{\boldsymbol{p,k}}}^{\boldsymbol{T}}\boldsymbol{Z}_{\boldsymbol{m,j}} \right)$ between SNPs *j* and *k* before summing across *k* =1 to *M* loci.

$$E\left( {\boldsymbol{Z}_{\boldsymbol{m,j}}}^{\boldsymbol{T}}{\boldsymbol{X}_{\boldsymbol{k}}\boldsymbol{Z}_{\boldsymbol{p,k}}}^{\boldsymbol{T}}\boldsymbol{Z}_{\boldsymbol{m,j}} \right)=N^{2}E\left( \hat{r}_{Z_{m,j}X_{k}}\hat{r}_{Z_{m,j}Z_{p,k}} \right)$$

$$=N^{2}\left( cov\left( \hat{r}_{Z_{m,j}X_{k}},\hat{r}_{Z_{m,j}Z_{p,k}} \right)+E\left( \hat{r}_{Z_{m,j}X_{k}} \right)E\left( \hat{r}_{Z_{m,j}Z_{p,k}} \right) \right)$$

$$\approx N^{2}\left( cov\left( \hat{r}_{Z_{m,j}X_{k}},\hat{r}_{Z_{m,j}Z_{p,k}} \right) \right)$$

Now:

$$cov\left( \hat{r}_{Z_{m,j}X_{k}},\hat{r}_{Z_{m,j}Z_{p,k}} \right)=cov\left( \frac{\sum_{i} Z_{m,ij}X_{ik}}{N},\frac{\sum_{i} Z_{m,ij}Z_{p,ik}}{N} \right)$$

$$=\frac{1}{N}cov(Z_{m,j}X_{k},Z_{m,j}Z_{p,k})$$

$$=\frac{1}{N}\left[ E\left( {Z_{m,j}}^{2}X_{k}Z_{p,k} \right)-E\left( Z_{m,j}X_{k} \right)E\left( Z_{m,j}Z_{p,k} \right) \right]$$

$$=\frac{1}{N}\left[ E\left( {Z_{m,j}}^{2}X_{k}Z_{p,k} \right) \right]$$

$$=\frac{1}{N}\left[ \frac{1}{2}+cov\left( {Z_{j}}^{2},X_{k}Z_{k} \right)-\frac{1}{2}{r_{jk}}^{2} \right]$$

since $E\left( {Z_{m,j}}^{2}X_{k}Z_{p,k} \right)= cov\left( {Z_{m,j}}^{2},X_{k}Z_{p,k} \right)+E\left( Z_{m,j}^{2} \right)E\left( X_{k}Z_{p,k} \right)= cov\left( {Z_{m,j}}^{2},X_{k}Z_{p,k} \right)+\frac{1}{2}$

$$\therefore E\left( {\boldsymbol{Z}_{\boldsymbol{m,j}}}^{\boldsymbol{T}}{\boldsymbol{X}_{\boldsymbol{k}}\boldsymbol{Z}_{\boldsymbol{p,k}}}^{\boldsymbol{T}}\boldsymbol{Z}_{\boldsymbol{m,j}} \right)=N^{2}\left( \frac{1}{N}\left[ \frac{1}{2}+cov\left( {Z_{m,j}}^{2},X_{k}Z_{p,k} \right) \right] \right)$$

Taking the summation over M loci,

$$\sum_{k=1}^{M} E\left( {\boldsymbol{Z}_{\boldsymbol{m}\boldsymbol{,}\boldsymbol{j}}}^{\boldsymbol{T}}{\boldsymbol{X}_{\boldsymbol{k}}\boldsymbol{Z}_{\boldsymbol{p}\boldsymbol{,}\boldsymbol{k}}}^{\boldsymbol{T}}\boldsymbol{Z}_{\boldsymbol{m}\boldsymbol{,}\boldsymbol{j}} \right)=N^{2}\left( \sum_{k=1}^{M} \frac{1}{N}\left[ \frac{1}{2}+cov\left( {Z_{m,j}}^{2},X_{k}Z_{p,k} \right) \right] \right)$$

$$=N^{2}\left( \frac{M}{2N}+\frac{\sum_{k=1}^{M} cov\left( {Z_{m,j}}^{2},X_{k}Z_{p,k} \right)}{N} \right)$$

$$\approx N^{2}\left( \frac{M}{2N} \right)$$

since the number of SNPs in LD with the index variant is small compared to the number of SNPs across the genome that influence the trait.

Therefore:

$$E\left( \boldsymbol{Z}_{\boldsymbol{m,j}}^{\boldsymbol{T}}\boldsymbol{X}{\boldsymbol{Z}_{\boldsymbol{p}}}^{\boldsymbol{T}}\boldsymbol{Z}_{\boldsymbol{m,j}} \right)\approx\frac{MN}{2}$$

Since the result is a scalar, it follows then that:

$$E\left( \boldsymbol{Z}_{\boldsymbol{m,j}}^{\boldsymbol{T}}\boldsymbol{X}{\boldsymbol{Z}_{\boldsymbol{p}}}^{\boldsymbol{T}}\boldsymbol{Z}_{\boldsymbol{m,j}} \right)=E\left( \boldsymbol{Z}_{\boldsymbol{m,j}}^{\boldsymbol{T}}\boldsymbol{X}{\boldsymbol{Z}_{\boldsymbol{p}}}^{\boldsymbol{T}}\boldsymbol{Z}_{\boldsymbol{m,j}} \right)^{T}=E\left( {\boldsymbol{Z}_{\boldsymbol{m,j}}}^{\boldsymbol{T}}{\boldsymbol{Z}_{\boldsymbol{p}}\boldsymbol{X}}^{\boldsymbol{T}}\boldsymbol{Z}_{\boldsymbol{m,j}} \right)\approx\frac{MN}{2}$$

To calculate the expectation $E\left( {\boldsymbol{Z}_{\boldsymbol{m,j}}}^{\boldsymbol{T}}{\boldsymbol{Z}_{\boldsymbol{m}}\boldsymbol{Z}_{\boldsymbol{m}}}^{\boldsymbol{T}}\boldsymbol{Z}_{\boldsymbol{m,j}} \right)$, we first calculate $E\left( {\boldsymbol{Z}_{\boldsymbol{m,j}}}^{\boldsymbol{T}}{\boldsymbol{Z}_{\boldsymbol{m,k}}\boldsymbol{Z}_{\boldsymbol{m,k}}}^{\boldsymbol{T}}\boldsymbol{Z}_{\boldsymbol{m,j}} \right)$ between SNPs *j* and *k* before summing across *k* =1 to *M* loci.

$$E\left( {\boldsymbol{Z}_{\boldsymbol{m,j}}}^{\boldsymbol{T}}{\boldsymbol{Z}_{\boldsymbol{m,k}}\boldsymbol{Z}_{\boldsymbol{m,k}}}^{\boldsymbol{T}}\boldsymbol{Z}_{\boldsymbol{m,j}} \right)=N^{2}E(\hat{r}_{jk}^{2})$$

$$=N^{2}\left( var\left( \hat{r}_{jk} \right)+E\left( \hat{r}_{jk} \right)E\left( \hat{r}_{jk} \right) \right)$$

$$\approx N^{2}\left( var\left( \hat{r}_{jk} \right)+r_{jk}^{2} \right)$$

where we assume $E\left( \hat{r}_{jk} \right)\approx r_{jk}$.

Now:

$$var\left( \hat{r}_{jk} \right)=cov\left( \frac{\sum_{i} Z_{m,ij}Z_{m,ik}}{N},\frac{\sum_{i} Z_{m,ij}Z_{m,ik}}{N} \right)$$

$$=\frac{1}{N}cov(Z_{m,j}Z_{m,k},Z_{m,j}Z_{m,k})$$

$$=\frac{1}{N}\left[ E\left( {Z_{m,j}}^{2}{Z_{m,k}}^{2} \right)-E\left( Z_{m,j}Z_{m,k} \right)E\left( Z_{m,j}Z_{m,k} \right) \right]$$

$$=\frac{1}{N}\left[ E\left( {Z_{m,j}}^{2}{Z_{m,k}}^{2} \right)-{r_{jk}}^{2} \right]$$

$$=\frac{1}{N}\left[ 1+cov\left( {Z_{m,j}}^{2}{Z_{m,k}}^{2} \right)-{r_{jk}}^{2} \right]$$

since $E\left( {Z_{m,j}}^{2}{Z_{m,k}}^{2} \right)= cov\left( {Z_{m,j}}^{2}{Z_{m,k}}^{2} \right)+E\left( {Z_{m,j}}^{2} \right)E\left( {Z_{m,k}}^{2} \right)= cov\left( {Z_{m,j}}^{2}{Z_{m,k}}^{2} \right)+1$

$$\therefore E\left( {\boldsymbol{Z}_{\boldsymbol{m,j}}}^{\boldsymbol{T}}{\boldsymbol{Z}_{\boldsymbol{m,k}}\boldsymbol{Z}_{\boldsymbol{m,k}}}^{\boldsymbol{T}}\boldsymbol{Z}_{\boldsymbol{m,j}} \right)=N^{2}\left( r_{jk}^{2}+\frac{1}{N}\left[ 1+cov\left( {Z_{m,j}}^{2}{Z_{m,k}}^{2} \right)-{r_{jk}}^{2} \right] \right)$$

Taking the summation over M loci,

$$\sum_{k=1}^{M} E\left( {\boldsymbol{Z}_{\boldsymbol{m}\boldsymbol{,}\boldsymbol{j}}}^{\boldsymbol{T}}{\boldsymbol{Z}_{\boldsymbol{m}\boldsymbol{,}\boldsymbol{k}}\boldsymbol{Z}_{\boldsymbol{m}\boldsymbol{,}\boldsymbol{k}}}^{\boldsymbol{T}}\boldsymbol{Z}_{\boldsymbol{m}\boldsymbol{,}\boldsymbol{j}} \right)=N^{2}\left( \sum_{k=1}^{M} {r_{jk}}^{2}+\sum_{k=1}^{M} \frac{1}{N}\left[ 1+cov\left( {Z_{m,j}}^{2}{Z_{m,k}}^{2} \right)-{r_{jk}}^{2} \right] \right)$$

$$=N^{2}\left( l_{j}+\frac{M}{N}+\frac{\sum_{k=1}^{M} cov\left( {Z_{m,j}}^{2}{Z_{m,k}}^{2} \right)}{N}-\frac{l_{j}}{N} \right)$$

$$\approx N^{2}\left( l_{j}+\frac{M}{N} \right)$$

since the number of SNPs in LD with the index variant is small compared to the number of SNPs across the genome that influence the trait.

Therefore:

$$E\left( {\boldsymbol{Z}_{\boldsymbol{m,j}}}^{\boldsymbol{T}}{\boldsymbol{Z}_{\boldsymbol{m}}\boldsymbol{Z}_{\boldsymbol{m}}}^{\boldsymbol{T}}\boldsymbol{Z}_{\boldsymbol{m,j}} \right)\approx N^{2}\left( l_{j}+\frac{M}{N} \right)$$

Finally,

$$E\left( \boldsymbol{Z}_{\boldsymbol{m,j}}^{\boldsymbol{T}}\boldsymbol{Z}_{\boldsymbol{m}}{\boldsymbol{Z}_{\boldsymbol{p}}}^{\boldsymbol{T}}\boldsymbol{Z}_{\boldsymbol{m,j}} \right)=E\left( \boldsymbol{Z}_{\boldsymbol{m,j}}^{\boldsymbol{T}}\boldsymbol{Z}_{\boldsymbol{p}}{\boldsymbol{Z}_{\boldsymbol{m}}}^{\boldsymbol{T}}\boldsymbol{Z}_{\boldsymbol{m,j}} \right)= E\left( {\boldsymbol{Z}_{\boldsymbol{m,j}}}^{\boldsymbol{T}}{\boldsymbol{Z}_{\boldsymbol{p}}\boldsymbol{Z}_{\boldsymbol{p}}}^{\boldsymbol{T}}\boldsymbol{Z}_{\boldsymbol{m,j}} \right)=0$$

because maternal and paternal genotypes are independent.

### S7. Genotyped Mother (Father) Offspring pairs where the offspring has been phenotyped: Estimates of the genetic covariance from bivariate LD score regression analysis of marginal GWAS are also biased in the presence of direct and indirect genetic effects

We assume a trait influenced by both direct additive genetic effects, indirect maternal effects, and indirect paternal genetic effects. We assume that two GWAS have been performed- GWAS 1 where the offspring’s trait ($\boldsymbol{y}_{\boldsymbol{1}}$) has been regressed on their own genotype, and GWAS 2, where the offspring’s trait ($\boldsymbol{y}_{\boldsymbol{2}}$) has been regressed on their mother’s genotype. The offspring in the first GWAS, may or may not be in the second GWAS. We assume the following underlying random effects models in the population:

$$\boldsymbol{y}_{\boldsymbol{1}}=\boldsymbol{X\beta}+\boldsymbol{Z}_{\boldsymbol{m}}\boldsymbol{\gamma}_{\boldsymbol{m}}+\boldsymbol{Z}_{\boldsymbol{p}}\boldsymbol{\gamma}_{\boldsymbol{p}}+\boldsymbol{\delta}$$

$$\boldsymbol{y}_{\boldsymbol{2}}=\boldsymbol{U\beta}+\boldsymbol{W}_{\boldsymbol{m}}\boldsymbol{\gamma}_{\boldsymbol{m}}+\boldsymbol{W}_{\boldsymbol{p}}\boldsymbol{\gamma}_{\boldsymbol{p}}+\boldsymbol{\varepsilon}$$

where

**y_1_** is an N_1_ x 1 matrix of standardized phenotypes where N_1_ is the number of unrelated individuals in GWAS 1 (e.g. A GWAS of offspring trait on offspring genotype)

**y_2_** is an N_2_ x 1 matrix of standardized phenotypes where N_2_ is the number of unrelated individuals in GWAS 2 (e.g. A GWAS of offspring trait on maternal genotype)

**X** is an N_1_ x M matrix of genotypes in the offspring that have been standardized to mean zero and variance one, where M is the complete set of genetic variation across the genome influencing the trait (The **X** matrix is the matrix of offspring genotypes in the GWAS where the offspring trait is regressed on the offspring genotype)

**U** is an N_2_ x M matrix of offspring genotypes that have been standardized to mean zero and variance one, where M is the complete set of genetic variation across the genome influencing the offspring’s trait in sample 2 (The **U** matrix is the matrix of offspring genotypes in the second GWAS where offspring trait is regressed on maternal genotype)

$\boldsymbol{\beta}$ is an M x 1 column vector of per-standardized direct additive genotype effect sizes

**Z_m_** is an N_1_ x M matrix of genotypes in the individual’s mother that have been standardized to mean zero and variance one, where M is the complete set of genetic variation across the genome influencing the trait (The **Z_m_** matrix is the matrix of maternal genotypes in the first GWAS where the offspring trait is regressed on the offspring genotype)

**Z_p_** is an N_1_ x M matrix of genotypes in the individual’s father that have been standardized to mean zero and variance one, where M is the complete set of genetic variation across the genome influencing the trait (The **Z_p_** matrix is the matrix of paternal genotypes in the first GWAS where the offspring trait is regressed on the offspring genotype)

**W_m_** is an N_2_ x M matrix of maternal genotypes that influences the genome of their offspring and have been standardized to mean zero and variance one, where M is the complete set of genetic variation across the genome influencing the trait (The **W_m_** matrix is the matrix of maternal genotypes in the second GWAS where offspring trait is regressed on maternal genotype)

**W_p_** is an N_2_ x M matrix of paternal genotypes that influences the genome of their offspring and have been standardized to mean zero and variance one, where M is the complete set of genetic variation across the genome influencing the trait (The **W_p_** matrix is the matrix of paternal genotypes in the second GWAS where offspring trait is regressed on maternal genotype)

$\boldsymbol{\gamma}_{\boldsymbol{m}}$ is an M x 1 column vector of per-standardized indirect maternal additive genotype effect sizes

$\boldsymbol{\gamma}_{\boldsymbol{p}}$ is an M x 1 column vector of per-standardized indirect paternal additive genotype effect sizes

$\boldsymbol{\delta}$ is an N_1_ x 1 column vector of errors representing environmental and non-additive genetic effects

$\boldsymbol{\varepsilon}$ is an N_2_ x 1 column vector of errors representing environmental and non-additive genetic effects

N_1_ and N_2_ refer to the number of individuals present in GWAS 1 (regression of offspring trait on offspring genotype) and GWAS 2 (regression of offspring trait on maternal genotype). N_MO_ quantifies the amount of complete genotyped mother-offspring pairs, where the offspring present in the first GWAS is also present in the second GWAS. At the extremes, the two GWAS may consist of completely independent sets of individuals, in which case X and U represent completely independent matrices. Conversely, the individuals may be entirely overlapping in which case the offspring in the first GWAS are the same as in the second GWAS and the matrices **X** and **U** are the same, and **Z_m_** and **W_m_** are the same.

The variance of the random effects is given by:

$$cov[\left( \boldsymbol{\beta},\boldsymbol{\gamma}_{\boldsymbol{m}},\boldsymbol{\gamma}_{\boldsymbol{f}} \right)]=\frac{1}{M}\left( \begin{matrix} h_{d}^{2}\boldsymbol{I}_{\boldsymbol{M}} & \rho_{g,dm}\boldsymbol{I}_{\boldsymbol{M}} & \rho_{g,dp}\boldsymbol{I}_{\boldsymbol{M}} \\ \rho_{g,dm}\boldsymbol{I}_{\boldsymbol{M}} & h_{m}^{2}\boldsymbol{I}_{\boldsymbol{M}} & \rho_{g,mp}\boldsymbol{I}_{\boldsymbol{M}} \\ \rho_{g,dp}\boldsymbol{I}_{\boldsymbol{M}} & \rho_{g,mp}\boldsymbol{I}_{\boldsymbol{M}} & h_{p}^{2}\boldsymbol{I}_{\boldsymbol{M}} \end{matrix} \right)$$

$$cov[\left( \boldsymbol{\delta},\boldsymbol{\varepsilon} \right)]=\left( \begin{matrix} {(1-h_{d}^{2}-h_{m}^{2}-h_{p}^{2}-\rho_{g,dm}-\rho_{g,dp})\mathbf{I}}_{N_{1}} & (1-h_{d}^{2}-h_{m}^{2}-h_{p}^{2}-\rho_{g,dm}-\rho_{g,dp})\mathbf{O} \\ (1-h_{d}^{2}-h_{m}^{2}-h_{p}^{2}-\rho_{g,dm}-\rho_{g,dp})\mathbf{O}^{T} & {(1-h_{d}^{2}-h_{m}^{2}-h_{p}^{2}-\rho_{g,dm}-\rho_{g,dp})\mathbf{I}}_{N_{2}} \end{matrix} \right)$$

where **I_k_** is an identity matrix of rank k,$\mathbf{O}$ is a N_1_ x N_2_ overlap matrix where the elements *O_ij_* are 1 if individual *i* in GWAS one is the same individual as *j* in GWAS two and zero otherwise, $h_{d}^{2}$ is the proportion of variance due to direct genetic effects, $h_{m}^{2}$ is the proportion of variance due to indirect maternal genetic effects, , $h_{p}^{2}$ is the proportion of variance due to indirect paternal genetic effects, $\rho_{g,dm}$ is the covariance between direct and indirect maternal genetic effects, $\rho_{g,dp}$ is the covariance between direct and indirect paternal genetic effects, and $\rho_{g,mp}$ is the covariance between indirect maternal and paternal genetic effects.

The linear regression Z scores for offspring phenotype **y_1_** regressed on offspring genotype SNP **X_j_** is:

$$z_{1j}=\frac{\boldsymbol{X}_{\boldsymbol{j}}^{\boldsymbol{T}}\boldsymbol{y}_{\boldsymbol{1}}}{\sqrt{N_{1}}}$$

Likewise, the linear regression Z scores for offspring phenotype **y_2_** regressed on maternal genotype SNP **W_m,j_** is:

$$z_{2j}=\frac{\boldsymbol{W}_{\boldsymbol{m,j}}^{\boldsymbol{T}}\boldsymbol{y}_{\boldsymbol{2}}}{\sqrt{N_{2}}}$$

We are interested in calculating the expectation of the cross product of Z scores calculated in N_1_ offspring individuals where offspring phenotype has been regressed on offspring genotype, and N_2_ mothers who have had their offspring’s trait regressed on maternal genotype. We assume that N_MO_ genotyped mother offspring pairs overlap across the samples and contribute to both GWAS:

$$E(z_{1j}z_{2j})=E(E{(z}_{1j}z_{2j}|\boldsymbol{X,U,}\boldsymbol{Z}_{\boldsymbol{m}}\boldsymbol{,}\boldsymbol{Z}_{\boldsymbol{p}}\boldsymbol{,}\boldsymbol{W}_{\boldsymbol{m}}\boldsymbol{,}\boldsymbol{W}_{\boldsymbol{p}}))$$

$$=E\left( E\left( \frac{\boldsymbol{X}_{\boldsymbol{j}}^{\boldsymbol{T}}\boldsymbol{y}_{\boldsymbol{1}}}{\sqrt{N_{1}}}\frac{\boldsymbol{W}_{\boldsymbol{m,j}}^{\boldsymbol{T}}\boldsymbol{y}_{\boldsymbol{2}}}{\sqrt{N_{2}}} | \boldsymbol{X,U,}\boldsymbol{Z}_{\boldsymbol{m}}\boldsymbol{,}\boldsymbol{Z}_{\boldsymbol{p}}\boldsymbol{,}\boldsymbol{W}_{\boldsymbol{m}}\boldsymbol{,}\boldsymbol{W}_{\boldsymbol{p}} \right) \right)$$

$$=\frac{1}{\sqrt{N_{1}N_{2}}}E\left( E\left( \boldsymbol{X}_{\boldsymbol{j}}^{\boldsymbol{T}}\boldsymbol{y}_{\boldsymbol{1}}{\boldsymbol{y}_{\boldsymbol{2}}^{\boldsymbol{T}}\boldsymbol{W}}_{\boldsymbol{m,j}} | \boldsymbol{X,U,}\boldsymbol{Z}_{\boldsymbol{m}}\boldsymbol{,}\boldsymbol{Z}_{\boldsymbol{p}}\boldsymbol{,}\boldsymbol{W}_{\boldsymbol{m}}\boldsymbol{,}\boldsymbol{W}_{\boldsymbol{p}} \right) \right)$$

$$=\frac{1}{\sqrt{N_{1}N_{2}}}E\left( E\left( \boldsymbol{X}_{\boldsymbol{j}}^{\boldsymbol{T}}(\boldsymbol{X\beta}+\boldsymbol{Z}_{\boldsymbol{m}}\boldsymbol{\gamma}_{\boldsymbol{m}}+\boldsymbol{Z}_{\boldsymbol{p}}\boldsymbol{\gamma}_{\boldsymbol{p}}+\boldsymbol{\delta}){{(\boldsymbol{U\beta}+\boldsymbol{W}_{\boldsymbol{m}}\boldsymbol{\gamma}_{\boldsymbol{m}}+\boldsymbol{W}_{\boldsymbol{p}}\boldsymbol{\gamma}_{\boldsymbol{p}}+\boldsymbol{\varepsilon})}^{T}\boldsymbol{W}}_{\boldsymbol{m,j}} | \boldsymbol{X,U,}\boldsymbol{Z}_{\boldsymbol{m}}\boldsymbol{,}\boldsymbol{Z}_{\boldsymbol{p}}\boldsymbol{,}\boldsymbol{W}_{\boldsymbol{m}}\boldsymbol{,}\boldsymbol{W}_{\boldsymbol{p}} \right) \right)$$

$$=\frac{1}{\sqrt{N_{1}N_{2}}}E\left( E\left( \boldsymbol{X}_{\boldsymbol{j}}^{\boldsymbol{T}}(\boldsymbol{X\beta}+\boldsymbol{Z}_{\boldsymbol{m}}\boldsymbol{\gamma}_{\boldsymbol{m}}+\boldsymbol{Z}_{\boldsymbol{p}}\boldsymbol{\gamma}_{\boldsymbol{p}}+\boldsymbol{\delta}){(\boldsymbol{\beta}^{\boldsymbol{T}}\boldsymbol{U}^{\boldsymbol{T}}+\boldsymbol{\gamma}_{\boldsymbol{m}}^{\boldsymbol{T}}\boldsymbol{W}_{\boldsymbol{m}}^{\boldsymbol{T}}+\boldsymbol{\gamma}_{\boldsymbol{p}}^{\boldsymbol{T}}\boldsymbol{W}_{\boldsymbol{p}}^{\boldsymbol{T}}+\boldsymbol{\varepsilon}^{\boldsymbol{T}})\boldsymbol{W}}_{\boldsymbol{m,j}} | \boldsymbol{X,U,}\boldsymbol{Z}_{\boldsymbol{m}}\boldsymbol{,}\boldsymbol{Z}_{\boldsymbol{p}}\boldsymbol{,}\boldsymbol{W}_{\boldsymbol{m}}\boldsymbol{,}\boldsymbol{W}_{\boldsymbol{p}} \right) \right)$$

$$=\frac{1}{\sqrt{N_{1}N_{2}}}E\left( E\left( \begin{aligned} \boldsymbol{X}_{\boldsymbol{j}}^{\boldsymbol{T}}(\boldsymbol{X\beta}\boldsymbol{\beta}^{\boldsymbol{T}}\boldsymbol{U}^{\boldsymbol{T}}+\boldsymbol{X\beta}\boldsymbol{\gamma}_{\boldsymbol{m}}^{\boldsymbol{T}}\boldsymbol{W}_{\boldsymbol{m}}^{\boldsymbol{T}}+\boldsymbol{X\beta}\boldsymbol{\gamma}_{\boldsymbol{p}}^{\boldsymbol{T}}\boldsymbol{W}_{\boldsymbol{p}}^{\boldsymbol{T}}+\boldsymbol{X\beta\varepsilon}^{\boldsymbol{T}}+\boldsymbol{Z}_{\boldsymbol{m}}\boldsymbol{\gamma}_{\boldsymbol{m}}\boldsymbol{\beta}^{\boldsymbol{T}}\boldsymbol{U}^{\boldsymbol{T}}+\boldsymbol{Z}_{\boldsymbol{m}}\boldsymbol{\gamma}_{\boldsymbol{m}}\boldsymbol{\gamma}_{\boldsymbol{m}}^{\boldsymbol{T}}\boldsymbol{W}_{\boldsymbol{m}}^{\boldsymbol{T}}+\boldsymbol{Z}_{\boldsymbol{m}}\boldsymbol{\gamma}_{\boldsymbol{m}}\boldsymbol{\gamma}_{\boldsymbol{p}}^{\boldsymbol{T}}\boldsymbol{W}_{\boldsymbol{p}}^{\boldsymbol{T}} \\ +\boldsymbol{Z}_{\boldsymbol{m}}\boldsymbol{\gamma}_{\boldsymbol{m}}\boldsymbol{\varepsilon}^{\boldsymbol{T}}+\boldsymbol{Z}_{\boldsymbol{p}}\boldsymbol{\gamma}_{\boldsymbol{p}}\boldsymbol{\beta}^{\boldsymbol{T}}\boldsymbol{U}^{\boldsymbol{T}} \\ +\boldsymbol{Z}_{\boldsymbol{p}}\boldsymbol{\gamma}_{\boldsymbol{p}}\boldsymbol{\gamma}_{\boldsymbol{m}}^{\boldsymbol{T}}\boldsymbol{W}_{\boldsymbol{m}}^{\boldsymbol{T}}+\boldsymbol{Z}_{\boldsymbol{p}}\boldsymbol{\gamma}_{\boldsymbol{p}}\boldsymbol{\gamma}_{\boldsymbol{p}}^{\boldsymbol{T}}\boldsymbol{W}_{\boldsymbol{p}}^{\boldsymbol{T}}+\boldsymbol{Z}_{\boldsymbol{p}}\boldsymbol{\gamma}_{\boldsymbol{p}}\boldsymbol{\varepsilon}^{\boldsymbol{T}}+\boldsymbol{\delta}\boldsymbol{\beta}^{\boldsymbol{T}}\boldsymbol{U}^{\boldsymbol{T}}+\boldsymbol{\delta}\boldsymbol{\gamma}_{\boldsymbol{m}}^{\boldsymbol{T}}\boldsymbol{W}_{\boldsymbol{m}}^{\boldsymbol{T}}+\boldsymbol{\delta}\boldsymbol{\gamma}_{\boldsymbol{p}}^{\boldsymbol{T}}\boldsymbol{W}_{\boldsymbol{p}}^{\boldsymbol{T}}+\boldsymbol{\delta}\boldsymbol{\varepsilon}^{\boldsymbol{T}}{)\boldsymbol{W}}_{\boldsymbol{m,j}} \end{aligned} | \boldsymbol{X,U,}\boldsymbol{Z}_{\boldsymbol{m}}\boldsymbol{,}\boldsymbol{Z}_{\boldsymbol{p}}\boldsymbol{,}\boldsymbol{W}_{\boldsymbol{m}}\boldsymbol{,}\boldsymbol{W}_{\boldsymbol{p}} \right) \right)$$

$$=\frac{1}{\sqrt{N_{1}N_{2}}}E\left( \begin{aligned} \boldsymbol{X}_{\boldsymbol{j}}^{\boldsymbol{T}}(\boldsymbol{X}E(\boldsymbol{\beta}\boldsymbol{\beta}^{\boldsymbol{T}}{)\boldsymbol{U}}^{\boldsymbol{T}}+\boldsymbol{X}E(\boldsymbol{\beta}\boldsymbol{\gamma}_{\boldsymbol{m}}^{\boldsymbol{T}}{)\boldsymbol{W}}_{\boldsymbol{m}}^{\boldsymbol{T}}+\boldsymbol{X}E(\boldsymbol{\beta}\boldsymbol{\gamma}_{\boldsymbol{p}}^{\boldsymbol{T}})\boldsymbol{W}_{\boldsymbol{p}}^{\boldsymbol{T}}+{\boldsymbol{X}E(\boldsymbol{\beta\varepsilon}}^{\boldsymbol{T}})+\boldsymbol{Z}_{\boldsymbol{m}}{E(\boldsymbol{\gamma}}_{\boldsymbol{m}}\boldsymbol{\beta}^{\boldsymbol{T}}{)\boldsymbol{U}}^{\boldsymbol{T}}+\boldsymbol{Z}_{\boldsymbol{m}}E(\boldsymbol{\gamma}_{\boldsymbol{m}}\boldsymbol{\gamma}_{\boldsymbol{m}}^{\boldsymbol{T}}{)\boldsymbol{W}}_{\boldsymbol{m}}^{\boldsymbol{T}}+\boldsymbol{Z}_{\boldsymbol{m}}E(\boldsymbol{\gamma}_{\boldsymbol{m}}\boldsymbol{\gamma}_{\boldsymbol{p}}^{\boldsymbol{T}}{)\boldsymbol{W}}_{\boldsymbol{p}}^{\boldsymbol{T}} \\ +\boldsymbol{Z}_{\boldsymbol{m}}E(\boldsymbol{\gamma}_{\boldsymbol{m}}\boldsymbol{\varepsilon}^{\boldsymbol{T}})+\boldsymbol{Z}_{\boldsymbol{p}}{E(\boldsymbol{\gamma}}_{\boldsymbol{p}}\boldsymbol{\beta}^{\boldsymbol{T}})\boldsymbol{U}^{\boldsymbol{T}} \\ +\boldsymbol{Z}_{\boldsymbol{p}}{E(\boldsymbol{\gamma}}_{\boldsymbol{p}}\boldsymbol{\gamma}_{\boldsymbol{m}}^{\boldsymbol{T}}{)\boldsymbol{W}}_{\boldsymbol{m}}^{\boldsymbol{T}}+\boldsymbol{Z}_{\boldsymbol{p}}E(\boldsymbol{\gamma}_{\boldsymbol{p}}\boldsymbol{\gamma}_{\boldsymbol{p}}^{\boldsymbol{T}}{)\boldsymbol{W}}_{\boldsymbol{p}}^{\boldsymbol{T}}+\boldsymbol{Z}_{\boldsymbol{p}}E(\boldsymbol{\gamma}_{\boldsymbol{p}}\boldsymbol{\varepsilon}^{\boldsymbol{T}})+E(\boldsymbol{\delta}\boldsymbol{\beta}^{\boldsymbol{T}})\boldsymbol{U}^{\boldsymbol{T}}+E(\boldsymbol{\delta}\boldsymbol{\gamma}_{\boldsymbol{m}}^{\boldsymbol{T}})\boldsymbol{W}_{\boldsymbol{m}}^{\boldsymbol{T}}+E(\boldsymbol{\delta}\boldsymbol{\gamma}_{\boldsymbol{p}}^{\boldsymbol{T}}{)\boldsymbol{W}}_{\boldsymbol{p}}^{\boldsymbol{T}}+E(\boldsymbol{\delta}\boldsymbol{\varepsilon}^{\boldsymbol{T}}{))\boldsymbol{W}}_{\boldsymbol{m,j}} \end{aligned} \right)$$

$$=\frac{1}{\sqrt{N_{1}N_{2}}}E\left( X_{j}^{T}((\boldsymbol{X}(\frac{h_{d}^{2}}{M}\boldsymbol{I}_{\boldsymbol{M}})\boldsymbol{U}^{\boldsymbol{T}}+\boldsymbol{X}(\frac{\rho_{g,dm}}{M}\boldsymbol{I}_{\boldsymbol{M}}{)\boldsymbol{W}}_{\boldsymbol{m}}^{\boldsymbol{T}}+\boldsymbol{X}(\frac{\rho_{g,dp}}{M}\boldsymbol{I}_{\boldsymbol{M}}{)\boldsymbol{W}}_{\boldsymbol{p}}^{\boldsymbol{T}}+\boldsymbol{Z}_{\boldsymbol{m}}(\frac{\rho_{g,dm}}{M}\boldsymbol{I}_{\boldsymbol{M}}{)\boldsymbol{U}}^{\boldsymbol{T}}+\boldsymbol{Z}_{\boldsymbol{m}}(\frac{h_{m}^{2}}{M}\boldsymbol{I}_{\boldsymbol{M}}{)\boldsymbol{W}}_{\boldsymbol{m}}^{\boldsymbol{T}}+\boldsymbol{Z}_{\boldsymbol{m}}(\frac{\rho_{g,mp}}{M}\boldsymbol{I}_{\boldsymbol{M}}{)\boldsymbol{W}}_{\boldsymbol{p}}^{\boldsymbol{T}}+\boldsymbol{Z}_{\boldsymbol{p}}(\frac{\rho_{g,dp}}{M}\boldsymbol{I}_{\boldsymbol{M}}{)\boldsymbol{U}}^{\boldsymbol{T}}+\boldsymbol{Z}_{\boldsymbol{p}}(\frac{\rho_{g,mp}}{M}\boldsymbol{I}_{\boldsymbol{M}}{)\boldsymbol{W}}_{\boldsymbol{m}}^{\boldsymbol{T}}+\boldsymbol{Z}_{\boldsymbol{p}}(\frac{h_{p}^{2}}{M}\boldsymbol{I}_{\boldsymbol{M}}{)\boldsymbol{W}}_{\boldsymbol{p}}^{\boldsymbol{T}}+E(\boldsymbol{\delta}\boldsymbol{\varepsilon}^{\boldsymbol{T}}){)\boldsymbol{W}}_{\boldsymbol{m,j}} \right)$$

$$=\frac{1}{\sqrt{N_{1}N_{2}}}\left( {\frac{h_{d}^{2}}{M}E(\boldsymbol{X}}_{\boldsymbol{j}}^{\boldsymbol{T}}\boldsymbol{X}\boldsymbol{U}^{\boldsymbol{T}}\boldsymbol{W}_{\boldsymbol{m,j}})+{\frac{\rho_{g,dm}}{M}E(\boldsymbol{X}}_{\boldsymbol{j}}^{\boldsymbol{T}}\boldsymbol{X}\boldsymbol{W}_{\boldsymbol{m}}^{\boldsymbol{T}}\boldsymbol{W}_{\boldsymbol{m,j}})+{\frac{\rho_{g,dp}}{M}E(\boldsymbol{X}}_{\boldsymbol{j}}^{\boldsymbol{T}}\boldsymbol{X}\boldsymbol{W}_{\boldsymbol{p}}^{\boldsymbol{T}}\boldsymbol{W}_{\boldsymbol{m,j}})+\frac{\rho_{g,dm}}{M}E(\boldsymbol{X}_{\boldsymbol{j}}^{\boldsymbol{T}}\boldsymbol{Z}_{\boldsymbol{m}}\boldsymbol{U}^{\boldsymbol{T}}\boldsymbol{W}_{\boldsymbol{m,j}})+\frac{h_{m}^{2}}{M}E(\boldsymbol{X}_{\boldsymbol{j}}^{\boldsymbol{T}}\boldsymbol{Z}_{\boldsymbol{m}}\boldsymbol{W}_{\boldsymbol{m}}^{\boldsymbol{T}}\boldsymbol{W}_{\boldsymbol{m,j}})+\frac{\rho_{g,mp}}{M}E(\boldsymbol{X}_{\boldsymbol{j}}^{\boldsymbol{T}}\boldsymbol{Z}_{\boldsymbol{m}}\boldsymbol{W}_{\boldsymbol{p}}^{\boldsymbol{T}}\boldsymbol{W}_{\boldsymbol{m,j}})+{\frac{\rho_{g,dp}}{M}E(\boldsymbol{X}}_{\boldsymbol{j}}^{\boldsymbol{T}}\boldsymbol{Z}_{\boldsymbol{p}}\boldsymbol{U}^{\boldsymbol{T}}\boldsymbol{W}_{\boldsymbol{m,j}})+{\frac{\rho_{g,mp}}{M}E(\boldsymbol{X}}_{\boldsymbol{j}}^{\boldsymbol{T}}\boldsymbol{Z}_{\boldsymbol{p}}\boldsymbol{W}_{\boldsymbol{m}}^{\boldsymbol{T}}\boldsymbol{W}_{\boldsymbol{m,j}})+\frac{h_{p}^{2}}{M}E(\boldsymbol{X}_{\boldsymbol{j}}^{\boldsymbol{T}}\boldsymbol{Z}_{\boldsymbol{p}}\boldsymbol{W}_{\boldsymbol{p}}^{\boldsymbol{T}}\boldsymbol{W}_{\boldsymbol{m,j}})+(1-h_{d}^{2}-h_{m}^{2}-h_{p}^{2}-\rho_{g,dm}-\rho_{g,dp})E(\boldsymbol{X}_{\boldsymbol{j}}^{\boldsymbol{T}}\boldsymbol{W}_{\boldsymbol{m,j}}) \right)$$

$$\approx\frac{1}{\sqrt{N_{1}N_{2}}}\left( \frac{h_{d}^{2}N_{1}N_{2}}{2M}\left( l_{j}+\frac{MN_{MO}}{N_{1}N_{2}} \right)+\frac{\rho_{g,dm}N_{1}N_{2}}{M}\left( l_{j}+\frac{MN_{MO}}{4N_{1}N_{2}} \right)+\frac{\rho_{g,dp}N_{1}N_{2}}{M}\left( \frac{MN_{MO}}{4N_{1}N_{2}} \right)+\frac{\rho_{g,dm}N_{1}N_{2}}{4M}\left( l_{j}+\frac{MN_{MO}}{N_{1}N_{2}} \right)+\frac{h_{m}^{2}N_{1}N_{2}}{2M}\left( l_{j}+\frac{MN_{MO}}{N_{1}N_{2}} \right)+\frac{\rho_{g,dp}N_{1}N_{2}}{4M}\left( l_{j}+\frac{MN_{MO}}{N_{1}N_{2}} \right)+\frac{\rho_{g,mp}N_{1}N_{2}}{2M}\left( l_{j} \right)+\frac{h_{p}^{2}N_{1}N_{2}}{M}\left( \frac{MN_{MO}}{{2N}_{1}N_{2}} \right)+\frac{N_{MO}}{2}(1-h_{d}^{2}-h_{m}^{2}-h_{p}^{2}-\rho_{g,dm}-\rho_{g,dp}) \right)$$

$$=\frac{\sqrt{N_{1}N_{2}}}{M}\left( \frac{h_{d}^{2}}{2}+\frac{{5\rho}_{g,dm}}{4}+\frac{h_{m}^{2}}{2}+\frac{\rho_{g,mp}}{2}+\frac{\rho_{g,dp}}{4} \right)l_{j}+\frac{N_{MO}}{\sqrt{N_{1}N_{2}}}\left( \frac{h_{d}^{2}}{2}+\frac{\rho_{g,dm}}{2}+\frac{\rho_{g,dp}}{2}+\frac{h_{m}^{2}}{2}+\frac{h_{p}^{2}}{2}+\frac{1}{2}-\frac{h_{d}^{2}}{2}-\frac{h_{m}^{2}}{2}-\frac{h_{p}^{2}}{2}-\frac{\rho_{g,dm}}{2}-\frac{\rho_{g,dp}}{2} \right)$$

$$=\frac{\sqrt{N_{1}N_{2}}}{M}\left( \frac{h_{d}^{2}}{2}+\frac{{5\rho}_{g,dm}}{4}+\frac{h_{m}^{2}}{2}+\frac{\rho_{g,mp}}{2}+\frac{\rho_{g,dp}}{4} \right)l_{j}+\frac{N_{MO}}{\sqrt{N_{1}N_{2}}}\frac{1}{2}$$

Again, it is interesting to note that not only are estimates of the genetic covariance biased, but the genetic covariance between maternal and paternal effects enters into the expression again.

The other thing to note is that the bivariate LD score regression intercept is predicted to be one half when individuals are perfectly overlapping across maternal and offspring GWAS.

By symmetry, the expectation of the cross product of Z scores calculated in N_1_ offspring individuals where offspring phenotype has been regressed on offspring genotype, and N_2_ fathers who have had their offspring’s trait regressed on paternal genotype is:

$$\frac{\sqrt{N_{1}N_{2}}}{M}\left( \frac{h_{d}^{2}}{2}+\frac{{5\rho}_{g,dp}}{4}+\frac{h_{p}^{2}}{2}+\frac{\rho_{g,mp}}{2}+\frac{\rho_{g,dm}}{4} \right)l_{j}+\frac{N_{MO}}{\sqrt{N_{1}N_{2}}}\frac{1}{2}$$

### S8. Approximation of the expectation of the product of four random variables (Genotyped mother-offspring pairs)

To calculate the expectation $E\left( {\boldsymbol{X}_{\boldsymbol{j}}}^{\boldsymbol{T}}\boldsymbol{XU}^{\boldsymbol{T}}\boldsymbol{W}_{\boldsymbol{m,j}} \right)$, we first calculate $E\left( {\boldsymbol{X}_{\boldsymbol{j}}}^{\boldsymbol{T}}{\boldsymbol{X}_{\boldsymbol{k}}\boldsymbol{U}_{\boldsymbol{k}}}^{\boldsymbol{T}}\boldsymbol{W}_{\boldsymbol{m,j}} \right)$ between SNPs *j* and *k* before summing across *k* =1 to *M* loci.

$$E\left( {\boldsymbol{X}_{\boldsymbol{j}}}^{\boldsymbol{T}}{\boldsymbol{X}_{\boldsymbol{k}}\boldsymbol{U}_{\boldsymbol{k}}}^{\boldsymbol{T}}\boldsymbol{W}_{\boldsymbol{m,j}} \right)=N_{1}N_{2}E\left( \hat{r}_{X_{j}X_{k}}\hat{r}_{W_{m,j}U_{k}} \right)$$

$$=N_{1}N_{2}\left( cov\left( \hat{r}_{X_{j}X_{k}}{,\hat{r}}_{W_{m,j}U_{k}} \right)+E\left( \hat{r}_{X_{j}X_{k}} \right)E\left( \hat{r}_{W_{m,j}U_{k}} \right) \right)$$

$$\approx N_{1}N_{2}\left( cov\left( \hat{r}_{X_{j}X_{k}}{,\hat{r}}_{W_{m,j}U_{k}} \right)+\frac{1}{2}{r_{jk}}^{2} \right)$$

Now,

$$cov\left( \hat{r}_{X_{j}X_{k}}{,\hat{r}}_{W_{m,j}U_{k}} \right)=cov\left( \frac{\sum_{i} X_{ij}X_{ik}}{N_{1}},\frac{\sum_{i} W_{m,ij}U_{ik}}{N_{2}} \right)$$

$$=\frac{N_{MO}}{N_{1}N_{2}}cov(X_{j}X_{k},W_{m,j}U_{k})$$

$$=\frac{N_{MO}}{N_{1}N_{2}}\left[ E\left( X_{j}X_{k}W_{m,j}U_{k} \right)-E\left( X_{j}X_{k} \right)E\left( W_{m,j}U_{k} \right) \right]$$

$$=\frac{N_{MO}}{N_{1}N_{2}}\left[ E\left( X_{j}X_{k}W_{m,j}U_{k} \right)-\frac{1}{2}{r_{jk}}^{2} \right]$$

$$=\frac{N_{MO}}{N_{1}N_{2}}\left[ \frac{1}{2}+cov\left( {X_{j}W}_{m,j},{X_{k}U}_{k} \right)-\frac{1}{2}{r_{jk}}^{2} \right]$$

since $E\left( X_{j}X_{k}W_{m,j}U_{k} \right)= cov\left( {X_{j}W}_{m,j},{X_{k}U}_{k} \right)+E\left( {X_{j}W}_{m,j} \right)E\left( X_{k}U_{k} \right)= cov\left( {X_{j}W}_{m,j},{X_{k}U}_{k} \right)+\frac{1}{2}$

$$\therefore E\left( {\boldsymbol{X}_{\boldsymbol{j}}}^{\boldsymbol{T}}{\boldsymbol{X}_{\boldsymbol{k}}\boldsymbol{U}_{\boldsymbol{k}}}^{\boldsymbol{T}}\boldsymbol{W}_{\boldsymbol{m,j}} \right)=N_{1}N_{2}\left( \frac{1}{2}{r_{jk}}^{2}+\frac{N_{MO}}{N_{1}N_{2}}\left[ \frac{1}{2}+cov\left( {X_{j}W}_{m,j},{X_{k}U}_{k} \right)-\frac{1}{2}{r_{jk}}^{2} \right] \right)$$

Taking the summation over M loci,

$$\sum_{k=1}^{M} E\left( {\boldsymbol{X}_{\boldsymbol{j}}}^{\boldsymbol{T}}{\boldsymbol{X}_{\boldsymbol{k}}\boldsymbol{U}_{\boldsymbol{k}}}^{\boldsymbol{T}}\boldsymbol{W}_{\boldsymbol{m}\boldsymbol{,}\boldsymbol{j}} \right)=N_{1}N_{2}\left( \sum_{k=1}^{M} \frac{1}{2}{r_{jk}}^{2}+\sum_{k=1}^{M} \frac{N_{MO}}{N_{1}N_{2}}\left[ \frac{1}{2}+cov\left( {X_{j}W}_{m,j},{X_{k}U}_{k} \right)-\frac{1}{2}{r_{jk}}^{2} \right] \right)$$

$$=N_{1}N_{2}\left( \frac{1}{2}l_{j}+\frac{1}{2}\frac{{MN}_{MO}}{N_{1}N_{2}}+\frac{N_{MO}\sum_{k=1}^{M} cov\left( {X_{j}W}_{m,j},{X_{k}U}_{k} \right)}{N_{1}N_{2}}-\frac{N_{MO}l_{j}}{{2N}_{1}N_{2}} \right)$$

$$\approx N_{1}N_{2}\left( \frac{1}{2}l_{j}+\frac{{MN}_{MO}}{{2N}_{1}N_{2}} \right)$$

since the number of SNPs in LD with the index variant is small compared to the number of SNPs across the genome that influence the trait.

Therefore:

$$E\left( {\boldsymbol{X}_{\boldsymbol{j}}}^{\boldsymbol{T}}{\boldsymbol{X}_{\boldsymbol{k}}\boldsymbol{U}_{\boldsymbol{k}}}^{\boldsymbol{T}}\boldsymbol{W}_{\boldsymbol{m,j}} \right)\approx N_{1}N_{2}\left( \frac{1}{2}l_{j}+\frac{{MN}_{MO}}{{2N}_{1}N_{2}} \right)$$

To calculate the expectation, ${E(\boldsymbol{X}}_{\boldsymbol{j}}^{\boldsymbol{T}}\boldsymbol{X}\boldsymbol{W}_{\boldsymbol{m}}^{\boldsymbol{T}}\boldsymbol{W}_{\boldsymbol{m,j}})$ we first calculate $E\left( {\boldsymbol{X}_{\boldsymbol{j}}}^{\boldsymbol{T}}{\boldsymbol{X}_{\boldsymbol{k}}\boldsymbol{W}_{\boldsymbol{m,k}}}^{\boldsymbol{T}}\boldsymbol{W}_{\boldsymbol{m,j}} \right)$ between SNPs *j* and *k* before summing across *k* =1 to *M* loci.

$$E\left( {\boldsymbol{X}_{\boldsymbol{j}}}^{\boldsymbol{T}}{\boldsymbol{X}_{\boldsymbol{k}}\boldsymbol{W}_{\boldsymbol{m,k}}}^{\boldsymbol{T}}\boldsymbol{W}_{\boldsymbol{m,j}} \right)=N_{1}N_{2}E\left( \hat{r}_{X_{j}X_{k}}\hat{r}_{W_{m,j}W_{m,k}} \right)$$

$$=N_{1}N_{2}\left( cov\left( \hat{r}_{X_{j}X_{k}}{,\hat{r}}_{W_{m,j}W_{m,k}} \right)+E\left( \hat{r}_{X_{j}X_{k}} \right)E\left( \hat{r}_{W_{m,j}W_{m,k}} \right) \right)$$

$$\approx N_{1}N_{2}\left( cov\left( \hat{r}_{X_{j}X_{k}}{,\hat{r}}_{W_{m,j}W_{m,k}} \right)+{r_{jk}}^{2} \right)$$

Now:

$$cov\left( \hat{r}_{X_{j}X_{k}}{,\hat{r}}_{W_{m,j}W_{m,k}} \right)=cov\left( \frac{\sum_{i} X_{ij}X_{ik}}{N_{1}},\frac{\sum_{i} W_{m,ij}W_{m,ik}}{N_{2}} \right)$$

$$=\frac{N_{MO}}{N_{1}N_{2}}cov(X_{j}X_{k},W_{m,j}W_{m,k})$$

$$=\frac{N_{MO}}{N_{1}N_{2}}\left[ E\left( X_{j}X_{k}W_{m,j}W_{m,k} \right)-E\left( X_{j}X_{k} \right)E\left( W_{m,j}W_{m,k} \right) \right]$$

$$=\frac{N_{MO}}{N_{1}N_{2}}\left[ E\left( X_{j}X_{k}W_{m,j}W_{m,k} \right)-{r_{jk}}^{2} \right]$$

$$=\frac{N_{MO}}{N_{1}N_{2}}\left[ \frac{1}{4}+cov\left( {X_{j}W}_{m,j},{X_{k}W}_{m,k} \right)-{r_{jk}}^{2} \right]$$

since $E\left( X_{j}X_{k}W_{m,j}W_{m,k} \right)= cov\left( {X_{j}W}_{m,j},{X_{k}W}_{m,k} \right)+E\left( {X_{j}W}_{m,j} \right)E\left( {X_{k}W}_{m,k} \right)= cov\left( {X_{j}W}_{m,j},{X_{k}W}_{m,k} \right)+\frac{1}{4}$

$$\therefore E\left( {\boldsymbol{X}_{\boldsymbol{j}}}^{\boldsymbol{T}}{\boldsymbol{X}_{\boldsymbol{k}}\boldsymbol{W}_{\boldsymbol{m,k}}}^{\boldsymbol{T}}\boldsymbol{W}_{\boldsymbol{m,j}} \right)=N_{1}N_{2}\left( {r_{jk}}^{2}+\frac{N_{MO}}{N_{1}N_{2}}\left[ \frac{1}{4}+cov\left( {X_{j}W}_{m,j},{X_{k}W}_{m,k} \right)-{r_{jk}}^{2} \right] \right)$$

Taking the summation over M loci,

$$\sum_{k=1}^{M} E\left( {\boldsymbol{X}_{\boldsymbol{j}}}^{\boldsymbol{T}}{\boldsymbol{X}_{\boldsymbol{k}}\boldsymbol{W}_{\boldsymbol{m}\boldsymbol{,}\boldsymbol{k}}}^{\boldsymbol{T}}\boldsymbol{W}_{\boldsymbol{m}\boldsymbol{,}\boldsymbol{j}} \right)=N_{1}N_{2}\left( \sum_{k=1}^{M} {r_{jk}}^{2}+\sum_{k=1}^{M} \frac{N_{MO}}{N_{1}N_{2}}\left[ \frac{1}{4}+cov\left( {X_{j}W}_{m,j},{X_{k}W}_{m,k} \right)-{r_{jk}}^{2} \right] \right)$$

$$=N_{1}N_{2}\left( l_{j}+\frac{1}{4}\frac{{MN}_{MO}}{N_{1}N_{2}}+\frac{N_{MO}\sum_{k=1}^{M} cov\left( {X_{j}W}_{m,j},{X_{k}W}_{m,k} \right)}{N_{1}N_{2}}-\frac{N_{MO}l_{j}}{N_{1}N_{2}} \right)$$

$$\approx N_{1}N_{2}\left( l_{j}+\frac{{MN}_{MO}}{{4N}_{1}N_{2}} \right)$$

since the number of SNPs in LD with the index variant is small compared to the number of SNPs across the genome that influence the trait.

Therefore:

$$E\left( {\boldsymbol{X}_{\boldsymbol{j}}}^{\boldsymbol{T}}{\boldsymbol{X}_{\boldsymbol{k}}\boldsymbol{W}_{\boldsymbol{m,k}}}^{\boldsymbol{T}}\boldsymbol{W}_{\boldsymbol{m,j}} \right)\approx N_{1}N_{2}\left( l_{j}+\frac{{MN}_{MO}}{{4N}_{1}N_{2}} \right)$$

To calculate the expectation, ${E(\boldsymbol{X}}_{\boldsymbol{j}}^{\boldsymbol{T}}\boldsymbol{X}\boldsymbol{W}_{\boldsymbol{p}}^{\boldsymbol{T}}\boldsymbol{W}_{\boldsymbol{m,j}})$ we first calculate $E\left( {\boldsymbol{X}_{\boldsymbol{j}}}^{\boldsymbol{T}}\boldsymbol{X}_{\boldsymbol{k}}\boldsymbol{W}_{\boldsymbol{p,k}}^{\boldsymbol{T}}\boldsymbol{W}_{\boldsymbol{m,j}} \right)$ between SNPs *j* and *k* before summing across *k* =1 to *M* loci.

$$E\left( {\boldsymbol{X}_{\boldsymbol{j}}}^{\boldsymbol{T}}{\boldsymbol{X}_{\boldsymbol{k}}\boldsymbol{W}_{\boldsymbol{p,k}}}^{\boldsymbol{T}}\boldsymbol{W}_{\boldsymbol{m,j}} \right)=N_{1}N_{2}E\left( \hat{r}_{X_{j}X_{k}}\hat{r}_{W_{m,j}W_{p,k}} \right)$$

$$=N_{1}N_{2}\left( cov\left( \hat{r}_{X_{j}X_{k}}{,\hat{r}}_{W_{m,j}W_{p,k}} \right)+E\left( \hat{r}_{X_{j}X_{k}} \right)E\left( \hat{r}_{W_{m,j}W_{p,k}} \right) \right)$$

$$\approx N_{1}N_{2}\left( cov\left( \hat{r}_{X_{j}X_{k}}{,\hat{r}}_{W_{m,j}W_{p,k}} \right) \right)$$

Now:

$$cov\left( \hat{r}_{X_{j}X_{k}}{,\hat{r}}_{W_{m,j}W_{p,k}} \right)=cov\left( \frac{\sum_{i} X_{ij}X_{ik}}{N_{1}},\frac{\sum_{i} W_{m,ij}W_{p,ik}}{N_{2}} \right)$$

$$=\frac{N_{MO}}{N_{1}N_{2}}cov(X_{j}X_{k},W_{m,j}W_{p,k})$$

$$=\frac{N_{MO}}{N_{1}N_{2}}\left[ E\left( X_{j}X_{k}W_{m,j}W_{p,k} \right)-E\left( X_{j}X_{k} \right)E\left( W_{m,j}W_{p,k} \right) \right]$$

$$=\frac{N_{MO}}{N_{1}N_{2}}\left[ E\left( X_{j}X_{k}W_{m,j}W_{p,k} \right) \right]$$

$$=\frac{N_{MO}}{N_{1}N_{2}}\left[ \frac{1}{4}+cov\left( {X_{j}W}_{m,j},{X_{k}W}_{p,k} \right) \right]$$

since $E\left( X_{j}X_{k}W_{m,j}W_{p,k} \right)= cov\left( {X_{j}W}_{m,j},{X_{k}W}_{p,k} \right)+E\left( {X_{j}W}_{m,j} \right)E\left( {X_{k}W}_{p,k} \right)= cov\left( {X_{j}W}_{m,j},{X_{k}W}_{p,k} \right)+\frac{1}{4}$

$$\therefore E\left( {\boldsymbol{X}_{\boldsymbol{j}}}^{\boldsymbol{T}}{\boldsymbol{X}_{\boldsymbol{k}}\boldsymbol{W}_{\boldsymbol{p,k}}}^{\boldsymbol{T}}\boldsymbol{W}_{\boldsymbol{m,j}} \right)=N_{1}N_{2}\left( \frac{N_{MO}}{N_{1}N_{2}}\left[ \frac{1}{4}+cov\left( {X_{j}W}_{m,j},{X_{k}W}_{p,k} \right) \right] \right)$$

Taking the summation over M loci,

$$\sum_{k=1}^{M} E\left( {\boldsymbol{X}_{\boldsymbol{j}}}^{\boldsymbol{T}}{\boldsymbol{X}_{\boldsymbol{k}}\boldsymbol{W}_{\boldsymbol{p}\boldsymbol{,}\boldsymbol{k}}}^{\boldsymbol{T}}\boldsymbol{W}_{\boldsymbol{m}\boldsymbol{,}\boldsymbol{j}} \right)=N_{1}N_{2}\left( \sum_{k=1}^{M} \frac{N_{MO}}{N_{1}N_{2}}\left[ \frac{1}{4}+cov\left( {X_{j}W}_{m,j},{X_{k}W}_{p,k} \right) \right] \right)$$

$$=N_{1}N_{2}\left( \frac{1}{4}\frac{{MN}_{MO}}{N_{1}N_{2}}+\frac{N_{MO}\sum_{k=1}^{M} cov\left( {X_{j}W}_{m,j},{X_{k}W}_{p,k} \right)}{N_{1}N_{2}} \right)$$

$$\approx N_{1}N_{2}\left( \frac{{MN}_{MO}}{{4N}_{1}N_{2}} \right)$$

since the number of SNPs in LD with the index variant is small compared to the number of SNPs across the genome that influence the trait.

Therefore:

$$E\left( {\boldsymbol{X}_{\boldsymbol{j}}}^{\boldsymbol{T}}{\boldsymbol{X}_{\boldsymbol{k}}\boldsymbol{W}_{\boldsymbol{p,k}}}^{\boldsymbol{T}}\boldsymbol{W}_{\boldsymbol{m,j}} \right)\approx N_{1}N_{2}\left( \frac{{MN}_{MO}}{{4N}_{1}N_{2}} \right)$$

To calculate the expectation, ${E(\boldsymbol{X}}_{\boldsymbol{j}}^{\boldsymbol{T}}\boldsymbol{Z}_{\boldsymbol{m}}\boldsymbol{U}^{\boldsymbol{T}}\boldsymbol{W}_{\boldsymbol{m,j}})$ we first calculate $E\left( {\boldsymbol{X}_{\boldsymbol{j}}}^{\boldsymbol{T}}\boldsymbol{Z}_{\boldsymbol{m,k}}{\boldsymbol{U}_{\boldsymbol{k}}}^{\boldsymbol{T}}\boldsymbol{W}_{\boldsymbol{m,j}} \right)$ between SNPs *j* and *k* before summing across *k* =1 to *M* loci.

$$E\left( {\boldsymbol{X}_{\boldsymbol{j}}}^{\boldsymbol{T}}\boldsymbol{Z}_{\boldsymbol{m,k}}{\boldsymbol{U}_{\boldsymbol{k}}}^{\boldsymbol{T}}\boldsymbol{W}_{\boldsymbol{m,j}} \right)=N_{1}N_{2}E\left( \hat{r}_{X_{j}Z_{m,k}}\hat{r}_{W_{m,j}U_{k}} \right)$$

$$=N_{1}N_{2}\left( cov\left( \hat{r}_{X_{j}Z_{m,k}}{,\hat{r}}_{W_{m,j}U_{k}} \right)+E\left( \hat{r}_{X_{j}Z_{k}} \right)E\left( \hat{r}_{W_{m,j}U_{k}} \right) \right)$$

$$\approx N_{1}N_{2}\left( cov\left( \hat{r}_{X_{j}Z_{m,k}}{,\hat{r}}_{W_{m,j}U_{k}} \right)+\frac{1}{4}{r_{jk}}^{2} \right)$$

Now:

$$cov\left( \hat{r}_{X_{j}Z_{m,k}}{,\hat{r}}_{W_{m,j}U_{k}} \right)=cov\left( \frac{\sum_{i} X_{ij}Z_{m,ik}}{N_{1}},\frac{\sum_{i} W_{m,ij}U_{ik}}{N_{2}} \right)$$

$$=\frac{N_{MO}}{N_{1}N_{2}}cov(X_{j}Z_{m,k},W_{m,j}U_{k})$$

$$=\frac{N_{MO}}{N_{1}N_{2}}\left[ E\left( X_{j}Z_{m,k}W_{m,j}U_{k} \right)-E\left( X_{j}Z_{m,k} \right)E\left( W_{m,j}U_{k} \right) \right]$$

$$=\frac{N_{MO}}{N_{1}N_{2}}\left[ E\left( X_{j}Z_{m,k}W_{m,j}U_{k} \right)-{\frac{1}{4}r_{jk}}^{2} \right]$$

$$=\frac{N_{MO}}{N_{1}N_{2}}\left[ \frac{1}{4}+cov\left( X_{j}Z_{m,k},W_{m,j}U_{k} \right)-{\frac{1}{4}r_{jk}}^{2} \right]$$

since $E\left( X_{j}Z_{m,k}W_{m,j}U_{k} \right)= cov\left( X_{j}Z_{m,k},W_{m,j}U_{k} \right)+E\left( X_{j}Z_{m,k} \right)E\left( W_{m,j}U_{k} \right)= cov\left( X_{j}Z_{m,k},W_{m,j}U_{k} \right)+\frac{1}{4}$

$$\therefore E\left( {\boldsymbol{X}_{\boldsymbol{j}}}^{\boldsymbol{T}}{\boldsymbol{Z}_{\boldsymbol{m,k}}\boldsymbol{U}_{\boldsymbol{k}}}^{\boldsymbol{T}}\boldsymbol{W}_{\boldsymbol{m,j}} \right)=N_{1}N_{2}\left( \frac{1}{4}{r_{jk}}^{2}+\frac{N_{MO}}{N_{1}N_{2}}\left[ \frac{1}{4}+cov\left( X_{j}Z_{m,k},W_{m,j}U_{k} \right)-{\frac{1}{4}r_{jk}}^{2} \right] \right)$$

Taking the summation over M loci,

$$\sum_{k=1}^{M} E\left( {\boldsymbol{X}_{\boldsymbol{j}}}^{\boldsymbol{T}}{\boldsymbol{Z}_{\boldsymbol{m}\boldsymbol{,}\boldsymbol{k}}\boldsymbol{U}_{\boldsymbol{k}}}^{\boldsymbol{T}}\boldsymbol{W}_{\boldsymbol{m}\boldsymbol{,}\boldsymbol{j}} \right)=N_{1}N_{2}\left( \frac{1}{4}\sum_{k=1}^{M} {r_{jk}}^{2}+\sum_{k=1}^{M} \frac{N_{MO}}{N_{1}N_{2}}\left[ \frac{1}{4}+cov\left( X_{j}Z_{m,k},W_{m,j}U_{k} \right)-{\frac{1}{4}r_{jk}}^{2} \right] \right)$$

$$=N_{1}N_{2}\left( \frac{1}{4}l_{j}+\frac{1}{4}\frac{{MN}_{MO}}{N_{1}N_{2}}+\frac{N_{MO}\sum_{k=1}^{M} cov\left( X_{j}Z_{m,k},W_{m,j}U_{k} \right)}{N_{1}N_{2}}-\frac{N_{MO}l_{j}}{4N_{1}N_{2}} \right)$$

$$\approx N_{1}N_{2}\left( \frac{1}{4}l_{j}+\frac{{MN}_{MO}}{{4N}_{1}N_{2}} \right)$$

since the number of SNPs in LD with the index variant is small compared to the number of SNPs across the genome that influence the trait.

Therefore:

$${E(\boldsymbol{X}}_{\boldsymbol{j}}^{\boldsymbol{T}}\boldsymbol{Z}_{\boldsymbol{m}}\boldsymbol{U}^{\boldsymbol{T}}\boldsymbol{W}_{\boldsymbol{m}\boldsymbol{,}\boldsymbol{j}})\approx N_{1}N_{2}\left( \frac{1}{4}l_{j}+\frac{{MN}_{MO}}{{4N}_{1}N_{2}} \right)$$

To calculate the expectation, ${E(\boldsymbol{X}}_{\boldsymbol{j}}^{\boldsymbol{T}}\boldsymbol{Z}_{\boldsymbol{m}}\boldsymbol{W}_{\boldsymbol{m}}^{\boldsymbol{T}}\boldsymbol{W}_{\boldsymbol{m,j}})$ we first calculate $E\left( {\boldsymbol{X}_{\boldsymbol{j}}}^{\boldsymbol{T}}\boldsymbol{Z}_{\boldsymbol{m,k}}\boldsymbol{W}_{\boldsymbol{m,k}}^{\boldsymbol{T}}\boldsymbol{W}_{\boldsymbol{m,j}} \right)$ between SNPs *j* and *k* before summing across *k* =1 to *M* loci.

$$E\left( {\boldsymbol{X}_{\boldsymbol{j}}}^{\boldsymbol{T}}\boldsymbol{Z}_{\boldsymbol{m,k}}\boldsymbol{W}_{\boldsymbol{m,k}}^{\boldsymbol{T}}\boldsymbol{W}_{\boldsymbol{m,j}} \right)=N_{1}N_{2}E\left( \hat{r}_{X_{j}Z_{m,k}}\hat{r}_{W_{m,j}W_{m,k}} \right)$$

$$=N_{1}N_{2}\left( cov\left( \hat{r}_{X_{j}Z_{m,k}},\hat{r}_{W_{m,j}W_{m,k}} \right)+E\left( \hat{r}_{X_{j}Z_{m,k}} \right)E\left( \hat{r}_{W_{m,j}W_{m,k}} \right) \right)$$

$$\approx N_{1}N_{2}\left( cov\left( \hat{r}_{X_{j}Z_{m,k}},\hat{r}_{W_{m,j}W_{m,k}} \right)+\frac{1}{2}{r_{jk}}^{2} \right)$$

Now:

$$cov\left( \hat{r}_{X_{j}Z_{m,k}},\hat{r}_{W_{m,j}W_{m,k}} \right)=cov\left( \frac{\sum_{i} X_{ij}Z_{m,ik}}{N_{1}},\frac{\sum_{i} W_{m,ij}W_{m,ik}}{N_{2}} \right)$$

$$=\frac{N_{MO}}{N_{1}N_{2}}cov(X_{j}Z_{m,k},W_{m,j}W_{m,k})$$

$$=\frac{N_{MO}}{N_{1}N_{2}}\left[ E\left( X_{j}Z_{m,k}W_{m,j}W_{m,k} \right)-E\left( X_{j}Z_{m,k} \right)E\left( W_{m,j}W_{m,k} \right) \right]$$

$$=\frac{N_{MO}}{N_{1}N_{2}}\left[ E\left( X_{j}Z_{m,k}W_{m,j}W_{m,k} \right)-{{\frac{1}{2}r}_{jk}}^{2} \right]$$

$$=\frac{N_{MO}}{N_{1}N_{2}}\left[ \frac{1}{2}+cov\left( {X_{j}W}_{m,j},{Z_{m,k}W}_{m,k} \right)-\frac{1}{2}{r_{jk}}^{2} \right]$$

since $E\left( X_{j}Z_{m,k}W_{m,j}W_{m,k} \right)= cov\left( {X_{j}W}_{m,j},{Z_{m,k}W}_{m,k} \right)+E\left( {X_{j}W}_{m,j} \right)E\left( {Z_{m,k}W}_{m,k} \right)= cov\left( {X_{j}W}_{m,j},{Z_{m,k}W}_{m,k} \right)+\frac{1}{2}$

$$\therefore E\left( {\boldsymbol{X}_{\boldsymbol{j}}}^{\boldsymbol{T}}\boldsymbol{Z}_{\boldsymbol{m,k}}\boldsymbol{W}_{\boldsymbol{m,k}}^{\boldsymbol{T}}\boldsymbol{W}_{\boldsymbol{m,j}} \right)=N_{1}N_{2}\left( \frac{1}{2}{r_{jk}}^{2}+\frac{N_{MO}}{N_{1}N_{2}}\left[ \frac{1}{2}+cov\left( {X_{j}W}_{m,j},{Z_{m,k}W}_{m,k} \right)-\frac{1}{2}{r_{jk}}^{2} \right] \right)$$

Taking the summation over M loci,

$$\sum_{k=1}^{M} E\left( {\boldsymbol{X}_{\boldsymbol{j}}}^{\boldsymbol{T}}\boldsymbol{Z}_{\boldsymbol{m}\boldsymbol{,}\boldsymbol{k}}\boldsymbol{W}_{\boldsymbol{m}\boldsymbol{,}\boldsymbol{k}}^{\boldsymbol{T}}\boldsymbol{W}_{\boldsymbol{m}\boldsymbol{,}\boldsymbol{j}} \right)=N_{1}N_{2}\left( \frac{1}{2}\sum_{k=1}^{M} {r_{jk}}^{2}+\sum_{k=1}^{M} \frac{N_{MO}}{N_{1}N_{2}}\left[ \frac{1}{2}+cov\left( {X_{j}W}_{m,j},{Z_{m,k}W}_{m,k} \right)-{\frac{1}{2}r_{jk}}^{2} \right] \right)$$

$$=N_{1}N_{2}\left( \frac{1}{2}l_{j}+\frac{{MN}_{MO}}{{2N}_{1}N_{2}}+\frac{N_{MO}\sum_{k=1}^{M} cov\left( {X_{j}W}_{m,j},{Z_{m,k}W}_{m,k} \right)}{N_{1}N_{2}}-\frac{N_{MO}l_{j}}{2N_{1}N_{2}} \right)$$

$$\approx N_{1}N_{2}\left( \frac{1}{2}l_{j}+\frac{{MN}_{MO}}{{2N}_{1}N_{2}} \right)$$

since the number of SNPs in LD with the index variant is small compared to the number of SNPs across the genome that influence the trait.

Therefore:

$$E\left( {\boldsymbol{X}_{\boldsymbol{j}}}^{\boldsymbol{T}}\boldsymbol{Z}_{\boldsymbol{m}}\boldsymbol{W}_{\boldsymbol{m}}^{\boldsymbol{T}}\boldsymbol{W}_{\boldsymbol{m,j}} \right)\approx N_{1}N_{2}\left( \frac{1}{2}l_{j}+\frac{{MN}_{MO}}{{2N}_{1}N_{2}} \right)$$

To calculate the expectation, ${E(\boldsymbol{X}}_{\boldsymbol{j}}^{\boldsymbol{T}}\boldsymbol{Z}_{\boldsymbol{m}}\boldsymbol{W}_{\boldsymbol{p}}^{\boldsymbol{T}}\boldsymbol{W}_{\boldsymbol{m,j}})$ we first calculate $E\left( {\boldsymbol{X}_{\boldsymbol{j}}}^{\boldsymbol{T}}\boldsymbol{Z}_{\boldsymbol{m,k}}\boldsymbol{W}_{\boldsymbol{p,k}}^{\boldsymbol{T}}\boldsymbol{W}_{\boldsymbol{m,j}} \right)$ between SNPs *j* and *k* before summing across *k* =1 to *M* loci.

$$E\left( {\boldsymbol{X}_{\boldsymbol{j}}}^{\boldsymbol{T}}\boldsymbol{Z}_{\boldsymbol{m,k}}\boldsymbol{W}_{\boldsymbol{p,k}}^{\boldsymbol{T}}\boldsymbol{W}_{\boldsymbol{m,j}} \right)=N_{1}N_{2}E\left( \hat{r}_{X_{j}Z_{m,k}}\hat{r}_{W_{m,j}W_{p,k}} \right)$$

$$=N_{1}N_{2}\left( cov\left( \hat{r}_{X_{j}Z_{m,k}},\hat{r}_{W_{m,j}W_{p,k}} \right)+E\left( \hat{r}_{X_{j}Z_{m,k}} \right)E\left( \hat{r}_{W_{m,j}W_{p,k}} \right) \right)$$

$$\approx N_{1}N_{2}\left( cov\left( \hat{r}_{X_{j}Z_{m,k}},\hat{r}_{W_{m,j}W_{p,k}} \right) \right)$$

Now:

$$cov\left( \hat{r}_{X_{j}Z_{m,k}},\hat{r}_{W_{m,j}W_{p,k}} \right)=cov\left( \frac{\sum_{i} X_{ij}Z_{m,ik}}{N_{1}},\frac{\sum_{i} W_{m,ij}W_{p,ik}}{N_{2}} \right)$$

$$=\frac{N_{MO}}{N_{1}N_{2}}cov(X_{j}Z_{m,k},W_{m,j}W_{p,k})$$

$$=\frac{N_{MO}}{N_{1}N_{2}}\left[ E\left( X_{j}Z_{m,k}W_{m,j}W_{p,k} \right)-E\left( X_{j}Z_{m,k} \right)E\left( W_{m,j}W_{p,k} \right) \right]$$

$$=\frac{N_{MO}}{N_{1}N_{2}}\left[ E\left( X_{j}Z_{m,k}W_{m,j}W_{p,k} \right) \right]$$

$$=\frac{N_{MO}}{N_{1}N_{2}}\left[ cov\left( {X_{j}W}_{m,j},{Z_{m,k}W}_{p,k} \right) \right]$$

since $E\left( X_{j}Z_{m,k}W_{m,j}W_{p,k} \right)= cov\left( {X_{j}W}_{m,j},{Z_{m,k}W}_{p,k} \right)+E\left( {X_{j}W}_{m,j} \right)E\left( {Z_{m,k}W}_{p,k} \right)= cov\left( {X_{j}W}_{m,j},{Z_{m,k}W}_{p,k} \right)$

$$\therefore E\left( {\boldsymbol{X}_{\boldsymbol{j}}}^{\boldsymbol{T}}\boldsymbol{Z}_{\boldsymbol{m,k}}\boldsymbol{W}_{\boldsymbol{p,k}}^{\boldsymbol{T}}\boldsymbol{W}_{\boldsymbol{m,j}} \right)=N_{1}N_{2}\left( \frac{N_{MO}}{N_{1}N_{2}}\left[ cov\left( {X_{j}W}_{m,j},{Z_{m,k}W}_{p,k} \right) \right] \right)$$

Taking the summation over M loci,

$$\sum_{k=1}^{M} E\left( {\boldsymbol{X}_{\boldsymbol{j}}}^{\boldsymbol{T}}\boldsymbol{Z}_{\boldsymbol{m}\boldsymbol{,}\boldsymbol{k}}\boldsymbol{W}_{\boldsymbol{p}\boldsymbol{,}\boldsymbol{k}}^{\boldsymbol{T}}\boldsymbol{W}_{\boldsymbol{m}\boldsymbol{,}\boldsymbol{j}} \right)=N_{1}N_{2}\left( \sum_{k=1}^{M} \frac{N_{MO}}{N_{1}N_{2}}\left[ cov\left( {X_{j}W}_{m,j},{Z_{m,k}W}_{p,k} \right) \right] \right)$$

$$=N_{1}N_{2}\left( \frac{N_{MO}\sum_{k=1}^{M} cov\left( {X_{j}W}_{m,j},{Z_{m,k}W}_{p,k} \right)}{N_{1}N_{2}} \right)$$

$$\approx0$$

since the number of SNPs in LD with the index variant is small compared to the number of SNPs across the genome that influence the trait.

Therefore:

$$E\left( {\boldsymbol{X}_{\boldsymbol{j}}}^{\boldsymbol{T}}\boldsymbol{Z}_{\boldsymbol{m}}\boldsymbol{W}_{\boldsymbol{p}}^{\boldsymbol{T}}\boldsymbol{W}_{\boldsymbol{m,j}} \right)\approx0$$

To calculate the expectation, ${E(\boldsymbol{X}}_{\boldsymbol{j}}^{\boldsymbol{T}}\boldsymbol{Z}_{\boldsymbol{p}}\boldsymbol{U}^{\boldsymbol{T}}\boldsymbol{W}_{\boldsymbol{m,j}})$ we first calculate $E\left( {\boldsymbol{X}_{\boldsymbol{j}}}^{\boldsymbol{T}}\boldsymbol{Z}_{\boldsymbol{p,k}}\boldsymbol{U}_{\boldsymbol{k}}^{\boldsymbol{T}}\boldsymbol{W}_{\boldsymbol{m,j}} \right)$ between SNPs *j* and *k* before summing across *k* =1 to *M* loci.

$$E\left( {\boldsymbol{X}_{\boldsymbol{j}}}^{\boldsymbol{T}}{\boldsymbol{Z}_{\boldsymbol{p,k}}\boldsymbol{U}_{\boldsymbol{k}}}^{\boldsymbol{T}}\boldsymbol{W}_{\boldsymbol{m,j}} \right)=N_{1}N_{2}E\left( \hat{r}_{X_{j}Z_{p,k}}\hat{r}_{W_{m,j}U_{k}} \right)$$

$$=N_{1}N_{2}\left( cov\left( \hat{r}_{X_{j}Z_{p,k}},\hat{r}_{W_{m,j}U_{k}} \right)+E\left( \hat{r}_{X_{j}Z_{p,k}} \right)E\left( \hat{r}_{W_{m,j}U_{k}} \right) \right)$$

$$\approx N_{1}N_{2}\left( cov\left( \hat{r}_{X_{j}Z_{p,k}},\hat{r}_{W_{m,j}U_{k}} \right)+\frac{1}{4}{r_{jk}}^{2} \right)$$

Now:

$$cov\left( \hat{r}_{X_{j}Z_{p,k}},\hat{r}_{W_{m,j}U_{k}} \right)=cov\left( \frac{\sum_{i} X_{ij}Z_{p,ik}}{N_{1}},\frac{\sum_{i} W_{m,ij}U_{ik}}{N_{2}} \right)$$

$$=\frac{N_{MO}}{N_{1}N_{2}}cov(X_{j}Z_{p,k},W_{m,j}U_{k})$$

$$=\frac{N_{MO}}{N_{1}N_{2}}\left[ E\left( X_{j}Z_{pk}W_{m,j}U_{k} \right)-E\left( X_{j}Z_{p,k} \right)E\left( W_{m,j}U_{k} \right) \right]$$

$$=\frac{N_{MO}}{N_{1}N_{2}}\left[ E\left( X_{j}Z_{pk}W_{m,j}U_{k} \right)-\frac{1}{4}{r_{jk}}^{2} \right]$$

$$=\frac{N_{MO}}{N_{1}N_{2}}\left[ \frac{1}{4}+cov\left( {X_{j}W}_{m,j},{Z_{p,k}U}_{k} \right)-\frac{1}{4}{r_{jk}}^{2} \right]$$

since $E\left( X_{j}Z_{pk}W_{m,j}U_{k} \right)= cov\left( {X_{j}W}_{m,j},{Z_{p,k}U}_{k} \right)+E\left( {X_{j}W}_{m,j} \right)E\left( {Z_{p,k}U}_{k} \right)= cov\left( {X_{j}W}_{m,j},{Z_{p,k}U}_{k} \right)+\frac{1}{4}$

$$\therefore E\left( {\boldsymbol{X}_{\boldsymbol{j}}}^{\boldsymbol{T}}\boldsymbol{Z}_{\boldsymbol{p,k}}\boldsymbol{U}_{\boldsymbol{k}}^{\boldsymbol{T}}\boldsymbol{W}_{\boldsymbol{m,j}} \right)=N_{1}N_{2}\left( \frac{1}{4}{r_{jk}}^{2}+\frac{N_{MO}}{N_{1}N_{2}}\left[ \frac{1}{4}+cov\left( {X_{j}W}_{m,j},{Z_{p,k}U}_{k} \right)-\frac{1}{4}{r_{jk}}^{2} \right] \right)$$

Taking the summation over M loci,

$$\sum_{k=1}^{M} E\left( {\boldsymbol{X}_{\boldsymbol{j}}}^{\boldsymbol{T}}\boldsymbol{Z}_{\boldsymbol{p}\boldsymbol{,}\boldsymbol{k}}\boldsymbol{U}_{\boldsymbol{k}}^{\boldsymbol{T}}\boldsymbol{W}_{\boldsymbol{m}\boldsymbol{,}\boldsymbol{j}} \right)=N_{1}N_{2}\left( \frac{1}{4}\sum_{k=1}^{M} {r_{jk}}^{2}+\sum_{k=1}^{M} \frac{N_{MO}}{N_{1}N_{2}}\left[ \frac{1}{4}+cov\left( {X_{j}W}_{m,j},{Z_{p,k}U}_{k} \right)-\frac{1}{4}{r_{jk}}^{2} \right] \right)$$

$$=N_{1}N_{2}\left( \frac{1}{4}l_{j}+\frac{{MN}_{MO}}{4N_{1}N_{2}}+\frac{N_{MO}\sum_{k=1}^{M} cov\left( {X_{j}W}_{m,j},{Z_{p,k}U}_{k} \right)}{N_{1}N_{2}}-\frac{l_{j}}{{4N}_{1}N_{2}} \right)$$

$$\approx N_{1}N_{2}\left( \frac{1}{4}l_{j}+\frac{{MN}_{MO}}{{4N}_{1}N_{2}} \right)$$

since the number of SNPs in LD with the index variant is small compared to the number of SNPs across the genome that influence the trait.

Therefore:

$$E\left( {\boldsymbol{X}_{\boldsymbol{j}}}^{\boldsymbol{T}}{\boldsymbol{Z}_{\boldsymbol{p}}\boldsymbol{U}}^{\boldsymbol{T}}\boldsymbol{W}_{\boldsymbol{m,j}} \right)\approx N_{1}N_{2}\left( \frac{1}{4}l_{j}+\frac{{MN}_{MO}}{{4N}_{1}N_{2}} \right)$$

To calculate the expectation, ${E(\boldsymbol{X}}_{\boldsymbol{j}}^{\boldsymbol{T}}\boldsymbol{Z}_{\boldsymbol{p}}\boldsymbol{W}_{\boldsymbol{m}}^{\boldsymbol{T}}\boldsymbol{W}_{\boldsymbol{m,j}})$ we first calculate ${E(\boldsymbol{X}}_{\boldsymbol{j}}^{\boldsymbol{T}}\boldsymbol{Z}_{\boldsymbol{p,k}}\boldsymbol{W}_{\boldsymbol{m,k}}^{\boldsymbol{T}}\boldsymbol{W}_{\boldsymbol{m,j}})$ between SNPs *j* and *k* before summing across *k* =1 to *M* loci.

$${E(\boldsymbol{X}}_{\boldsymbol{j}}^{\boldsymbol{T}}\boldsymbol{Z}_{\boldsymbol{p}\boldsymbol{,}\boldsymbol{k}}\boldsymbol{W}_{\boldsymbol{m}\boldsymbol{,}\boldsymbol{k}}^{\boldsymbol{T}}\boldsymbol{W}_{\boldsymbol{m}\boldsymbol{,}\boldsymbol{j}})=N_{1}N_{2}E\left( \hat{r}_{X_{j}Z_{p,k}}\hat{r}_{W_{m,j}W_{m,k}} \right)$$

$$=N_{1}N_{2}\left( cov\left( \hat{r}_{X_{j}Z_{p,k}},\hat{r}_{W_{m,j}W_{m,k}} \right)+E\left( \hat{r}_{X_{j}Z_{p,k}} \right)E\left( \hat{r}_{W_{m,j}W_{m,k}} \right) \right)$$

$$\approx N_{1}N_{2}\left( cov\left( \hat{r}_{X_{j}Z_{p,k}},\hat{r}_{W_{m,j}W_{m,k}} \right)+\frac{1}{2}{r_{jk}}^{2} \right)$$

Now:

$$cov\left( \hat{r}_{X_{j}Z_{p,k}},\hat{r}_{W_{m,j}W_{m,k}} \right)=cov\left( \frac{\sum_{i} X_{ij}Z_{p,ik}}{N_{1}},\frac{\sum_{i} W_{m,ij}W_{m,ik}}{N_{2}} \right)$$

$$=\frac{N_{MO}}{N_{1}N_{2}}cov(X_{j}Z_{p,k},W_{m,j}W_{m,k})$$

$$=\frac{N_{MO}}{N_{1}N_{2}}\left[ E\left( X_{j}Z_{p,k}W_{m,j}W_{m,k} \right)-E\left( X_{j}Z_{p,k} \right)E\left( W_{m,j}W_{m,k} \right) \right]$$

$$=\frac{N_{MO}}{N_{1}N_{2}}\left[ E\left( X_{j}Z_{p,k}W_{m,j}W_{m,k} \right)-\frac{1}{2}{r_{jk}}^{2} \right]$$

$$=\frac{N_{MO}}{N_{1}N_{2}}\left[ cov\left( {X_{j}W}_{m,j},{Z_{p,k}W}_{m,k} \right)-\frac{1}{2}{r_{jk}}^{2} \right]$$

since $E\left( X_{j}Z_{p,k}W_{m,j}W_{m,k} \right)= cov\left( {X_{j}W}_{m,j},{Z_{p,k}W}_{m,k} \right)+E\left( {X_{j}W}_{m,j} \right)E\left( {Z_{p,k}W}_{m,k} \right)= cov\left( {X_{j}W}_{m,j},{Z_{p,k}W}_{m,k} \right)$

$$\therefore E\left( {\boldsymbol{X}_{\boldsymbol{j}}}^{\boldsymbol{T}}\boldsymbol{Z}_{\boldsymbol{p,k}}\boldsymbol{W}_{\boldsymbol{m,k}}^{\boldsymbol{T}}\boldsymbol{W}_{\boldsymbol{m,j}} \right)=N_{1}N_{2}\left( \frac{1}{2}{r_{jk}}^{2}+\frac{N_{MO}}{N_{1}N_{2}}\left[ cov\left( {X_{j}W}_{m,j},{Z_{p,k}W}_{m,k} \right)-\frac{1}{2}{r_{jk}}^{2} \right] \right)$$

Taking the summation over M loci,

$$\sum_{k=1}^{M} E\left( {\boldsymbol{X}_{\boldsymbol{j}}}^{\boldsymbol{T}}\boldsymbol{Z}_{\boldsymbol{p}\boldsymbol{,}\boldsymbol{k}}\boldsymbol{W}_{\boldsymbol{m}\boldsymbol{,}\boldsymbol{k}}^{\boldsymbol{T}}\boldsymbol{W}_{\boldsymbol{m}\boldsymbol{,}\boldsymbol{j}} \right)=N_{1}N_{2}\left( \frac{1}{2}\sum_{k=1}^{M} {r_{jk}}^{2}+\sum_{k=1}^{M} \frac{N_{MO}}{N_{1}N_{2}}\left[ cov\left( {X_{j}W}_{m,j},{Z_{p,k}W}_{m,k} \right)-\frac{1}{2}{r_{jk}}^{2} \right] \right)$$

$$=N_{1}N_{2}\left( \frac{1}{2}l_{j}+\frac{N_{MO}\sum_{k=1}^{M} cov\left( {X_{j}W}_{m,j},{Z_{p,k}W}_{m,k} \right)}{N_{1}N_{2}}-\frac{l_{j}}{{2N}_{1}N_{2}} \right)$$

$$\approx N_{1}N_{2}\left( \frac{1}{2}l_{j} \right)$$

since the number of SNPs in LD with the index variant is small compared to the number of SNPs across the genome that influence the trait.

Therefore:

$$E\left( {\boldsymbol{X}_{\boldsymbol{j}}}^{\boldsymbol{T}}\boldsymbol{Z}_{\boldsymbol{p}}\boldsymbol{W}_{\boldsymbol{m}}^{\boldsymbol{T}}\boldsymbol{W}_{\boldsymbol{m,j}} \right)\approx N_{1}N_{2}\left( \frac{1}{2}l_{j} \right)$$

To calculate the expectation, ${E(\boldsymbol{X}}_{\boldsymbol{j}}^{\boldsymbol{T}}\boldsymbol{Z}_{\boldsymbol{p}}\boldsymbol{W}_{\boldsymbol{p}}^{\boldsymbol{T}}\boldsymbol{W}_{\boldsymbol{m,j}})$ we first calculate ${E(\boldsymbol{X}}_{\boldsymbol{j}}^{\boldsymbol{T}}\boldsymbol{Z}_{\boldsymbol{p,k}}\boldsymbol{W}_{\boldsymbol{p,k}}^{\boldsymbol{T}}\boldsymbol{W}_{\boldsymbol{m,j}})$ between SNPs *j* and *k* before summing across *k* =1 to *M* loci.

$${E(\boldsymbol{X}}_{\boldsymbol{j}}^{\boldsymbol{T}}\boldsymbol{Z}_{\boldsymbol{p}\boldsymbol{,}\boldsymbol{k}}\boldsymbol{W}_{\boldsymbol{p}\boldsymbol{,}\boldsymbol{k}}^{\boldsymbol{T}}\boldsymbol{W}_{\boldsymbol{m}\boldsymbol{,}\boldsymbol{j}})=N_{1}N_{2}E\left( \hat{r}_{X_{j}Z_{p,k}}\hat{r}_{W_{m,j}W_{p,k}} \right)$$

$$=N_{1}N_{2}\left( cov\left( \hat{r}_{X_{j}Z_{p,k}},\hat{r}_{W_{m,j}W_{p,k}} \right)+E\left( \hat{r}_{X_{j}Z_{p,k}} \right)E\left( \hat{r}_{W_{m,j}W_{p,k}} \right) \right)$$

$$\approx N_{1}N_{2}\left( cov\left( \hat{r}_{X_{j}Z_{p,k}},\hat{r}_{W_{m,j}W_{p,k}} \right) \right)$$

Now:

$$cov\left( \hat{r}_{X_{j}Z_{p,k}},\hat{r}_{W_{m,j}W_{p,k}} \right)=cov\left( \frac{\sum_{i} X_{ij}Z_{p,ik}}{N_{1}},\frac{\sum_{i} W_{m,ij}W_{p,ik}}{N_{2}} \right)$$

$$=\frac{N_{MO}}{N_{1}N_{2}}cov(X_{j}Z_{p,k},W_{m,j}W_{p,k})$$

$$=\frac{N_{MO}}{N_{1}N_{2}}\left[ E\left( X_{j}Z_{p,k}W_{m,j}W_{p,k} \right)-E\left( X_{j}Z_{p,k} \right)E\left( W_{m,j}W_{p,k} \right) \right]$$

$$=\frac{N_{MO}}{N_{1}N_{2}}\left[ E\left( X_{j}Z_{p,k}W_{m,j}W_{p,k} \right) \right]$$

$$=\frac{N_{MO}}{N_{1}N_{2}}\left[ \frac{1}{2}+cov\left( {X_{j}W}_{m,j},{Z_{p,k}W}_{p,k} \right) \right]$$

since $E\left( X_{j}Z_{p,k}W_{m,j}W_{p,k} \right)= cov\left( {X_{j}W}_{m,j},{Z_{p,k}W}_{p,k} \right)+E\left( {X_{j}W}_{m,j} \right)E\left( {Z_{p,k}W}_{p,k} \right)=cov\left( {X_{j}W}_{m,j},{Z_{p,k}W}_{p,k} \right)+\frac{1}{2}$

$$\therefore E\left( {\boldsymbol{X}_{\boldsymbol{j}}}^{\boldsymbol{T}}\boldsymbol{Z}_{\boldsymbol{p,k}}\boldsymbol{W}_{\boldsymbol{p,k}}^{\boldsymbol{T}}\boldsymbol{W}_{\boldsymbol{m,j}} \right)=N_{1}N_{2}\left( \frac{N_{MO}}{N_{1}N_{2}}\left[ \frac{1}{2}+cov\left( {X_{j}W}_{m,j},{Z_{p,k}W}_{p,k} \right) \right] \right)$$

Taking the summation over M loci,

$$\sum_{k=1}^{M} E\left( {\boldsymbol{X}_{\boldsymbol{j}}}^{\boldsymbol{T}}\boldsymbol{Z}_{\boldsymbol{p}\boldsymbol{,}\boldsymbol{k}}\boldsymbol{W}_{\boldsymbol{p}\boldsymbol{,}\boldsymbol{k}}^{\boldsymbol{T}}\boldsymbol{W}_{\boldsymbol{m}\boldsymbol{,}\boldsymbol{j}} \right)=N_{1}N_{2}\left( \sum_{k=1}^{M} \frac{N_{MO}}{N_{1}N_{2}}\left[ \frac{1}{2}+cov\left( {X_{j}W}_{m,j},{Z_{p,k}W}_{p,k} \right) \right] \right)$$

$$=N_{1}N_{2}\left( \frac{{MN}_{MO}}{2N_{1}N_{2}}+\frac{N_{MO}\sum_{k=1}^{M} cov\left( {X_{j}W}_{m,j},{Z_{p,k}W}_{p,k} \right)}{N_{1}N_{2}} \right)$$

$$\approx N_{1}N_{2}\left( \frac{{MN}_{MO}}{{2N}_{1}N_{2}} \right)$$

since the number of SNPs in LD with the index variant is small compared to the number of SNPs across the genome that influence the trait.

Therefore:

$$E\left( {\boldsymbol{X}_{\boldsymbol{j}}}^{\boldsymbol{T}}\boldsymbol{Z}_{\boldsymbol{p}}\boldsymbol{W}_{\boldsymbol{p}}^{\boldsymbol{T}}\boldsymbol{W}_{\boldsymbol{m,j}} \right)\approx N_{1}N_{2}\left( \frac{{MN}_{MO}}{{2N}_{1}N_{2}} \right)$$

### S9. What is the covariance between a trait measured in genotyped mothers ($\boldsymbol{y}_{\boldsymbol{1}}$) and their offspring ($\boldsymbol{y}_{\boldsymbol{2}}$)?

$$\boldsymbol{y}_{\boldsymbol{1}}=\boldsymbol{X\beta}+\boldsymbol{Z}_{\boldsymbol{m}}\boldsymbol{\gamma}_{\boldsymbol{m}}+\boldsymbol{Z}_{\boldsymbol{p}}\boldsymbol{\gamma}_{\boldsymbol{p}}+\boldsymbol{\delta}$$

$$\boldsymbol{y}_{\boldsymbol{2}}=\boldsymbol{U\beta}+\boldsymbol{X}\boldsymbol{\gamma}_{\boldsymbol{m}}+\boldsymbol{W}_{\boldsymbol{p}}\boldsymbol{\gamma}_{\boldsymbol{p}}+\boldsymbol{\varepsilon}$$

Thus,

$$cov(y_{1},y_{2})=cov\left( {\sum_{j} X_{j}\beta}_{j}+{\sum_{j} Z_{m,j}\gamma}_{m,j}+{\sum_{j} Z_{p,j}\gamma}_{p,j}+\delta,{{\sum_{j} U_{j}\beta}_{j}+\sum_{j} X_{j}\gamma}_{m,j}+{\sum_{j} W_{p,j}\gamma}_{p,j}+\varepsilon\right)$$

$$=cov\left( {\sum_{j} X_{j}\beta}_{j},{\sum_{j} U_{j}\beta}_{j} \right)+cov\left( {\sum_{j} X_{j}\beta}_{j},{\sum_{j} X_{j}\gamma}_{m,j} \right)+cov\left( {\sum_{j} X_{j}\beta}_{j},{\sum_{j} W_{p,j}\gamma}_{p,j} \right)+cov\left( {\sum_{j} Z_{m,j}\gamma}_{m,j},{\sum_{j} U_{j}\beta}_{j} \right)+cov\left( {\sum_{j} Z_{m,j}\gamma}_{m,j},{\sum_{j} X_{j}\gamma}_{m,j} \right)+cov\left( {\sum_{j} Z_{m,j}\gamma}_{m,j},{\sum_{j} W_{p,j}\gamma}_{p,j} \right)+cov\left( {\sum_{j} Z_{p,j}\gamma}_{p,j},{\sum_{j} U_{j}\beta}_{j} \right)+cov\left( {\sum_{j} Z_{p,j}\gamma}_{p,j},{\sum_{j} X_{j}\gamma}_{m,j} \right)+cov\left( {\sum_{j} Z_{p,j}\gamma}_{p,j},{\sum_{j} W_{p,j}\gamma}_{p,j} \right)+cov(\delta,\varepsilon)$$

$$=\frac{1}{2}{h_{d}}^{2}+\frac{1}{2}{h_{m}}^{2}+\frac{5}{4}\rho_{g,dm}+\frac{1}{4}\rho_{g,dp}+\frac{1}{2}\rho_{g,mp}+\rho_{e}$$

where $\rho_{e}$ is the residual (environmental) covariance between y_1_ and y_2_, and the other terms are as defined previously.

i.e. Since,

$$cov\left( {\sum_{j} X_{j}\beta}_{j},{\sum_{j} U_{j}\beta}_{j} \right)$$

$$=E\left( \left( {\sum_{j} X_{j}\beta}_{j} \right)\left( {\sum_{j} U_{j}\beta}_{j} \right) \right)$$

$$=\sum_{j} \sum_{k} E(X_{j}U_{k}\beta_{j}^{2})$$

$$=\sum_{j} E(X_{j}U_{j}\beta_{j}^{2})$$

$$=\sum_{j} E\left( X_{j}U_{j} \right)E(\beta_{j}^{2})$$

$$=\frac{1}{2}{h_{d}}^{2}$$

and,

$$cov\left( {\sum_{j} X_{j}\beta}_{j},{\sum_{j} X_{j}\gamma}_{m,j} \right)$$

$$=E\left( \left( {\sum_{j} X_{j}\beta}_{j} \right)\left( {\sum_{j} X_{j}\gamma}_{m,j} \right) \right)$$

$$=\sum_{j} \sum_{k} E(X_{j}X_{k}\beta_{j}\gamma_{m,k})$$

$$=\sum_{j} E(X_{j}^{2}\beta_{j}\gamma_{m,j})$$

$$=\sum_{j} E\left( X_{j}^{2} \right)E(\beta_{j}\gamma_{m,j})$$

$$=p_{g,dm}$$

and,

$$cov\left( {\sum_{j} X_{j}\beta}_{j},{\sum_{j} W_{p,j}\gamma}_{p,j} \right)$$

$$=E\left( \left( {\sum_{j} X_{j}\beta}_{j} \right)\left( {\sum_{j} W_{p,j}\gamma}_{p,j} \right) \right)$$

$$=\sum_{j} \sum_{k} E(X_{j}W_{p,k}\beta_{j}\gamma_{p,k})$$

$$=\sum_{j} E(X_{j}W_{p,j}\beta_{j}\gamma_{p,j})$$

$$=\sum_{j} E\left( X_{j}W_{p,j} \right)E(\beta_{j}\gamma_{p,j})$$

$$=0$$

and,

$$cov\left( {\sum_{j} Z_{m,j}\gamma}_{m,j},{\sum_{j} U_{j}\beta}_{j} \right)$$

$$=E\left( \left( {\sum_{j} Z_{m,j}\gamma}_{m,j} \right)\left( {\sum_{j} U_{j}\beta}_{j} \right) \right)$$

$$=\sum_{j} \sum_{k} E(Z_{m,j}U_{k}\gamma_{m,j}\beta_{k})$$

$$=\sum_{j} E(Z_{m,j}U_{j}\gamma_{m,j}\beta_{j})$$

$$=\sum_{j} E\left( Z_{m,j}U_{j} \right)E(\gamma_{m,j}\beta_{j})$$

$$=\frac{1}{4}p_{g,dm}$$

and,

$$cov\left( {\sum_{j} Z_{m,j}\gamma}_{m,j},{\sum_{j} X_{j}\gamma}_{m,j} \right)$$

$$=E\left( \left( {\sum_{j} Z_{m,j}\gamma}_{m,j} \right)\left( {\sum_{j} X_{j}\gamma}_{m,j} \right) \right)$$

$$=\sum_{j} \sum_{k} E(Z_{m,j}X_{k}\gamma_{m,j}^{2})$$

$$=\sum_{j} E(Z_{m,j}X_{j}\gamma_{m,j}^{2})$$

$$=\sum_{j} E\left( Z_{m,j}X_{j} \right)E(\gamma_{m,j}^{2})$$

$$=\frac{1}{2}{h_{m}}^{2}$$

and,

$$cov\left( {\sum_{j} Z_{m,j}\gamma}_{m,j},{\sum_{j} W_{p,j}\gamma}_{p,j} \right)$$

$$=E\left( \left( {\sum_{j} Z_{m,j}\gamma}_{m,j} \right)\left( {\sum_{j} W_{p,j}\gamma}_{p,j} \right) \right)$$

$$=\sum_{j} \sum_{k} E(Z_{m,j}W_{p,k}\gamma_{m,j}\gamma_{p,k})$$

$$=\sum_{j} E(Z_{m,j}W_{p,j}\gamma_{m,j}\gamma_{p,j})$$

$$=\sum_{j} E\left( Z_{m,j}W_{p,j} \right)E(\gamma_{m,j}\gamma_{p,j})$$

$$=0$$

and,

$$cov\left( {\sum_{j} Z_{p,j}\gamma}_{p,j},{\sum_{j} U_{j}\beta}_{j} \right)$$

$$=E\left( \left( {\sum_{j} Z_{p,j}\gamma}_{p,j} \right)\left( {\sum_{j} U_{j}\beta}_{j} \right) \right)$$

$$=\sum_{j} \sum_{k} E(Z_{p,j}U_{k}\gamma_{p,j}\beta_{k})$$

$$=\sum_{j} E(Z_{p,j}U_{j}\gamma_{p,j}\beta_{j})$$

$$=\sum_{j} E\left( Z_{p,j}U_{j} \right)E(\gamma_{p,j}\beta_{j})$$

$$=\frac{1}{4}p_{g,dp}$$

and,

$$cov\left( {\sum_{j} Z_{p,j}\gamma}_{p,j},{\sum_{j} X_{j}\gamma}_{m,j} \right)$$

$$=E\left( \left( {\sum_{j} Z_{p,j}\gamma}_{p,j} \right)\left( {\sum_{j} X_{j}\gamma}_{m,j} \right) \right)$$

$$=\sum_{j} \sum_{k} E(Z_{p,j}X_{k}\gamma_{p,j}\gamma_{m,k})$$

$$=\sum_{j} E(Z_{p,j}X_{j}\gamma_{p,j}\gamma_{m,j})$$

$$=\sum_{j} E\left( Z_{p,j}X_{j} \right)E(\gamma_{p,j}\gamma_{m,j})$$

$$=\frac{1}{2}p_{g,mp}$$

and,

$$cov\left( {\sum_{j} Z_{p,j}\gamma}_{p,j},{\sum_{j} W_{p,j}\gamma}_{p,j} \right)$$

$$=E\left( \left( {\sum_{j} Z_{p,j}\gamma}_{p,j} \right)\left( {\sum_{j} W_{p,j}\gamma}_{p,j} \right) \right)$$

$$=\sum_{j} \sum_{k} E(Z_{p,j}W_{p,k}\gamma_{p,j}\gamma_{p,k})$$

$$=\sum_{j} E(Z_{p,j}W_{p,j}\gamma_{p}^{2})$$

$$=\sum_{j} E\left( Z_{p,j}W_{p,j} \right)E(\gamma_{p}^{2})$$

$$=0$$

### S10. Bivariate LD score regression analysis of marginal GWAS of offspring phenotype on maternal genotype, and offspring phenotype on paternal genotype in the presence of direct and indirect genetic effects

We assume a trait influenced by both direct additive genetic effects, indirect maternal effects, and indirect paternal genetic effects. We assume that two GWAS have been performed- GWAS 1 where the offspring’s trait ($\boldsymbol{y}_{\boldsymbol{1}}$) has been regressed on their mother’s genotype, and GWAS 2, where the offspring’s trait ($\boldsymbol{y}_{\boldsymbol{2}}$) has been regressed on their father’s genotype. The offspring in the first GWAS, may or may not be in the second GWAS. We assume the following underlying random effects models in the population:

$$\boldsymbol{y}_{\boldsymbol{1}}=\boldsymbol{X\beta}+\boldsymbol{Z}_{\boldsymbol{m}}\boldsymbol{\gamma}_{\boldsymbol{m}}+\boldsymbol{Z}_{\boldsymbol{p}}\boldsymbol{\gamma}_{\boldsymbol{p}}+\boldsymbol{\delta}$$

$$\boldsymbol{y}_{\boldsymbol{2}}=\boldsymbol{U\beta}+\boldsymbol{W}_{\boldsymbol{m}}\boldsymbol{\gamma}_{\boldsymbol{m}}+\boldsymbol{W}_{\boldsymbol{p}}\boldsymbol{\gamma}_{\boldsymbol{p}}+\boldsymbol{\varepsilon}$$

where

**y_1_** is an N_1_ x 1 matrix of standardized phenotypes where N_1_ is the number of unrelated individuals in GWAS 1 (e.g. A GWAS of offspring trait on maternal genotype)

**y_2_** is an N_2_ x 1 matrix of standardized phenotypes where N_2_ is the number of unrelated individuals in GWAS 2 (e.g. A GWAS of offspring trait on paternal genotype)

**X** is an N_1_ x M matrix of genotypes in the offspring that have been standardized to mean zero and variance one, where M is the complete set of genetic variation across the genome influencing the trait (The **X** matrix is the matrix of offspring genotypes in the GWAS where the offspring trait is regressed on the maternal genotype)

**U** is an N_2_ x M matrix of offspring genotypes that have been standardized to mean zero and variance one, where M is the complete set of genetic variation across the genome influencing the offspring’s trait in sample 2 (The **U** matrix is the matrix of offspring genotypes in the GWAS where offspring trait is regressed on paternal genotype)

$\boldsymbol{\beta}$ is an M x 1 column vector of per-standardized direct additive genotype effect sizes

**Z_m_** is an N_1_ x M matrix of genotypes in the individual’s mother that have been standardized to mean zero and variance one, where M is the complete set of genetic variation across the genome influencing the trait (The **Z_m_** matrix is the matrix of maternal genotypes in the first GWAS where the offspring trait is regressed on maternal genotype)

**Z_p_** is an N_1_ x M matrix of genotypes in the individual’s father that have been standardized to mean zero and variance one, where M is the complete set of genetic variation across the genome influencing the trait (The **Z_p_** matrix is the matrix of paternal genotypes in the first GWAS where the offspring trait is regressed on the maternal genotype)

**W_m_** is an N_2_ x M matrix of maternal genotypes that influences the genome of their offspring and have been standardized to mean zero and variance one, where M is the complete set of genetic variation across the genome influencing the trait (The **W_m_** matrix is the matrix of maternal genotypes in the second GWAS where offspring trait is regressed on paternal genotype)

**W_p_** is an N_2_ x M matrix of paternal genotypes that influences the genome of their offspring and have been standardized to mean zero and variance one, where M is the complete set of genetic variation across the genome influencing the trait (The **W_p_** matrix is the matrix of paternal genotypes in the second GWAS where offspring trait is regressed on paternal genotype)

$\boldsymbol{\gamma}_{\boldsymbol{m}}$ is an M x 1 column vector of per-standardized indirect maternal additive genotype effect sizes

$\boldsymbol{\gamma}_{\boldsymbol{p}}$ is an M x 1 column vector of per-standardized indirect paternal additive genotype effect sizes

$\boldsymbol{\delta}$ is an N_1_ x 1 column vector of errors representing environmental and non-additive genetic effects

$\boldsymbol{\varepsilon}$ is an N_2_ x 1 column vector of errors representing environmental and non-additive genetic effects

N_1_ and N_2_ refer to the number of individuals present in GWAS 1 (regression of offspring trait on maternal genotype) and GWAS 2 (regression of offspring trait on paternal genotype). N_S_ quantifies the number of offspring present in the maternal GWAS who are also present in the paternal GWAS. At the extremes, the two GWAS may consist of completely independent sets of individuals, in which case X and U represent completely independent matrices. Conversely, the individuals may be entirely overlapping in which case the offspring in the maternal GWAS are the same as in the paternal GWAS.

The variance of the random effects is given by:

$$cov[\left( \boldsymbol{\beta},\boldsymbol{\gamma}_{\boldsymbol{m}},\boldsymbol{\gamma}_{\boldsymbol{f}} \right)]=\frac{1}{M}\left( \begin{matrix} h_{d}^{2}\boldsymbol{I}_{\boldsymbol{M}} & \rho_{g,dm}\boldsymbol{I}_{\boldsymbol{M}} & \rho_{g,dp}\boldsymbol{I}_{\boldsymbol{M}} \\ \rho_{g,dm}\boldsymbol{I}_{\boldsymbol{M}} & h_{m}^{2}\boldsymbol{I}_{\boldsymbol{M}} & \rho_{g,mp}\boldsymbol{I}_{\boldsymbol{M}} \\ \rho_{g,dp}\boldsymbol{I}_{\boldsymbol{M}} & \rho_{g,mp}\boldsymbol{I}_{\boldsymbol{M}} & h_{p}^{2}\boldsymbol{I}_{\boldsymbol{M}} \end{matrix} \right)$$

$$cov[\left( \boldsymbol{\delta},\boldsymbol{\varepsilon} \right)]=\left( \begin{matrix} {(1-h_{d}^{2}-h_{m}^{2}-h_{p}^{2}-\rho_{g,dm}-\rho_{g,dp})\mathbf{I}}_{N_{1}} & (1-h_{d}^{2}-h_{m}^{2}-h_{p}^{2}-\rho_{g,dm}-\rho_{g,dp})\mathbf{O} \\ (1-h_{d}^{2}-h_{m}^{2}-h_{p}^{2}-\rho_{g,dm}-\rho_{g,dp})\mathbf{O}^{T} & {(1-h_{d}^{2}-h_{m}^{2}-h_{p}^{2}-\rho_{g,dm}-\rho_{g,dp})\mathbf{I}}_{N_{2}} \end{matrix} \right)$$

where **I_k_** is an identity matrix of rank k,$\mathbf{O}$ is a N_1_ x N_2_ overlap matrix where the elements *O_ij_* are 1 if individual *i* in GWAS one is the same individual as *j* in GWAS two and zero otherwise, $h_{d}^{2}$ is the proportion of variance due to direct genetic effects, $h_{m}^{2}$ is the proportion of variance due to indirect maternal genetic effects, , $h_{p}^{2}$ is the proportion of variance due to indirect paternal genetic effects, $\rho_{g,dm}$ is the covariance between direct and indirect maternal genetic effects, $\rho_{g,dp}$ is the covariance between direct and indirect paternal genetic effects, and $\rho_{g,mp}$ is the covariance between indirect maternal and paternal genetic effects.

The linear regression Z scores for offspring phenotype **y_1_** regressed on maternal genotype SNP **W_m,j_** is:

$$z_{1j}=\frac{\boldsymbol{W}_{\boldsymbol{m,j}}^{\boldsymbol{T}}\boldsymbol{y}_{\boldsymbol{1}}}{\sqrt{N_{1}}}$$

Likewise, the linear regression Z scores for offspring phenotype **y_2_** regressed on paternal genotype SNP **W_p,j_** is:

$$z_{2j}=\frac{\boldsymbol{W}_{\boldsymbol{p,j}}^{\boldsymbol{T}}\boldsymbol{y}_{\boldsymbol{2}}}{\sqrt{N_{2}}}$$

We are interested in calculating the expectation of the cross product of Z scores calculated in N_1_ offspring individuals where offspring phenotype has been regressed on maternal genotype, and N_2_ offspring individuals who have had their trait regressed on paternal genotype. We assume that N_S_ offspring overlap across the samples and contribute to both GWAS:

$$E(z_{1j}z_{2j})=E(E{(z}_{1j}z_{2j}|\boldsymbol{X,U,}\boldsymbol{Z}_{\boldsymbol{m}}\boldsymbol{,}\boldsymbol{Z}_{\boldsymbol{p}}\boldsymbol{,}\boldsymbol{W}_{\boldsymbol{m}}\boldsymbol{,}\boldsymbol{W}_{\boldsymbol{p}}))$$

$$=E\left( E\left( \frac{\boldsymbol{W}_{\boldsymbol{m,j}}^{\boldsymbol{T}}\boldsymbol{y}_{\boldsymbol{1}}}{\sqrt{N_{1}}}\frac{\boldsymbol{W}_{\boldsymbol{p,j}}^{\boldsymbol{T}}\boldsymbol{y}_{\boldsymbol{2}}}{\sqrt{N_{2}}} | \boldsymbol{X,U,}\boldsymbol{Z}_{\boldsymbol{m}}\boldsymbol{,}\boldsymbol{Z}_{\boldsymbol{p}}\boldsymbol{,}\boldsymbol{W}_{\boldsymbol{m}}\boldsymbol{,}\boldsymbol{W}_{\boldsymbol{p}} \right) \right)$$

$$=\frac{1}{\sqrt{N_{1}N_{2}}}E\left( E\left( \boldsymbol{W}_{\boldsymbol{m,j}}^{\boldsymbol{T}}\boldsymbol{y}_{\boldsymbol{1}}{\boldsymbol{y}_{\boldsymbol{2}}^{\boldsymbol{T}}\boldsymbol{W}}_{\boldsymbol{p,j}} | \boldsymbol{X,U,}\boldsymbol{Z}_{\boldsymbol{m}}\boldsymbol{,}\boldsymbol{Z}_{\boldsymbol{p}}\boldsymbol{,}\boldsymbol{W}_{\boldsymbol{m}}\boldsymbol{,}\boldsymbol{W}_{\boldsymbol{p}} \right) \right)$$

$$=\frac{1}{\sqrt{N_{1}N_{2}}}E\left( E\left( \boldsymbol{W}_{\boldsymbol{m,j}}^{\boldsymbol{T}}(\boldsymbol{X\beta}+\boldsymbol{Z}_{\boldsymbol{m}}\boldsymbol{\gamma}_{\boldsymbol{m}}+\boldsymbol{Z}_{\boldsymbol{p}}\boldsymbol{\gamma}_{\boldsymbol{p}}+\boldsymbol{\delta}){{(\boldsymbol{U\beta}+\boldsymbol{W}_{\boldsymbol{m}}\boldsymbol{\gamma}_{\boldsymbol{m}}+\boldsymbol{W}_{\boldsymbol{p}}\boldsymbol{\gamma}_{\boldsymbol{p}}+\boldsymbol{\varepsilon})}^{T}\boldsymbol{W}}_{\boldsymbol{p,j}} | \boldsymbol{X,U,}\boldsymbol{Z}_{\boldsymbol{m}}\boldsymbol{,}\boldsymbol{Z}_{\boldsymbol{p}}\boldsymbol{,}\boldsymbol{W}_{\boldsymbol{m}}\boldsymbol{,}\boldsymbol{W}_{\boldsymbol{p}} \right) \right)$$

$$=\frac{1}{\sqrt{N_{1}N_{2}}}E\left( E\left( \boldsymbol{W}_{\boldsymbol{m,j}}^{\boldsymbol{T}}(\boldsymbol{X\beta}+\boldsymbol{Z}_{\boldsymbol{m}}\boldsymbol{\gamma}_{\boldsymbol{m}}+\boldsymbol{Z}_{\boldsymbol{p}}\boldsymbol{\gamma}_{\boldsymbol{p}}+\boldsymbol{\delta}){(\boldsymbol{\beta}^{\boldsymbol{T}}\boldsymbol{U}^{\boldsymbol{T}}+\boldsymbol{\gamma}_{\boldsymbol{m}}^{\boldsymbol{T}}\boldsymbol{W}_{\boldsymbol{m}}^{\boldsymbol{T}}+\boldsymbol{\gamma}_{\boldsymbol{p}}^{\boldsymbol{T}}\boldsymbol{W}_{\boldsymbol{p}}^{\boldsymbol{T}}+\boldsymbol{\varepsilon}^{\boldsymbol{T}})\boldsymbol{W}}_{\boldsymbol{p,j}} | \boldsymbol{X,U,}\boldsymbol{Z}_{\boldsymbol{m}}\boldsymbol{,}\boldsymbol{Z}_{\boldsymbol{p}}\boldsymbol{,}\boldsymbol{W}_{\boldsymbol{m}}\boldsymbol{,}\boldsymbol{W}_{\boldsymbol{p}} \right) \right)$$

$$=\frac{1}{\sqrt{N_{1}N_{2}}}E\left( E\left( \begin{aligned} \boldsymbol{W}_{\boldsymbol{m,j}}^{\boldsymbol{T}}(\boldsymbol{X\beta}\boldsymbol{\beta}^{\boldsymbol{T}}\boldsymbol{U}^{\boldsymbol{T}}+\boldsymbol{X\beta}\boldsymbol{\gamma}_{\boldsymbol{m}}^{\boldsymbol{T}}\boldsymbol{W}_{\boldsymbol{m}}^{\boldsymbol{T}}+\boldsymbol{X\beta}\boldsymbol{\gamma}_{\boldsymbol{p}}^{\boldsymbol{T}}\boldsymbol{W}_{\boldsymbol{p}}^{\boldsymbol{T}}+\boldsymbol{X\beta\varepsilon}^{\boldsymbol{T}}+\boldsymbol{Z}_{\boldsymbol{m}}\boldsymbol{\gamma}_{\boldsymbol{m}}\boldsymbol{\beta}^{\boldsymbol{T}}\boldsymbol{U}^{\boldsymbol{T}}+\boldsymbol{Z}_{\boldsymbol{m}}\boldsymbol{\gamma}_{\boldsymbol{m}}\boldsymbol{\gamma}_{\boldsymbol{m}}^{\boldsymbol{T}}\boldsymbol{W}_{\boldsymbol{m}}^{\boldsymbol{T}}+\boldsymbol{Z}_{\boldsymbol{m}}\boldsymbol{\gamma}_{\boldsymbol{m}}\boldsymbol{\gamma}_{\boldsymbol{p}}^{\boldsymbol{T}}\boldsymbol{W}_{\boldsymbol{p}}^{\boldsymbol{T}} \\ +\boldsymbol{Z}_{\boldsymbol{m}}\boldsymbol{\gamma}_{\boldsymbol{m}}\boldsymbol{\varepsilon}^{\boldsymbol{T}}+\boldsymbol{Z}_{\boldsymbol{p}}\boldsymbol{\gamma}_{\boldsymbol{p}}\boldsymbol{\beta}^{\boldsymbol{T}}\boldsymbol{U}^{\boldsymbol{T}} \\ +\boldsymbol{Z}_{\boldsymbol{p}}\boldsymbol{\gamma}_{\boldsymbol{p}}\boldsymbol{\gamma}_{\boldsymbol{m}}^{\boldsymbol{T}}\boldsymbol{W}_{\boldsymbol{m}}^{\boldsymbol{T}}+\boldsymbol{Z}_{\boldsymbol{p}}\boldsymbol{\gamma}_{\boldsymbol{p}}\boldsymbol{\gamma}_{\boldsymbol{p}}^{\boldsymbol{T}}\boldsymbol{W}_{\boldsymbol{p}}^{\boldsymbol{T}}+\boldsymbol{Z}_{\boldsymbol{p}}\boldsymbol{\gamma}_{\boldsymbol{p}}\boldsymbol{\varepsilon}^{\boldsymbol{T}}+\boldsymbol{\delta}\boldsymbol{\beta}^{\boldsymbol{T}}\boldsymbol{U}^{\boldsymbol{T}}+\boldsymbol{\delta}\boldsymbol{\gamma}_{\boldsymbol{m}}^{\boldsymbol{T}}\boldsymbol{W}_{\boldsymbol{m}}^{\boldsymbol{T}}+\boldsymbol{\delta}\boldsymbol{\gamma}_{\boldsymbol{p}}^{\boldsymbol{T}}\boldsymbol{W}_{\boldsymbol{p}}^{\boldsymbol{T}}+\boldsymbol{\delta}\boldsymbol{\varepsilon}^{\boldsymbol{T}}{)\boldsymbol{W}}_{\boldsymbol{p,j}} \end{aligned} | \boldsymbol{X,U,}\boldsymbol{Z}_{\boldsymbol{m}}\boldsymbol{,}\boldsymbol{Z}_{\boldsymbol{p}}\boldsymbol{,}\boldsymbol{W}_{\boldsymbol{m}}\boldsymbol{,}\boldsymbol{W}_{\boldsymbol{p}} \right) \right)$$

$$=\frac{1}{\sqrt{N_{1}N_{2}}}E\left( \begin{aligned} \boldsymbol{W}_{\boldsymbol{m,j}}^{\boldsymbol{T}}(\boldsymbol{X}E(\boldsymbol{\beta}\boldsymbol{\beta}^{\boldsymbol{T}}{)\boldsymbol{U}}^{\boldsymbol{T}}+\boldsymbol{X}E(\boldsymbol{\beta}\boldsymbol{\gamma}_{\boldsymbol{m}}^{\boldsymbol{T}}{)\boldsymbol{W}}_{\boldsymbol{m}}^{\boldsymbol{T}}+\boldsymbol{X}E(\boldsymbol{\beta}\boldsymbol{\gamma}_{\boldsymbol{p}}^{\boldsymbol{T}})\boldsymbol{W}_{\boldsymbol{p}}^{\boldsymbol{T}}+{\boldsymbol{X}E(\boldsymbol{\beta\varepsilon}}^{\boldsymbol{T}})+\boldsymbol{Z}_{\boldsymbol{m}}{E(\boldsymbol{\gamma}}_{\boldsymbol{m}}\boldsymbol{\beta}^{\boldsymbol{T}}{)\boldsymbol{U}}^{\boldsymbol{T}}+\boldsymbol{Z}_{\boldsymbol{m}}E(\boldsymbol{\gamma}_{\boldsymbol{m}}\boldsymbol{\gamma}_{\boldsymbol{m}}^{\boldsymbol{T}}{)\boldsymbol{W}}_{\boldsymbol{m}}^{\boldsymbol{T}}+\boldsymbol{Z}_{\boldsymbol{m}}E(\boldsymbol{\gamma}_{\boldsymbol{m}}\boldsymbol{\gamma}_{\boldsymbol{p}}^{\boldsymbol{T}}{)\boldsymbol{W}}_{\boldsymbol{p}}^{\boldsymbol{T}} \\ +\boldsymbol{Z}_{\boldsymbol{m}}E(\boldsymbol{\gamma}_{\boldsymbol{m}}\boldsymbol{\varepsilon}^{\boldsymbol{T}})+\boldsymbol{Z}_{\boldsymbol{p}}{E(\boldsymbol{\gamma}}_{\boldsymbol{p}}\boldsymbol{\beta}^{\boldsymbol{T}})\boldsymbol{U}^{\boldsymbol{T}} \\ +\boldsymbol{Z}_{\boldsymbol{p}}{E(\boldsymbol{\gamma}}_{\boldsymbol{p}}\boldsymbol{\gamma}_{\boldsymbol{m}}^{\boldsymbol{T}}{)\boldsymbol{W}}_{\boldsymbol{m}}^{\boldsymbol{T}}+\boldsymbol{Z}_{\boldsymbol{p}}E(\boldsymbol{\gamma}_{\boldsymbol{p}}\boldsymbol{\gamma}_{\boldsymbol{p}}^{\boldsymbol{T}}{)\boldsymbol{W}}_{\boldsymbol{p}}^{\boldsymbol{T}}+\boldsymbol{Z}_{\boldsymbol{p}}E(\boldsymbol{\gamma}_{\boldsymbol{p}}\boldsymbol{\varepsilon}^{\boldsymbol{T}})+E(\boldsymbol{\delta}\boldsymbol{\beta}^{\boldsymbol{T}})\boldsymbol{U}^{\boldsymbol{T}}+E(\boldsymbol{\delta}\boldsymbol{\gamma}_{\boldsymbol{m}}^{\boldsymbol{T}})\boldsymbol{W}_{\boldsymbol{m}}^{\boldsymbol{T}}+E(\boldsymbol{\delta}\boldsymbol{\gamma}_{\boldsymbol{p}}^{\boldsymbol{T}}{)\boldsymbol{W}}_{\boldsymbol{p}}^{\boldsymbol{T}}+E(\boldsymbol{\delta}\boldsymbol{\varepsilon}^{\boldsymbol{T}}{))\boldsymbol{W}}_{\boldsymbol{p,j}} \end{aligned} \right)$$

$$=\frac{1}{\sqrt{N_{1}N_{2}}}E\left( \boldsymbol{W}_{\boldsymbol{m,j}}^{\boldsymbol{T}}((\boldsymbol{X}(\frac{h_{d}^{2}}{M}\boldsymbol{I}_{\boldsymbol{M}})\boldsymbol{U}^{\boldsymbol{T}}+\boldsymbol{X}(\frac{\rho_{g,dm}}{M}\boldsymbol{I}_{\boldsymbol{M}}{)\boldsymbol{W}}_{\boldsymbol{m}}^{\boldsymbol{T}}+\boldsymbol{X}(\frac{\rho_{g,dp}}{M}\boldsymbol{I}_{\boldsymbol{M}}{)\boldsymbol{W}}_{\boldsymbol{p}}^{\boldsymbol{T}}+\boldsymbol{Z}_{\boldsymbol{m}}(\frac{\rho_{g,dm}}{M}\boldsymbol{I}_{\boldsymbol{M}}{)\boldsymbol{U}}^{\boldsymbol{T}}+\boldsymbol{Z}_{\boldsymbol{m}}(\frac{h_{m}^{2}}{M}\boldsymbol{I}_{\boldsymbol{M}}{)\boldsymbol{W}}_{\boldsymbol{m}}^{\boldsymbol{T}}+\boldsymbol{Z}_{\boldsymbol{m}}(\frac{\rho_{g,mp}}{M}\boldsymbol{I}_{\boldsymbol{M}}{)\boldsymbol{W}}_{\boldsymbol{p}}^{\boldsymbol{T}}+\boldsymbol{Z}_{\boldsymbol{p}}(\frac{\rho_{g,dp}}{M}\boldsymbol{I}_{\boldsymbol{M}}{)\boldsymbol{U}}^{\boldsymbol{T}}+\boldsymbol{Z}_{\boldsymbol{p}}(\frac{\rho_{g,mp}}{M}\boldsymbol{I}_{\boldsymbol{M}}{)\boldsymbol{W}}_{\boldsymbol{m}}^{\boldsymbol{T}}+\boldsymbol{Z}_{\boldsymbol{p}}(\frac{h_{p}^{2}}{M}\boldsymbol{I}_{\boldsymbol{M}}{)\boldsymbol{W}}_{\boldsymbol{p}}^{\boldsymbol{T}}+E(\boldsymbol{\delta}\boldsymbol{\varepsilon}^{\boldsymbol{T}}){)\boldsymbol{W}}_{\boldsymbol{p,j}} \right)$$

$$=\frac{1}{\sqrt{N_{1}N_{2}}}\left( {\frac{h_{d}^{2}}{M}E(\boldsymbol{W}}_{\boldsymbol{m,j}}^{\boldsymbol{T}}\boldsymbol{X}\boldsymbol{U}^{\boldsymbol{T}}\boldsymbol{W}_{\boldsymbol{p,j}})+{\frac{\rho_{g,dm}}{M}E(\boldsymbol{W}}_{\boldsymbol{m,j}}^{\boldsymbol{T}}\boldsymbol{X}\boldsymbol{W}_{\boldsymbol{m}}^{\boldsymbol{T}}\boldsymbol{W}_{\boldsymbol{p,j}})+{\frac{\rho_{g,dp}}{M}E(\boldsymbol{W}}_{\boldsymbol{m,j}}^{\boldsymbol{T}}\boldsymbol{X}\boldsymbol{W}_{\boldsymbol{p}}^{\boldsymbol{T}}\boldsymbol{W}_{\boldsymbol{p,j}})+\frac{\rho_{g,dm}}{M}E(\boldsymbol{W}_{\boldsymbol{m,j}}^{\boldsymbol{T}}\boldsymbol{Z}_{\boldsymbol{m}}\boldsymbol{U}^{\boldsymbol{T}}\boldsymbol{W}_{\boldsymbol{p,j}})+\frac{h_{m}^{2}}{M}E(\boldsymbol{W}_{\boldsymbol{m,j}}^{\boldsymbol{T}}\boldsymbol{Z}_{\boldsymbol{m}}\boldsymbol{W}_{\boldsymbol{m}}^{\boldsymbol{T}}\boldsymbol{W}_{\boldsymbol{p,j}})+\frac{\rho_{g,mp}}{M}E(\boldsymbol{W}_{\boldsymbol{m,j}}^{\boldsymbol{T}}\boldsymbol{Z}_{\boldsymbol{m}}\boldsymbol{W}_{\boldsymbol{p}}^{\boldsymbol{T}}\boldsymbol{W}_{\boldsymbol{p,j}})+{\frac{\rho_{g,dp}}{M}E(\boldsymbol{W}}_{\boldsymbol{m,j}}^{\boldsymbol{T}}\boldsymbol{Z}_{\boldsymbol{p}}\boldsymbol{U}^{\boldsymbol{T}}\boldsymbol{W}_{\boldsymbol{p,j}})+{\frac{\rho_{g,mp}}{M}E(\boldsymbol{W}}_{\boldsymbol{m,j}}^{\boldsymbol{T}}\boldsymbol{Z}_{\boldsymbol{p}}\boldsymbol{W}_{\boldsymbol{m}}^{\boldsymbol{T}}\boldsymbol{W}_{\boldsymbol{p,j}})+\frac{h_{p}^{2}}{M}E(\boldsymbol{W}_{\boldsymbol{m,j}}^{\boldsymbol{T}}\boldsymbol{Z}_{\boldsymbol{p}}\boldsymbol{W}_{\boldsymbol{p}}^{\boldsymbol{T}}\boldsymbol{W}_{\boldsymbol{p,j}})+(1-h_{d}^{2}-h_{m}^{2}-h_{p}^{2}-\rho_{g,dm}-\rho_{g,dp})E(\boldsymbol{W}_{\boldsymbol{m,j}}^{\boldsymbol{T}}\boldsymbol{W}_{\boldsymbol{p,j}}) \right)$$

$$\approx\frac{1}{\sqrt{N_{1}N_{2}}}\left( \frac{h_{d}^{2}N_{1}N_{2}}{4M}\left( l_{j} \right)+\frac{\rho_{g,dp}N_{1}N_{2}}{2M}\left( l_{j} \right)+\frac{\rho_{g,dm}N_{1}N_{2}}{2M}\left( l_{j} \right)+\frac{\rho_{g,mp}N_{1}N_{2}}{M}\left( l_{j} \right)+0(1-h_{d}^{2}-h_{m}^{2}-h_{p}^{2}-\rho_{g,dm}-\rho_{g,dp}) \right)$$

$$=\frac{\sqrt{N_{1}N_{2}}}{M}\left( \frac{h_{d}^{2}}{4}+\frac{\rho_{g,dm}}{2}+\frac{\rho_{g,dp}}{2}+\rho_{g,mp} \right)l_{j}$$

Estimates of the genetic covariance between parents on their effects on their offspring are biased in the presence of direct genetic effects, and genetic covariance between direct and maternal and paternal effects.

The intercept is predicted to be zero.

### S11. Approximation of the expectation of the product of four random variables (bivariate LD score regression analysis of marginal GWAS of offspring phenotype on maternal genotype, and offspring phenotype on paternal genotype)

To calculate the expectation $E\left( {\boldsymbol{W}_{\boldsymbol{m,j}}}^{\boldsymbol{T}}\boldsymbol{XU}^{\boldsymbol{T}}\boldsymbol{W}_{\boldsymbol{p,j}} \right)$, we first calculate $E\left( {\boldsymbol{W}_{\boldsymbol{m,j}}}^{\boldsymbol{T}}{\boldsymbol{X}_{\boldsymbol{k}}\boldsymbol{U}_{\boldsymbol{k}}}^{\boldsymbol{T}}\boldsymbol{W}_{\boldsymbol{p,j}} \right)$ between SNPs *j* and *k* before summing across *k* =1 to *M* loci.

$$E\left( {\boldsymbol{W}_{\boldsymbol{m,j}}}^{\boldsymbol{T}}{\boldsymbol{X}_{\boldsymbol{k}}\boldsymbol{U}_{\boldsymbol{k}}}^{\boldsymbol{T}}\boldsymbol{W}_{\boldsymbol{p,j}} \right)=N_{1}N_{2}E\left( \hat{r}_{W_{m,j}X_{k}}\hat{r}_{U_{k}W_{p,j}} \right)$$

$$=N_{1}N_{2}\left( cov\left( \hat{r}_{W_{m,j}X_{k}},\hat{r}_{U_{k}W_{p,j}} \right)+E\left( \hat{r}_{W_{m,j}X_{k}} \right)E\left( \hat{r}_{U_{k}W_{p,j}} \right) \right)$$

$$\approx N_{1}N_{2}\left( cov\left( \hat{r}_{W_{m,j}X_{k}},\hat{r}_{U_{k}W_{p,j}} \right)+\frac{1}{4}{r_{jk}}^{2} \right)$$

Now,

$$cov\left( \hat{r}_{W_{m,j}X_{k}},\hat{r}_{U_{k}W_{p,j}} \right)=cov\left( \frac{\sum_{i} W_{m,ij}X_{ik}}{N_{1}},\frac{\sum_{i} W_{p,ij}U_{ik}}{N_{2}} \right)$$

$$=\frac{N_{S}}{N_{1}N_{2}}cov(W_{m,j}X_{k},W_{p,j}U_{k})$$

$$=\frac{N_{S}}{N_{1}N_{2}}\left[ E\left( W_{m,j}X_{k}W_{p,j}U_{k} \right)-E\left( W_{m,j}X_{k} \right)E\left( W_{p,j}U_{k} \right) \right]$$

$$=\frac{N_{S}}{N_{1}N_{2}}\left[ E\left( W_{m,j}X_{k}W_{p,j}U_{k} \right)-\frac{1}{4}{r_{jk}}^{2} \right]$$

$$=\frac{N_{S}}{N_{1}N_{2}}\left[ cov\left( W_{m,j}W_{p,j},{X_{k}U}_{k} \right)-\frac{1}{4}{r_{jk}}^{2} \right]$$

since $E\left( W_{m,j}X_{k}W_{p,j}U_{k} \right)= cov\left( W_{m,j}W_{p,j},{X_{k}U}_{k} \right)+E\left( W_{m,j}W_{p,j} \right)E\left( {X_{k}U}_{k} \right)= cov\left( W_{m,j}W_{p,j},{X_{k}U}_{k} \right)$

$$\therefore E\left( \boldsymbol{W}_{\boldsymbol{m,j}}\boldsymbol{X}_{\boldsymbol{k}}{\boldsymbol{U}_{\boldsymbol{k}}\boldsymbol{W}}_{\boldsymbol{p,j}} \right)=N_{1}N_{2}\left( \frac{1}{4}{r_{jk}}^{2}+\frac{N_{S}}{N_{1}N_{2}}\left[ cov\left( W_{m,j}W_{p,j},{X_{k}U}_{k} \right)-\frac{1}{4}{r_{jk}}^{2} \right] \right)$$

Taking the summation over M loci,

$$\sum_{k=1}^{M} E\left( \boldsymbol{W}_{\boldsymbol{m}\boldsymbol{,}\boldsymbol{j}}\boldsymbol{X}_{\boldsymbol{k}}{\boldsymbol{U}_{\boldsymbol{k}}\boldsymbol{W}}_{\boldsymbol{p}\boldsymbol{,}\boldsymbol{j}} \right)=N_{1}N_{2}\left( \sum_{k=1}^{M} \frac{1}{4}{r_{jk}}^{2}+\sum_{k=1}^{M} \frac{N_{S}}{N_{1}N_{2}}\left[ cov\left( W_{m,j}W_{p,j},{X_{k}U}_{k} \right)-\frac{1}{4}{r_{jk}}^{2} \right] \right)$$

$$=N_{1}N_{2}\left( \frac{1}{4}l_{j}+\frac{N_{S}\sum_{k=1}^{M} cov\left( W_{m,j}W_{p,j},{X_{k}U}_{k} \right)}{N_{1}N_{2}}-\frac{N_{S}l_{j}}{{4N}_{1}N_{2}} \right)$$

$$\approx N_{1}N_{2}\left( \frac{1}{4}l_{j} \right)$$

since the number of SNPs in LD with the index variant is small compared to the number of SNPs across the genome that influence the trait.

Therefore:

$$E\left( {\boldsymbol{W}_{\boldsymbol{m,j}}}^{\boldsymbol{T}}{\boldsymbol{X}_{\boldsymbol{k}}\boldsymbol{U}}^{\boldsymbol{T}}\boldsymbol{W}_{\boldsymbol{p,j}} \right)\approx N_{1}N_{2}\left( \frac{1}{4}l_{j} \right)$$

To calculate the expectation $E\left( \boldsymbol{W}_{\boldsymbol{m,j}}^{\boldsymbol{T}}\boldsymbol{X}\boldsymbol{W}_{\boldsymbol{m}}^{\boldsymbol{T}}\boldsymbol{W}_{\boldsymbol{p,j}} \right)$, we first calculate $E\left( \boldsymbol{W}_{\boldsymbol{m,j}}^{\boldsymbol{T}}\boldsymbol{X}_{\boldsymbol{k}}\boldsymbol{W}_{\boldsymbol{m,k}}^{\boldsymbol{T}}\boldsymbol{W}_{\boldsymbol{p,j}} \right)$ between SNPs *j* and *k* before summing across *k* =1 to *M* loci.

$$E\left( \boldsymbol{W}_{\boldsymbol{m,j}}^{\boldsymbol{T}}\boldsymbol{X}_{\boldsymbol{k}}\boldsymbol{W}_{\boldsymbol{m,k}}^{\boldsymbol{T}}\boldsymbol{W}_{\boldsymbol{p,j}} \right)=N_{1}N_{2}E\left( \hat{r}_{W_{m,j}X_{k}}\hat{r}_{W_{m,k}W_{p,j}} \right)$$

$$=N_{1}N_{2}\left( cov\left( \hat{r}_{W_{m,j}X_{k}},\hat{r}_{W_{m,k}W_{p,j}} \right)+E\left( \hat{r}_{W_{m,j}X_{k}} \right)E\left( \hat{r}_{W_{m,k}W_{p,j}} \right) \right)$$

$$\approx N_{1}N_{2}\left( cov\left( \hat{r}_{W_{m,j}X_{k}},\hat{r}_{W_{m,k}W_{p,j}} \right) \right)$$

Now,

$$cov\left( \hat{r}_{W_{m,j}X_{k}},\hat{r}_{W_{m,k}W_{p,j}} \right)=cov\left( \frac{\sum_{i} W_{m,ij}X_{ik}}{N_{1}},\frac{\sum_{i} W_{m,ik}W_{p,ij}}{N_{2}} \right)$$

$$=\frac{N_{S}}{N_{1}N_{2}}cov(W_{m,j}X_{k},W_{m,k}W_{p,j})$$

$$=\frac{N_{S}}{N_{1}N_{2}}\left[ E\left( W_{m,j}X_{k}W_{m,k}W_{p,j} \right)-E\left( W_{m,j}X_{k} \right)E\left( W_{m,k}W_{p,j} \right) \right]$$

$$=\frac{N_{S}}{N_{1}N_{2}}\left[ E\left( W_{m,j}X_{k}W_{m,k}W_{p,j} \right) \right]$$

$$=\frac{N_{S}}{N_{1}N_{2}}\left[ cov\left( W_{m,j}W_{p,j},{X_{k}W}_{m,k} \right) \right]$$

since $E\left( W_{m,j}X_{k}W_{m,k}W_{p,j} \right)= cov\left( W_{m,j}W_{p,j},{X_{k}W}_{m,k} \right)+E\left( W_{m,j}W_{p,j} \right)E\left( {X_{k}W}_{m,k} \right)= cov\left( W_{m,j}W_{p,j},{X_{k}W}_{m,k} \right)$

$$\therefore E\left( \boldsymbol{W}_{\boldsymbol{m,j}}\boldsymbol{X}_{\boldsymbol{k}}{\boldsymbol{W}_{\boldsymbol{m,k}}\boldsymbol{W}}_{\boldsymbol{p,j}} \right)=N_{1}N_{2}\left( \frac{N_{S}}{N_{1}N_{2}}\left[ cov\left( W_{m,j}W_{p,j},{X_{k}W}_{m,k} \right) \right] \right)$$

Taking the summation over M loci,

$$\sum_{k=1}^{M} E\left( \boldsymbol{W}_{\boldsymbol{m}\boldsymbol{,}\boldsymbol{j}}\boldsymbol{X}_{\boldsymbol{k}}{\boldsymbol{W}_{\boldsymbol{m}\boldsymbol{,}\boldsymbol{k}}\boldsymbol{W}}_{\boldsymbol{p}\boldsymbol{,}\boldsymbol{j}} \right)=N_{1}N_{2}\left( \sum_{k=1}^{M} \frac{N_{S}}{N_{1}N_{2}}\left[ cov\left( W_{m,j}W_{p,j},{X_{k}W}_{m,k} \right) \right] \right)$$

$$=N_{1}N_{2}\left( \frac{N_{S}\sum_{k=1}^{M} cov\left( W_{m,j}W_{p,j},{X_{k}W}_{m,k} \right)}{N_{1}N_{2}} \right)$$

$$\approx0$$

since the number of SNPs in LD with the index variant is small compared to the number of SNPs across the genome that influence the trait.

Therefore:

$$E\left( {\boldsymbol{W}_{\boldsymbol{m,j}}}^{\boldsymbol{T}}\boldsymbol{X}\boldsymbol{W}_{\boldsymbol{m,k}}\boldsymbol{W}_{\boldsymbol{p,j}} \right)\approx0$$

To calculate the expectation $E\left( \boldsymbol{W}_{\boldsymbol{m,j}}^{\boldsymbol{T}}\boldsymbol{X}\boldsymbol{W}_{\boldsymbol{p}}^{\boldsymbol{T}}\boldsymbol{W}_{\boldsymbol{p,j}} \right)$, we first calculate $E\left( \boldsymbol{W}_{\boldsymbol{m,j}}^{\boldsymbol{T}}\boldsymbol{X}_{\boldsymbol{k}}\boldsymbol{W}_{\boldsymbol{p,k}}^{\boldsymbol{T}}\boldsymbol{W}_{\boldsymbol{p,j}} \right)$ between SNPs *j* and *k* before summing across *k* =1 to *M* loci.

$$E\left( \boldsymbol{W}_{\boldsymbol{m,j}}^{\boldsymbol{T}}\boldsymbol{X}_{\boldsymbol{k}}\boldsymbol{W}_{\boldsymbol{p,k}}^{\boldsymbol{T}}\boldsymbol{W}_{\boldsymbol{p,j}} \right)=N_{1}N_{2}E\left( \hat{r}_{W_{m,j}X_{k}}\hat{r}_{W_{p,k}W_{p,j}} \right)$$

$$=N_{1}N_{2}\left( cov\left( \hat{r}_{W_{m,j}X_{k}},\hat{r}_{W_{m,k}W_{p,j}} \right)+E\left( \hat{r}_{W_{m,j}X_{k}} \right)E\left( \hat{r}_{W_{p,k}W_{p,j}} \right) \right)$$

$$\approx N_{1}N_{2}\left( cov\left( \hat{r}_{W_{m,j}X_{k}},\hat{r}_{W_{p,k}W_{p,j}} \right)+\frac{1}{2}r_{jk}^{2} \right)$$

Now,

$$cov\left( \hat{r}_{W_{m,j}X_{k}},\hat{r}_{W_{p,k}W_{p,j}} \right)=cov\left( \frac{\sum_{i} W_{m,ij}X_{ik}}{N_{1}},\frac{\sum_{i} W_{p,ik}W_{p,ij}}{N_{2}} \right)$$

$$=\frac{N_{S}}{N_{1}N_{2}}cov(W_{m,j}X_{k},W_{p,k}W_{p,j})$$

$$=\frac{N_{S}}{N_{1}N_{2}}\left[ E\left( W_{m,j}X_{k}W_{p,k}W_{p,j} \right)-E\left( W_{m,j}X_{k} \right)E\left( W_{p,k}W_{p,j} \right) \right]$$

$$=\frac{N_{S}}{N_{1}N_{2}}\left[ E\left( W_{m,j}X_{k}W_{p,k}W_{p,j} \right)-\frac{1}{2}r_{jk}^{2} \right]$$

$$=\frac{N_{S}}{N_{1}N_{2}}\left[ cov\left( W_{m,j}W_{p,j},{X_{k}W}_{p,k} \right)-\frac{1}{2}r_{jk}^{2} \right]$$

since $E\left( W_{m,j}X_{k}W_{p,k}W_{p,j} \right)= cov\left( W_{m,j}W_{p,j},{X_{k}W}_{p,k} \right)+E\left( W_{m,j}W_{p,j} \right)E\left( {X_{k}W}_{m,k} \right)= cov\left( W_{m,j}W_{p,j},{X_{k}W}_{p,k} \right)$

$$\therefore E\left( \boldsymbol{W}_{\boldsymbol{m,j}}\boldsymbol{X}_{\boldsymbol{k}}{\boldsymbol{W}_{\boldsymbol{p,k}}\boldsymbol{W}}_{\boldsymbol{p,j}} \right)=N_{1}N_{2}\left( \frac{1}{2}r_{jk}^{2}+\frac{N_{S}}{N_{1}N_{2}}\left[ cov\left( W_{m,j}W_{p,j},{X_{k}W}_{p,k} \right)-\frac{1}{2}r_{jk}^{2} \right] \right)$$

Taking the summation over M loci,

$$\sum_{k=1}^{M} E\left( \boldsymbol{W}_{\boldsymbol{m}\boldsymbol{,}\boldsymbol{j}}\boldsymbol{X}_{\boldsymbol{k}}{\boldsymbol{W}_{\boldsymbol{p}\boldsymbol{,}\boldsymbol{k}}\boldsymbol{W}}_{\boldsymbol{p}\boldsymbol{,}\boldsymbol{j}} \right)=N_{1}N_{2}\left( \sum_{k=1}^{M} \frac{1}{2}r_{jk}^{2}+\sum_{k=1}^{M} \frac{N_{S}}{N_{1}N_{2}}\left[ cov\left( W_{m,j}W_{p,j},{X_{k}W}_{m,k} \right) \right] \right)$$

$$=N_{1}N_{2}\left( \frac{1}{2}l_{j}+\frac{N_{S}\sum_{k=1}^{M} cov\left( W_{m,j}W_{p,j},{X_{k}W}_{m,k} \right)}{N_{1}N_{2}} \right)$$

$$\approx N_{1}N_{2}\left( \frac{1}{2}l_{j} \right)$$

since the number of SNPs in LD with the index variant is small compared to the number of SNPs across the genome that influence the trait.

Therefore:

$$E\left( {\boldsymbol{W}_{\boldsymbol{m,j}}}^{\boldsymbol{T}}\boldsymbol{X}\boldsymbol{W}_{\boldsymbol{p}}\boldsymbol{W}_{\boldsymbol{p,j}} \right)\approx N_{1}N_{2}\left( \frac{1}{2}l_{j} \right)$$

To calculate the expectation $E\left( \boldsymbol{W}_{\boldsymbol{m,j}}^{\boldsymbol{T}}\boldsymbol{Z}_{\boldsymbol{m}}\boldsymbol{U}^{\boldsymbol{T}}\boldsymbol{W}_{\boldsymbol{p,j}} \right)$, we first calculate $E\left( \boldsymbol{W}_{\boldsymbol{m,j}}^{\boldsymbol{T}}\boldsymbol{Z}_{\boldsymbol{m,k}}\boldsymbol{U}_{\boldsymbol{k}}^{\boldsymbol{T}}\boldsymbol{W}_{\boldsymbol{p,j}} \right)$ between SNPs *j* and *k* before summing across *k* =1 to *M* loci.

$$E\left( \boldsymbol{W}_{\boldsymbol{m,j}}^{\boldsymbol{T}}\boldsymbol{Z}_{\boldsymbol{m,k}}\boldsymbol{U}_{\boldsymbol{k}}^{\boldsymbol{T}}\boldsymbol{W}_{\boldsymbol{p,j}} \right)=N_{1}N_{2}E\left( \hat{r}_{W_{m,j}Z_{m,k}}\hat{r}_{U_{k}W_{p,j}} \right)$$

$$=N_{1}N_{2}\left( cov\left( \hat{r}_{W_{m,j}Z_{m,k}}\hat{r}_{U_{k}W_{p,j}} \right)+E\left( \hat{r}_{W_{m,j}Z_{m,k}} \right)E\left( \hat{r}_{U_{k}W_{p,j}} \right) \right)$$

$$\approx N_{1}N_{2}\left( cov\left( \hat{r}_{W_{m,j}Z_{m,k}},\hat{r}_{U_{k}W_{p,j}} \right)+\frac{1}{2}r_{jk}^{2} \right)$$

Now,

$$cov\left( \hat{r}_{W_{m,j}Z_{m,k}},\hat{r}_{U_{k}W_{p,j}} \right)=cov\left( \frac{\sum_{i} W_{m,ij}Z_{m,ik}}{N_{1}},\frac{\sum_{i} U_{ik}W_{p,ij}}{N_{2}} \right)$$

$$=\frac{N_{S}}{N_{1}N_{2}}cov(W_{m,j}Z_{m,k},U_{ik}W_{p,ij})$$

$$=\frac{N_{S}}{N_{1}N_{2}}\left[ E\left( W_{m,j}Z_{m,k}U_{k}W_{p,j} \right)-E\left( W_{m,j}Z_{m,k} \right)E\left( U_{k}W_{p,j} \right) \right]$$

$$=\frac{N_{S}}{N_{1}N_{2}}\left[ E\left( W_{m,j}Z_{m,k}U_{k}W_{p,j} \right)-\frac{1}{2}r_{jk}^{2} \right]$$

$$=\frac{N_{S}}{N_{1}N_{2}}\left[ cov\left( W_{m,j}W_{p,j},{Z_{m,k}U}_{k} \right)-\frac{1}{2}r_{jk}^{2} \right]$$

since $E\left( W_{m,j}Z_{m,k}U_{k}W_{p,j} \right)= cov\left( W_{m,j}W_{p,j},{Z_{m,k}U}_{k} \right)+E\left( W_{m,j}W_{p,j} \right)E\left( {Z_{m,k}U}_{k} \right)= cov\left( W_{m,j}W_{p,j},{Z_{m,k}U}_{k} \right)$

$$\therefore E\left( \boldsymbol{W}_{\boldsymbol{m,j}}^{\boldsymbol{T}}\boldsymbol{Z}_{\boldsymbol{m,k}}\boldsymbol{U}_{\boldsymbol{k}}^{\boldsymbol{T}}\boldsymbol{W}_{\boldsymbol{p,j}} \right)=N_{1}N_{2}\left( \frac{1}{2}r_{jk}^{2}+\frac{N_{S}}{N_{1}N_{2}}\left[ cov\left( W_{m,j}W_{p,j},{Z_{m,k}U}_{k} \right)-\frac{1}{2}r_{jk}^{2} \right] \right)$$

Taking the summation over M loci,

$$\sum_{k=1}^{M} E\left( \boldsymbol{W}_{\boldsymbol{m}\boldsymbol{,}\boldsymbol{j}}^{\boldsymbol{T}}\boldsymbol{Z}_{\boldsymbol{m}\boldsymbol{,}\boldsymbol{k}}\boldsymbol{U}_{\boldsymbol{k}}^{\boldsymbol{T}}\boldsymbol{W}_{\boldsymbol{p}\boldsymbol{,}\boldsymbol{j}} \right)=N_{1}N_{2}\left( \sum_{k=1}^{M} \frac{1}{2}r_{jk}^{2}+\sum_{k=1}^{M} \frac{N_{S}}{N_{1}N_{2}}\left[ cov\left( W_{m,j}W_{p,j},{Z_{m,k}U}_{k} \right)-\frac{1}{2}r_{jk}^{2} \right] \right)$$

$$=N_{1}N_{2}\left( \frac{1}{2}l_{j}+\frac{N_{S}\sum_{k=1}^{M} cov\left( W_{m,j}W_{p,j},{X_{k}W}_{m,k} \right)}{N_{1}N_{2}}-\frac{l_{j}}{{2N}_{1}N_{2}} \right)$$

$$\approx N_{1}N_{2}\left( \frac{1}{2}l_{j} \right)$$

since the number of SNPs in LD with the index variant is small compared to the number of SNPs across the genome that influence the trait.

Therefore:

$$E\left( {\boldsymbol{W}_{\boldsymbol{m,j}}}^{\boldsymbol{T}}\boldsymbol{Z}_{\boldsymbol{m}}\boldsymbol{U}^{\boldsymbol{T}}\boldsymbol{W}_{\boldsymbol{p,j}} \right)\approx N_{1}N_{2}\left( \frac{1}{2}l_{j} \right)$$

To calculate the expectation $E\left( \boldsymbol{W}_{\boldsymbol{m,j}}^{\boldsymbol{T}}\boldsymbol{Z}_{\boldsymbol{m}}\boldsymbol{W}_{\boldsymbol{m}}^{\boldsymbol{T}}\boldsymbol{W}_{\boldsymbol{p,j}} \right)$, we first calculate $E\left( \boldsymbol{W}_{\boldsymbol{m,j}}^{\boldsymbol{T}}\boldsymbol{Z}_{\boldsymbol{m,k}}\boldsymbol{W}_{\boldsymbol{m,k}}^{\boldsymbol{T}}\boldsymbol{W}_{\boldsymbol{p,j}} \right)$ between SNPs *j* and *k* before summing across *k* =1 to *M* loci.

$$E\left( \boldsymbol{W}_{\boldsymbol{m,j}}^{\boldsymbol{T}}\boldsymbol{Z}_{\boldsymbol{m,k}}\boldsymbol{W}_{\boldsymbol{m,k}}^{\boldsymbol{T}}\boldsymbol{W}_{\boldsymbol{p,j}} \right)=N_{1}N_{2}E\left( \hat{r}_{W_{m,j}Z_{m,k}}\hat{r}_{W_{m,k}W_{p,j}} \right)$$

$$=N_{1}N_{2}\left( cov\left( \hat{r}_{W_{m,j}Z_{m,k}},\hat{r}_{W_{m,k}W_{p,j}} \right)+E\left( \hat{r}_{W_{m,j}Z_{m,k}} \right)E\left( \hat{r}_{W_{m,k}W_{p,j}} \right) \right)$$

$$\approx N_{1}N_{2}\left( cov\left( \hat{r}_{W_{m,j}Z_{m,k}},\hat{r}_{W_{m,k}W_{p,j}} \right) \right)$$

Now,

$$cov\left( \hat{r}_{W_{m,j}Z_{m,k}},\hat{r}_{W_{m,k}W_{p,j}} \right)=cov\left( \frac{\sum_{i} W_{m,ij}Z_{m,ik}}{N_{1}},\frac{\sum_{i} W_{m,ik}W_{p,ij}}{N_{2}} \right)$$

$$=\frac{N_{S}}{N_{1}N_{2}}cov(W_{m,j}Z_{m,k},W_{m,k}W_{p,j})$$

$$=\frac{N_{S}}{N_{1}N_{2}}\left[ E\left( W_{m,j}Z_{m,k}W_{m,k}W_{p,j} \right)-E\left( W_{m,j}Z_{m,k} \right)E\left( W_{m,k}W_{p,j} \right) \right]$$

$$=\frac{N_{S}}{N_{1}N_{2}}\left[ E\left( W_{m,j}Z_{m,k}W_{m,k}W_{p,j} \right) \right]$$

$$=\frac{N_{S}}{N_{1}N_{2}}\left[ cov\left( W_{m,j}W_{p,j},{Z_{m,k}W}_{m,k} \right) \right]$$

since $E\left( W_{m,j}Z_{m,k}W_{m,k}W_{p,j} \right)= cov\left( W_{m,j}W_{p,j},{Z_{m,k}W}_{m,k} \right)+E\left( W_{m,j}W_{p,j} \right)E\left( {Z_{m,k}W}_{m,k} \right)= cov\left( W_{m,j}W_{p,j},{Z_{m,k}W}_{m,k} \right)$

$$\therefore E\left( \boldsymbol{W}_{\boldsymbol{m,j}}^{\boldsymbol{T}}\boldsymbol{Z}_{\boldsymbol{m,k}}\boldsymbol{W}_{\boldsymbol{m,k}}^{\boldsymbol{T}}\boldsymbol{W}_{\boldsymbol{p,j}} \right)=N_{1}N_{2}\left( \frac{N_{S}}{N_{1}N_{2}}\left[ cov\left( W_{m,j}W_{p,j},{Z_{m,k}W}_{m,k} \right) \right] \right)$$

Taking the summation over M loci,

$$\sum_{k=1}^{M} E\left( \boldsymbol{W}_{\boldsymbol{m}\boldsymbol{,}\boldsymbol{j}}^{\boldsymbol{T}}\boldsymbol{Z}_{\boldsymbol{m}\boldsymbol{,}\boldsymbol{k}}\boldsymbol{W}_{\boldsymbol{m}\boldsymbol{,}\boldsymbol{k}}^{\boldsymbol{T}}\boldsymbol{W}_{\boldsymbol{p}\boldsymbol{,}\boldsymbol{j}} \right)=N_{1}N_{2}\left( \sum_{k=1}^{M} \frac{N_{S}}{N_{1}N_{2}}\left[ cov\left( W_{m,j}W_{p,j},{Z_{m,k}W}_{m,k} \right) \right] \right)$$

$$=N_{1}N_{2}\left( \frac{N_{S}\sum_{k=1}^{M} cov\left( W_{m,j}W_{p,j},{Z_{m,k}W}_{m,k} \right)}{N_{1}N_{2}} \right)$$

$$\approx0$$

since the number of SNPs in LD with the index variant is small compared to the number of SNPs across the genome that influence the trait.

Therefore:

$$E\left( \boldsymbol{W}_{\boldsymbol{m,j}}^{\boldsymbol{T}}\boldsymbol{Z}_{\boldsymbol{m}}\boldsymbol{W}_{\boldsymbol{m}}^{\boldsymbol{T}}\boldsymbol{W}_{\boldsymbol{p,j}} \right)\approx0$$

To calculate the expectation $E\left( \boldsymbol{W}_{\boldsymbol{m,j}}^{\boldsymbol{T}}\boldsymbol{Z}_{\boldsymbol{m}}\boldsymbol{W}_{\boldsymbol{p}}^{\boldsymbol{T}}\boldsymbol{W}_{\boldsymbol{p,j}} \right)$, we first calculate $E\left( \boldsymbol{W}_{\boldsymbol{m,j}}^{\boldsymbol{T}}\boldsymbol{Z}_{\boldsymbol{m,k}}\boldsymbol{W}_{\boldsymbol{p,k}}^{\boldsymbol{T}}\boldsymbol{W}_{\boldsymbol{p,j}} \right)$ between SNPs *j* and *k* before summing across *k* =1 to *M* loci.

$$E\left( \boldsymbol{W}_{\boldsymbol{m,j}}^{\boldsymbol{T}}\boldsymbol{Z}_{\boldsymbol{m,k}}\boldsymbol{W}_{\boldsymbol{p,k}}^{\boldsymbol{T}}\boldsymbol{W}_{\boldsymbol{p,j}} \right)=N_{1}N_{2}E\left( \hat{r}_{W_{m,j}Z_{m,k}}\hat{r}_{W_{p,k}W_{p,j}} \right)$$

$$=N_{1}N_{2}\left( cov\left( \hat{r}_{W_{m,j}Z_{m,k}},\hat{r}_{W_{p,k}W_{p,j}} \right)+E\left( \hat{r}_{W_{m,j}Z_{m,k}} \right)E\left( \hat{r}_{W_{p,k}W_{p,j}} \right) \right)$$

$$\approx N_{1}N_{2}\left( cov\left( \hat{r}_{W_{m,j}Z_{m,k}},\hat{r}_{W_{p,k}W_{p,j}} \right)+r_{jk}^{2} \right)$$

Now,

$$cov\left( \hat{r}_{W_{m,j}Z_{m,k}},\hat{r}_{W_{p,k}W_{p,j}} \right)=cov\left( \frac{\sum_{i} W_{m,ij}Z_{m,ik}}{N_{1}},\frac{\sum_{i} W_{p,ik}W_{p,ij}}{N_{2}} \right)$$

$$=\frac{N_{S}}{N_{1}N_{2}}cov(W_{m,j}Z_{m,k},W_{p,k}W_{p,j})$$

$$=\frac{N_{S}}{N_{1}N_{2}}\left[ E\left( W_{m,j}Z_{m,k},W_{p,k}W_{p,j} \right)-E\left( W_{m,j}Z_{m,k} \right)E\left( W_{p,k}W_{p,j} \right) \right]$$

$$=\frac{N_{S}}{N_{1}N_{2}}\left[ E\left( W_{m,j}Z_{m,k},W_{p,k}W_{p,j} \right)-r_{jk}^{2} \right]$$

$$=\frac{N_{S}}{N_{1}N_{2}}\left[ cov\left( W_{m,j}W_{p,j},{Z_{m,k}W}_{p,k} \right)-r_{jk}^{2} \right]$$

since $E\left( W_{m,j}Z_{m,k}W_{p,k}W_{p,j} \right)= cov\left( W_{m,j}W_{p,j},{Z_{m,k}W}_{p,k} \right)+E\left( W_{m,j}W_{p,j} \right)E\left( {Z_{m,k}W}_{p,k} \right)= cov\left( W_{m,j}W_{p,j},{Z_{m,k}W}_{p,k} \right)$

$$\therefore E\left( \boldsymbol{W}_{\boldsymbol{m,j}}^{\boldsymbol{T}}\boldsymbol{Z}_{\boldsymbol{m,k}}\boldsymbol{W}_{\boldsymbol{p,k}}^{\boldsymbol{T}}\boldsymbol{W}_{\boldsymbol{p,j}} \right)=N_{1}N_{2}\left( r_{jk}^{2}+\frac{N_{S}}{N_{1}N_{2}}\left[ cov\left( W_{m,j}W_{p,j},{Z_{m,k}W}_{p,k} \right)-r_{jk}^{2} \right] \right)$$

Taking the summation over M loci,

$$\sum_{k=1}^{M} E\left( \boldsymbol{W}_{\boldsymbol{m}\boldsymbol{,}\boldsymbol{j}}^{\boldsymbol{T}}\boldsymbol{Z}_{\boldsymbol{m}\boldsymbol{,}\boldsymbol{k}}\boldsymbol{W}_{\boldsymbol{p}\boldsymbol{,}\boldsymbol{k}}^{\boldsymbol{T}}\boldsymbol{W}_{\boldsymbol{p}\boldsymbol{,}\boldsymbol{j}} \right)=N_{1}N_{2}\left( \sum_{k=1}^{M} r_{jk}^{2}+\sum_{k=1}^{M} \frac{N_{S}}{N_{1}N_{2}}\left[ cov\left( W_{m,j}W_{p,j},{Z_{m,k}W}_{p,k} \right)-r_{jk}^{2} \right] \right)$$

$$=N_{1}N_{2}\left( l_{j}+\frac{N_{S}\sum_{k=1}^{M} cov\left( W_{m,j}W_{p,j},{Z_{m,k}W}_{p,k} \right)}{N_{1}N_{2}}-\frac{l_{j}}{N_{1}N_{2}} \right)$$

$$\approx N_{1}N_{2}\left( l_{j} \right)$$

since the number of SNPs in LD with the index variant is small compared to the number of SNPs across the genome that influence the trait.

Therefore:

$$E\left( \boldsymbol{W}_{\boldsymbol{m,j}}^{\boldsymbol{T}}\boldsymbol{Z}_{\boldsymbol{m}}\boldsymbol{W}_{\boldsymbol{p}}^{\boldsymbol{T}}\boldsymbol{W}_{\boldsymbol{p,j}} \right)\approx N_{1}N_{2}\left( l_{j} \right)$$

To calculate the expectation $E\left( \boldsymbol{W}_{\boldsymbol{m,j}}^{\boldsymbol{T}}\boldsymbol{Z}_{\boldsymbol{p}}\boldsymbol{U}^{\boldsymbol{T}}\boldsymbol{W}_{\boldsymbol{p,j}} \right)$, we first calculate $E\left( \boldsymbol{W}_{\boldsymbol{m,j}}^{\boldsymbol{T}}\boldsymbol{Z}_{\boldsymbol{p,k}}\boldsymbol{U}_{\boldsymbol{k}}^{\boldsymbol{T}}\boldsymbol{W}_{\boldsymbol{p,j}} \right)$ between SNPs *j* and *k* before summing across *k* =1 to *M* loci.

$$E\left( \boldsymbol{W}_{\boldsymbol{m,j}}^{\boldsymbol{T}}\boldsymbol{Z}_{\boldsymbol{p,k}}\boldsymbol{U}_{\boldsymbol{k}}^{\boldsymbol{T}}\boldsymbol{W}_{\boldsymbol{p,j}} \right)=N_{1}N_{2}E\left( \hat{r}_{W_{m,j}Z_{p,k}}\hat{r}_{U_{k}W_{p,j}} \right)$$

$$=N_{1}N_{2}\left( cov\left( \hat{r}_{W_{m,j}Z_{p,k}},\hat{r}_{U_{k}W_{p,j}} \right)+E\left( \hat{r}_{W_{m,j}Z_{p,k}} \right)E\left( \hat{r}_{U_{k}W_{p,j}} \right) \right)$$

$$\approx N_{1}N_{2}\left( cov\left( \hat{r}_{W_{m,j}Z_{p,k}},\hat{r}_{U_{k}W_{p,j}} \right) \right)$$

Now,

$$cov\left( \hat{r}_{W_{m,j}Z_{p,k}},\hat{r}_{U_{k}W_{p,j}} \right)=cov\left( \frac{\sum_{i} W_{m,ij}Z_{p,ik}}{N_{1}},\frac{\sum_{i} U_{ik}W_{p,ij}}{N_{2}} \right)$$

$$=\frac{N_{S}}{N_{1}N_{2}}cov(W_{m,j}Z_{p,k},U_{k}W_{p,j})$$

$$=\frac{N_{S}}{N_{1}N_{2}}\left[ E\left( W_{m,j}Z_{p,k}U_{k}W_{p,j} \right)-E\left( W_{m,j}Z_{p,k} \right)E\left( U_{k}W_{p,j} \right) \right]$$

$$=\frac{N_{S}}{N_{1}N_{2}}\left[ E\left( W_{m,j}Z_{p,k}U_{k}W_{p,j} \right) \right]$$

$$=\frac{N_{S}}{N_{1}N_{2}}\left[ cov\left( W_{m,j}W_{p,j},{Z_{p,k}U}_{k} \right) \right]$$

since $E\left( W_{m,j}Z_{p,k}U_{k}W_{p,j} \right)= cov\left( W_{m,j}W_{p,j},{Z_{p,k}U}_{k} \right)+E\left( W_{m,j}W_{p,j} \right)E\left( {Z_{p,k}U}_{k} \right)= cov\left( W_{m,j}W_{p,j},{Z_{p,k}U}_{k} \right)$

$$\therefore E\left( \boldsymbol{W}_{\boldsymbol{m,j}}^{\boldsymbol{T}}\boldsymbol{Z}_{\boldsymbol{p,k}}\boldsymbol{U}_{\boldsymbol{k}}^{\boldsymbol{T}}\boldsymbol{W}_{\boldsymbol{p,j}} \right)=N_{1}N_{2}\left( \frac{N_{S}}{N_{1}N_{2}}\left[ cov\left( W_{m,j}W_{p,j},{Z_{p,k}U}_{k} \right) \right] \right)$$

Taking the summation over M loci,

$$\sum_{k=1}^{M} E\left( \boldsymbol{W}_{\boldsymbol{m}\boldsymbol{,}\boldsymbol{j}}^{\boldsymbol{T}}\boldsymbol{Z}_{\boldsymbol{p}\boldsymbol{,}\boldsymbol{k}}\boldsymbol{U}_{\boldsymbol{k}}^{\boldsymbol{T}}\boldsymbol{W}_{\boldsymbol{p}\boldsymbol{,}\boldsymbol{j}} \right)=N_{1}N_{2}\left( \sum_{k=1}^{M} \frac{N_{S}}{N_{1}N_{2}}\left[ cov\left( W_{m,j}W_{p,j},{Z_{p,k}U}_{k} \right) \right] \right)$$

$$=N_{1}N_{2}\left( \frac{N_{S}\sum_{k=1}^{M} cov\left( W_{m,j}W_{p,j},{Z_{p,k}U}_{k} \right)}{N_{1}N_{2}} \right)$$

$$\approx0$$

since the number of SNPs in LD with the index variant is small compared to the number of SNPs across the genome that influence the trait.

Therefore:

$$E\left( \boldsymbol{W}_{\boldsymbol{m,j}}^{\boldsymbol{T}}\boldsymbol{Z}_{\boldsymbol{p}}\boldsymbol{U}^{\boldsymbol{T}}\boldsymbol{W}_{\boldsymbol{p,j}} \right)\approx0$$

To calculate the expectation $E\left( \boldsymbol{W}_{\boldsymbol{m,j}}^{\boldsymbol{T}}\boldsymbol{Z}_{\boldsymbol{p}}\boldsymbol{W}_{\boldsymbol{m}}^{\boldsymbol{T}}\boldsymbol{W}_{\boldsymbol{p,j}} \right)$, we first calculate $E\left( \boldsymbol{W}_{\boldsymbol{m,j}}^{\boldsymbol{T}}\boldsymbol{Z}_{\boldsymbol{p,k}}\boldsymbol{W}_{\boldsymbol{m,k}}^{\boldsymbol{T}}\boldsymbol{W}_{\boldsymbol{p,j}} \right)$ between SNPs *j* and *k* before summing across *k* =1 to *M* loci.

$$E\left( \boldsymbol{W}_{\boldsymbol{m,j}}^{\boldsymbol{T}}\boldsymbol{Z}_{\boldsymbol{p,k}}\boldsymbol{W}_{\boldsymbol{m,k}}^{\boldsymbol{T}}\boldsymbol{W}_{\boldsymbol{p,j}} \right)=N_{1}N_{2}E\left( \hat{r}_{W_{m,j}Z_{p,k}}\hat{r}_{W_{m,k}W_{p,j}} \right)$$

$$=N_{1}N_{2}\left( cov\left( \hat{r}_{W_{m,j}Z_{p,k}},\hat{r}_{W_{m,k}W_{p,j}} \right)+E\left( \hat{r}_{W_{m,j}Z_{p,k}} \right)E\left( \hat{r}_{W_{m,k}W_{p,j}} \right) \right)$$

$$\approx N_{1}N_{2}\left( cov\left( \hat{r}_{W_{m,j}Z_{p,k}},\hat{r}_{W_{m,k}W_{p,j}} \right) \right)$$

Now,

$$cov\left( \hat{r}_{W_{m,j}Z_{p,k}},\hat{r}_{W_{m,k}W_{p,j}} \right)=cov\left( \frac{\sum_{i} W_{m,ij}Z_{p,ik}}{N_{1}},\frac{\sum_{i} W_{m,ik}W_{p,ij}}{N_{2}} \right)$$

$$=\frac{N_{S}}{N_{1}N_{2}}cov(W_{m,j}Z_{p,k},W_{m,k}W_{p,j})$$

$$=\frac{N_{S}}{N_{1}N_{2}}\left[ E\left( W_{m,j}Z_{p,k}W_{m,k}W_{p,j} \right)-E\left( W_{m,j}Z_{p,k} \right)E\left( W_{m,k}W_{p,j} \right) \right]$$

$$=\frac{N_{S}}{N_{1}N_{2}}\left[ E\left( W_{m,j}Z_{p,k}W_{m,k}W_{p,j} \right) \right]$$

$$=\frac{N_{S}}{N_{1}N_{2}}\left[ cov\left( W_{m,j}W_{p,j},{Z_{p,k}W}_{m,k} \right) \right]$$

since $E\left( W_{m,j}Z_{p,k}W_{m,k}W_{p,j} \right)= cov\left( W_{m,j}W_{p,j},{Z_{p,k}W}_{m,k} \right)+E\left( W_{m,j}W_{p,j} \right)E\left( {Z_{p,k}W}_{m,k} \right)= cov\left( W_{m,j}W_{p,j},{Z_{p,k}W}_{m,k} \right)$

$$\therefore E\left( \boldsymbol{W}_{\boldsymbol{m,j}}^{\boldsymbol{T}}\boldsymbol{Z}_{\boldsymbol{p,k}}\boldsymbol{W}_{\boldsymbol{m,k}}^{\boldsymbol{T}}\boldsymbol{W}_{\boldsymbol{p,j}} \right)=N_{1}N_{2}\left( \frac{N_{S}}{N_{1}N_{2}}\left[ cov\left( W_{m,j}W_{p,j},{Z_{p,k}W}_{m,k} \right) \right] \right)$$

Taking the summation over M loci,

$$\sum_{k=1}^{M} E\left( \boldsymbol{W}_{\boldsymbol{m}\boldsymbol{,}\boldsymbol{j}}^{\boldsymbol{T}}\boldsymbol{Z}_{\boldsymbol{p}\boldsymbol{,}\boldsymbol{k}}\boldsymbol{W}_{\boldsymbol{m}\boldsymbol{,}\boldsymbol{k}}^{\boldsymbol{T}}\boldsymbol{W}_{\boldsymbol{p}\boldsymbol{,}\boldsymbol{j}} \right)=N_{1}N_{2}\left( \sum_{k=1}^{M} \frac{N_{S}}{N_{1}N_{2}}\left[ cov\left( W_{m,j}W_{p,j},{Z_{p,k}W}_{m,k} \right) \right] \right)$$

$$=N_{1}N_{2}\left( \frac{N_{S}\sum_{k=1}^{M} cov\left( W_{m,j}W_{p,j},{Z_{p,k}W}_{m,k} \right)}{N_{1}N_{2}} \right)$$

$$\approx0$$

since the number of SNPs in LD with the index variant is small compared to the number of SNPs across the genome that influence the trait.

Therefore:

$$E\left( \boldsymbol{W}_{\boldsymbol{m,j}}^{\boldsymbol{T}}\boldsymbol{Z}_{\boldsymbol{p}}\boldsymbol{W}_{\boldsymbol{m}}^{\boldsymbol{T}}\boldsymbol{W}_{\boldsymbol{p,j}} \right)\approx0$$

To calculate the expectation $E\left( \boldsymbol{W}_{\boldsymbol{m,j}}^{\boldsymbol{T}}\boldsymbol{Z}_{\boldsymbol{p}}\boldsymbol{W}_{\boldsymbol{p}}^{\boldsymbol{T}}\boldsymbol{W}_{\boldsymbol{p,j}} \right)$, we first calculate $E\left( \boldsymbol{W}_{\boldsymbol{m,j}}^{\boldsymbol{T}}\boldsymbol{Z}_{\boldsymbol{p,k}}\boldsymbol{W}_{\boldsymbol{p,k}}^{\boldsymbol{T}}\boldsymbol{W}_{\boldsymbol{p,j}} \right)$ between SNPs *j* and *k* before summing across *k* =1 to *M* loci.

$$E\left( \boldsymbol{W}_{\boldsymbol{m,j}}^{\boldsymbol{T}}\boldsymbol{Z}_{\boldsymbol{p,k}}\boldsymbol{W}_{\boldsymbol{p,k}}^{\boldsymbol{T}}\boldsymbol{W}_{\boldsymbol{p,j}} \right)=N_{1}N_{2}E\left( \hat{r}_{W_{m,j}Z_{p,k}}\hat{r}_{W_{p,k}W_{p,j}} \right)$$

$$=N_{1}N_{2}\left( cov\left( \hat{r}_{W_{m,j}Z_{p,k}},\hat{r}_{W_{p,k}W_{p,j}} \right)+E\left( \hat{r}_{W_{m,j}Z_{p,k}} \right)E\left( \hat{r}_{W_{p,k}W_{p,j}} \right) \right)$$

$$\approx N_{1}N_{2}\left( cov\left( \hat{r}_{W_{m,j}Z_{p,k}},\hat{r}_{W_{p,k}W_{p,j}} \right) \right)$$

Now,

$$cov\left( \hat{r}_{W_{m,j}Z_{p,k}},\hat{r}_{W_{p,k}W_{p,j}} \right)=cov\left( \frac{\sum_{i} W_{m,ij}Z_{p,ik}}{N_{1}},\frac{\sum_{i} W_{p,ik}W_{p,ij}}{N_{2}} \right)$$

$$=\frac{N_{S}}{N_{1}N_{2}}cov(W_{m,j}Z_{p,k},W_{p,k}W_{p,j})$$

$$=\frac{N_{S}}{N_{1}N_{2}}\left[ E\left( W_{m,j}Z_{p,k}W_{p,k}W_{p,j} \right)-E\left( W_{m,j}Z_{p,k} \right)E\left( W_{p,k}W_{p,j} \right) \right]$$

$$=\frac{N_{S}}{N_{1}N_{2}}\left[ E\left( W_{m,j}Z_{p,k}W_{p,k}W_{p,j} \right) \right]$$

$$=\frac{N_{S}}{N_{1}N_{2}}\left[ cov\left( W_{m,j}W_{p,j},{Z_{p,k}W}_{m,k} \right) \right]$$

since $E\left( W_{m,j}Z_{p,k}W_{p,k}W_{p,j} \right)= cov\left( W_{m,j}W_{p,j},{Z_{p,k}W}_{m,k} \right)+E\left( W_{m,j}W_{p,j} \right)E\left( {Z_{p,k}W}_{m,k} \right)= cov\left( W_{m,j}W_{p,j},{Z_{p,k}W}_{m,k} \right)$

$$\therefore E\left( \boldsymbol{W}_{\boldsymbol{m,j}}^{\boldsymbol{T}}\boldsymbol{Z}_{\boldsymbol{p,k}}\boldsymbol{W}_{\boldsymbol{p,k}}^{\boldsymbol{T}}\boldsymbol{W}_{\boldsymbol{p,j}} \right)=N_{1}N_{2}\left( \frac{N_{S}}{N_{1}N_{2}}\left[ cov\left( W_{m,j}W_{p,j},{Z_{p,k}W}_{m,k} \right) \right] \right)$$

Taking the summation over M loci,

$$\sum_{k=1}^{M} E\left( \boldsymbol{W}_{\boldsymbol{m}\boldsymbol{,}\boldsymbol{j}}^{\boldsymbol{T}}\boldsymbol{Z}_{\boldsymbol{p}\boldsymbol{,}\boldsymbol{k}}\boldsymbol{W}_{\boldsymbol{p}\boldsymbol{,}\boldsymbol{k}}^{\boldsymbol{T}}\boldsymbol{W}_{\boldsymbol{p}\boldsymbol{,}\boldsymbol{j}} \right)=N_{1}N_{2}\left( \sum_{k=1}^{M} \frac{N_{S}}{N_{1}N_{2}}\left[ cov\left( W_{m,j}W_{p,j},{Z_{p,k}W}_{m,k} \right) \right] \right)$$

$$=N_{1}N_{2}\left( \frac{N_{S}\sum_{k=1}^{M} cov\left( W_{m,j}W_{p,j},{Z_{p,k}W}_{m,k} \right)}{N_{1}N_{2}} \right)$$

$$\approx0$$

since the number of SNPs in LD with the index variant is small compared to the number of SNPs across the genome that influence the trait.

Therefore:

$$E\left( \boldsymbol{W}_{\boldsymbol{m,j}}^{\boldsymbol{T}}\boldsymbol{Z}_{\boldsymbol{p}}\boldsymbol{W}_{\boldsymbol{p}}^{\boldsymbol{T}}\boldsymbol{W}_{\boldsymbol{p,j}} \right)\approx0$$

### S12. Genotyped mothers (fathers) who report their own phenotype and their offspring’s phenotype: Estimates of the genetic covariance from bivariate LD score regression analysis of marginal GWAS are also biased in the presence of direct and indirect genetic effects

We assume a trait influenced by both direct additive genetic effects, indirect maternal effects, and indirect paternal genetic effects. We assume that two GWAS have been performed- GWAS 1 where the offspring’s trait ($\boldsymbol{y}_{\boldsymbol{1}}$) has been regressed on their own genotype, and GWAS 2, where the offspring’s trait ($\boldsymbol{y}_{\boldsymbol{2}}$) has been regressed on their mother’s genotype. The genotyped individual in the first GWAS, may or may not be the genotyped individual in the second GWAS. We assume the following underlying random effects models in the population:

$$\boldsymbol{y}_{\boldsymbol{1}}=\boldsymbol{X\beta}+\boldsymbol{Z}_{\boldsymbol{m}}\boldsymbol{\gamma}_{\boldsymbol{m}}+\boldsymbol{Z}_{\boldsymbol{p}}\boldsymbol{\gamma}_{\boldsymbol{p}}+\boldsymbol{\delta}$$

$$\boldsymbol{y}_{\boldsymbol{2}}=\boldsymbol{U\beta}+\boldsymbol{W}_{\boldsymbol{m}}\boldsymbol{\gamma}_{\boldsymbol{m}}+\boldsymbol{W}_{\boldsymbol{p}}\boldsymbol{\gamma}_{\boldsymbol{p}}+\boldsymbol{\varepsilon}$$

where

**y_1_** is an N_1_ x 1 matrix of standardized phenotypes where N_1_ is the number of unrelated individuals in GWAS 1 (e.g. A GWAS of own trait on own genotype)

**y_2_** is an N_2_ x 1 matrix of standardized phenotypes where N_2_ is the number of unrelated individuals in GWAS 2 (e.g. A GWAS of offspring trait on maternal genotype)

**X** is an N_1_ x M matrix of genotypes in individuals that have been standardized to mean zero and variance one, where M is the complete set of genetic variation across the genome influencing the trait (The **X** matrix is the matrix of genotypes in the GWAS where own trait is regressed on own genotype)

**U** is an N_2_ x M matrix of genotypes that have been standardized to mean zero and variance one, where M is the complete set of genetic variation across the genome influencing the offspring’s trait in sample 2 (The **U** matrix is the matrix of (latent) offspring genotypes in the second GWAS where offspring trait is regressed on maternal genotype)

$\boldsymbol{\beta}$ is an M x 1 column vector of per-standardized direct additive genotype effect sizes

**Z_m_** is an N_1_ x M matrix of (latent) genotypes of individual’s mothers in GWAS 1 that have been standardized to mean zero and variance one, where M is the complete set of genetic variation across the genome influencing the trait (The **Z_m_** matrix is the matrix of latent maternal genotypes in the first GWAS where own trait is regressed on own genotype)

**Z_p_** is an N_1_ x M matrix of (latent) genotypes of individual’s fathers in GWAS 1 that have been standardized to mean zero and variance one, where M is the complete set of genetic variation across the genome influencing the trait (The **Z_p_** matrix is the matrix of latent paternal genotypes in the first GWAS where own trait is regressed on own genotype)

**W_m_** is an N_2_ x M matrix of individual’s genotypes that influences the trait in their offspring and have been standardized to mean zero and variance one, where M is the complete set of genetic variation across the genome influencing the trait (The **W_m_** matrix is the matrix of maternal genotypes in the second GWAS where offspring trait is regressed on maternal genotype)

**W_p_** is an N_2_ x M matrix of (latent) paternal genotypes that influences the trait in their offspring and have been standardized to mean zero and variance one, where M is the complete set of genetic variation across the genome influencing the trait (The **W_p_** matrix is the matrix of latent paternal genotypes in the second GWAS where offspring trait is regressed on maternal genotype)

$\boldsymbol{\gamma}_{\boldsymbol{m}}$ is an M x 1 column vector of per-standardized indirect maternal additive genotype effect sizes

$\boldsymbol{\gamma}_{\boldsymbol{p}}$ is an M x 1 column vector of per-standardized indirect paternal additive genotype effect sizes

$\boldsymbol{\delta}$ is an N_1_ x 1 column vector of errors representing environmental and non-additive genetic effects in the first GWAS

$\boldsymbol{\varepsilon}$ is an N_2_ x 1 column vector of errors representing environmental and non-additive genetic effects in the second GWAS

N_1_ and N_2_ refer to the number of individuals present in GWAS 1 (regression of own trait on own genotype) and GWAS 2 (regression of offspring trait on maternal genotype). N_S_ quantifies the number of genotyped individuals in the first and second GWAS. At the extremes, the two GWAS may consist of completely independent sets of individuals, in which case **X** and **W_m_** represent completely independent matrices. Conversely, the individuals may be entirely overlapping in which the genotyped individuals in the first GWAS also report their offspring’s trait in the second GWAS and the matrices **X** and **W_m_** are the same.

The variance of the random effects is given by:

$$cov[\left( \boldsymbol{\beta},\boldsymbol{\gamma}_{\boldsymbol{m}},\boldsymbol{\gamma}_{\boldsymbol{p}} \right)]=\frac{1}{M}\left( \begin{matrix} h_{d}^{2}\boldsymbol{I}_{\boldsymbol{M}} & \rho_{g,dm}\boldsymbol{I}_{\boldsymbol{M}} & \rho_{g,dp}\boldsymbol{I}_{\boldsymbol{M}} \\ \rho_{g,dm}\boldsymbol{I}_{\boldsymbol{M}} & h_{m}^{2}\boldsymbol{I}_{\boldsymbol{M}} & \rho_{g,mp}\boldsymbol{I}_{\boldsymbol{M}} \\ \rho_{g,dp}\boldsymbol{I}_{\boldsymbol{M}} & \rho_{g,mp}\boldsymbol{I}_{\boldsymbol{M}} & h_{p}^{2}\boldsymbol{I}_{\boldsymbol{M}} \end{matrix} \right)$$

$$cov[\left( \boldsymbol{\delta},\boldsymbol{\varepsilon} \right)]=\left( \begin{matrix} {(1-h_{d}^{2}-h_{m}^{2}-h_{p}^{2}-\rho_{g,dm}-\rho_{g,dp})\mathbf{I}}_{N_{1}} & \rho_{e}\mathbf{O} \\ \rho_{e}\mathbf{O}^{T} & {(1-h_{d}^{2}-h_{m}^{2}-h_{p}^{2}-\rho_{g,dm}-\rho_{g,dp})\mathbf{I}}_{N_{2}} \end{matrix} \right)$$

where **I_k_** is an identity matrix of rank k,$\mathbf{O}$ is a N_1_ x N_2_ overlap matrix where the elements *O_ij_* are 1 if individual *i* in GWAS one is the same individual as *j* in GWAS two and zero otherwise, $h_{d}^{2}$ is the proportion of variance due to direct genetic effects, $h_{m}^{2}$ is the proportion of variance due to indirect maternal genetic effects, , $h_{p}^{2}$ is the proportion of variance due to indirect paternal genetic effects, $\rho_{g,dm}$ is the covariance between direct and indirect maternal genetic effects, $\rho_{g,dp}$ is the covariance between direct and indirect paternal genetic effects, and $\rho_{g,mp}$ is the covariance between indirect maternal and paternal genetic effects.

The linear regression Z scores for own phenotype **y_1_** regressed on own genotype SNP **X_j_** is:

$$z_{1j}=\frac{\boldsymbol{X}_{\boldsymbol{j}}^{\boldsymbol{T}}\boldsymbol{y}_{\boldsymbol{1}}}{\sqrt{N_{1}}}$$

Likewise, the linear regression Z scores for offspring phenotype **y_2_** regressed on maternal genotype SNP **W_m,j_** is:

$$z_{2j}=\frac{\boldsymbol{W}_{\boldsymbol{m,j}}^{\boldsymbol{T}}\boldsymbol{y}_{\boldsymbol{2}}}{\sqrt{N_{2}}}$$

We are interested in calculating the expectation of the cross product of Z scores calculated in N_1_ individuals where own phenotype has been regressed on own genotype, and N_2_ mothers who have had their offspring’s trait regressed on maternal genotype. We assume that N_S_ genotyped mothers contribute to both GWAS:

$$E(z_{1j}z_{2j})=E(E{(z}_{1j}z_{2j}|\boldsymbol{X,U,}\boldsymbol{Z}_{\boldsymbol{m}}\boldsymbol{,}\boldsymbol{Z}_{\boldsymbol{p}}\boldsymbol{,}\boldsymbol{W}_{\boldsymbol{m}}\boldsymbol{,}\boldsymbol{W}_{\boldsymbol{p}}))$$

$$=E\left( E\left( \frac{\boldsymbol{X}_{\boldsymbol{j}}^{\boldsymbol{T}}\boldsymbol{y}_{\boldsymbol{1}}}{\sqrt{N_{1}}}\frac{\boldsymbol{W}_{\boldsymbol{m,j}}^{\boldsymbol{T}}\boldsymbol{y}_{\boldsymbol{2}}}{\sqrt{N_{2}}} | \boldsymbol{X,U,}\boldsymbol{Z}_{\boldsymbol{m}}\boldsymbol{,}\boldsymbol{Z}_{\boldsymbol{p}}\boldsymbol{,}\boldsymbol{W}_{\boldsymbol{m}}\boldsymbol{,}\boldsymbol{W}_{\boldsymbol{p}} \right) \right)$$

$$=\frac{1}{\sqrt{N_{1}N_{2}}}E\left( E\left( \boldsymbol{X}_{\boldsymbol{j}}^{\boldsymbol{T}}\boldsymbol{y}_{\boldsymbol{1}}{\boldsymbol{y}_{\boldsymbol{2}}^{\boldsymbol{T}}\boldsymbol{W}}_{\boldsymbol{m,j}} | \boldsymbol{X,U,}\boldsymbol{Z}_{\boldsymbol{m}}\boldsymbol{,}\boldsymbol{Z}_{\boldsymbol{p}}\boldsymbol{,}\boldsymbol{W}_{\boldsymbol{m}}\boldsymbol{,}\boldsymbol{W}_{\boldsymbol{p}} \right) \right)$$

$$=\frac{1}{\sqrt{N_{1}N_{2}}}E\left( E\left( \boldsymbol{X}_{\boldsymbol{j}}^{\boldsymbol{T}}(\boldsymbol{X\beta}+\boldsymbol{Z}_{\boldsymbol{m}}\boldsymbol{\gamma}_{\boldsymbol{m}}+\boldsymbol{Z}_{\boldsymbol{p}}\boldsymbol{\gamma}_{\boldsymbol{p}}+\boldsymbol{\delta}){{(\boldsymbol{U\beta}+\boldsymbol{W}_{\boldsymbol{m}}\boldsymbol{\gamma}_{\boldsymbol{m}}+\boldsymbol{W}_{\boldsymbol{p}}\boldsymbol{\gamma}_{\boldsymbol{p}}+\boldsymbol{\varepsilon})}^{T}\boldsymbol{W}}_{\boldsymbol{m,j}} | \boldsymbol{X,U,}\boldsymbol{Z}_{\boldsymbol{m}}\boldsymbol{,}\boldsymbol{Z}_{\boldsymbol{p}}\boldsymbol{,}\boldsymbol{W}_{\boldsymbol{m}}\boldsymbol{,}\boldsymbol{W}_{\boldsymbol{p}} \right) \right)$$

$$=\frac{1}{\sqrt{N_{1}N_{2}}}E\left( E\left( \boldsymbol{X}_{\boldsymbol{j}}^{\boldsymbol{T}}(\boldsymbol{X\beta}+\boldsymbol{Z}_{\boldsymbol{m}}\boldsymbol{\gamma}_{\boldsymbol{m}}+\boldsymbol{Z}_{\boldsymbol{p}}\boldsymbol{\gamma}_{\boldsymbol{p}}+\boldsymbol{\delta}){(\boldsymbol{\beta}^{\boldsymbol{T}}\boldsymbol{U}^{\boldsymbol{T}}+\boldsymbol{\gamma}_{\boldsymbol{m}}^{\boldsymbol{T}}\boldsymbol{W}_{\boldsymbol{m}}^{\boldsymbol{T}}+\boldsymbol{\gamma}_{\boldsymbol{p}}^{\boldsymbol{T}}\boldsymbol{W}_{\boldsymbol{p}}^{\boldsymbol{T}}+\boldsymbol{\varepsilon}^{\boldsymbol{T}})\boldsymbol{W}}_{\boldsymbol{m,j}} | \boldsymbol{X,U,}\boldsymbol{Z}_{\boldsymbol{m}}\boldsymbol{,}\boldsymbol{Z}_{\boldsymbol{p}}\boldsymbol{,}\boldsymbol{W}_{\boldsymbol{m}}\boldsymbol{,}\boldsymbol{W}_{\boldsymbol{p}} \right) \right)$$

$$=\frac{1}{\sqrt{N_{1}N_{2}}}E\left( E\left( \begin{aligned} \boldsymbol{X}_{\boldsymbol{j}}^{\boldsymbol{T}}(\boldsymbol{X\beta}\boldsymbol{\beta}^{\boldsymbol{T}}\boldsymbol{U}^{\boldsymbol{T}}+\boldsymbol{X\beta}\boldsymbol{\gamma}_{\boldsymbol{m}}^{\boldsymbol{T}}\boldsymbol{W}_{\boldsymbol{m}}^{\boldsymbol{T}}+\boldsymbol{X\beta}\boldsymbol{\gamma}_{\boldsymbol{p}}^{\boldsymbol{T}}\boldsymbol{W}_{\boldsymbol{p}}^{\boldsymbol{T}}+\boldsymbol{X\beta\varepsilon}^{\boldsymbol{T}}+\boldsymbol{Z}_{\boldsymbol{m}}\boldsymbol{\gamma}_{\boldsymbol{m}}\boldsymbol{\beta}^{\boldsymbol{T}}\boldsymbol{U}^{\boldsymbol{T}}+\boldsymbol{Z}_{\boldsymbol{m}}\boldsymbol{\gamma}_{\boldsymbol{m}}\boldsymbol{\gamma}_{\boldsymbol{m}}^{\boldsymbol{T}}\boldsymbol{W}_{\boldsymbol{m}}^{\boldsymbol{T}}+\boldsymbol{Z}_{\boldsymbol{m}}\boldsymbol{\gamma}_{\boldsymbol{m}}\boldsymbol{\gamma}_{\boldsymbol{p}}^{\boldsymbol{T}}\boldsymbol{W}_{\boldsymbol{p}}^{\boldsymbol{T}} \\ +\boldsymbol{Z}_{\boldsymbol{m}}\boldsymbol{\gamma}_{\boldsymbol{m}}\boldsymbol{\varepsilon}^{\boldsymbol{T}}+\boldsymbol{Z}_{\boldsymbol{p}}\boldsymbol{\gamma}_{\boldsymbol{p}}\boldsymbol{\beta}^{\boldsymbol{T}}\boldsymbol{U}^{\boldsymbol{T}} \\ +\boldsymbol{Z}_{\boldsymbol{p}}\boldsymbol{\gamma}_{\boldsymbol{p}}\boldsymbol{\gamma}_{\boldsymbol{m}}^{\boldsymbol{T}}\boldsymbol{W}_{\boldsymbol{m}}^{\boldsymbol{T}}+\boldsymbol{Z}_{\boldsymbol{p}}\boldsymbol{\gamma}_{\boldsymbol{p}}\boldsymbol{\gamma}_{\boldsymbol{p}}^{\boldsymbol{T}}\boldsymbol{W}_{\boldsymbol{p}}^{\boldsymbol{T}}+\boldsymbol{Z}_{\boldsymbol{p}}\boldsymbol{\gamma}_{\boldsymbol{p}}\boldsymbol{\varepsilon}^{\boldsymbol{T}}+\boldsymbol{\delta}\boldsymbol{\beta}^{\boldsymbol{T}}\boldsymbol{U}^{\boldsymbol{T}}+\boldsymbol{\delta}\boldsymbol{\gamma}_{\boldsymbol{m}}^{\boldsymbol{T}}\boldsymbol{W}_{\boldsymbol{m}}^{\boldsymbol{T}}+\boldsymbol{\delta}\boldsymbol{\gamma}_{\boldsymbol{p}}^{\boldsymbol{T}}\boldsymbol{W}_{\boldsymbol{p}}^{\boldsymbol{T}}+\boldsymbol{\delta}\boldsymbol{\varepsilon}^{\boldsymbol{T}}{)\boldsymbol{W}}_{\boldsymbol{m,j}} \end{aligned} | \boldsymbol{X,U,}\boldsymbol{Z}_{\boldsymbol{m}}\boldsymbol{,}\boldsymbol{Z}_{\boldsymbol{p}}\boldsymbol{,}\boldsymbol{W}_{\boldsymbol{m}}\boldsymbol{,}\boldsymbol{W}_{\boldsymbol{p}} \right) \right)$$

$$=\frac{1}{\sqrt{N_{1}N_{2}}}E\left( \begin{aligned} \boldsymbol{X}_{\boldsymbol{j}}^{\boldsymbol{T}}(\boldsymbol{X}E(\boldsymbol{\beta}\boldsymbol{\beta}^{\boldsymbol{T}}{)\boldsymbol{U}}^{\boldsymbol{T}}+\boldsymbol{X}E(\boldsymbol{\beta}\boldsymbol{\gamma}_{\boldsymbol{m}}^{\boldsymbol{T}}{)\boldsymbol{W}}_{\boldsymbol{m}}^{\boldsymbol{T}}+\boldsymbol{X}E(\boldsymbol{\beta}\boldsymbol{\gamma}_{\boldsymbol{p}}^{\boldsymbol{T}})\boldsymbol{W}_{\boldsymbol{p}}^{\boldsymbol{T}}+{\boldsymbol{X}E(\boldsymbol{\beta\varepsilon}}^{\boldsymbol{T}})+\boldsymbol{Z}_{\boldsymbol{m}}{E(\boldsymbol{\gamma}}_{\boldsymbol{m}}\boldsymbol{\beta}^{\boldsymbol{T}}{)\boldsymbol{U}}^{\boldsymbol{T}}+\boldsymbol{Z}_{\boldsymbol{m}}E(\boldsymbol{\gamma}_{\boldsymbol{m}}\boldsymbol{\gamma}_{\boldsymbol{m}}^{\boldsymbol{T}}{)\boldsymbol{W}}_{\boldsymbol{m}}^{\boldsymbol{T}}+\boldsymbol{Z}_{\boldsymbol{m}}E(\boldsymbol{\gamma}_{\boldsymbol{m}}\boldsymbol{\gamma}_{\boldsymbol{p}}^{\boldsymbol{T}}{)\boldsymbol{W}}_{\boldsymbol{p}}^{\boldsymbol{T}} \\ +\boldsymbol{Z}_{\boldsymbol{m}}E(\boldsymbol{\gamma}_{\boldsymbol{m}}\boldsymbol{\varepsilon}^{\boldsymbol{T}})+\boldsymbol{Z}_{\boldsymbol{p}}{E(\boldsymbol{\gamma}}_{\boldsymbol{p}}\boldsymbol{\beta}^{\boldsymbol{T}})\boldsymbol{U}^{\boldsymbol{T}} \\ +\boldsymbol{Z}_{\boldsymbol{p}}{E(\boldsymbol{\gamma}}_{\boldsymbol{p}}\boldsymbol{\gamma}_{\boldsymbol{m}}^{\boldsymbol{T}}{)\boldsymbol{W}}_{\boldsymbol{m}}^{\boldsymbol{T}}+\boldsymbol{Z}_{\boldsymbol{p}}E(\boldsymbol{\gamma}_{\boldsymbol{p}}\boldsymbol{\gamma}_{\boldsymbol{p}}^{\boldsymbol{T}}{)\boldsymbol{W}}_{\boldsymbol{p}}^{\boldsymbol{T}}+\boldsymbol{Z}_{\boldsymbol{p}}E(\boldsymbol{\gamma}_{\boldsymbol{p}}\boldsymbol{\varepsilon}^{\boldsymbol{T}})+E(\boldsymbol{\delta}\boldsymbol{\beta}^{\boldsymbol{T}})\boldsymbol{U}^{\boldsymbol{T}}+E(\boldsymbol{\delta}\boldsymbol{\gamma}_{\boldsymbol{m}}^{\boldsymbol{T}})\boldsymbol{W}_{\boldsymbol{m}}^{\boldsymbol{T}}+E(\boldsymbol{\delta}\boldsymbol{\gamma}_{\boldsymbol{p}}^{\boldsymbol{T}}{)\boldsymbol{W}}_{\boldsymbol{p}}^{\boldsymbol{T}}+E(\boldsymbol{\delta}\boldsymbol{\varepsilon}^{\boldsymbol{T}}{))\boldsymbol{W}}_{\boldsymbol{m,j}} \end{aligned} \right)$$

$$=\frac{1}{\sqrt{N_{1}N_{2}}}E\left( X_{j}^{T}((\boldsymbol{X}(\frac{h_{d}^{2}}{M}\boldsymbol{I}_{\boldsymbol{M}})\boldsymbol{U}^{\boldsymbol{T}}+\boldsymbol{X}(\frac{\rho_{g,dm}}{M}\boldsymbol{I}_{\boldsymbol{M}}{)\boldsymbol{W}}_{\boldsymbol{m}}^{\boldsymbol{T}}+\boldsymbol{X}(\frac{\rho_{g,dp}}{M}\boldsymbol{I}_{\boldsymbol{M}}{)\boldsymbol{W}}_{\boldsymbol{p}}^{\boldsymbol{T}}+\boldsymbol{Z}_{\boldsymbol{m}}(\frac{\rho_{g,dm}}{M}\boldsymbol{I}_{\boldsymbol{M}}{)\boldsymbol{U}}^{\boldsymbol{T}}+\boldsymbol{Z}_{\boldsymbol{m}}(\frac{h_{m}^{2}}{M}\boldsymbol{I}_{\boldsymbol{M}}{)\boldsymbol{W}}_{\boldsymbol{m}}^{\boldsymbol{T}}+\boldsymbol{Z}_{\boldsymbol{m}}(\frac{\rho_{g,mp}}{M}\boldsymbol{I}_{\boldsymbol{M}}{)\boldsymbol{W}}_{\boldsymbol{p}}^{\boldsymbol{T}}+\boldsymbol{Z}_{\boldsymbol{p}}(\frac{\rho_{g,dp}}{M}\boldsymbol{I}_{\boldsymbol{M}}{)\boldsymbol{U}}^{\boldsymbol{T}}+\boldsymbol{Z}_{\boldsymbol{p}}(\frac{\rho_{g,mp}}{M}\boldsymbol{I}_{\boldsymbol{M}}{)\boldsymbol{W}}_{\boldsymbol{m}}^{\boldsymbol{T}}+\boldsymbol{Z}_{\boldsymbol{p}}(\frac{h_{p}^{2}}{M}\boldsymbol{I}_{\boldsymbol{M}}{)\boldsymbol{W}}_{\boldsymbol{p}}^{\boldsymbol{T}}+E(\boldsymbol{\delta}\boldsymbol{\varepsilon}^{\boldsymbol{T}}){)\boldsymbol{W}}_{\boldsymbol{m,j}} \right)$$

$$=\frac{1}{\sqrt{N_{1}N_{2}}}\left( {\frac{h_{d}^{2}}{M}E(\boldsymbol{X}}_{\boldsymbol{j}}^{\boldsymbol{T}}\boldsymbol{X}\boldsymbol{U}^{\boldsymbol{T}}\boldsymbol{W}_{\boldsymbol{m,j}})+{\frac{\rho_{g,dm}}{M}E(\boldsymbol{X}}_{\boldsymbol{j}}^{\boldsymbol{T}}\boldsymbol{X}\boldsymbol{W}_{\boldsymbol{m}}^{\boldsymbol{T}}\boldsymbol{W}_{\boldsymbol{m,j}})+{\frac{\rho_{g,dp}}{M}E(\boldsymbol{X}}_{\boldsymbol{j}}^{\boldsymbol{T}}\boldsymbol{X}\boldsymbol{W}_{\boldsymbol{p}}^{\boldsymbol{T}}\boldsymbol{W}_{\boldsymbol{m,j}})+\frac{\rho_{g,dm}}{M}E(\boldsymbol{X}_{\boldsymbol{j}}^{\boldsymbol{T}}\boldsymbol{Z}_{\boldsymbol{m}}\boldsymbol{U}^{\boldsymbol{T}}\boldsymbol{W}_{\boldsymbol{m,j}})+\frac{h_{m}^{2}}{M}E(\boldsymbol{X}_{\boldsymbol{j}}^{\boldsymbol{T}}\boldsymbol{Z}_{\boldsymbol{m}}\boldsymbol{W}_{\boldsymbol{m}}^{\boldsymbol{T}}\boldsymbol{W}_{\boldsymbol{m,j}})+\frac{\rho_{g,mp}}{M}E(\boldsymbol{X}_{\boldsymbol{j}}^{\boldsymbol{T}}\boldsymbol{Z}_{\boldsymbol{m}}\boldsymbol{W}_{\boldsymbol{p}}^{\boldsymbol{T}}\boldsymbol{W}_{\boldsymbol{m,j}})+{\frac{\rho_{g,dp}}{M}E(\boldsymbol{X}}_{\boldsymbol{j}}^{\boldsymbol{T}}\boldsymbol{Z}_{\boldsymbol{p}}\boldsymbol{U}^{\boldsymbol{T}}\boldsymbol{W}_{\boldsymbol{m,j}})+{\frac{\rho_{g,mp}}{M}E(\boldsymbol{X}}_{\boldsymbol{j}}^{\boldsymbol{T}}\boldsymbol{Z}_{\boldsymbol{p}}\boldsymbol{W}_{\boldsymbol{m}}^{\boldsymbol{T}}\boldsymbol{W}_{\boldsymbol{m,j}})+\frac{h_{p}^{2}}{M}E(\boldsymbol{X}_{\boldsymbol{j}}^{\boldsymbol{T}}\boldsymbol{Z}_{\boldsymbol{p}}\boldsymbol{W}_{\boldsymbol{p}}^{\boldsymbol{T}}\boldsymbol{W}_{\boldsymbol{m,j}})+(1-h_{d}^{2}-h_{m}^{2}-h_{p}^{2}-\rho_{g,dm}-\rho_{g,dp})E(\boldsymbol{X}_{\boldsymbol{j}}^{\boldsymbol{T}}\boldsymbol{W}_{\boldsymbol{m,j}}) \right)$$

$$\approx\frac{1}{\sqrt{N_{1}N_{2}}}\left( \frac{h_{d}^{2}N_{1}N_{2}}{2M}\left( l_{j}+\frac{MN_{S}}{N_{1}N_{2}} \right)+\frac{\rho_{g,dm}N_{1}N_{2}}{M}\left( l_{j}+\frac{MN_{S}}{N_{1}N_{2}} \right)+\frac{\rho_{g,dm}N_{1}N_{2}}{4M}\left( l_{j}+\frac{MN_{S}}{N_{1}N_{2}} \right)+\frac{h_{m}^{2}N_{1}N_{2}}{2M}\left( l_{j}+\frac{MN_{S}}{N_{1}N_{2}} \right)+\frac{\rho_{g,dp}N_{1}N_{2}}{4M}\left( l_{j}+\frac{MN_{S}}{N_{1}N_{2}} \right)+\frac{\rho_{g,mp}N_{1}N_{2}}{2M}\left( l_{j}+\frac{MN_{S}}{N_{1}N_{2}} \right)+N_{S}\rho_{e} \right)$$

$$=\frac{\sqrt{N_{1}N_{2}}}{M}\left( \frac{h_{d}^{2}}{2}+\frac{{5\rho}_{g,dm}}{4}+\frac{h_{m}^{2}}{2}+\frac{\rho_{g,mp}}{2}+\frac{\rho_{g,dp}}{4} \right)l_{j}+\frac{N_{S}}{\sqrt{N_{1}N_{2}}}\left( \frac{h_{d}^{2}}{2}+\frac{{5\rho}_{g,dm}}{4}+\frac{h_{m}^{2}}{2}+\frac{\rho_{g,mp}}{2}+\frac{\rho_{g,dp}}{4}+\rho_{e} \right)$$

$$=\frac{\sqrt{N_{1}N_{2}}}{M}\left( \frac{h_{d}^{2}}{2}+\frac{{5\rho}_{g,dm}}{4}+\frac{h_{m}^{2}}{2}+\frac{\rho_{g,mp}}{2}+\frac{\rho_{g,dp}}{4} \right)l_{j}+\frac{N_{S}\rho}{\sqrt{N_{1}N_{2}}}$$

Again, it is interesting to note that not only are estimates of the genetic covariance biased, but the genetic covariance between maternal and paternal effects enters into the expression again.

It is worth noting that estimates of the slope are the same as when genotyped mother-offspring pairs are used.

The other thing to note is that the bivariate LD score regression intercept is predicted to be $\rho$ when individuals are perfectly overlapping across the GWAS.

By symmetry, the expectation of the cross product of Z scores calculated in N_1_ offspring individuals where offspring phenotype has been regressed on offspring genotype, and N_2_ fathers who have had their offspring’s trait regressed on paternal genotype is:

$$\frac{\sqrt{N_{1}N_{2}}}{M}\left( \frac{h_{d}^{2}}{2}+\frac{{5\rho}_{g,dp}}{4}+\frac{h_{p}^{2}}{2}+\frac{\rho_{g,mp}}{2}+\frac{\rho_{g,dm}}{4} \right)l_{j}+\frac{N_{S}\rho}{\sqrt{N_{1}N_{2}}}$$

### S13. Approximation of the expectation of the product of four random variables (Genotyped mothers (fathers) who report their own phenotype and their offspring’s phenotype)

To calculate the expectation $E\left( {\boldsymbol{X}_{\boldsymbol{j}}}^{\boldsymbol{T}}\boldsymbol{XU}^{\boldsymbol{T}}\boldsymbol{W}_{\boldsymbol{m,j}} \right)$, we first calculate $E\left( {\boldsymbol{X}_{\boldsymbol{j}}}^{\boldsymbol{T}}{\boldsymbol{X}_{\boldsymbol{k}}\boldsymbol{U}_{\boldsymbol{k}}}^{\boldsymbol{T}}\boldsymbol{W}_{\boldsymbol{m,j}} \right)$ between SNPs *j* and *k* before summing across *k* =1 to *M* loci.

$$E\left( {\boldsymbol{X}_{\boldsymbol{j}}}^{\boldsymbol{T}}{\boldsymbol{X}_{\boldsymbol{k}}\boldsymbol{U}_{\boldsymbol{k}}}^{\boldsymbol{T}}\boldsymbol{W}_{\boldsymbol{m,j}} \right)=N_{1}N_{2}E\left( \hat{r}_{X_{j}X_{k}}\hat{r}_{W_{m,j}U_{k}} \right)$$

$$=N_{1}N_{2}\left( cov\left( \hat{r}_{X_{j}X_{k}}{,\hat{r}}_{W_{m,j}U_{k}} \right)+E\left( \hat{r}_{X_{j}X_{k}} \right)E\left( \hat{r}_{W_{m,j}U_{k}} \right) \right)$$

$$\approx N_{1}N_{2}\left( cov\left( \hat{r}_{X_{j}X_{k}}{,\hat{r}}_{W_{m,j}U_{k}} \right)+\frac{1}{2}{r_{jk}}^{2} \right)$$

where we assume $E\left( \hat{r}_{X_{j}X_{k}} \right)\approx r_{jk}$.

In the case of genotyped mothers who report their own and their offspring’s phenotype:

$$cov\left( \hat{r}_{X_{j}X_{k}}{,\hat{r}}_{W_{m,j}U_{k}} \right)=cov\left( \frac{\sum_{i} X_{ij}X_{ik}}{N_{1}},\frac{\sum_{i} W_{m,ij}U_{ik}}{N_{2}} \right)$$

$$=\frac{N_{s}}{N_{1}N_{2}}cov(X_{j}X_{k},W_{m,j}U_{k})$$

$$=\frac{N_{s}}{N_{1}N_{2}}cov(X_{j}X_{k},X_{j}U_{k})$$

$$=\frac{N_{s}}{N_{1}N_{2}}\left[ E\left( {X_{j}}^{2}{X_{k}U}_{k} \right)-E\left( X_{j}X_{k} \right)E\left( X_{j}U_{k} \right) \right]$$

$$=\frac{N_{s}}{N_{1}N_{2}}\left[ E\left( {X_{j}}^{2}{X_{k}U}_{k} \right)-\frac{1}{2}{r_{jk}}^{2} \right]$$

$$=\frac{N_{s}}{N_{1}N_{2}}\left[ \frac{1}{2}+cov\left( {X_{j}}^{2},{X_{k}U}_{k} \right)-\frac{1}{2}{r_{jk}}^{2} \right]$$

since $E\left( {X_{j}}^{2}{X_{k}U}_{k} \right)= cov\left( {X_{j}}^{2},{X_{k}U}_{k} \right)+E\left( X_{j}^{2} \right)E\left( X_{k}U_{k} \right)= cov\left( {X_{j}}^{2},{X_{k}U}_{k} \right)+\frac{1}{2}$

$$\therefore E\left( {\boldsymbol{X}_{\boldsymbol{j}}}^{\boldsymbol{T}}{\boldsymbol{X}_{\boldsymbol{k}}\boldsymbol{U}_{\boldsymbol{k}}}^{\boldsymbol{T}}\boldsymbol{W}_{\boldsymbol{j}} \right)\approx N_{1}N_{2}\left( \frac{1}{2}{r_{jk}}^{2}+\frac{N_{s}}{N_{1}N_{2}}\left[ \frac{1}{2}+cov\left( {X_{j}}^{2},{X_{k}U}_{k} \right)-\frac{1}{2}{r_{jk}}^{2} \right] \right)$$

Taking the summation over M loci,

$$\sum_{k=1}^{M} E\left( {\boldsymbol{X}_{\boldsymbol{j}}}^{\boldsymbol{T}}{\boldsymbol{X}_{\boldsymbol{k}}\boldsymbol{U}_{\boldsymbol{k}}}^{\boldsymbol{T}}\boldsymbol{W}_{\boldsymbol{j}} \right)\approx N_{1}N_{2}\left( \sum_{k=1}^{M} \frac{1}{2}{r_{jk}}^{2}+\sum_{k=1}^{M} \frac{N_{s}}{N_{1}N_{2}}\left[ \frac{1}{2}+cov\left( {X_{j}}^{2},{X_{k}U}_{k} \right)-\frac{1}{2}{r_{jk}}^{2} \right] \right)$$

$$\approx N_{1}N_{2}\left( \frac{1}{2}l_{j}+\frac{1}{2}\frac{{MN}_{s}}{N_{1}N_{2}}+\frac{N_{s}\sum_{1}^{M} cov\left( {X_{j}}^{2}{{,X}_{k}U}_{k} \right)}{N_{1}N_{2}}-\frac{N_{s}l_{j}}{{2N}_{1}N_{2}} \right)$$

$$\approx N_{1}N_{2}\left( \frac{1}{2}l_{j}+\frac{{MN}_{s}}{{2N}_{1}N_{2}} \right)$$

since the number of SNPs in LD with the index variant is small compared to the number of SNPs across the genome that influence the trait.

Therefore:

$$E\left( {\boldsymbol{X}_{\boldsymbol{j}}}^{\boldsymbol{T}}\boldsymbol{XU}^{\boldsymbol{T}}\boldsymbol{W}_{\boldsymbol{m,j}} \right)\approx N_{1}N_{2}\left( \frac{1}{2}l_{j}+\frac{{MN}_{s}}{{2N}_{1}N_{2}} \right)$$

To calculate the expectation $E\left( {\boldsymbol{X}_{\boldsymbol{j}}}^{\boldsymbol{T}}\boldsymbol{X}\boldsymbol{W}_{\boldsymbol{m}}^{\boldsymbol{T}}\boldsymbol{W}_{\boldsymbol{m,j}} \right)$, we first calculate $E\left( {\boldsymbol{X}_{\boldsymbol{j}}}^{\boldsymbol{T}}{\boldsymbol{X}_{\boldsymbol{k}}\boldsymbol{W}_{\boldsymbol{m,k}}}^{\boldsymbol{T}}\boldsymbol{W}_{\boldsymbol{m,j}} \right)$ between SNPs *j* and *k* before summing across *k* =1 to *M* loci.

$$E\left( {\boldsymbol{X}_{\boldsymbol{j}}}^{\boldsymbol{T}}{\boldsymbol{X}_{\boldsymbol{k}}\boldsymbol{W}_{\boldsymbol{m,k}}}^{\boldsymbol{T}}\boldsymbol{W}_{\boldsymbol{m,j}} \right)=N_{1}N_{2}E\left( \hat{r}_{X_{j}X_{k}}\hat{r}_{W_{m,j}W_{m,k}} \right)$$

$$=N_{1}N_{2}\left( cov\left( \hat{r}_{X_{j}X_{k}},\hat{r}_{W_{m,j}W_{m,k}} \right)+E\left( \hat{r}_{X_{j}X_{k}} \right)E\left( \hat{r}_{W_{m,j}W_{m,k}} \right) \right)$$

$$\approx N_{1}N_{2}\left( cov\left( \hat{r}_{X_{j}X_{k}},\hat{r}_{W_{m,j}W_{m,k}} \right)+{r_{jk}}^{2} \right)$$

where we assume $E\left( \hat{r}_{X_{j}X_{k}} \right)\approx r_{jk}$.

In the case of genotyped mothers who report their own and their offspring’s phenotype:

$$cov\left( \hat{r}_{X_{j}X_{k}},\hat{r}_{W_{m,j}W_{m,k}} \right)=cov\left( \frac{\sum_{i} X_{ij}X_{ik}}{N_{1}},\frac{\sum_{i} W_{m,ij}W_{m,ik}}{N_{2}} \right)$$

$$=\frac{N_{s}}{N_{1}N_{2}}cov(X_{j}X_{k},W_{m,j}W_{m,k})$$

$$=\frac{N_{s}}{N_{1}N_{2}}cov(X_{j}X_{k},X_{j}X_{k})$$

$$=\frac{N_{s}}{N_{1}N_{2}}\left[ E\left( {X_{j}}^{2}{X_{k}}^{2} \right)-E\left( X_{j}X_{k} \right)E\left( X_{j}X_{k} \right) \right]$$

$$=\frac{N_{s}}{N_{1}N_{2}}\left[ E\left( {X_{j}}^{2}{X_{k}}^{2} \right)-{r_{jk}}^{2} \right]$$

$$=\frac{N_{s}}{N_{1}N_{2}}\left[ \frac{1}{2}+cov\left( {X_{j}}^{2},{X_{k}}^{2} \right)-{r_{jk}}^{2} \right]$$

since $E\left( {X_{j}}^{2}{X_{k}}^{2} \right)= cov\left( {X_{j}}^{2},{X_{k}}^{2} \right)+E\left( X_{j}^{2} \right)E\left( {X_{k}}^{2} \right)= cov\left( {X_{j}}^{2},{X_{k}}^{2} \right)+1$

$$\therefore E\left( {\boldsymbol{X}_{\boldsymbol{j}}}^{\boldsymbol{T}}{\boldsymbol{X}_{\boldsymbol{k}}\boldsymbol{W}_{\boldsymbol{m,k}}}^{\boldsymbol{T}}\boldsymbol{W}_{\boldsymbol{m,j}} \right)\approx N_{1}N_{2}\left( {r_{jk}}^{2}+\frac{N_{s}}{N_{1}N_{2}}\left[ 1+cov\left( {X_{j}}^{2},{X_{k}}^{2} \right)-{r_{jk}}^{2} \right] \right)$$

Taking the summation over M loci,

$$\sum_{k=1}^{M} E\left( {\boldsymbol{X}_{\boldsymbol{j}}}^{\boldsymbol{T}}{\boldsymbol{X}_{\boldsymbol{k}}\boldsymbol{W}_{\boldsymbol{m}\boldsymbol{,}\boldsymbol{k}}}^{\boldsymbol{T}}\boldsymbol{W}_{\boldsymbol{m}\boldsymbol{,}\boldsymbol{j}} \right)\approx N_{1}N_{2}\left( \sum_{k=1}^{M} {r_{jk}}^{2}+\sum_{k=1}^{M} \frac{N_{s}}{N_{1}N_{2}}\left[ 1+cov\left( {X_{j}}^{2},{X_{k}}^{2} \right)-{r_{jk}}^{2} \right] \right)$$

$$\approx N_{1}N_{2}\left( l_{j}+\frac{{MN}_{s}}{N_{1}N_{2}}+\frac{N_{s}\sum_{1}^{M} cov\left( {X_{j}}^{2},{X_{k}}^{2} \right)}{N_{1}N_{2}}-\frac{N_{s}l_{j}}{N_{1}N_{2}} \right)$$

$$\approx N_{1}N_{2}\left( l_{j}+\frac{{MN}_{s}}{N_{1}N_{2}} \right)$$

since the number of SNPs in LD with the index variant is small compared to the number of SNPs across the genome that influence the trait.

Therefore:

$$E\left( {\boldsymbol{X}_{\boldsymbol{j}}}^{\boldsymbol{T}}\boldsymbol{X}\boldsymbol{W}_{\boldsymbol{m}}^{\boldsymbol{T}}\boldsymbol{W}_{\boldsymbol{m,j}} \right)\approx N_{1}N_{2}\left( l_{j}+\frac{{MN}_{s}}{N_{1}N_{2}} \right)$$

To calculate the expectation ${E(\boldsymbol{X}}_{\boldsymbol{j}}^{\boldsymbol{T}}\boldsymbol{X}\boldsymbol{W}_{\boldsymbol{p}}^{\boldsymbol{T}}\boldsymbol{W}_{\boldsymbol{m,j}})$, we first calculate $E\left( {\boldsymbol{X}_{\boldsymbol{j}}}^{\boldsymbol{T}}{\boldsymbol{X}_{\boldsymbol{k}}\boldsymbol{W}_{\boldsymbol{p,k}}}^{\boldsymbol{T}}\boldsymbol{W}_{\boldsymbol{m,j}} \right)$ between SNPs *j* and *k* before summing across *k* =1 to *M* loci.

$$E\left( {\boldsymbol{X}_{\boldsymbol{j}}}^{\boldsymbol{T}}{\boldsymbol{X}_{\boldsymbol{k}}\boldsymbol{W}_{\boldsymbol{p,k}}}^{\boldsymbol{T}}\boldsymbol{W}_{\boldsymbol{m,j}} \right)=N_{1}N_{2}E\left( \hat{r}_{X_{j}X_{k}}\hat{r}_{W_{m,j}W_{p,k}} \right)$$

$$=N_{1}N_{2}\left( cov\left( \hat{r}_{X_{j}X_{k}},\hat{r}_{W_{m,j}W_{p,k}} \right)+E\left( \hat{r}_{X_{j}X_{k}} \right)E\left( \hat{r}_{W_{m,j}W_{p,k}} \right) \right)$$

$$\approx N_{1}N_{2}\left( cov\left( \hat{r}_{X_{j}X_{k}},\hat{r}_{W_{m,j}W_{p,k}} \right) \right)$$

where we assume $E\left( \hat{r}_{X_{j}X_{k}} \right)\approx r_{jk}$.

In the case of genotyped mothers who report their own and their offspring’s phenotype:

$$cov\left( \hat{r}_{X_{j}X_{k}},\hat{r}_{W_{m,j}W_{p,k}} \right)=cov\left( \frac{\sum_{i} X_{ij}X_{ik}}{N_{1}},\frac{\sum_{i} W_{m,ij}W_{p,ik}}{N_{2}} \right)$$

$$=\frac{N_{s}}{N_{1}N_{2}}cov(X_{j}X_{k},W_{m,j}W_{p,k})$$

$$=\frac{N_{s}}{N_{1}N_{2}}cov(X_{j}X_{k},X_{j}W_{p,k})$$

$$=\frac{N_{s}}{N_{1}N_{2}}\left[ E\left( X_{j}^{2}X_{k}W_{p,k} \right)-E\left( X_{j}X_{k} \right)E\left( X_{j}W_{p,k} \right) \right]$$

$$=\frac{N_{s}}{N_{1}N_{2}}\left[ E\left( X_{j}^{2}X_{k}W_{p,k} \right) \right]$$

$$=\frac{N_{s}}{N_{1}N_{2}}\left[ cov\left( {X_{j}}^{2},X_{k}W_{p,k} \right) \right]$$

since $E\left( X_{j}^{2}X_{k}W_{p,k} \right)= cov\left( {X_{j}}^{2},X_{k}W_{p,k} \right)+E\left( X_{j}^{2} \right)E\left( X_{k}W_{p,k} \right)= cov\left( {X_{j}}^{2},X_{k}W_{p,k} \right)$

$$\therefore E\left( {\boldsymbol{X}_{\boldsymbol{j}}}^{\boldsymbol{T}}{\boldsymbol{X}_{\boldsymbol{k}}\boldsymbol{W}_{\boldsymbol{p,k}}}^{\boldsymbol{T}}\boldsymbol{W}_{\boldsymbol{m,j}} \right)\approx N_{1}N_{2}\left( \frac{N_{s}}{N_{1}N_{2}}\left[ cov\left( {X_{j}}^{2},X_{k}W_{p,k} \right) \right] \right)$$

Taking the summation over M loci,

$$\sum_{k=1}^{M} E\left( {\boldsymbol{X}_{\boldsymbol{j}}}^{\boldsymbol{T}}{\boldsymbol{X}_{\boldsymbol{k}}\boldsymbol{W}_{\boldsymbol{p}\boldsymbol{,}\boldsymbol{k}}}^{\boldsymbol{T}}\boldsymbol{W}_{\boldsymbol{m}\boldsymbol{,}\boldsymbol{j}} \right)\approx N_{1}N_{2}\left( \sum_{k=1}^{M} \frac{N_{s}}{N_{1}N_{2}}\left[ cov\left( {X_{j}}^{2},{X_{k}}^{2} \right) \right] \right)$$

$$\approx N_{1}N_{2}\left( \frac{N_{s}\sum_{1}^{M} cov\left( {X_{j}}^{2},{X_{k}}^{2} \right)}{N_{1}N_{2}} \right)$$

$$\approx0$$

since the number of SNPs in LD with the index variant is small compared to the number of SNPs across the genome that influence the trait.

Therefore:

$${E(\boldsymbol{X}}_{\boldsymbol{j}}^{\boldsymbol{T}}\boldsymbol{X}\boldsymbol{W}_{\boldsymbol{p}}^{\boldsymbol{T}}\boldsymbol{W}_{\boldsymbol{m}\boldsymbol{,}\boldsymbol{j}})\approx0$$

To calculate the expectation $E\left( \boldsymbol{X}_{\boldsymbol{j}}^{\boldsymbol{T}}\boldsymbol{Z}_{\boldsymbol{m}}\boldsymbol{U}^{\boldsymbol{T}}\boldsymbol{W}_{\boldsymbol{m,j}} \right)$, we first calculate $E\left( {\boldsymbol{X}_{\boldsymbol{j}}}^{\boldsymbol{T}}{\boldsymbol{Z}_{\boldsymbol{m,k}}\boldsymbol{U}_{\boldsymbol{m,k}}}^{\boldsymbol{T}}\boldsymbol{W}_{\boldsymbol{m,j}} \right)$ between SNPs *j* and *k* before summing across *k* =1 to *M* loci.

$$E\left( {\boldsymbol{X}_{\boldsymbol{j}}}^{\boldsymbol{T}}{\boldsymbol{Z}_{\boldsymbol{m,k}}\boldsymbol{U}_{\boldsymbol{m,k}}}^{\boldsymbol{T}}\boldsymbol{W}_{\boldsymbol{m,j}} \right)=N_{1}N_{2}E\left( \hat{r}_{X_{j}Z_{m,k}}\hat{r}_{W_{m,j}U_{m,k}} \right)$$

$$=N_{1}N_{2}\left( cov\left( \hat{r}_{X_{j}Z_{m,k}},\hat{r}_{W_{m,j}U_{m,k}} \right)+E\left( \hat{r}_{X_{j}Z_{m,k}} \right)E\left( \hat{r}_{W_{m,j}U_{m,k}} \right) \right)$$

$$\approx N_{1}N_{2}\left( cov\left( \hat{r}_{X_{j}Z_{m,k}},\hat{r}_{W_{m,j}U_{m,k}} \right)+\frac{1}{4}{r_{jk}}^{2} \right)$$

where we assume $E\left( \hat{r}_{X_{j}X_{k}} \right)\approx r_{jk}$.

In the case of genotyped mothers who report their own and their offspring’s phenotype:

$$cov\left( \hat{r}_{X_{j}Z_{m,k}},\hat{r}_{W_{m,j}U_{m,k}} \right)=cov\left( \frac{\sum_{i} X_{ij}Z_{m,ik}}{N_{1}},\frac{\sum_{i} W_{m,ij}U_{ik}}{N_{2}} \right)$$

$$=\frac{N_{s}}{N_{1}N_{2}}cov(X_{j}Z_{m,k},W_{m,j}U_{k})$$

$$=\frac{N_{s}}{N_{1}N_{2}}\left[ E\left( X_{j}Z_{m,k}W_{m,j}U_{k} \right)-E\left( X_{j}Z_{m,k} \right)E\left( W_{m,j}U_{k} \right) \right]$$

$$=\frac{N_{s}}{N_{1}N_{2}}\left[ E\left( X_{j}Z_{m,k}W_{m,j}U_{k} \right)-\frac{1}{4}{r_{jk}}^{2} \right]$$

$$=\frac{N_{s}}{N_{1}N_{2}}\left[ \frac{1}{4}+cov\left( X_{j}W_{m,j},Z_{m,k}U_{k} \right)-\frac{1}{4}{r_{jk}}^{2} \right]$$

since $E\left( X_{j}Z_{m,k}W_{m,j}U_{k} \right)= cov\left( X_{j}W_{m,j},Z_{m,k}U_{k} \right)+E\left( X_{j}W_{m,j} \right)E\left( Z_{m,k}U_{k} \right)= cov\left( X_{j}W_{m,j},Z_{m,k}U_{k} \right)+\frac{1}{4}$

$$\therefore E\left( {\boldsymbol{X}_{\boldsymbol{j}}}^{\boldsymbol{T}}{\boldsymbol{Z}_{\boldsymbol{m,k}}\boldsymbol{U}_{\boldsymbol{m,k}}}^{\boldsymbol{T}}\boldsymbol{W}_{\boldsymbol{m,j}} \right)\approx N_{1}N_{2}\left( \frac{1}{4}{r_{jk}}^{2}+\frac{N_{s}}{N_{1}N_{2}}\left[ \frac{1}{4}+cov\left( X_{j}W_{m,j},Z_{m,k}U_{k} \right)-\frac{1}{4}{r_{jk}}^{2} \right] \right)$$

Taking the summation over M loci,

$$\sum_{k=1}^{M} E\left( {\boldsymbol{X}_{\boldsymbol{j}}}^{\boldsymbol{T}}{\boldsymbol{Z}_{\boldsymbol{m}\boldsymbol{,}\boldsymbol{k}}\boldsymbol{U}_{\boldsymbol{m}\boldsymbol{,}\boldsymbol{k}}}^{\boldsymbol{T}}\boldsymbol{W}_{\boldsymbol{m}\boldsymbol{,}\boldsymbol{j}} \right)\approx N_{1}N_{2}\left( \frac{1}{4}\sum_{k=1}^{M} {r_{jk}}^{2}+\sum_{k=1}^{M} \frac{N_{s}}{N_{1}N_{2}}\left[ \frac{1}{4}+cov\left( X_{j}W_{m,j},Z_{m,k}U_{k} \right)-\frac{1}{4}{r_{jk}}^{2} \right] \right)$$

$$\approx N_{1}N_{2}\left( \frac{1}{4}l_{j}+\frac{{MN}_{s}}{{4N}_{1}N_{2}}+\frac{N_{s}\sum_{1}^{M} cov\left( X_{j}W_{m,j},Z_{m,k}U_{k} \right)}{N_{1}N_{2}}-\frac{N_{s}l_{j}}{{4N}_{1}N_{2}} \right)$$

$$\approx N_{1}N_{2}\left( \frac{l_{j}}{4}+\frac{{MN}_{s}}{{4N}_{1}N_{2}} \right)$$

since the number of SNPs in LD with the index variant is small compared to the number of SNPs across the genome that influence the trait.

Therefore:

$$E\left( \boldsymbol{X}_{\boldsymbol{j}}^{\boldsymbol{T}}\boldsymbol{Z}_{\boldsymbol{m}}\boldsymbol{U}^{\boldsymbol{T}}\boldsymbol{W}_{\boldsymbol{m,j}} \right)\approx N_{1}N_{2}\left( \frac{l_{j}}{4}+\frac{{MN}_{s}}{{4N}_{1}N_{2}} \right)$$

To calculate the expectation $E\left( \boldsymbol{X}_{\boldsymbol{j}}^{\boldsymbol{T}}\boldsymbol{Z}_{\boldsymbol{m}}\boldsymbol{W}_{\boldsymbol{m}}^{\boldsymbol{T}}\boldsymbol{W}_{\boldsymbol{m,j}} \right)$, we first calculate $E\left( {\boldsymbol{X}_{\boldsymbol{j}}}^{\boldsymbol{T}}{\boldsymbol{Z}_{\boldsymbol{m,k}}\boldsymbol{W}_{\boldsymbol{m,k}}}^{\boldsymbol{T}}\boldsymbol{W}_{\boldsymbol{m,j}} \right)$ between SNPs *j* and *k* before summing across *k* =1 to *M* loci.

$$E\left( {\boldsymbol{X}_{\boldsymbol{j}}}^{\boldsymbol{T}}{\boldsymbol{Z}_{\boldsymbol{m,k}}\boldsymbol{W}_{\boldsymbol{m,k}}}^{\boldsymbol{T}}\boldsymbol{W}_{\boldsymbol{m,j}} \right)=N_{1}N_{2}E\left( \hat{r}_{X_{j}Z_{m,k}}\hat{r}_{W_{m,j}W_{m,k}} \right)$$

$$=N_{1}N_{2}\left( cov\left( \hat{r}_{X_{j}Z_{m,k}},\hat{r}_{W_{m,j}W_{m,k}} \right)+E\left( \hat{r}_{X_{j}Z_{m,k}} \right)E\left( \hat{r}_{W_{m,j}W_{m,k}} \right) \right)$$

$$\approx N_{1}N_{2}\left( cov\left( \hat{r}_{X_{j}Z_{m,k}},\hat{r}_{W_{m,j}W_{m,k}} \right)+\frac{1}{2}{r_{jk}}^{2} \right)$$

where we assume $E\left( \hat{r}_{X_{j}X_{k}} \right)\approx r_{jk}$.

In the case of genotyped mothers who report their own and their offspring’s phenotype:

$$cov\left( \hat{r}_{X_{j}Z_{m,k}},\hat{r}_{W_{m,j}W_{m,k}} \right)=cov\left( \frac{\sum_{i} X_{ij}Z_{m,ik}}{N_{1}},\frac{\sum_{i} W_{m,ij}W_{m,ik}}{N_{2}} \right)$$

$$=\frac{N_{s}}{N_{1}N_{2}}cov(X_{j}Z_{m,k},W_{m,j}W_{m,k})$$

$$=\frac{N_{s}}{N_{1}N_{2}}\left[ E\left( X_{j}Z_{m,k}W_{m,j}W_{m,k} \right)-E\left( X_{j}Z_{m,k} \right)E\left( W_{m,j}W_{m,k} \right) \right]$$

$$=\frac{N_{s}}{N_{1}N_{2}}\left[ E\left( X_{j}Z_{m,k}W_{m,j}W_{m,k} \right)-\frac{1}{2}{r_{jk}}^{2} \right]$$

$$=\frac{N_{s}}{N_{1}N_{2}}\left[ \frac{1}{2}+cov\left( X_{j}W_{m,j},Z_{m,k}W_{m,k} \right)-\frac{1}{2}{r_{jk}}^{2} \right]$$

since $E\left( X_{j}Z_{m,k}W_{m,j}W_{m,k} \right)= cov\left( X_{j}W_{m,j},Z_{m,k}W_{m,k} \right)+E\left( X_{j}W_{m,j} \right)E\left( Z_{m,k}W_{m,k} \right)= cov\left( X_{j}W_{m,j},Z_{m,k}W_{m,k} \right)+\frac{1}{2}$

$$\therefore E\left( {\boldsymbol{X}_{\boldsymbol{j}}}^{\boldsymbol{T}}{\boldsymbol{Z}_{\boldsymbol{m,k}}\boldsymbol{W}_{\boldsymbol{m,k}}}^{\boldsymbol{T}}\boldsymbol{W}_{\boldsymbol{m,j}} \right)\approx N_{1}N_{2}\left( \frac{1}{2}{r_{jk}}^{2}+\frac{N_{s}}{N_{1}N_{2}}\left[ \frac{1}{2}+cov\left( X_{j}W_{m,j},Z_{m,k}W_{m,k} \right)-\frac{1}{2}{r_{jk}}^{2} \right] \right)$$

Taking the summation over M loci,

$$\sum_{k=1}^{M} E\left( {\boldsymbol{X}_{\boldsymbol{j}}}^{\boldsymbol{T}}{\boldsymbol{Z}_{\boldsymbol{m}\boldsymbol{,}\boldsymbol{k}}\boldsymbol{W}_{\boldsymbol{m}\boldsymbol{,}\boldsymbol{k}}}^{\boldsymbol{T}}\boldsymbol{W}_{\boldsymbol{m}\boldsymbol{,}\boldsymbol{j}} \right)\approx N_{1}N_{2}\left( \frac{1}{2}\sum_{k=1}^{M} {r_{jk}}^{2}+\sum_{k=1}^{M} \frac{N_{s}}{N_{1}N_{2}}\left[ \frac{1}{2}+cov\left( X_{j}W_{m,j},Z_{m,k}W_{m,k} \right)-\frac{1}{2}{r_{jk}}^{2} \right] \right)$$

$$\approx N_{1}N_{2}\left( \frac{1}{2}l_{j}+\frac{{MN}_{s}}{{2N}_{1}N_{2}}+\frac{N_{s}\sum_{1}^{M} cov\left( X_{j}W_{m,j},Z_{m,k}U_{k} \right)}{N_{1}N_{2}}-\frac{N_{s}l_{j}}{{2N}_{1}N_{2}} \right)$$

$$\approx N_{1}N_{2}\left( \frac{l_{j}}{2}+\frac{{MN}_{s}}{{2N}_{1}N_{2}} \right)$$

since the number of SNPs in LD with the index variant is small compared to the number of SNPs across the genome that influence the trait.

Therefore:

$$E\left( \boldsymbol{X}_{\boldsymbol{j}}^{\boldsymbol{T}}\boldsymbol{Z}_{\boldsymbol{m}}\boldsymbol{W}_{\boldsymbol{m}}^{\boldsymbol{T}}\boldsymbol{W}_{\boldsymbol{m,j}} \right)\approx N_{1}N_{2}\left( \frac{l_{j}}{2}+\frac{{MN}_{s}}{{2N}_{1}N_{2}} \right)$$

To calculate the expectation $E\left( \boldsymbol{X}_{\boldsymbol{j}}^{\boldsymbol{T}}\boldsymbol{Z}_{\boldsymbol{m}}\boldsymbol{W}_{\boldsymbol{p}}^{\boldsymbol{T}}\boldsymbol{W}_{\boldsymbol{m,j}} \right)$, we first calculate $E\left( {\boldsymbol{X}_{\boldsymbol{j}}}^{\boldsymbol{T}}{\boldsymbol{Z}_{\boldsymbol{m,k}}\boldsymbol{W}_{\boldsymbol{p,k}}}^{\boldsymbol{T}}\boldsymbol{W}_{\boldsymbol{m,j}} \right)$ between SNPs *j* and *k* before summing across *k* =1 to *M* loci.

$$E\left( {\boldsymbol{X}_{\boldsymbol{j}}}^{\boldsymbol{T}}{\boldsymbol{Z}_{\boldsymbol{m,k}}\boldsymbol{W}_{\boldsymbol{p,k}}}^{\boldsymbol{T}}\boldsymbol{W}_{\boldsymbol{m,j}} \right)=N_{1}N_{2}E\left( \hat{r}_{X_{j}Z_{m,k}}\hat{r}_{W_{m,j}W_{p,k}} \right)$$

$$=N_{1}N_{2}\left( cov\left( \hat{r}_{X_{j}Z_{m,k}},\hat{r}_{W_{m,j}W_{p,k}} \right)+E\left( \hat{r}_{X_{j}Z_{m,k}} \right)E\left( \hat{r}_{W_{m,j}W_{p,k}} \right) \right)$$

$$\approx N_{1}N_{2}\left( cov\left( \hat{r}_{X_{j}Z_{m,k}},\hat{r}_{W_{m,j}W_{p,k}} \right) \right)$$

where we assume $E\left( \hat{r}_{X_{j}X_{k}} \right)\approx r_{jk}$.

In the case of genotyped mothers who report their own and their offspring’s phenotype:

$$cov\left( \hat{r}_{X_{j}Z_{m,k}},\hat{r}_{W_{m,j}W_{p,k}} \right)=cov\left( \frac{\sum_{i} X_{ij}Z_{m,ik}}{N_{1}},\frac{\sum_{i} W_{m,ij}W_{p,ik}}{N_{2}} \right)$$

$$=\frac{N_{s}}{N_{1}N_{2}}cov(X_{j}Z_{m,k},W_{m,j}W_{p,k})$$

$$=\frac{N_{s}}{N_{1}N_{2}}\left[ E\left( X_{j}Z_{m,k}W_{m,j}W_{p,k} \right)-E\left( X_{j}Z_{m,k} \right)E\left( W_{m,j}W_{p,k} \right) \right]$$

$$=\frac{N_{s}}{N_{1}N_{2}}\left[ E\left( X_{j}Z_{m,k}W_{m,j}W_{p,k} \right) \right]$$

$$=\frac{N_{s}}{N_{1}N_{2}}\left[ cov\left( X_{j}W_{m,j},Z_{m,k}W_{p,k} \right) \right]$$

since $E\left( X_{j}Z_{m,k}W_{m,j}W_{p,k} \right)= cov\left( X_{j}W_{m,j},Z_{m,k}W_{p,k} \right)+E\left( X_{j}W_{m,j} \right)E\left( Z_{m,k}W_{p,k} \right)= cov\left( X_{j}W_{m,j},Z_{m,k}W_{p,k} \right)$

$$\therefore E\left( {\boldsymbol{X}_{\boldsymbol{j}}}^{\boldsymbol{T}}{\boldsymbol{Z}_{\boldsymbol{m,k}}\boldsymbol{W}_{\boldsymbol{p,k}}}^{\boldsymbol{T}}\boldsymbol{W}_{\boldsymbol{m,j}} \right)\approx N_{1}N_{2}\left( \frac{N_{s}}{N_{1}N_{2}}\left[ cov\left( X_{j}W_{m,j},Z_{m,k}W_{p,k} \right) \right] \right)$$

Taking the summation over M loci,

$$\sum_{k=1}^{M} E\left( {\boldsymbol{X}_{\boldsymbol{j}}}^{\boldsymbol{T}}{\boldsymbol{Z}_{\boldsymbol{m}\boldsymbol{,}\boldsymbol{k}}\boldsymbol{W}_{\boldsymbol{p}\boldsymbol{,}\boldsymbol{k}}}^{\boldsymbol{T}}\boldsymbol{W}_{\boldsymbol{m}\boldsymbol{,}\boldsymbol{j}} \right)\approx N_{1}N_{2}\left( \sum_{k=1}^{M} \frac{N_{s}}{N_{1}N_{2}}\left[ cov\left( X_{j}W_{m,j},Z_{m,k}W_{p,k} \right) \right] \right)$$

$$\approx N_{1}N_{2}\left( \frac{N_{s}\sum_{1}^{M} cov\left( X_{j}W_{m,j},Z_{m,k}W_{p,k} \right)}{N_{1}N_{2}} \right)$$

$$\approx0$$

since the number of SNPs in LD with the index variant is small compared to the number of SNPs across the genome that influence the trait.

Therefore:

$$E\left( \boldsymbol{X}_{\boldsymbol{j}}^{\boldsymbol{T}}\boldsymbol{Z}_{\boldsymbol{m}}\boldsymbol{W}_{\boldsymbol{p}}^{\boldsymbol{T}}\boldsymbol{W}_{\boldsymbol{m,j}} \right)\approx0$$

To calculate the expectation $E\left( \boldsymbol{X}_{\boldsymbol{j}}^{\boldsymbol{T}}\boldsymbol{Z}_{\boldsymbol{p}}\boldsymbol{U}^{\boldsymbol{T}}\boldsymbol{W}_{\boldsymbol{m,j}} \right)$, we first calculate $E\left( {\boldsymbol{X}_{\boldsymbol{j}}}^{\boldsymbol{T}}\boldsymbol{Z}_{\boldsymbol{p,k}}\boldsymbol{U}_{\boldsymbol{k}}^{\boldsymbol{T}}\boldsymbol{W}_{\boldsymbol{m,j}} \right)$ between SNPs *j* and *k* before summing across *k* =1 to *M* loci.

$$E\left( {\boldsymbol{X}_{\boldsymbol{j}}}^{\boldsymbol{T}}\boldsymbol{Z}_{\boldsymbol{p,k}}\boldsymbol{U}_{\boldsymbol{k}}^{\boldsymbol{T}}\boldsymbol{W}_{\boldsymbol{m,j}} \right)=N_{1}N_{2}E\left( \hat{r}_{X_{j}Z_{p,k}}\hat{r}_{W_{m,j}U_{k}} \right)$$

$$=N_{1}N_{2}\left( cov\left( \hat{r}_{X_{j}Z_{p,k}},\hat{r}_{W_{m,j}U_{k}} \right)+E\left( \hat{r}_{X_{j}Z_{p,k}} \right)E\left( \hat{r}_{W_{m,j}U_{k}} \right) \right)$$

$$\approx N_{1}N_{2}\left( cov\left( \hat{r}_{X_{j}Z_{p,k}},\hat{r}_{W_{m,j}U_{k}} \right)+\frac{1}{4}{r_{jk}}^{2} \right)$$

where we assume $E\left( \hat{r}_{X_{j}X_{k}} \right)\approx r_{jk}$.

In the case of genotyped mothers who report their own and their offspring’s phenotype:

$$cov\left( \hat{r}_{X_{j}Z_{p,k}},\hat{r}_{W_{m,j}U_{k}} \right)=cov\left( \frac{\sum_{i} X_{ij}Z_{p,ik}}{N_{1}},\frac{\sum_{i} W_{m,ij}U_{ik}}{N_{2}} \right)$$

$$=\frac{N_{s}}{N_{1}N_{2}}cov(X_{j}Z_{p,k},W_{m,j}U_{k})$$

$$=\frac{N_{s}}{N_{1}N_{2}}\left[ E\left( X_{j}Z_{p,k}W_{m,j}U_{k} \right)-E\left( X_{j}Z_{p,k} \right)E\left( W_{m,j}U_{k} \right) \right]$$

$$=\frac{N_{s}}{N_{1}N_{2}}\left[ E\left( X_{j}Z_{p,k}W_{m,j}U_{k} \right)-\frac{1}{4}{r_{jk}}^{2} \right]$$

$$=\frac{N_{s}}{N_{1}N_{2}}\left[ \frac{1}{4}+cov\left( X_{j}W_{m,j},Z_{p,k}U_{k} \right)-\frac{1}{4}{r_{jk}}^{2} \right]$$

since $E\left( X_{j}Z_{p,k}W_{m,j}U_{k} \right)= cov\left( X_{j}W_{m,j},Z_{p,k}U_{k} \right)+E\left( X_{j}W_{m,j} \right)E\left( Z_{p,k}U_{k} \right)= cov\left( X_{j}W_{m,j},Z_{p,k}U_{k} \right)+\frac{1}{4}$

$$\therefore E\left( {\boldsymbol{X}_{\boldsymbol{j}}}^{\boldsymbol{T}}\boldsymbol{Z}_{\boldsymbol{p,k}}\boldsymbol{U}_{\boldsymbol{k}}^{\boldsymbol{T}}\boldsymbol{W}_{\boldsymbol{m,j}} \right)\approx N_{1}N_{2}\left( \frac{1}{4}{r_{jk}}^{2}+\frac{N_{s}}{N_{1}N_{2}}\left[ \frac{1}{4}+cov\left( X_{j}W_{m,j},Z_{p,k}U_{k} \right)-\frac{1}{4}{r_{jk}}^{2} \right] \right)$$

Taking the summation over M loci,

$$\sum_{k=1}^{M} E\left( {\boldsymbol{X}_{\boldsymbol{j}}}^{\boldsymbol{T}}\boldsymbol{Z}_{\boldsymbol{p}\boldsymbol{,}\boldsymbol{k}}\boldsymbol{U}_{\boldsymbol{k}}^{\boldsymbol{T}}\boldsymbol{W}_{\boldsymbol{m}\boldsymbol{,}\boldsymbol{j}} \right)\approx N_{1}N_{2}\left( \frac{1}{4}\sum_{k=1}^{M} {r_{jk}}^{2}+\sum_{k=1}^{M} \frac{N_{s}}{N_{1}N_{2}}\left[ \frac{1}{4}+cov\left( X_{j}W_{m,j},Z_{p,k}U_{k} \right)-\frac{1}{4}{r_{jk}}^{2} \right] \right)$$

$$\approx N_{1}N_{2}\left( \frac{1}{4}l_{j}+\frac{{MN}_{s}}{{4N}_{1}N_{2}}+\frac{N_{s}\sum_{1}^{M} cov\left( X_{j}W_{m,j},Z_{p,k}U_{k} \right)}{N_{1}N_{2}}-\frac{N_{s}l_{j}}{{4N}_{1}N_{2}} \right)$$

$$\approx N_{1}N_{2}\left( \frac{l_{j}}{4}+\frac{{MN}_{s}}{{4N}_{1}N_{2}} \right)$$

since the number of SNPs in LD with the index variant is small compared to the number of SNPs across the genome that influence the trait.

Therefore:

$$E\left( \boldsymbol{X}_{\boldsymbol{j}}^{\boldsymbol{T}}\boldsymbol{Z}_{\boldsymbol{p}}\boldsymbol{U}^{\boldsymbol{T}}\boldsymbol{W}_{\boldsymbol{m,j}} \right)\approx N_{1}N_{2}\left( \frac{l_{j}}{4}+\frac{{MN}_{s}}{{4N}_{1}N_{2}} \right)$$

To calculate the expectation $E\left( \boldsymbol{X}_{\boldsymbol{j}}^{\boldsymbol{T}}\boldsymbol{Z}_{\boldsymbol{p}}\boldsymbol{W}_{\boldsymbol{m}}^{\boldsymbol{T}}\boldsymbol{W}_{\boldsymbol{m,j}} \right)$, we first calculate $E\left( {\boldsymbol{X}_{\boldsymbol{j}}}^{\boldsymbol{T}}\boldsymbol{Z}_{\boldsymbol{p,k}}\boldsymbol{W}_{\boldsymbol{m,k}}^{\boldsymbol{T}}\boldsymbol{W}_{\boldsymbol{m,j}} \right)$ between SNPs *j* and *k* before summing across *k* =1 to *M* loci.

$$E\left( {\boldsymbol{X}_{\boldsymbol{j}}}^{\boldsymbol{T}}\boldsymbol{Z}_{\boldsymbol{p,k}}\boldsymbol{W}_{\boldsymbol{m,k}}^{\boldsymbol{T}}\boldsymbol{W}_{\boldsymbol{m,j}} \right)=N_{1}N_{2}E\left( \hat{r}_{X_{j}Z_{p,k}}\hat{r}_{W_{m,j}W_{m,k}} \right)$$

$$=N_{1}N_{2}\left( cov\left( \hat{r}_{X_{j}Z_{p,k}},\hat{r}_{W_{m,j}W_{m,k}} \right)+E\left( \hat{r}_{X_{j}Z_{p,k}} \right)E\left( \hat{r}_{W_{m,j}W_{m,k}} \right) \right)$$

$$\approx N_{1}N_{2}\left( cov\left( \hat{r}_{X_{j}Z_{p,k}},\hat{r}_{W_{m,j}W_{m,k}} \right)+\frac{1}{2}{r_{jk}}^{2} \right)$$

where we assume $E\left( \hat{r}_{X_{j}X_{k}} \right)\approx r_{jk}$.

In the case of genotyped mothers who report their own and their offspring’s phenotype:

$$cov\left( \hat{r}_{X_{j}Z_{p,k}},\hat{r}_{W_{m,j}W_{m,k}} \right)=cov\left( \frac{\sum_{i} X_{ij}Z_{p,ik}}{N_{1}},\frac{\sum_{i} W_{m,ij}W_{m,ik}}{N_{2}} \right)$$

$$=\frac{N_{s}}{N_{1}N_{2}}cov(X_{j}Z_{p,k},W_{m,j}W_{m,k})$$

$$=\frac{N_{s}}{N_{1}N_{2}}\left[ E\left( X_{j}Z_{p,k}W_{m,j}W_{m,k} \right)-E\left( X_{j}Z_{p,k} \right)E\left( W_{m,j}W_{m,k} \right) \right]$$

$$=\frac{N_{s}}{N_{1}N_{2}}\left[ E\left( X_{j}Z_{p,k}W_{m,j}W_{m,k} \right)-\frac{1}{2}{r_{jk}}^{2} \right]$$

$$=\frac{N_{s}}{N_{1}N_{2}}\left[ \frac{1}{2}+cov\left( X_{j}W_{m,j},Z_{p,k}W_{m,k} \right)-\frac{1}{2}{r_{jk}}^{2} \right]$$

since $E\left( X_{j}Z_{p,k}W_{m,j}W_{m,k} \right)= cov\left( X_{j}W_{m,j},Z_{p,k}W_{m,k} \right)+E\left( X_{j}W_{m,j} \right)E\left( Z_{p,k}W_{m,k} \right)= cov\left( X_{j}W_{m,j},Z_{p,k}W_{m,k} \right)+\frac{1}{2}$

$$\therefore E\left( {\boldsymbol{X}_{\boldsymbol{j}}}^{\boldsymbol{T}}\boldsymbol{Z}_{\boldsymbol{p,k}}\boldsymbol{W}_{\boldsymbol{m,k}}^{\boldsymbol{T}}\boldsymbol{W}_{\boldsymbol{m,j}} \right)\approx N_{1}N_{2}\left( \frac{1}{2}{r_{jk}}^{2}+\frac{N_{s}}{N_{1}N_{2}}\left[ \frac{1}{2}+cov\left( X_{j}W_{m,j},Z_{p,k}W_{m,k} \right)-\frac{1}{2}{r_{jk}}^{2} \right] \right)$$

Taking the summation over M loci,

$$\sum_{k=1}^{M} E\left( {\boldsymbol{X}_{\boldsymbol{j}}}^{\boldsymbol{T}}\boldsymbol{Z}_{\boldsymbol{p}\boldsymbol{,}\boldsymbol{k}}\boldsymbol{W}_{\boldsymbol{m}\boldsymbol{,}\boldsymbol{k}}^{\boldsymbol{T}}\boldsymbol{W}_{\boldsymbol{m}\boldsymbol{,}\boldsymbol{j}} \right)\approx N_{1}N_{2}\left( \frac{1}{2}\sum_{k=1}^{M} {r_{jk}}^{2}+\sum_{k=1}^{M} \frac{N_{s}}{N_{1}N_{2}}\left[ \frac{1}{2}+cov\left( X_{j}W_{m,j},Z_{p,k}W_{m,k} \right)-\frac{1}{2}{r_{jk}}^{2} \right] \right)$$

$$\approx N_{1}N_{2}\left( \frac{1}{2}l_{j}+\frac{{MN}_{s}}{{2N}_{1}N_{2}}+\frac{N_{s}\sum_{1}^{M} cov\left( X_{j}W_{m,j},Z_{p,k}W_{m,k} \right)}{N_{1}N_{2}}-\frac{N_{s}l_{j}}{{2N}_{1}N_{2}} \right)$$

$$\approx N_{1}N_{2}\left( \frac{l_{j}}{2}+\frac{{MN}_{s}}{{2N}_{1}N_{2}} \right)$$

since the number of SNPs in LD with the index variant is small compared to the number of SNPs across the genome that influence the trait.

Therefore:

$$E\left( \boldsymbol{X}_{\boldsymbol{j}}^{\boldsymbol{T}}\boldsymbol{Z}_{\boldsymbol{p}}\boldsymbol{W}_{\boldsymbol{m}}^{\boldsymbol{T}}\boldsymbol{W}_{\boldsymbol{m,j}} \right)\approx N_{1}N_{2}\left( \frac{l_{j}}{2}+\frac{{MN}_{s}}{{2N}_{1}N_{2}} \right)$$

To calculate the expectation $E\left( \boldsymbol{X}_{\boldsymbol{j}}^{\boldsymbol{T}}\boldsymbol{Z}_{\boldsymbol{p}}\boldsymbol{W}_{\boldsymbol{p}}^{\boldsymbol{T}}\boldsymbol{W}_{\boldsymbol{m,j}} \right)$, we first calculate $E\left( {\boldsymbol{X}_{\boldsymbol{j}}}^{\boldsymbol{T}}\boldsymbol{Z}_{\boldsymbol{p,k}}\boldsymbol{W}_{\boldsymbol{p,k}}^{\boldsymbol{T}}\boldsymbol{W}_{\boldsymbol{m,j}} \right)$ between SNPs *j* and *k* before summing across *k* =1 to *M* loci.

$$E\left( {\boldsymbol{X}_{\boldsymbol{j}}}^{\boldsymbol{T}}\boldsymbol{Z}_{\boldsymbol{p,k}}\boldsymbol{W}_{\boldsymbol{p,k}}^{\boldsymbol{T}}\boldsymbol{W}_{\boldsymbol{m,j}} \right)=N_{1}N_{2}E\left( \hat{r}_{X_{j}Z_{p,k}}\hat{r}_{W_{m,j}W_{p,k}} \right)$$

$$=N_{1}N_{2}\left( cov\left( \hat{r}_{X_{j}Z_{p,k}},\hat{r}_{W_{m,j}W_{p,k}} \right)+E\left( \hat{r}_{X_{j}Z_{p,k}} \right)E\left( \hat{r}_{W_{m,j}W_{p,k}} \right) \right)$$

$$\approx N_{1}N_{2}\left( cov\left( \hat{r}_{X_{j}Z_{p,k}},\hat{r}_{W_{m,j}W_{p,k}} \right) \right)$$

where we assume $E\left( \hat{r}_{X_{j}X_{k}} \right)\approx r_{jk}$.

In the case of genotyped mothers who report their own and their offspring’s phenotype:

$$cov\left( \hat{r}_{X_{j}Z_{p,k}},\hat{r}_{W_{m,j}W_{p,k}} \right)=cov\left( \frac{\sum_{i} X_{ij}Z_{p,ik}}{N_{1}},\frac{\sum_{i} W_{m,ij}W_{p,ik}}{N_{2}} \right)$$

$$=\frac{N_{s}}{N_{1}N_{2}}cov(X_{j}Z_{p,k},W_{m,j}W_{p,k})$$

$$=\frac{N_{s}}{N_{1}N_{2}}\left[ E\left( X_{j}Z_{p,k}W_{m,j}W_{p,k} \right)-E\left( X_{j}Z_{p,k} \right)E\left( W_{m,j}W_{p,k} \right) \right]$$

$$=\frac{N_{s}}{N_{1}N_{2}}\left[ E\left( X_{j}Z_{p,k}W_{m,j}W_{p,k} \right) \right]$$

$$=\frac{N_{s}}{N_{1}N_{2}}\left[ cov\left( X_{j}W_{m,j},Z_{p,k}W_{p,k} \right) \right]$$

since $E\left( X_{j}Z_{p,k}W_{m,j}W_{p,k} \right)= cov\left( X_{j}W_{m,j},Z_{p,k}W_{p,k} \right)+E\left( X_{j}W_{m,j} \right)E\left( Z_{p,k}W_{p,k} \right)= cov\left( X_{j}W_{m,j},Z_{p,k}W_{p,k} \right)$

$$\therefore E\left( {\boldsymbol{X}_{\boldsymbol{j}}}^{\boldsymbol{T}}\boldsymbol{Z}_{\boldsymbol{p,k}}\boldsymbol{W}_{\boldsymbol{p,k}}^{\boldsymbol{T}}\boldsymbol{W}_{\boldsymbol{m,j}} \right)\approx N_{1}N_{2}\left( \frac{N_{s}}{N_{1}N_{2}}\left[ cov\left( X_{j}W_{m,j},Z_{p,k}W_{p,k} \right) \right] \right)$$

Taking the summation over M loci,

$$\sum_{k=1}^{M} E\left( {\boldsymbol{X}_{\boldsymbol{j}}}^{\boldsymbol{T}}\boldsymbol{Z}_{\boldsymbol{p}\boldsymbol{,}\boldsymbol{k}}\boldsymbol{W}_{\boldsymbol{p}\boldsymbol{,}\boldsymbol{k}}^{\boldsymbol{T}}\boldsymbol{W}_{\boldsymbol{m}\boldsymbol{,}\boldsymbol{j}} \right)\approx N_{1}N_{2}\left( \sum_{k=1}^{M} \frac{N_{s}}{N_{1}N_{2}}\left[ cov\left( X_{j}W_{m,j},Z_{p,k}W_{p,k} \right) \right] \right)$$

$$\approx N_{1}N_{2}\left( \frac{N_{s}\sum_{1}^{M} cov\left( X_{j}W_{m,j},Z_{p,k}W_{p,k} \right)}{N_{1}N_{2}} \right)$$

$$\approx0$$

since the number of SNPs in LD with the index variant is small compared to the number of SNPs across the genome that influence the trait.

Therefore:

$$E\left( \boldsymbol{X}_{\boldsymbol{j}}^{\boldsymbol{T}}\boldsymbol{Z}_{\boldsymbol{p}}\boldsymbol{W}_{\boldsymbol{p}}^{\boldsymbol{T}}\boldsymbol{W}_{\boldsymbol{m,j}} \right)\approx0$$

### S14. The sampling correlation between regression coefficients derived from a marginal GWAS of own phenotype on own genotype, and a marginal GWAS of offspring phenotype on maternal (paternal) genotype is approximately equal to the bivariate LD score regression intercept

Let Y_O_ and G_O_ be ordered column vectors of size N_O_ x 1 containing the N_O_ offspring phenotypes and their corresponding genotypes respectively. Let Y_M_ and G_M_ be ordered column vectors of size N_M_ x 1 containing the N_M_ mean centred offspring phenotypes and the corresponding mean centred genotypes of the individual’s mother respectively. Without loss of generality, assume the first N_MO_ individuals in the vectors are overlapping samples of genotyped mother-offspring pairs where the offspring has been phenotyped. In other words, the entries of Y_O_ and Y_M_ should be identical for these individuals, whereas the entries of G_O_ and G_M_ should be correlated 0.5. Assume that the next N_S_ individuals in the vectors are genotyped mothers who report their own phenotype and their offspring’s phenotype. In other words, the entries of G_O_ and G_M_ should be identical for these individuals, whereas the entries for Y_O_ and Y_M_ will differ being the reported offspring phenotype and the phenotype for its mother respectively. At the locus, regress offspring’s phenotype on offspring genotype. Also separately regress offspring phenotype on mother’s genotype. What is the sampling covariance between the estimated marginal regression coefficients $\hat{\beta}_{O}$ and $\hat{\beta}_{M}$ from the respective GWAS and the correlation between the two estimators?

$$Cov\left( \hat{\beta}_{O},\hat{\beta}_{M} \right)=Cov\left( \frac{G_{O}^{T}Y_{O}}{G_{O}^{T}G_{O}},\frac{G_{M}^{T}Y_{M}}{G_{M}^{T}G_{M}} \right)=Cov\left( \frac{G_{O}^{T}u_{O}}{G_{O}^{T}G_{O}},\frac{G_{M}^{T}u_{M}}{G_{M}^{T}G_{M}} \right)=\frac{G_{O}^{T}E(u_{O}u_{M}^{T})G_{M}}{G_{O}^{T}G_{O}G_{M}^{T}G_{M}}$$

$$E\left( u_{O}u_{M}^{T} \right)=Cov\left( u_{O}u_{M}^{T} \right)\approx Cov\left( Y_{O}Y_{M}^{T} \right)$$

$$=\left( \begin{matrix} \sigma_{Y}^{2}\mathbf{I}_{N_{\mathrm{MO}}\times N_{\mathrm{MO}}} & 0 & 0 & 0 \\ 0 & Cov(Y_{O,1},Y_{M,1})\mathbf{I}_{N_{S}\times N_{S}} & 0 & 0 \\ 0 & 0 & 0 & 0 \\ 0 & 0 & 0 & 0 \end{matrix} \right)\in\mathbb{R}^{N_{O}\times N_{M}}$$

Consequently:

$$Cov\left( \hat{\beta}_{O},\hat{\beta}_{M} \right)\cong\frac{\sigma_{Y}^{2}\sum_{i=1}^{N_{MO}} G_{O,i}G_{M,i}+Cov\left( Y_{O,N_{MO+1}},Y_{M,N_{MO+1}} \right)\sum_{i=N_{MO}+1}^{N_{MO}+N_{S}} G_{O,i}G_{M,i}}{G_{O}^{T}G_{O}G_{M}^{T}G_{M}}$$

$$\cong\frac{\frac{1}{2}\sigma_{Y}^{2}N_{MO}var\left( G_{O,1} \right)+Cov\left( Y_{O,N_{MO+1}},Y_{M,N_{MO+1}} \right)N_{S}var\left( G_{O,1} \right)}{N_{O}N_{M}var\left( G_{O,1} \right)var\left( G_{M,1} \right)}$$

$$\cong\frac{\frac{1}{2}\sigma_{Y}^{2}N_{MO}+Cov\left( Y_{O,N_{MO+1}},Y_{M,N_{MO+1}} \right)N_{S}}{N_{O}N_{M}var\left( G_{M,1} \right)}$$

$$= \frac{\frac{1}{2}N_{MO}+{\rho_{S}N}_{S}}{\sqrt{N_{O}N_{M}}}\times\mathrm{SE}(\hat{\beta}_{O})\times\mathrm{SE}(\hat{\beta}_{M})$$

where $\rho_{S}$ is the phenotypic correlation between own phenotype and offspring phenotype in the mothers who report their own phenotype and their offspring phenotype.

It follows that the expected correlation between the regression coefficients is:

$$Corr\left( \hat{\beta}_{O},\hat{\beta}_{M} \right) \cong\frac{\frac{1}{2}N_{MO}+{\rho_{S}N}_{S}}{\sqrt{N_{O}N_{M}}}$$

This has the same form as the intercept from bivariate LD score regression.

Similar results hold for a GWAS of own phenotype on own genotype, and a GWAS of offspring phenotype on paternal genotype. This has the same form as the intercept from bivariate LD score regression of a GWAS of offspring phenotype on maternal genotype, and a GWAS of offspring phenotype on paternal genotype.

A similar derivation shows that:

$$Corr\left( \hat{\beta}_{M},\hat{\beta}_{P} \right) \cong0$$

in the case of randomly mating individuals, where $\hat{\beta}_{M}$ is the estimated regression coefficient of a marginal regression of offspring phenotype on maternal genotype, and where $\hat{\beta}_{P}$ is the estimated regression coefficient of a marginal regression of offspring phenotype on paternal genotype.

### S15. Closed form parameter estimates and their standard errors

Variance component estimates can also be obtained by solving equations 8 through 13 which gives:

$$\hat{h}_{d}^{2}=4{gvar}_{own}+{gvar}_{mat}+{gvar}_{pat}-4{gcov}_{own,mat}-4{gcov}_{own,pat}+2{gcov}_{mat,pat}$$

$$\hat{h}_{m}^{2}={gvar}_{own}+\frac{9{gvar}_{mat}}{4}+\frac{{gvar}_{pat}}{4}-3{gcov}_{own,mat}-{gcov}_{own,pat}+\frac{3{gcov}_{mat,pat}}{2}$$

$$\hat{h}_{p}^{2}={gvar}_{own}+\frac{{gvar}_{mat}}{4}+\frac{{9gvar}_{pat}}{4}-{gcov}_{own,mat}-3{gcov}_{own,pat}+\frac{3{gcov}_{mat,pat}}{2}$$

$$\hat{\rho}_{g,dm}=-2{gvar}_{own}-\frac{{3gvar}_{mat}}{2}-\frac{{gvar}_{pat}}{2}+4{gcov}_{own,mat}+2{gcov}_{own,pat}-2{gcov}_{mat,pat}$$

$$\hat{\rho}_{g,dp}=-2{gvar}_{own}-\frac{{gvar}_{mat}}{2}-\frac{3{gvar}_{pat}}{2}+2{gcov}_{own,mat}+4{gcov}_{own,pat}-2{gcov}_{mat,pat}$$

$$\hat{\rho}_{g,mp}={gvar}_{own}+\frac{3{gvar}_{mat}}{4}+\frac{{3gvar}_{pat}}{4}-2{gcov}_{own,mat}-2{gcov}_{own,pat}+\frac{5{gcov}_{mat,pat}}{2}$$

In matrix notation, this is equivalent to

$$\hat{\boldsymbol{\theta}}=\boldsymbol{C}^{\boldsymbol{-}\boldsymbol{1}}\boldsymbol{\eta}$$

where, $\hat{\boldsymbol{\theta}}=\left( \hat{h}_{d}^{2}, \hat{h}_{m}^{2}, \hat{h}_{p}^{2}, \hat{\rho}_{g,dm}, \hat{\rho}_{g,dp}, \hat{\rho}_{g,mp} \right)^{T}$ is the vector of parameter estimates, and

$\boldsymbol{\eta}=\left( {gvar}_{own}, {gvar}_{mat}, {gvar}_{pat}, {gcov}_{own,mat}, {gcov}_{own,pat}, {gcov}_{mat,pat} \right)^{T}$ is a vector consisting of SNP heritabilities from univariate LDSC regression of GWAS of own phenotype on own genotype (${gvar}_{own}$), offspring phenotype on maternal genotype (${gvar}_{mat}$) and offspring phenotype on paternal genotype (${gvar}_{pat}$), as well as genetic covariances (${gcov}_{own,mat}, {gcov}_{own,pat}, {gcov}_{mat,pat}$) derived from bivariate LD score regression. The inverse of the matrix of coefficients from equations 8 through 13 is given by:

$$\boldsymbol{C}^{\boldsymbol{-}\boldsymbol{1}}=\left( \begin{matrix} 4 & 1 & 1 & -4 & -4 & 2 \\ 1 & 9/4 & 1/4 & -3 & -1 & 3/2 \\ 1 & 1/4 & 9/4 & -1 & -3 & 3/2 \\ -2 & -3/2 & -1/2 & 4 & 2 & -2 \\ -2 & -1/2 & -3/2 & 2 & 4 & -2 \\ 1 & 3/4 & 3/4 & -2 & -2 & 5/2 \end{matrix} \right)$$

The sampling variances of the parameter estimates in $\hat{\boldsymbol{\theta}}$ can be obtained by:

$$var\left( \hat{\boldsymbol{\theta}} \right)=\boldsymbol{C}^{\boldsymbol{-1}}\boldsymbol{V}{\boldsymbol{C}^{\boldsymbol{-1}}}^{\boldsymbol{T}}\boldsymbol{,}$$

where $\boldsymbol{V}=var(\boldsymbol{\eta})$ is the sampling variance-covariance matrix of $\boldsymbol{\eta}.$ The LDSC function in the GenomicSEM software package (Grotzinger, et al. 2019) provides estimates of the elements of **V**, which represent the sampling covariances of $\boldsymbol{\eta}$, obtained using a jackknife resampling procedure.

### S16. ODIN gSEM example code

#############################

\# ODIN gSEM example code	#

#############################

\# The following ODIN gSEM can be used to partition genetic variation in a trait into indirect maternal, indirect paternal and direct components and their covariances.

\#

\# Requires:

\#	- marginal GWAS of own phenotype regressed on own genotype ("Own_GWAS.gz"),

\#	- marginal GWAS of offspring phenotype regressed upon the genotype of their mother ("Maternal_GWAS.gz")

\#	- marginal GWAS of offspring phenotype regressed upon the genotype of their father ("Paternal_GWAS.gz")

\#

\# We also provide example code for estimating direct and indirect genetic effects at individuals SNPs (see the section on Multivariate GWAS)

\# Lastly, we provide example code for meta-analysing marginal GWAS at individual SNPs under the assumption that direct effects only contribute to the trait (see the section on Meta-analysis)

library(GenomicSEM)

ncores <- as.integer(Sys.getenv("SLURM_CPUS_PER_TASK", "1"))

#---------------------------#

\# Munge data

#---------------------------#

files	<- c("Own_GWAS.gz", "Maternal_GWAS.gz", "Paternal_GWAS.gz")

hm3	<- "eur_w_ld_chr/w_hm3.snplist"

trait.names	<- c("OwnGWAS","MaternalGWAS", "PaternalGWAS")

N = c(NA, NA, NA) # Use sample size column from data

munge(files=files,hm3=hm3, trait.names=trait.names, N=N, parallel = TRUE, cores = ncores)	# Munging summary statistics

#---------------------------#

\# Run LDSC

#---------------------------#

traits	<- c("OwnGWAS.sumstats.gz", "MaternalGWAS.sumstats.gz", "PaternalGWAS.sumstats.gz")	# Munged summary statistics

ld	<- "eur_w_ld_chr/"	# Path to LD score reference panel

wld	<- "eur_w_ld_chr/"	# Path to LD score reference panel

LDSC_results	<- ldsc(traits=traits, sample.prev=c(NA,NA,NA), population.prev=c(NA,NA,NA),

ld=ld, wld=wld, trait.names=trait.names) # sample and population.prev is NA for continuous traits

#---------------------------#

\# Specify the ODIN gSEM

#---------------------------#

\# Trait names specified above must match the names given to the summary statistics specified in model

ODIN_gSEM_model <- '	#Model name

Maternal =~ 1*MaternalGWAS + .5*OwnGWAS	# Loading maternal summary statistics on maternal latent variable

Paternal =~ 1*PaternalGWAS + .5*OwnGWAS	# Loading paternal summary statistics on paternal latent variable

Own =~ 1*OwnGWAS + .5*MaternalGWAS +	.5*PaternalGWAS	# Loading Own summary statistics on Own latent variable

MaternalGWAS ~~ 0*MaternalGWAS + 0*OwnGWAS + 0*PaternalGWAS # Setting all the residual covariance’s to zero

OwnGWAS ~~ 0*OwnGWAS + 0*PaternalGWAS

PaternalGWAS ~~ 0*PaternalGWAS

Maternal ~~ covdm*Own	# Estimating covariances between latent variables

Paternal ~~ covdp*Own

Paternal ~~ covmp*Maternal

Maternal ~~ varm*Maternal

Paternal ~~ varp*Paternal

Own ~~ vard*Own

corMaternal_Own := covdm/(sqrt(vard)*sqrt(varm))	# Calculating correlations between the latent variables

corPaternal_Own := covdp/(sqrt(vard)*sqrt(varp))

corMaternal_Paternal := covmp/(sqrt(varm)*sqrt(varp))

'

Estimation	<- "DWLS"	# Specifying the estimation method to use

std.lv	<- FALSE	# Specifying whether variances of latent variables should be set to 1

ODIN_results	<- usermodel(covstruc=LDSC_results, model=ODIN_gSEM_model, estimation=Estimation, CFIcalc = TRUE) # Running model

ODIN_results	# Printing results of model ODIN_gSEM_model

#---------------------------#

\# Multivariate GWAS

#---------------------------#

ref <- "eur_w_ld_chr/reference.1000G.maf.0.005.txt.gz"

sumstats <- sumstats(files = files, ref = ref, trait.names = trait.names, N = N,

se.logit = c(FALSE, FALSE, FALSE), OLS = c(TRUE, TRUE, TRUE), linprob = c(FALSE, FALSE, FALSE),

parallel = TRUE, cores = ncores)

multivariateGWAS_model <- '	#Model name

Maternal =~ 1*MaternalGWAS + .5*OwnGWAS	# Loading maternal summary statistics on maternal latent variable

Paternal =~ 1*PaternalGWAS + .5*OwnGWAS	# Loading paternal summary statistics on paternal latent variable

Own =~ 1*OwnGWAS + .5*MaternalGWAS +	.5*PaternalGWAS	# Loading Own summary statistics on Own latent variable

MaternalGWAS ~~ 0*MaternalGWAS + 0*OwnGWAS + 0*PaternalGWAS # Setting all the residual covariance’s to zero

OwnGWAS ~~ 0*OwnGWAS + 0*PaternalGWAS

PaternalGWAS ~~ 0*PaternalGWAS

Maternal ~~ covdm*Own	# Estimating covariances between latent variables

Paternal ~~ covdp*Own

Paternal ~~ covmp*Maternal

Maternal ~~ varm*Maternal

Paternal ~~ varp*Paternal

Own ~~ vard*Own

Own ~ SNP

Maternal ~ SNP

Paternal ~ SNP

'

multivariateGWAS_results <- userGWAS(covstruc = LDSC_results, SNPs = sumstats, model = multivariateGWAS_model, sub=c("Own~SNP", "Maternal~SNP", "Paternal~SNP"),

smooth_check=TRUE, fix_measurement=TRUE, Q_SNP=TRUE, parallel = TRUE, cores = ncores)

#---------------------------#

\# Meta-analysis

#---------------------------#

meta_analysis_model <- '	#Model name

Maternal =~ 1*MaternalGWAS + .5*OwnGWAS	# Loading maternal summary statistics on maternal latent variable

Paternal =~ 1*PaternalGWAS + .5*OwnGWAS	# Loading paternal summary statistics on paternal latent variable

Own =~ 1*OwnGWAS + .5*MaternalGWAS +	.5*PaternalGWAS	# Loading Own summary statistics on Own latent variable

MaternalGWAS ~~ 0*MaternalGWAS + 0*OwnGWAS + 0*PaternalGWAS # Setting all the residual covariance’s to zero

OwnGWAS ~~ 0*OwnGWAS + 0*PaternalGWAS

PaternalGWAS ~~ 0*PaternalGWAS

Maternal ~~ covdm*Own	# Estimating covariances between latent variables

Paternal ~~ covdp*Own

Paternal ~~ covmp*Maternal

Maternal ~~ varm*Maternal

Paternal ~~ varp*Paternal

Own ~~ vard*Own

Own ~ SNP

Maternal ~ 0*SNP

Paternal ~ 0*SNP

'

meta_analysis_results <- userGWAS(covstruc = LDSC_results, SNPs = sumstats, model = meta_analysis_model, sub=c("Own~SNP"),

smooth_check=TRUE, fix_measurement=TRUE, Q_SNP=TRUE, parallel = TRUE, cores = ncores)

### S17. ODIN gSEM example code for a maternal trait

################################################

\# ODIN gSEM example code for a maternal trait #

################################################

\# The following ODIN gSEM example code enables partitioning of genetic variation in a maternal trait into direct and indirect offspring components and their covariance.

\# Requires:

\#	- marginal GWAS of own phenotype regressed on own genotype ("Own_GWAS.gz")

\#	- marginal GWAS of maternal phenotype regressed upon the genotype of their offspring ("Offspring_GWAS.gz")

\#

\# We also provide example code for estimating direct and indirect genetic effects at individuals SNPs (see the section on Multivariate GWAS)

\# Lastly, we provide example code for meta-analysing marginal GWAS at individual SNPs under the assumption that direct effects only contribute to the trait (see the section on Meta-analysis)

library(GenomicSEM)

ncores <- as.integer(Sys.getenv("SLURM_CPUS_PER_TASK", "1"))

#---------------------------#

\# Munge data

#---------------------------#

files	<- c("Own_GWAS.gz", "Offspring_GWAS.gz")

hm3	<- "eur_w_ld_chr/w_hm3.snplist"

trait.names	<- c("OwnGWAS","OffspringGWAS")

N = c(NA, NA) # Use sample size column from data

munge(files=files, hm3=hm3, trait.names=trait.names, N=N, parallel = TRUE, cores = ncores)	# Munging summary statistics

#---------------------------#

\# Run LDSC

#---------------------------#

traits	<- c("OwnGWAS.sumstats.gz", "OffspringGWAS.sumstats.gz")	# Munged summary statistics

ld	<- "eur_w_ld_chr/"	# Path to LD score reference panel

wld	<- "eur_w_ld_chr/"	# Path to LD score reference panel

LDSC_results	<- ldsc(traits=traits, sample.prev=c(NA,NA), population.prev=c(NA,NA),

ld=ld, wld=wld, trait.names=trait.names) # sample and population.prev is NA for continuous traits

#---------------------------#

\# Specify gSEM

#---------------------------#

\# Trait names specified above must match the names given to the summary statistics specified in model

gSEM_model <- '	#Model name

Own =~ 1*OwnGWAS + .5*OffspringGWAS	# Loading own summary statistics on own latent variable

Offspring =~ 1*OffspringGWAS + .5*OwnGWAS	# Loading offspring summary statistics on offspring latent variable

OwnGWAS ~~ 0*OwnGWAS + 0*OffspringGWAS # Setting all the residual covariance’s to zero

OffspringGWAS ~~ 0*OwnGWAS

Own ~~ covdo*Offspring	# Estimating covariances between latent variables

Own ~~ vard*Own

Offspring ~~ varo*Offspring

corOwn_Offspring := covdo/(sqrt(vard)*sqrt(varo))	# Calculating correlations between the latent variables

'

Estimation	<- "DWLS"	# Specifying the estimation method to use

std.lv	<- FALSE	# Specifying whether variances of latent variables should be set to 1

results	<- usermodel(covstruc=LDSC_results, model=gSEM_model, estimation=Estimation, CFIcalc = TRUE) # Running model

results	# Printing results of model run

#---------------------------#

\# Multivariate GWAS

#---------------------------#

ref <- "eur_w_ld_chr/reference.1000G.maf.0.005.txt.gz"

sumstats <- sumstats(files = files, ref = ref, trait.names = trait.names,

se.logit = c(FALSE, FALSE), OLS = c(TRUE, TRUE), linprob = c(FALSE, FALSE), N = N,

parallel = TRUE, cores=ncores)

multivariateGWAS_model <- '	#Model name

Own =~ 1*OwnGWAS + .5*OffspringGWAS	# Loading own summary statistics on own latent variable

Offspring =~ 1*OffspringGWAS + .5*OwnGWAS	# Loading offspring summary statistics on offspring latent variable

OwnGWAS ~~ 0*OwnGWAS + 0*OffspringGWAS # Setting all the residual covariance’s to zero

OffspringGWAS ~~ 0*OwnGWAS

Own ~~ covdo*Offspring	# Estimating covariances between latent variables

Own ~~ vard*Own

Offspring ~~ varo*Offspring

Own ~ SNP

Offspring ~ SNP

'

multivariateGWAS_results <- userGWAS(covstruc = LDSC_results, SNPs = sumstats, model = multivariateGWAS_model, sub=c("Own~SNP", "Offspring~SNP"),

smooth_check=TRUE, fix_measurement=TRUE, Q_SNP=TRUE, parallel = TRUE, cores = ncores)

#---------------------------#

\# Meta-analysis

#---------------------------#

meta_analysis_model <- '	#Model name

Own =~ 1*OwnGWAS + .5*OffspringGWAS	# Loading own summary statistics on own latent variable

Offspring =~ 1*OffspringGWAS + .5*OwnGWAS	# Loading offspring summary statistics on offspring latent variable

OwnGWAS ~~ 0*OwnGWAS + 0*OffspringGWAS # Setting all the residual covariance’s to zero

OffspringGWAS ~~ 0*OwnGWAS

Own ~~ covdo*Offspring	# Estimating covariances between latent variables

Own ~~ vard*Own

Offspring ~~ varo*Offspring

Own ~ SNP

Offspring ~ 0*SNP

'

meta_analysis_results <- userGWAS(covstruc = LDSC_results, SNPs = sumstats, model = meta_analysis_model, sub=c("Own~SNP"),

smooth_check=TRUE, fix_measurement=TRUE, Q_SNP=TRUE, parallel = TRUE, cores = ncores)
