## Supplementary figures and images for "LD score regression estimates are biased when indirect genetic effects contribute to trait variation"

### Supplementary Figure 1

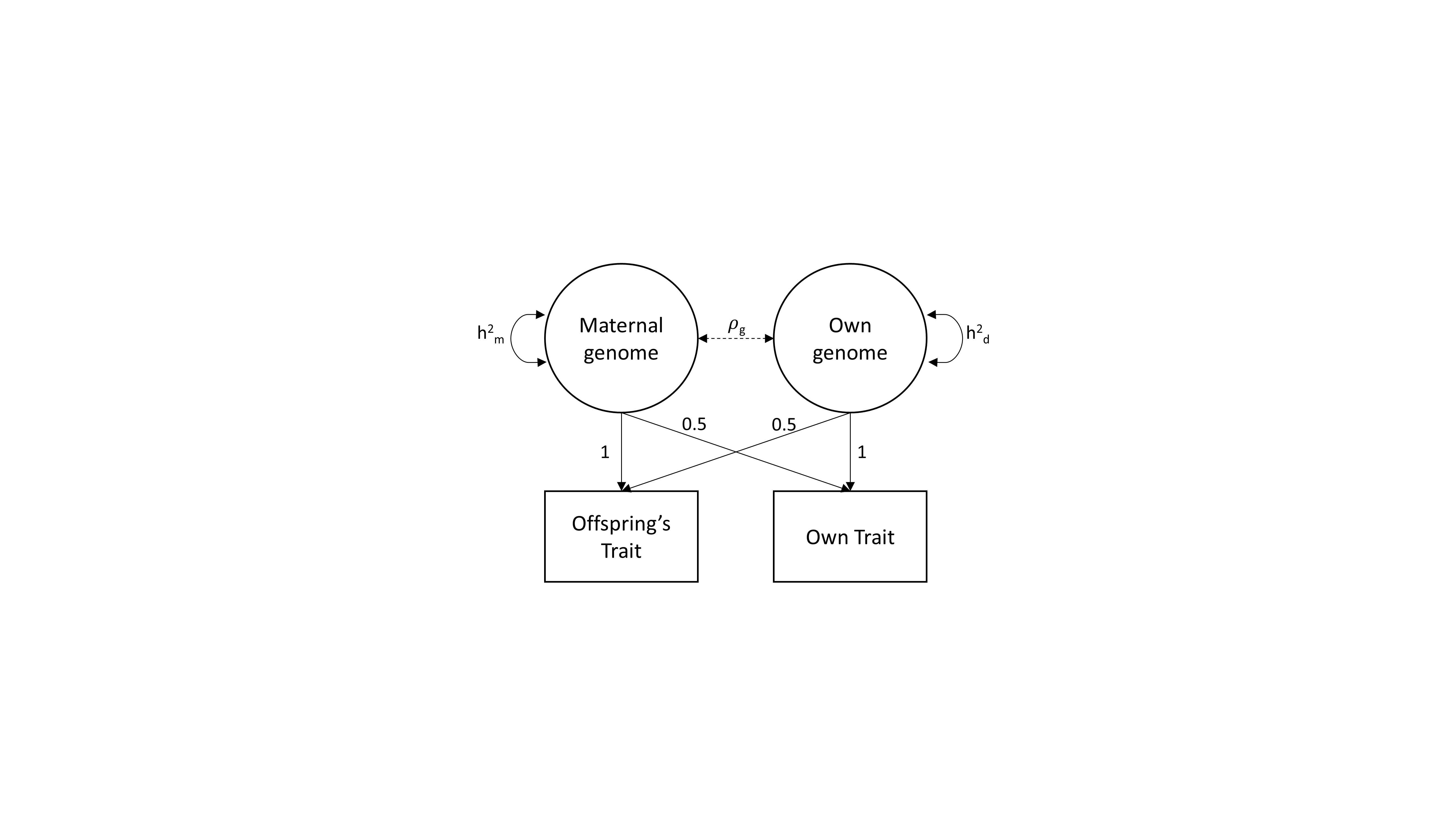

### Supplementary Figure 2

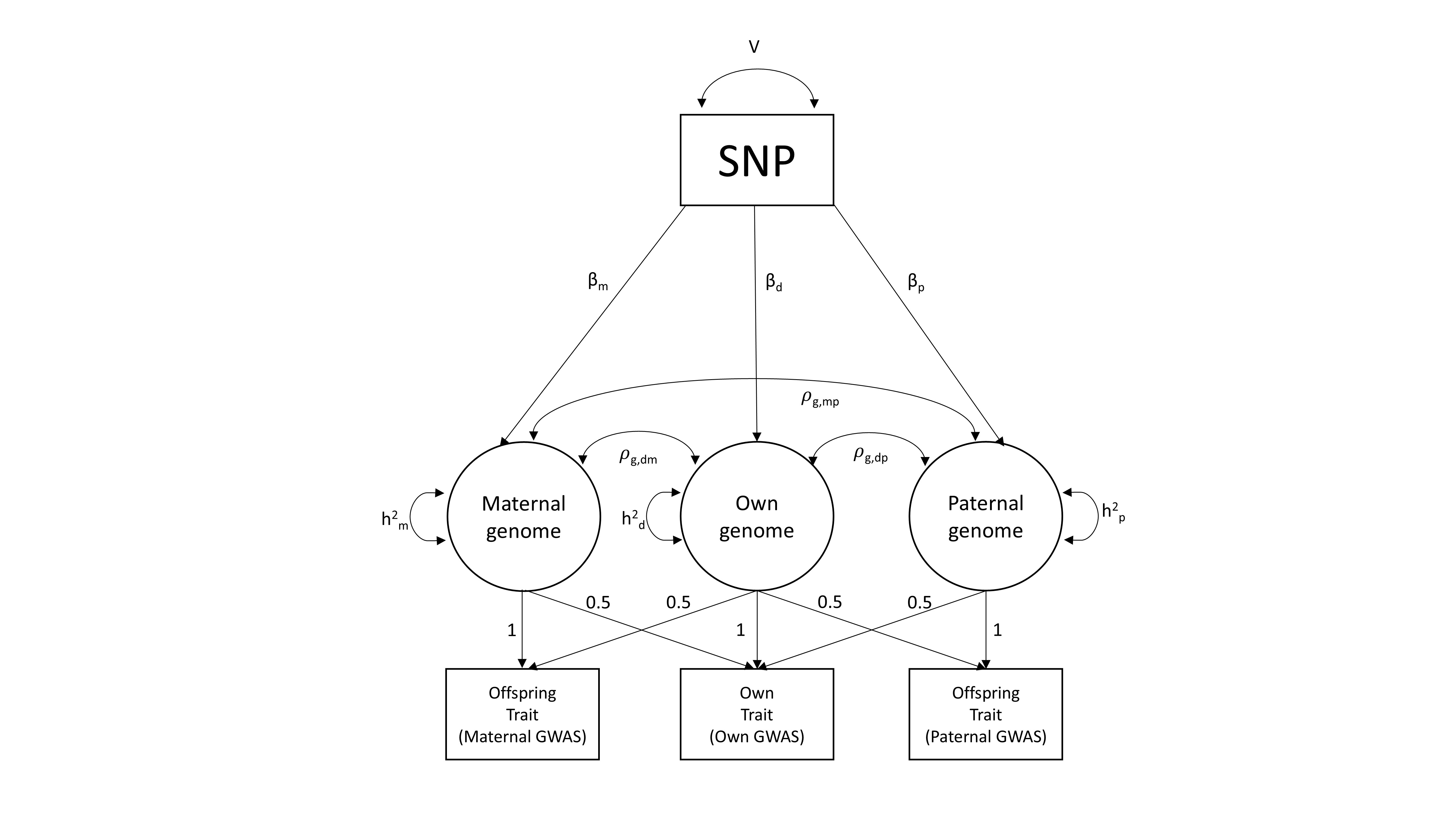

### Supplementary Figure 3

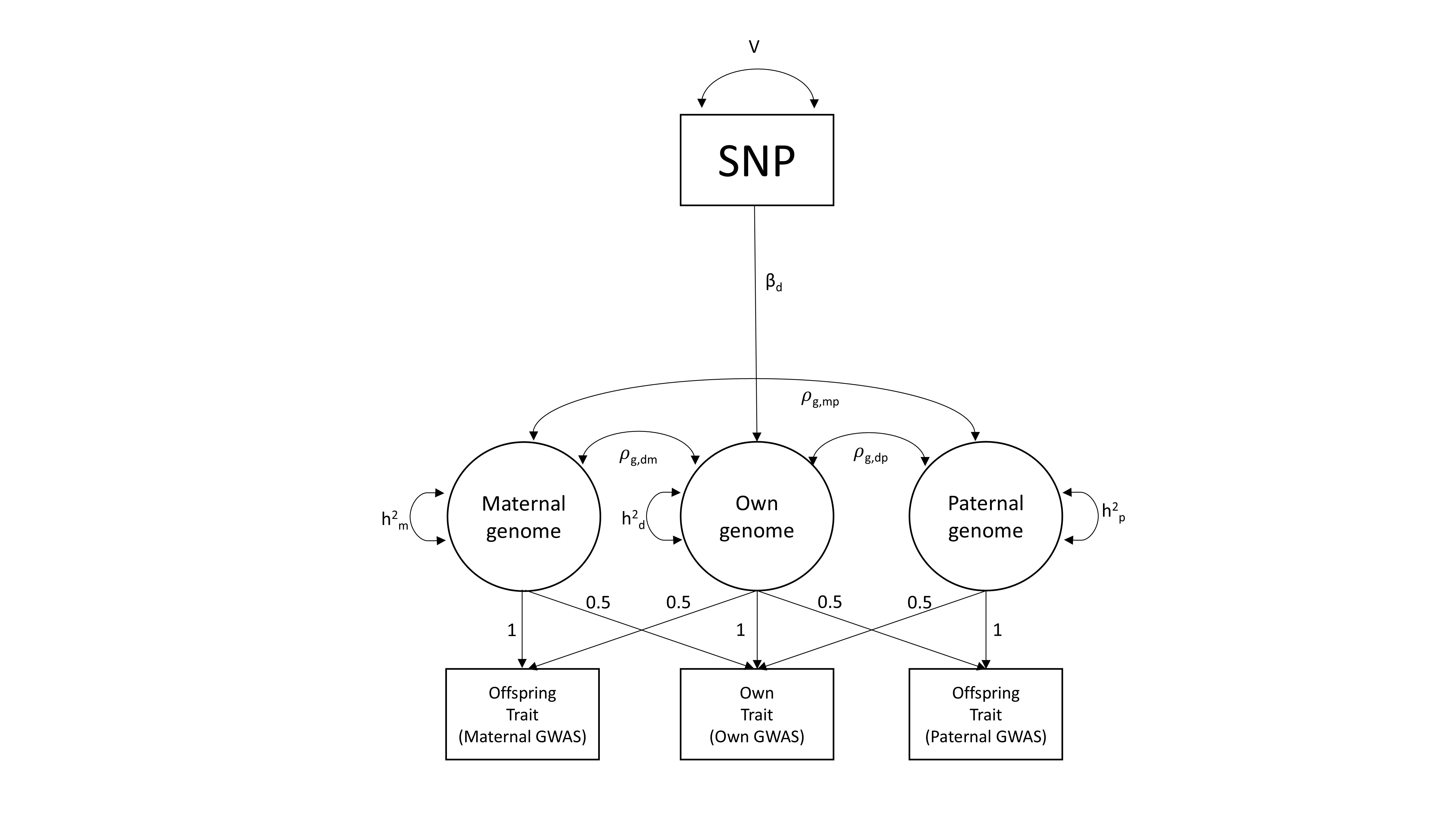

### Supplementary Figure 4

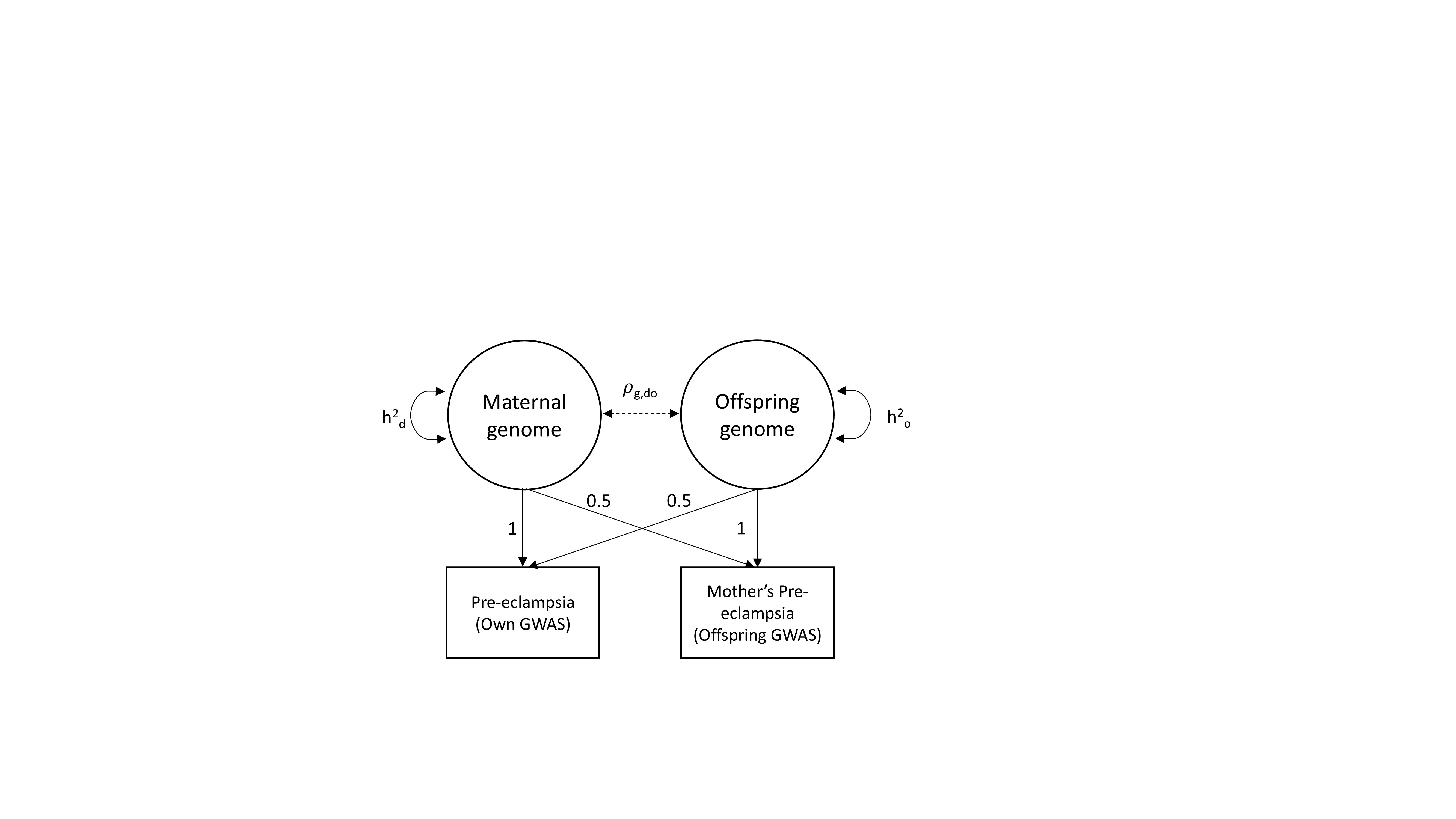
