## Supplementary Figure Legends for "LD score regression estimates are biased when indirect genetic effects contribute to trait variation"

**Supplementary Figure 1 gSEM for partitioning genetic variation into indirect maternal and direct genetic components, as well as the covariance between the two.** The model requires marginal GWAS of own phenotype on own genotype, and offspring phenotype on maternal genotype.

**Supplementary Figure 2 Augmented ODIN gSEM for estimating direct and indirect genetic effects at individual SNPs**. The quantities in the square boxes represent a marginal GWAS of own phenotype regressed on own genotype (“Own GWAS”), a GWAS of offspring phenotype regressed upon the genotype of their mother (“Maternal GWAS”), and a GWAS of offspring phenotype regressed upon the genotype of their father (“Paternal GWAS”). The gSEM partitions the genetic variance into a portion due to direct effects from the offspring genome (h^2^_d_), indirect genetic effects from the maternal genome (h^2^_m_), indirect genetic effects from the paternal genome (h^2^_p_) and the genetic covariances between these components. The covariances include that between direct and indirect maternal genetic effects (ρ_g,dm_), the covariance between direct and indirect paternal genetic effects (ρ_g,dp_), and the covariance between indirect maternal and paternal genetic effects (ρ_g,mp_). The augmented model contains an observed SNP variable (“SNP”) that relates to the different GWAS by three different paths i.e. via one’s own genome ($\beta_{d}$), the maternal genome ($\beta_{m}$ ), or the paternal genome ($\beta_{p}$). The gSEM framework provides a high degree of flexibility, and the model can be modified according to the needs of the investigator. “V” = SNP variance.

**Supplementary Figure 3 gSEM for meta-analysing marginal GWAS at individual SNPs under the assumption that direct effects only contribute to the trait**. The quantities in the square boxes represent a marginal GWAS of own phenotype regressed on own genotype (“Own GWAS”), a GWAS of offspring phenotype regressed upon the genotype of their mother (“Maternal GWAS”), and a GWAS of offspring phenotype regressed upon the genotype of their father (“Paternal GWAS”). The gSEM partitions the genetic variance into a portion due to direct effects from the offspring genome (h^2^_d_), indirect genetic effects from the maternal genome (h^2^_m_), indirect genetic effects from the paternal genome (h^2^_p_) and the genetic covariances between these components. The covariances include that between direct and indirect maternal genetic effects (ρ_g,dm_), the covariance between direct and indirect paternal genetic effects (ρ_g,dp_), and the covariance between indirect maternal and paternal genetic effects (ρ_g,mp_). The augmented model contains an observed SNP variable (“SNP”) that relates to the different GWAS by a path through one’s own genome ($\beta_{d}$) only. “V” = SNP variance.

**Supplementary Figure 4: Example gSEM for partitioning genetic variation in pre-eclampsia into direct and indirect offspring components and their covariances**. The model requires marginal GWAS of own pre-eclampsia regressed on own (maternal) genotype (“Own GWAS”) and marginal GWAS of mother’s pre-eclampsia regressed upon offspring genotype (“Offspring GWAS”). The gSEM partitions the genetic variance into a portion due to direct effects from one’s own genome (h^2^_d_), indirect genetic effects from the offspring genome (h^2^_o_) and the genetic covariances between direct and indirect offspring genetic effects (ρ_g,do_).
